# Population-scale human genome assemblies reveal haplotype structure and natural selection at structurally complex loci

**DOI:** 10.64898/2026.12.02.769845

**Authors:** Anguo Liu, Lei Nie, Lin Yuan, Quanyu Chen, Drew DeHaas, Jinmin Li, Aoyue Bi, Mingyu Suo, Yanqing Sun, Junmin Han, FeiFei Zhou, Haoran Gao, Yafei Mao, Dongya Wu, Xinzhu Wei, Guojie Zhang

## Abstract

Haplotype structure encodes the cumulative history of mutation, recombination, selection, and demography, yet much of the signal at complex genomic loci remains incompletely represented in short-read-based inference. Here we assess the role of structural variation in human haplotype evolution using 536 haplotype-resolved genome assemblies, including 320 newly generated East Asian genomes, integrated into an assembly-native pangenome graph on the T2T-CHM13 reference. We show that linkage architecture extends into complex regions, with more than half of common structural variants in strong linkage disequilibrium with known genome-wide association hits and expression quantitative trait loci. Recombination maps inferred from haploid assemblies show lower recombination rates within common inversions and positive rate correlations between fixed segmental duplications. Assembly-derived genealogies uncover positive selection signals obscured in their short-read counterparts and refine balancing selection signals at the human leukocyte antigen locus. Combining both site- and haplotype-based selection scans, we identify 378 linked candidate structural variants on positively selected haplotypes, the majority of which are absent from short-read–based resources. Integrated analyses of 2,259 structurally complex regions further suggested non-allelic homologous recombination together with other processes jointly drive structural diversification across populations at loci including *ACOT1/2*, the α-globin gene cluster and 16p12.2 neuropsychiatric locus. Together, these findings reveal structural diversity as a consequential and underrepresented component of human haplotype evolution and recent adaptation.

## Introduction

Human evolutionary history is written in haplotypes, whose structure reflects the cumulative effects of mutation, recombination, selection, and demography (Schraiber and Akey 2015; Benton et al. 2021). The International HapMap Project and 1000 Genomes Project (1kGP) characterized common haplotype variation across diverse populations and demonstrated that linkage disequilibrium (LD) organizes the genome into discrete haplotype blocks (The International HapMap 3 Consortium 2010; The 1000 Genomes Project Consortium et al. 2015), with subsequent long-range molecular phasing extending haplotype resolution to megabase scales (Falconer et al. 2012; Selvaraj et al. 2013; Koren et al. 2018). Despite these advances, reliance on short-read (SR) sequencing limits haplotype reconstruction, especially in regions with repetitive and other complex structures, where haplotype evolution is more dynamic (Logsdon et al. 2020; Garg 2021). Furthermore, reference bias leads to systematic under-ascertainment of variations in segmental duplications (SDs), tandem repeat (TR) arrays, and copy-number variable loci. These biases and errors can propagate into downstream evolutionary analyses (Audano et al. 2019; Vollger et al. 2022a; Liao et al. 2023), potentially distorting the inference of recombination maps, ancestral recombination graphs (ARGs), and selection.

This ascertainment issue has led to omissions in genomic analyses. SDs, TR arrays, inversions (INVs), copy-number variations (CNVs), and regions where these features co-occur, are typically masked out from population-scale evolutionary analyses, rather than examined as an evolutionary substrate (Han et al. 2026, *companion paper*). Yet these regions constitute some of the most rapidly evolving and functionally important sequence of the human genome, harboring gene families involved in immunity, neurodevelopment, and environmental response (Sudmant et al. 2015a, 2015b; Yan et al. 2021; Mao et al. 2024; Collins and Talkowski 2025). Studies of individual loci have identified structural variants (SVs) contribute to adaptive evolution, modulate gene regulation and underlie disease susceptibility, including classic examples such as copy-number variation at *AMY1* (Bolognini et al. 2024; Yilmaz et al. 2024), structural allele diversity at major histocompatibility complex (MHC) region (Logsdon et al. 2025), and recurrent duplication and inversion polymorphisms at loci such as *NOTCH2NL* and *NBPF* (Fiddes et al. 2018; Logsdon et al. 2025). However, because these insights come from individually targeted loci, it remains unclear whether structural complexity shapes recombination, selection and population differentiation across the genome remains unclear, and addressing this requires population-scale analysis of structurally complex loci across the whole genome (Collins and Talkowski 2025).

Long-read sequencing and pangenome graph frameworks (Liao et al. 2023; Chikhi et al. 2024; Hickey et al. 2024; Taylor et al. 2024) are beginning to close this gap. Haplotype-resolved, telomere-to-telomere assemblies now capture a far more complete spectrum of variation with phase information naturally resolved in the assembly, eliminating the reference-alignment step that has been a major source of systematic bias (Nurk et al. 2022; Li and Durbin 2024). It is now possible to interrogate structural complexity as an evolutionary variable in population-scale analyses. Yet, existing resources remain heavily skewed toward European and African (AFR) ancestries (Gao et al. 2023; Liao et al. 2023; Logsdon et al. 2025), leaving East Asian (EAS) populations, which carry distinct structural haplotypes and show population-specific recombination and adaptation, substantially underrepresented. Their inclusion is not only a representation imperative but provides the differentiation contrasts on which many population genetic statistics depend, and thus is essential for studying diversification and adaptation associated with structural complexity.

Here, we integrate 536 haplotype-resolved assemblies from three complementary pangenome initiatives, Asian PanGenome phase I (APGp1), Human Pangenome Reference Consortium year 1 (HPRCy1), and Human Genome Structural Variation Consortium phase 3 (HGSVC3) (Liao et al. 2023; Logsdon et al. 2025), into an assembly-native pangenome graph on the T2T-CHM13 backbone, with the 320 newly generated APGp1 assemblies substantially expanding EAS representation (**Extended Data Fig. 1**). We first characterize the linkage architecture and recombination landscape across complex genomic regions, asking whether structural features such as inversions and SDs leave detectable signatures on local recombination rates. We then use assembly-derived ARGs to test whether improved haplotype resolution reveals selection signals that are missed by SR-based genealogies, and apply demographically calibrated selection scans to prioritize candidate SVs embedded in positively selected haplotypes. At the most structurally complex loci, we examine whether structural rearrangements give rise to population-stratified haplotype lineage through mechanisms such as recombination suppression and non-allelic homologous recombination (NAHR). Finally, we assess where these analytical gains can, and cannot, be propagated to SR-based genotyping at challenging medically relevant loci.

## Results

### Linkage architecture and embedded SVs in previously inaccessible regions

We first used assembly-resolved haplotypes to characterize the linkage between SVs and small variants, including in regions where SR-based inference is limited. We combined 320 newly generated haplotype-resolved human genome assemblies from the companion APGp1 resource (Wu et al. 2026) with 216 previously released phased assemblies from HPRCy1 and HGSVC3 (**Supplementary Table 1**) (Liao et al. 2023; Logsdon et al. 2025), constructed a Minigraph-Cactus (MC) (Hickey et al. 2024) pangenome graph on the T2T-CHM13v2.0 (Rhie et al. 2023) backbone. The resulting graph-decomposed call set comprised over 35.8 million primary biallelic variant sites, including 30.3 million single-nucleotide polymorphisms (SNPs), 3.2 million indels, and 75,386 SVs (**Supplementary Table 2**), of which 9.52% reside in SR-inaccessible regions (**Supplementary Fig. 1–2**). As expected (Ebert et al. 2021; Liao et al. 2023), the assembly-based approach recovered substantially more variants than conventional SR mapping and panel-based genotyping approaches at both cohort and individual level (**Fig. 1a** and **Extended Fig. 2a**), including more heterozygous SVs per individual than pangenome-based short-read genotyping. Small biallelic variants (< 50 bp) increased by 26.29% overall and 2.17-fold increase on chrY, where SR-based variant discovery has long been most constrained (Rhie et al. 2023) (**Supplementary Table 3**). Allele frequencies (AFs) of genotypes at shared variants in SR-accessible regions were highly concordant between approaches (*r* > 0.99 for 99.88% of variants; **Supplementary Fig. 3b**), confirming that the variant call is highly consistent where the two overlap. For nearly half (46.55%) of assembly-private variants localized to SR-inaccessible regions (**Supplementary Fig. 3a**), alignment-based variant calling from the HiFi reads supported 86.4% of evaluable assembly-private SNP genotypes on average (98.6% in GIAB-defined easy regions and 81% in difficult regions), with a mean exact-genotype concordance of 95.6% where an independent call was available, supporting the recovery of genetic diversity missed by conventional SR-based approaches (**Supplementary Fig. 4**).

**Fig. 1.**
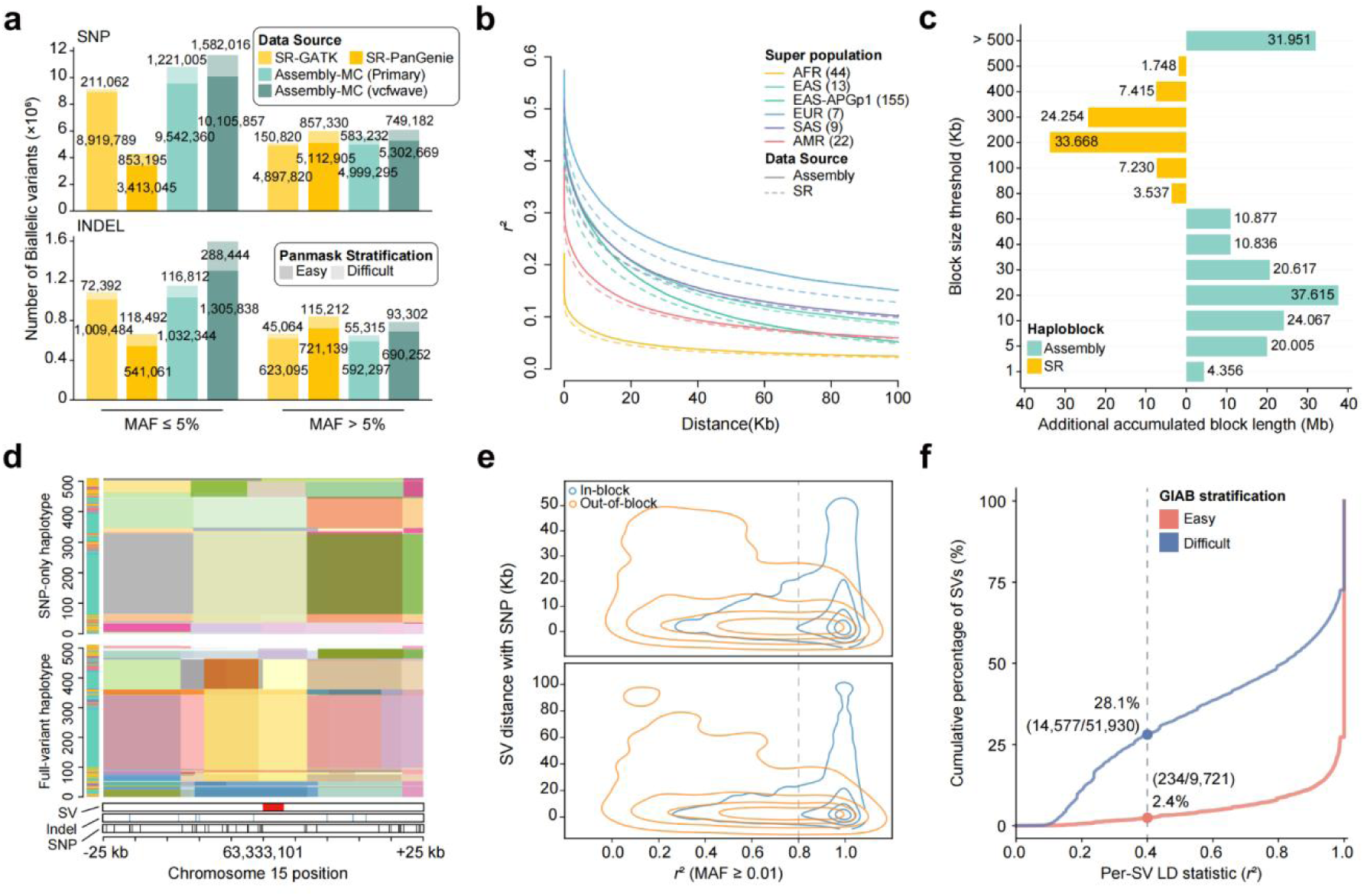
Assembly-resolved haplotypes reveal linkage architecture of SVs including in SR-difficult regions. **a**, Performance of small biallelic variant discovery across 160 APGp1 samples using SR mapping-based and assembly graph-decomposed approaches, shown separately for SNPs and indels. Variants are stratified by MAF and by short-read accessibility as defined by Panmsk (Li 2025). Results are shown for four data source configurations: SR-GATK, SR-PanGenie, Assembly-MC (Primary), and Assembly-MC (vcfwave). **b**, LD decay curves comparing statistical phasing and assembly-based phasing across five superpopulations, plotted as mean *r*^2^ against physical distance. LD decay was calculated from phased autosomal biallelic SNP sites with MAF ≥ 0.01 per group, with sample sizes matched across groups. **c**, Marker-supported haploblock length gained by assembly-based over statistical phasing within mutually exclusive block-size bins (labels give the lower bound of each bin). Bars extending rightward indicate greater total block length recovered by assembly-based approach in that bin; bars extending leftward indicate greater length recovered by statistical phasing. Masked intervals, including centromeric regions, were excluded from coverage calculations even when flanking informative variants were assigned to the same haplotype block. **d**, Local haplotype architectures at a representative locus on chromosome 15, reconstructed from SNP-only (top) and full-spectrum variant callsets including SNPs, indels and SVs (bottom) across 516 haplotype-resolved assemblies. Haplotypes are ordered by similarity at the focal SV. Colors represent identity-by-descent segments inferred with Haploblocker (Pook et al. 2019), with color transitions marking block boundaries. **e**, Linkage between SVs and flanking SNPs, stratified by whether SVs fall within (blue) or outside (orange) haploblocks. Contour density plots show, for each SV, the maximum *r*² with flanking SNPs within ±50 kb (upper) or ±100 kb (lower), plotted against the physical distance to the nearest strongly linked SNP. The dashed grey line marks the strong LD threshold (*r*² = 0.8). **f**, Empirical cumulative distributions of LD (*r*²) between biallelic SVs and nearby short variants in unrelated APGp1 individuals (*n* = 155). SVs were assigned to GIAB-stratified difficult or easy regions. Each curve shows the cumulative percentage of SVs within its region class with *r*² at or below each value on the *x* axis. The points on the vertical dashed line indicate the percentages of SVs with *r*² ≤ 0.4 in easy and difficult regions.

Chromosome-scale phasing is inherent to haplotype-resolved assemblies. In 136 APGp1 trio probands, we compared assembly-derived haplotypes and SR-based statistical phasing scaffolded on the 1kGP panel against Mendelian phasing using trio pedigree at matched sites (**Methods**). Because these assemblies were phased by trio binning, their agreement with Mendelian phasing reflects consistency rather than independent accuracy. Nevertheless, Mendelian phasing remains the gold-standard benchmark for evaluating statistical phasing accuracy. Assembly-derived haplotypes showed lower switch and flip discordance than statistical phasing (median SER 0.002% versus 0.297%; median FER 0.016% versus 0.756%; *P* < 2.2 × 10^-16^, two-sided Wilcoxon signed-rank test), along with fewer isolated flips across matched SNPs, small indels and PanGenie-genotyped SVs (**Extended Data Fig. 2b–e**). Moreover, statistical phasing of the identical assembly-derived variant set still showed considerable discordance relative to assembly-native phase (median SER 0.78%, FER 2.13%; **Supplementary Fig. 5**; **Supplementary Table 4**).

Comparing assembly-derived and statistically phased haplotypes for 258 unrelated samples (**Supplementary Table 5**) across superpopulations, we observe slower LD decay (**Fig. 1b** and **Supplementary Fig. 6**), and broader haploblock coverage in assembly-derived haplotypes. In EAS samples, euchromatic block coverage increased from 88.64% (2.35 Gb) to 91.71% (2.43 Gb), with 31.95 Mb of additional coverage in long blocks (≥ 500 kb) (**Fig. 1c** and **Supplementary Fig. 7**). Some of these are centromere-bridging blocks, whose outermost informative variants lie on opposite flanks of a masked interval. Such blocks reflect long-range linkage between flanking markers rather than direct phase or linkage information within the masked sequence. After masking TRs and homopolymers in both callsets, the assembly-derived callset retained greater total block coverage (24.82 Mb), but its excess long blocks fell to 0.69 Mb (**Supplementary Fig. 8**), indicating that the long-block gain depends largely on markers in repeat-rich sequence.

Beyond extending coverage, incorporating the full variant spectrum further refined local haplotype architecture. SNP-defined blocks were frequently subdivided into finer segments upon inclusion of additional variant classes (**Fig. 1d**), revealing linkage patterns that SNPs alone could not capture. Among 61,651 common SVs (MAF > 0.01), 57.07% (35,184) were in strong LD (*r^2^* > 0.8) with nearby (±1 Mb) small variants (**Supplementary Fig. 9**) and were concentrated within haplotype blocks (**Fig. 1e**). More than half of these SVs (55.84%, 19,647/35,184) were also in strong LD with known GWAS hits and GTEx QTLs (**Supplementary Table 6**) (The GTEx Consortium 2020; Cerezo et al. 2025), making them candidates for functional follow up. By contrast, SVs showing weak LD (maximum *r^2^* ≤ 0.4) with nearby small variants were significantly enriched in GIAB-defined difficult regions (24.2%, 14,811/61,651; Fisher’s exact test, *P* < 2.2 × 10^−16^; **Fig. 1f** and **Supplementary Fig. 10**) (Dwarshuis et al. 2024). Nevertheless, 50.62% of SVs (26,286/51,930) in these regions retained strong LD (*r^2^* > 0.8) with at least one nearby small variant. Population-scale assembly-resolved haplotypes thus extend the characterization of SV-small-variant linkage reported in earlier long-read assembly studies (Ebert et al. 2021; Liao et al. 2023; Logsdon et al. 2025) to a T2T-anchored dataset that includes SR-difficult regions.

### Structural features of the genome shape the recombination landscape

Having established that assembly-derived haplotypes recover genetic variation and linkage patterns missed by SR-based analyses, we next asked whether they could provide insights into the recombination landscape underlying these patterns. We generated CHM13-native recombination maps using Pyrho (Spence and Song 2019) from paired SR-based and assembly-based variant callsets derived from 99 unrelated Chinese Han (CHA) samples in APGp1 (**Methods**). The resulting two maps are highly correlated in SR-accessible regions across multiple genomic resolutions (Spearman *ρ* ≥ 0.85; **Fig. 2a** and **Supplementary Fig. 11**) and agree well with published recombination maps inferred from two 1kGP Han Chinese populations (Spearman *ρ* = 0.80−0.93; **Supplementary Fig. 11;** see **Methods**), supporting the reliability of the assembly-based map. Critically, the assembly-based map covered 97.83% (2,838 Mb/2,901 Mb) of the autosomal regions, including 651 Mb in GIAB-defined difficult regions (Dwarshuis et al. 2024), extending recombination rate inference into previously less characterized regions.

**Fig. 2.**
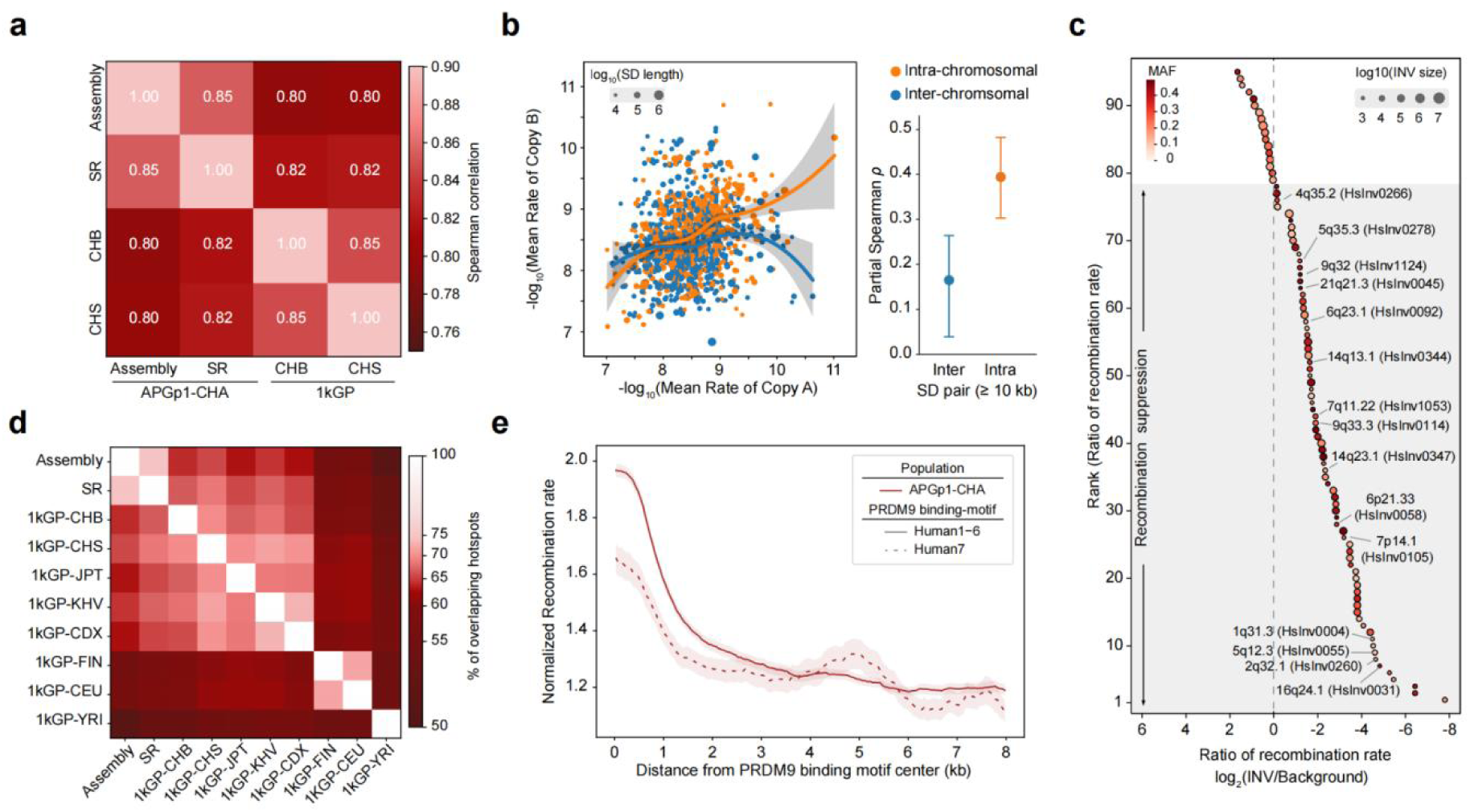
Recombination inference from population-scale genome assemblies. **a,** Spearman correlation of population-scale recombination rates at single-base resolution, inferred from haplotype-resolved assemblies and matched short-read data of APGp1-CHA, compared with corresponding maps from the Han Chinese Beijing (CHB) and Han Chinese South (CHS) populations in 1kGP. Correlation coefficients are shown for pairwise comparisons between assembly-based and SR-based maps. **b,** Association of recombination rates between fixed SD pairs (≥10 kb), classified as intra- or interchromosomal according to the genomic locations of the two copies. Each point represents an SD pair, with point size proportional SD length. Curves indicate locally weighted regression (loess) fits, with shaded bands representing 95% confidence intervals.The right panel summarizes partial Spearman’s correlation coefficients (*ρ*) after adjusting for SD length and Jukes–Cantor sequence divergence, with 95% cluster-bootstrap confidence intervals accounting for non-independence among SD pairs within the same cluster. **c,** Inversion-mediated recombination suppression. A total of 94 common inversions (MAF ≥ 0.1) identified in APGp1-CHA were ranked by the ratio of recombination rates within inversion-spanning regions to those randomly selected, length-matched regions on the same chromosomes. Previously cataloged inversions are highlighted with InvFEST IDs (Giner-Delgado et al. 2019) and corresponding cytogenetic bands. **d,** Pairwise overlap of recombination hotspots across populations, expressed as percentage of shared hotspots between each pair of maps. Comparison included assembly- and SR-derived maps from APGp1-CHA and eight 1kGP populations (abbreviations as indicated). **e,** Normalized recombination rate as a function of distance from the hotspot center relative to the Human 7 motif (Altemose et al. 2017), which is preferentially recognized by PRDM9 B allele, and Human 1–6 motifs. Shaded bands represent 95% confidence intervals. A secondary recombination enrichment peak approximately 5 kb from the Human 7 centre is not observed for the Human 1–6 decay profile.

Within these SR-inaccessible regions, we detected 1,157 putative hotspots, significantly enriched in SDs and low-complexity sequences (*P* < 2.2 × 10^−16^, Fisher’s exact test), with inferred recombination rates comparable to those of hotspots in accessible regions (*P* = 0.892; Wilcoxon rank-sum test) (**Supplementary Fig. 12**). The ability to infer recombination rates within SDs allows us to address a fundamental question: do the rates reflect the local chromosomal context or properties intrinsic to the duplicated sequences themselves? Although absolute rate estimates within individual SD regions warrant caution owing to potential effects of variant decomposition and genomic rearrangements, comparisons between fixed SD copies should be more robust to these effects. We therefore compared recombination rates between fixed SD pairs (AF = 1) autosome wide (**Supplementary Table 7**; see **Methods**). With segment length and Jukes-Cantor distance included as covariates, recombination rates between paired SD copies are positively correlated (4,762 pairs in 2,070 SD clusters; partial Spearman *ρ* = 0.164, 95% cluster-bootstrap CI [0.117, 0.208], *P* < 1× 10^−4^). The association persisted for both interchromosomal pairs (3,548 pairs in 1,233 clusters; partial Spearman’s *ρ* = 0.112, 95% CI [0.061, 0.159], *P* < 1× 10^−4^) and intrachromosomal pairs (1,214 pairs in 931 clusters; partial Spearman’s *ρ* = 0.307, 95% CI [0.248, 0.364], *P* < 1× 10^−5^). Among fixed SDs with length ≥ 10 kb, the partial Spearman’s *ρ* estimates is 0.165 (95% CI [0.039, 0.264], *P* < 1× 10^−4^) for interchromosomal pairs and 0.394 (95% CI [0.303, 0.482], *P* = 3× 10^−4^) for intrachromosomal pairs **(Fig. 2b)**. These results suggest that recombination propensity at duplicated loci is at least partly sequence-associated, with duplicated segments retaining some aspects of their recombination potential across genomic contexts and susceptibility of NAHR being partially informed by sequence composition.

The assembly-based map also allowed us to examine inversion-mediated recombination suppression. This phenomenon has long been predicted from meiotic pairing mechanics but has not been tested systematically across a large set of common polymorphic inversions (Bansal et al. 2007; Farré et al. 2013; Porubsky et al. 2022). Analysis of 94 common segregating inversions (MAF ≥ 0.1) in CHA shows that inverted segments exhibit lower local recombination rates than both matched non-inverted segments (*n* = 94, one-tailed Wilcoxon signed-rank test, *P* = 0.0017) and chromosome-wide averages (*n* = 94, one-tailed binomial test, *P* = 0.0047) (**Fig. 2c and Supplementary Table 8**). This pattern persists after controlling for GC content, repetitive level, and chromosomal arm position (inversion/control recombination rate ratio 0.56, 95% CI [0.44, 0.73]; *n* = 94, one-tailed Wilcoxon signed-rank test, *P* = 1.4 × 10^-5^); inversions also show lower recombination rates than same-length flanking windows 10–50 kb beyond their boundaries (rate ratios 0.65–0.69; one-tailed Wilcoxon signed-rank tests, *P* < 0.001), whereas random windows analyzed in the same way show no reduction (rate ratios 0.96–1.02) (**Supplementary Fig. 13**). These results provide population-scale empirical support for suppressed crossing-over at inversion polymorphisms.

The majority of APGp1-CHA hotspots are shared with 1kGP EAS populations (63.94%), with progressively lower overlap in European (55.86%) and African (50.37%) populations (**Fig. 2d**), broadly consistent with the relative genetic distances among these groups. The *PRDM9* gene, which encodes a key determinant of meiotic recombination hotspot locations, also exemplifies how structural complexity shapes recombination. Its protein product directs hotspot placement through allele-specific DNA binding mediated by a zinc finger (ZF) array encoded by tandemly repeated 84-bp units (Baudat et al. 2010; Berg et al. 2010; Pratto et al. 2014), whose repetitive architecture has made comprehensive allele cataloging difficult with SR data. Using pangenome-derived multiple sequence alignments across 268 globally distributed samples, we identified 40 distinct *PRDM9* alleles across the cohort (**Supplementary Fig. 14** and **Supplementary Table 9−10**; see **Supplementary Methods**), 11 of which were previously uncharacterized (five from EAS, three from AFR and three from AMR). One of the new alleles (New2) presents an intriguing mosaic pattern, clustering with C-type alleles by overall sequence similarity while carrying A-type DNA-contact residues (**Extended Data Fig. 3**), suggesting a possible hybrid origin and potentially distinct hotspot-targeting specificity, which remains to be experimentally tested. Also notably, the *PRDM9* B allele segregates at 10.8% in EAS (**Supplementary Table 11**), and its preferred binding motif (Human7) exhibits a recombination-rate decay pattern distinct from the other common motifs (Human1−6, **Fig. 2e**; see **Methods**). For the Human7 motif, both assembly- and SR-based maps have a secondary recombination enrichment peak approximately 5 kb from the motif center (**Fig. 2e**). This pattern is absent for other motifs, replicable in 1kGP SR-based analyses (**Supplementary Fig. 15**), and supported by the PRDM9-B ChIP-seq binding profile (Hinch et al. 2014).

### Haplotype-resolved ARGs reveal novel selection signals

Ancestral recombination graph (ARG) encodes the coalescence, mutation, and recombination along the genome and provides a powerful framework for inferring the timing and strength of natural selection (Nielsen et al. 2024). Variant calling and phasing accuracy has direct consequences for downstream evolutionary inference, as errors can propagate into ARG, distorting topology, branch length, and coalescence in ways that reduce sensitivity and specificity in selection inference (Nielsen et al. 2024; Ignatieva et al. 2025; Wang et al. 2026). Whether assembly-derived haplotypes improve genealogical reconstruction enough to uncover selection signatures missed by SR-based ARGs remains an open question. We reconstructed ARGs for all 22 autosomes using *tsinfer* (Kelleher et al. 2019) and *tsdate* (Pope et al. 2026) for 99 unrelated APGp1-CHA samples, using matched assembly-derived and SR-derived SNP callset to enable direct comparison. We assessed the internal consistency of the ARGs by quantifying extra mutation nodes per variant, that is, a variant site requires more than one mutation on the inferred tree. Such deviations from the infinite sites model likely reflect either data errors or topological inaccuracies in the inferred ARG (**Supplementary Fig. 16−19**; **Supplementary Methods**). Across all 22 autosomes, assembly-based ARGs showed a consistently lower fraction of extra mutation nodes than their SR counterparts at shared variant sites (**Fig. 3a**, one-side binomial *P* = 2.4 × 10^−7^), meaning that inferred genealogies are more internally consistent at these sites when built from the assembly haplotypes.

**Fig. 3.**
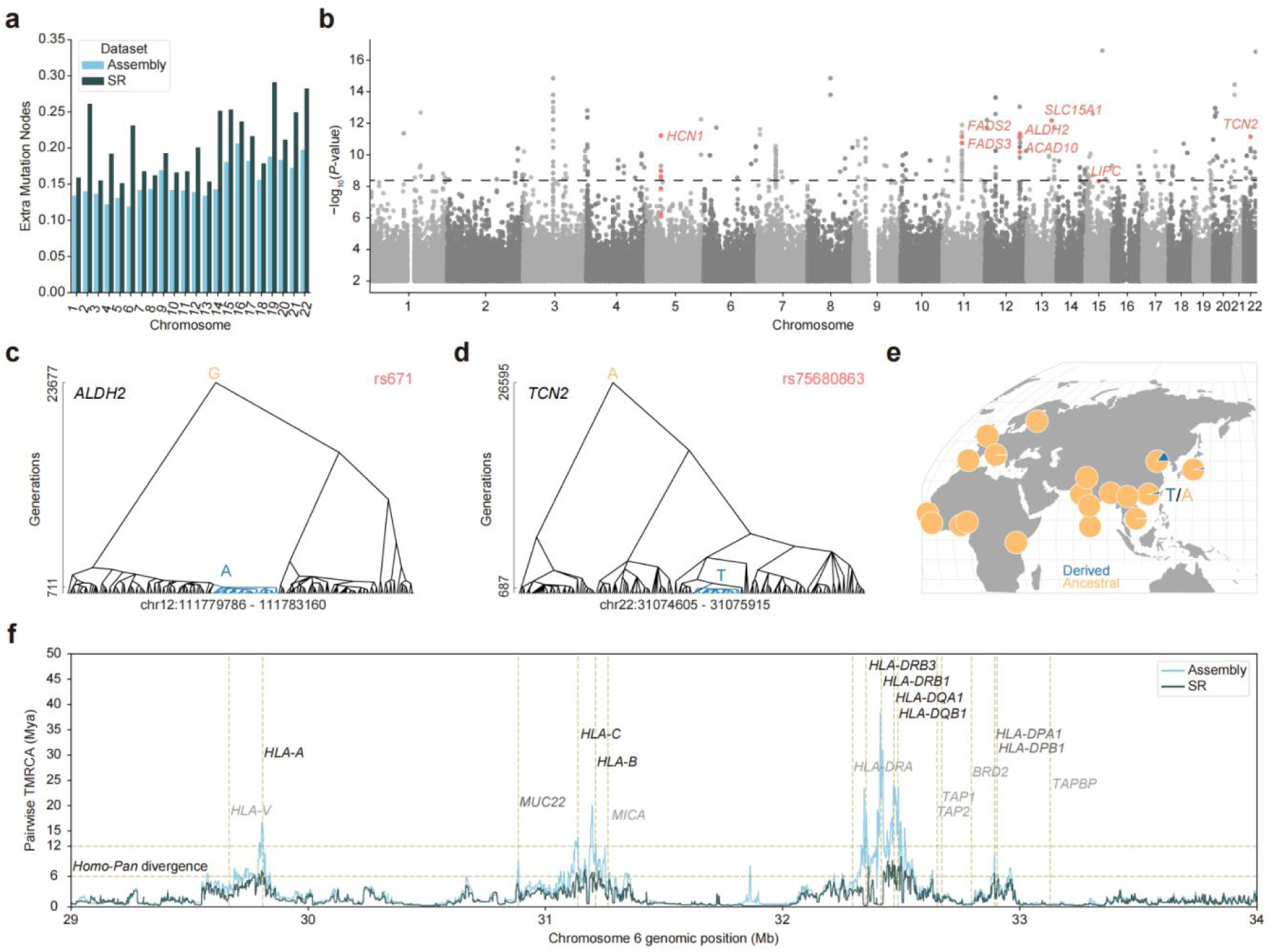
Quality and selection statistics from assembly-based ARGs. **a.** The average proportion of extra mutation nodes per chromosome, compared between assembly- and SR-based ARGs, reflecting ARG topological complexity. **b.** Manhattan plot of −log_10_ of *P*-values for positive selection scan on assembly-based ARGs. The dashed horizontal line indicates the genome-wide significance threshold at −log_10_(*P* = 4.1×10^−9^). Loci discussed in the main text are labelled by gene names and highlighted in red. **c.** Local coalescent tree at SNP rs671 in the *ALDH2* gene. The highlighted subtree carrying the A allele shows a significant positive selection signal. **d.** Local coalescent tree at SNP rs75680863 in the *TCN2* gene. The colored subtree carrying the derived T allele shows a significant positive selection signal. **e.** Geographic distribution of AF for rs75680863 across populations from 1kGP dataset, as visualized in the Geography of Genetic Variants Browser (Marcus and Novembre 2017). Pie-charts show the frequencies of ancestral (orange) and derived (blue) alleles. **f.** Pairwise TMRCA across the HLA region estimated from assembly- and SR-based ARGs. The dashed horizontal line marks the 12 Mya balancing selection threshold and the *Homo-Pan* divergence time (6 Mya). Protein-coding genes with pairwise TMRCA exceeding the 12 Mya threshold are annotated by their median positions (dashed vertical line) and gene names (black), whereas those exceeding 6 Mya but not 12 Mya are labelled in dark grey. Selected genes with estimates below 6 Mya are shown in light grey.

Using the assembly-based ARGs, we performed a genome-wide scan for positive selection using the Relate selection test (Speidel et al. 2019) modified to accommodate polytomic tree structure (**Supplementary Fig. 20−23**; **Supplementary Methods**). This test evaluates whether the lineage carrying a given mutation expands more rapidly than other lineages in the same tree over the same time and computes a *P*-value under neutrality. As positive controls, the assembly-based scan recovered established adaptive loci in the EAS population (**Fig. 3b**; **Supplementary Fig. 24−27**), including *ALDH2* (alcohol metabolism) (Han et al. 2007; Li et al. 2009), *FADS2* and *FADS3* (fatty acid metabolism) (Chiang et al. 2018; Mathieson and Mathieson 2018), and *SLC15A1* (intestinal hydrogen peptide cotransporter) (Sabeti et al. 2007; Chen et al. 2010). Several signals exceed the Bonferroni-corrected significance threshold only in the assembly-based ARGs, including the primary signal at *ALDH2* (rs671, G>A; Glu504Lys; *P* = 8.03 × 10^−12^). The derived A allele reduces aldehyde dehydrogenase 2 enzymatic activity and underlies the “Asian flush” syndrome, characterized by alcohol-induced flushing, tachycardia, nausea, and headaches (Edenberg 2007). The A allele forms a single coalescent subtree with an estimated time to the most recent common ancestor (TMRCA) of 711 generations (**Fig. 3c**), supporting a recent and rapid frequency increase. Multiple additional variants across the broader *ALDH2* neighborhood (**Fig. 3b** and **Supplementary Table 12**) also show strong positive selection signals, suggesting that rs671 may represent either the target of selection or a hitchhiking variant embedded within a wider selective sweep.

Beyond recovering established signals, we asked whether assembly-based ARGs uncovered new variants under selection that are not detected in SR-based ARGs. One of the strongest such signals was rs75680863 A>T, a missense variant (Lys77Met) in the *TCN2*, which encodes transcobalamin II, the primary plasma carrier that delivers vitamin B12 to peripheral tissues (Refsum et al. 2006). This signal was detectable only in the assembly-based ARGs (*P* = 7.4 × 10^−12^), with the derived T allele forming a coalescent subtree with an estimated TMRCA of 687 generations (**Fig. 3d**). The T allele exhibits strong north-south differentiation within China, reaching 15% frequency in CHB, but only 4.6% in CHS in the 1kGP (**Fig. 3e**), a gradient independently confirmed in the Westlake BioBank for Chinese (*n* = 10,376 samples; 18.3% northern versus 4.6% southern Chinese) (Cong et al. 2022), and corroborated by moderate selection signals in the NyuWa cohort (*n* = 3946; singleton density score *P* = 1.1 × 10^−6^; iHS *P* = 2.2 × 10^−3^) (Luo et al. 2023). Under the Wright-Fisher model, the probability of a *de novo* neutral variant reaching 13% frequency over 1500 generations, conditional on the variant remaining segregating is approximately 5 × 10^−3^ (**Supplementary Fig. 28**), further supporting non-neutral evolution. The north-south gradient is more consistent with local adaptation than a uniform sweep. Vitamin B12 is an essential nutrient obtained almost exclusively from animal-derived dietary foods (Nielsen et al. 2012), and the transition from hunter-gather lifestyle to agriculture economies might have reduced B12 intake, potentially resulting in selective pressure on its transport efficiency. The T allele has been reported to promote cellular uptake of circulating active B12 and is associated with reduced congenital heart defects risk in northern Chinese populations (Li et al. 2017). These findings are consistent with the hypothesis of adaptive evolution under dietary constraint, although further genetic and functional investigations are needed to distinguish positive selection from alternative explanations. Interestingly, a recent study proposed that selection on an *ADH1B* variant in Chinese populations may also be related to vitamin B12, because it reduces alcohol consumption, whereas alcohol consumption prevents B12 absorption (Ju et al. 2026). If confirmed, the *TCN2* signal would be consistent with vitamin B12 availability acting as a selective pressure in Chinese populations. Several additional candidate loci identified exclusively by the assembly-based ARG, including *HCN1* (potassium channel) and *LIPC* (lipid metabolism), also warrant further investigation (**Supplementary Table 13**).

In addition to recent positive selection, we investigated how the assembly-based ARGs improve the detection of long-term balancing selection. Regions under balancing selection are characterized by elevated TMRCA and nucleotide diversity, and are expected to be more difficult to phase accurately because of their high diversity and reduced LD (Bukowicki et al. 2016). The human leukocyte antigen (HLA) locus provides the most stringent test case (**Supplementary Fig. 29**), given its well-established deep coalescence extending several million years (Leffler et al. 2013; Fortier and Pritchard 2025), and its high genotyping and phasing error rates with SR-based methods (Browning and Browning 2022). Using *tsinfer*/*tsdate* (Kelleher et al. 2019; Pope et al. 2026), corroborated by SINGER (Deng et al. 2025) and Relate (Speidel et al. 2019) (**Supplementary Methods**), we found that TMRCA peaks are substantially sharper and more precisely colocalized with HLA gene boundaries in assembly-based ARGs than in SR-based ARGs (**Fig. 3f**). In representative intervals, transitions in TMRCA occurred near local recombination hotspots and LD block boundaries, consistent with recombination contributing to the differentiation of these deep-coalescence signals (**Supplementary Fig. 30–31**). Pairwise TMRCA estimates at classical HLA genes were on average 89.4% higher in assembly-based ARGs, whereas non-HLA regions showed broadly comparable TMRCA distributions (**Supplementary Fig. 30, 32**), suggesting that SR genealogies have systematically underestimated coalescence times at this locus. Applying a 12 Mya threshold (Moorjani et al. 2016), we recovered robust balancing selection signals at *HLA-A*, *B*, *C*, *DRB1*, *DRB3*, *DQA1*, *DQB1*, *DPA1*, *DPB1* across ARG inference methods. Other HLA loci, including *HLA-DPA1*, *HLA-DPB1* showed elevated TMRCA exceeding the *Homo*-*Pan* divergence time (6 Mya). Additional signals with TMRCA exceeding 6 Mya, including one at the non-HLA gene *MUC22*, were detectable only in assembly-based ARGs, suggesting that their balancing selection signatures might have been previously masked by the phasing errors and variant gaps in SR-based analyses of this hypervariable region (**Fig. 3f** and **Supplementary Fig. 32**). The *HLA-V* pseudogene did not exhibit elevated TMRCA in either ARG, contrary to a prior report (Deng et al. 2025). Given that pseudogenes are generally unlikely targets of balancing selection, this discrepancy may arise from differences in empirical and bioinformatic pipelines. Together, these results suggest that SR-based genealogies underestimate coalescence times at the hypervariable loci, and that balancing selection signals should be reassessed with assembly-based ARGs. More broadly, selection inference in other complex regions may also need to be revisited.

### Calibrated selection scans identify linked SV candidates on positively selected haplotypes

In addition to SNPs, SVs have long been proposed as contributors to local adaption (Conrad and Hurles 2007; Iskow et al. 2012; Hollox et al. 2022), but their role has remained underexplored owing to the limited sensitivity of SR sequencing for SV detection and genotyping (Alkan et al. 2011; Ho et al. 2020; Yan et al. 2021; Saitou et al. 2022). The full-spectrum SV callset derived from haplotype-resolved assemblies enables their inclusion in genome-wide selection analyses. Because directly incorporating SVs into ARG reconstruction remains infeasible, we performed selection scans using traditional summary statistics.

We applied four population genetic statistics capturing allele frequency differentiation and haplotype structure, nominated empirical top 5% outliers and calibrated them against neutral demographic simulations (**Supplementary Fig. 33**; **Methods**). This identified 378 autosomal SVs in APGp1-CHA (calibrated *P* < 0.05, at both SV sites and SNP windows) relative to AFR and other global populations, comprising 134 insertions or deletions, 207 transposable elements (TEs), and 37 TRs or duplication-related rearrangements (**Supplementary Table 14**). The estimated false discovery rate (FDR) was 0.39 for the full set and 0.35 for the 120 SVs supported by at least two of these partially correlated statistics (**Methods**). We therefore treat these SVs as prioritized candidates.

To test whether these signals can be replicated in other datasets, we repeated the scan using the PanGenie-genoptyped SVs from three 1kGP populations (CHB, CEU and YRI). Of the 248 testable candidate SVs, 132 could be replicated (**Supplementary Fig. 34** and **Supplementary Table 15**; see **Methods**), providing additional support for the robustness of these positive selection signals. Notably, 55.29% (209/378) of candidate SVs were absent from gnomAD v4.1 (**Fig. 4b; Supplementary Table 14**) but only 12.44% (47/378) could not be genotyped by SR datasets based on the current HPRCy1+HGSVC3 pangenome panel (Logsdon et al. 2025). Many candidates are therefore missed by single-reference SR-mapping discovery but remain genotypable once represented in a pangenome.

**Fig. 4.**
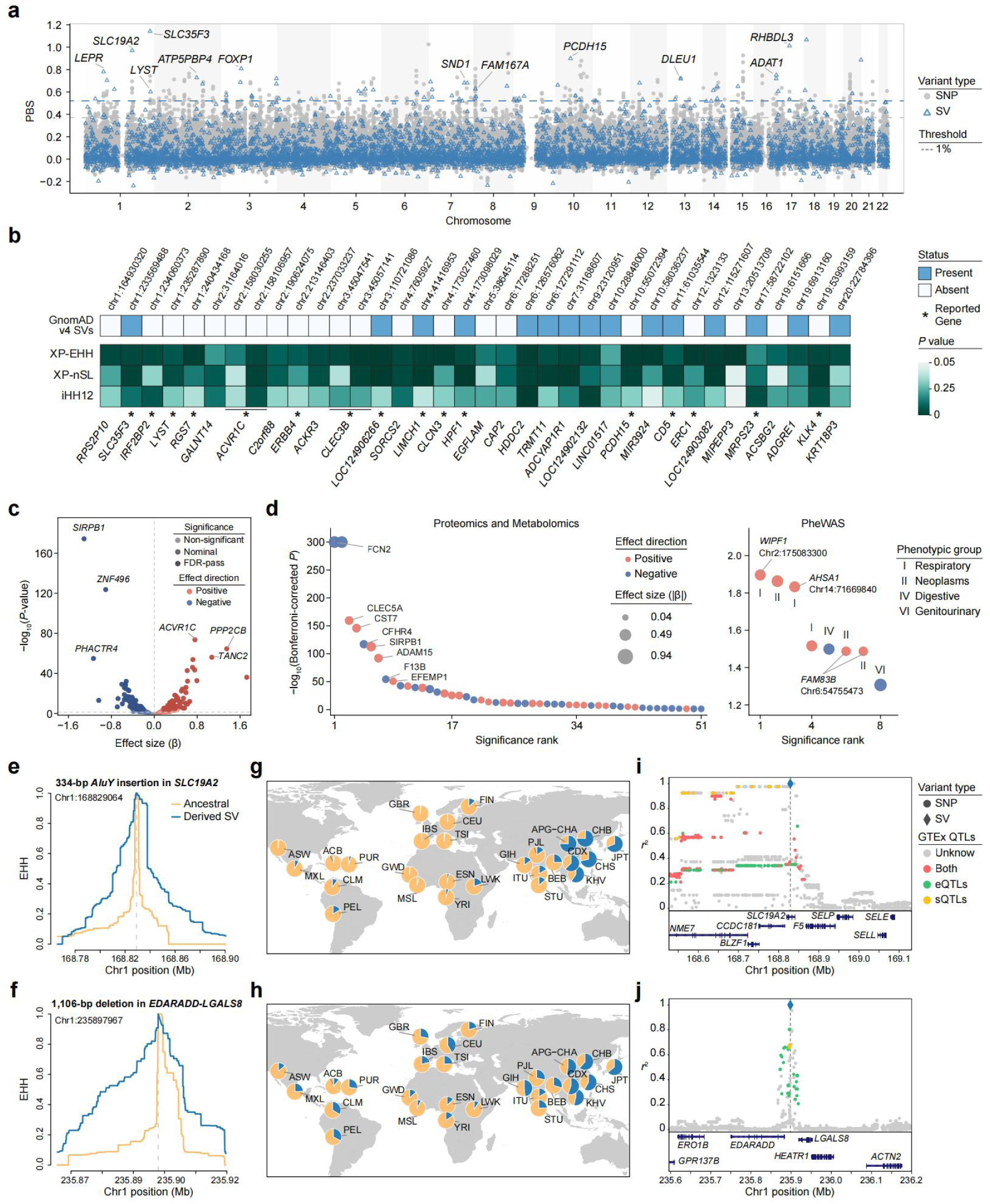
Signatures of positive selection at population-stratified biallelic SVs. **a,** Genome-wide distribution of the Population branch statistic (PBS) for APGp1-CHA calculated separately for SNPs and SVs. SNP-based PBS was computed in sliding windows of 100 SNPs with a step size of 50 SNPs; SV-based PBS was calculated at individual variant sites. All non-EAS/AFR populations served as the sister group, with AFR as the outgroup. Horizontal dashed lines indicate the top 1% empirical thresholds. Top SVs near protein-coding genes with previously reported positive selection signals are labeled. **b,** Composite selection evidence for candidate SVs based on three haplotype-based statistics (XP-EHH, XP-nSL, iHH12). SVs supported by all three independent statistics were annotated with the nearest gene and their genome-wide empirical *P* values. The GnomAD v4.1 status column indicates whether each SV is present or absent in that SR-based resource; asterisks denote overlap with previously reported SNP-based selection signals in EAS populations. **c,** SV-eQTL landscape of 257 candidate SV records shared with the 1KCP resource (Wang et al. 2026). Volcano plot showing effect sizes (*β*) versus statistical significance for SV–gene expression associations. Each point represents one SV–eGene pair. Nominally significant associations (*P* < 0.05) are coloured by effect direction (light red, positive; light blue, negative), whereas non-significant associations are shown in grey. Significant cis-eQTL pairs (FDR < 0.05) are highlighted in darker red or blue according to effect direction. Dashed horizontal and vertical lines indicate *P* = 0.05 and *β* = 0, respectively. Selected genes with strong associations are annotated. **d,** Association of positively selected SVs with molecular traits and phenotypes in UK Biobank. Left, associations of SVs with proteomic and metabolomic traits, ranked by statistical significance. The y axis shows –log10(*P-*value) (Bonferroni-corrected), and each point represents an SV–biomarker association. Point colour indicates effect direction, and point size reflects the absolute effect size (|*β*|). Selected top associations are annotated by corresponding biomarker names. Right, phenome-wide association summary of SV associations across major phenotypic categories. Each point represents a significant association, with colours indicating effect direction and point size reflecting effect magnitude. Roman numerals denote the corresponding phenotypic group. SVs located near protein-coding genes are labeled. **e−f,** Extended haplotype homozygosity (EHH) decay curves comparing haplotypes carrying the derived SV (blue) versus the ancestral allele (orange) in APGp1-CHA (*n* = 99): a 334-bp insertion in intron 2 of *SLC19A2* (**e**) and a 1,106-bp deletion in the intergenic region of *EDARADD-LGALS8* (**f**). Vertical dashed lines mark the SV position. **g−h,** Global AF distributions of the SV shown in **c** and **d**, estimated across 908 samples in the 1kGP long-read sequencing resource (Schloissnig et al. 2025). Pie charts reflect derived AFs per population. **i−j,** LD (*r*^2^) between each focal candidate SVs (blue diamonds) and functional QTLs from GTEx v10 (The GTEx Consortium 2020) within ±300-kb window. QTL categories are color-coded: eQTLs (green), sQTLs (yellow), variants associated with both (red), and unclassified (grey).

Our candidate set include previously reported adaptive loci identified by SNP-based scans (Voight et al. 2006; Sabeti et al. 2007; Pickrell et al. 2009; Chen et al. 2010; Racimo 2016) in EAS populations, including *SLC35F3*, *ERBB4* and *PCDH15* (**Fig. 4a−b** and **Supplementary Fig. 35**). In addition, we identified selection signals at newly resolved SVs, including *ACKR3* and *EGFLAM* (**Fig. 4b**),which are involved in immune signaling and photoreceptor synapse function, respectively (Koenen et al. 2019; Boranijasevic et al. 2026). Genes within 100 kb of candidate SVs are significantly enriched in immune response and metabolic pathways (**Supplementary Table 16**), consistent with functional categories frequently reported as targets of recent positive selection (Barreiro and Quintana-Murci 2010; Vitti et al. 2013; Fan et al. 2016).

To assess whether candidate SVs reside in functionally relevant genomic contexts, we examined their linkage with known expression- and trait-associated variants. Among the 344 SVs located within SR-accessible regions, 240 (69.8%) were in strong LD (*r*^2^ > 0.8) with previously reported GTEx QTLs (The GTEx Consortium 2020) and/or GWAS hits (Cerezo et al. 2025) (**Supplementary Table 17**). Additionally, of the 256 candidate SVs recorded in the 1000 Chinese Pangenome project (1KCP) (Wang et al. 2026), 177 (68.9%) showed nominal associations with gene expression (*P* < 0.05) in peripheral blood (**Fig. 4c** and **Supplementary Table 18**). Among these, 76 (42.9%) were significant *cis*-eVariants (FDR < 0.05) (**Supplementary Table 19**), exceeding the proportion among normally associated non-candidate SVs (29.4%; 10,000 random sets, empirical *P* = 3 × 10^−4^), indicating that linked SV candidates on positively selected haplotypes are enriched for detectable *cis*-regulatory associations in an ancestry-matched cohort. To assess the phenotypic consequences, we performed association tests using the UK Biobank SV callset (sample size *n* = 328,896, **Supplementary Methods**) (Carss et al. 2025). Despite differences in genetic background, 35 of 162 intersecting SVs showed significant associations (Bonferroni-corrected *P* < 0.05) with metabolite levels, protein abundance and pleiotropic traits (**Fig. 4d** and **Supplementary Table 20**), providing additional evidence that a subset has detectable phenotypic associations in the independent European population.

Among the candidates, one illustrative example is a previously unreported 334-bp intronic *AluY* insertion (AF = 0.753, **Fig. 4g**) in strong LD (*r^2^* = 0.976) with a previously reported intronic SNP (rs3862937) (Sabeti et al. 2007) at the *SLC19A2* locus (**Fig. 4e** and **Supplementary Fig. 36**). *SLC19A2* encodes a high-affinity thiamine (vitamin B1) transporter previously implicated in adaptive evolution in EAS (Sabeti et al. 2007; Ma and Xu 2022). This insertion introduces predicted transcription factor binding motifs that may exert regulatory changes (**Supplementary Fig. 36**), and is in strong LD with GTEx QTLs (**Fig. 4i**). It was reported as a nominal eQTL that increases the expression level of *SLC19A2* (*β* = 0.194, s.e. = 0.048, *P* = 5.14 × 10^−5^), within a strong linkage group of nominal eQTL variants (*n* = 131, *r*^2^ > 0.8) in the 1KCP dataset (Wang et al. 2026). This insertion is therefore a potential functional candidate within the positively selected haplotype, although it cannot yet be distinguished from the linked variants.

A second candidate is located within the *EDARADD-LGALS8* intergenic region, where an *Alu*-mediated 1,106-bp deletion (AF = 0.53, **Fig. 4h**) is in LD with known QTL signals (**Fig. 4j**) on a haplotype showing strong evidence of soft sweep supported by iHH12 (**Fig. 4f** and **Supplementary Fig. 37**). *EDARADD* encodes an adaptor protein interacting with the EDAR (Headon et al. 2001), one of the well-known targets of positive selection in EAS populations associated with hair morphology, sweat gland density, and other ectodermal traits (Sabeti et al. 2007; Kamberov et al. 2013), whereas *LGALS8* encodes a galectin-family protein with pleiotropic roles in immune regulation and host–pathogen defense (Tribulatti et al. 2020). This locus also illustrates how reference-based representation can obscure structural variation on selected haplotypes. The GRCh38 reference carries the derived deletion allele, which forms a chimeric *Alu* element that complicates breakpoint resolution and leads to reference-dependent representation (**Supplementary Fig. 37**), resulting in inconsistent variant calls across different resources, including the UK Biobank SV callsets (Carss et al. 2025) and the 1KCP long-read SV callset (Wang et al. 2026). By contrast, the CHM13v2.0 reference carries the ancestral allele and yields concordant variant calls across our dataset and the 1,019-sample 1kGP long-read cohort (Schloissnig et al. 2025) highlighting the impact of reference bias on SV detection and harmonization in repetitive regions. In the 1KCP dataset, this SV, despite its different sequence representation, was associated with *EDARADD* expression in *cis* (*β* = 0.179, s.e. = 0.044, *P* = 5.88 × 10^−5^). However, at both loci, extensive LD (*n* = 115 and 7, respectively, with *r*^2^ > 0.9) between the focal SVs and nearby variants prevented us from pinpointing a single causal variant. Nevertheless, assembly-resolved haplotypes add previously overlooked SVs to the analyses, providing a more comprehensive basis for functional prioritization and subsequent causal investigation.

### Haplotype linkage and diversification at structurally complex loci

Several of the strongest selection signals and SV candidates identified previously map to loci such as HLA, *AMYs*, and *APOBEC3* clusters (Raymond et al. 2005; Kidd et al. 2007; Perry et al. 2007,), where inversions, segmental duplications, and complex rearrangements co-occur, creating structurally complex regions (SCRs) that can hardly decompose into individual variants. At these loci, haplotypes form discrete units whose recombination behavior, population differentiation, and functional consequences have remained largely inaccessible to reference-based approaches, yet these SCRs offer a direct test of how structural complexity contributes to haplotype evolution. By integrating the assembly-based SV callset with pangenome graph topology (**Methods**) (Han et al. 2026, *companion paper*), we identified 2,259 SCRs larger than 10 kb across 537 haplotypes, comprising 1,776 CNVs, 44 INVs, and 439 complex SVs, of which 80.5% overlap protein-coding genes (**Supplementary Fig. 38** and **Supplementary Table 21**; **Methods**). One central question is whether structural differences within these regions co-segregate as stable haplotypic units, potentially maintained by recombination suppression, or are freely reshuffled across genetic backgrounds; the answer bears on how interactions among recombination, mutation, and selection affect the SCR evolution.

To address this, we used inter-flank LD, measured by the median pairwise *r*² between SNPs in the 100-kb flanking regions and the maximum multiallelic Lewontin’s *D’* between flanking SNP blocks, as a proxy of recombination activity across each SCR (**Methods**). Overall, inter-flank LD was broadly comparable between SCRs and size-matched genomic easy regions and generally declined with increasing region length (**Fig. 5a** and **Supplementary Fig. 39**). However, 139 SCRs showed exceptionally strong flanking LD supported by median *r*² values (empirical *P* < 0.05; 1,000 randomly sampled background regions), of which 103 (74.1%) remained significant after further accounting for relative genomic position (**Fig. 5a**; **Supplementary Table 21**), suggesting locus-specific evolutionary processes that maintain linkage between flanking haplotypes. At the well-known *AMY*s locus (SCR_612), elevated inter-flanking LD (maximum *D’* = 0.959; median *r*^2^ = 0.0284) coexists with extensive structural diversity and signature of recent positive selection at this locus (Perry et al. 2007; Bolognini et al. 2024; Yilmaz et al. 2024), illustrating that persistent flanking LD does not preclude extensive internal structural diversification.

**Fig. 5.**
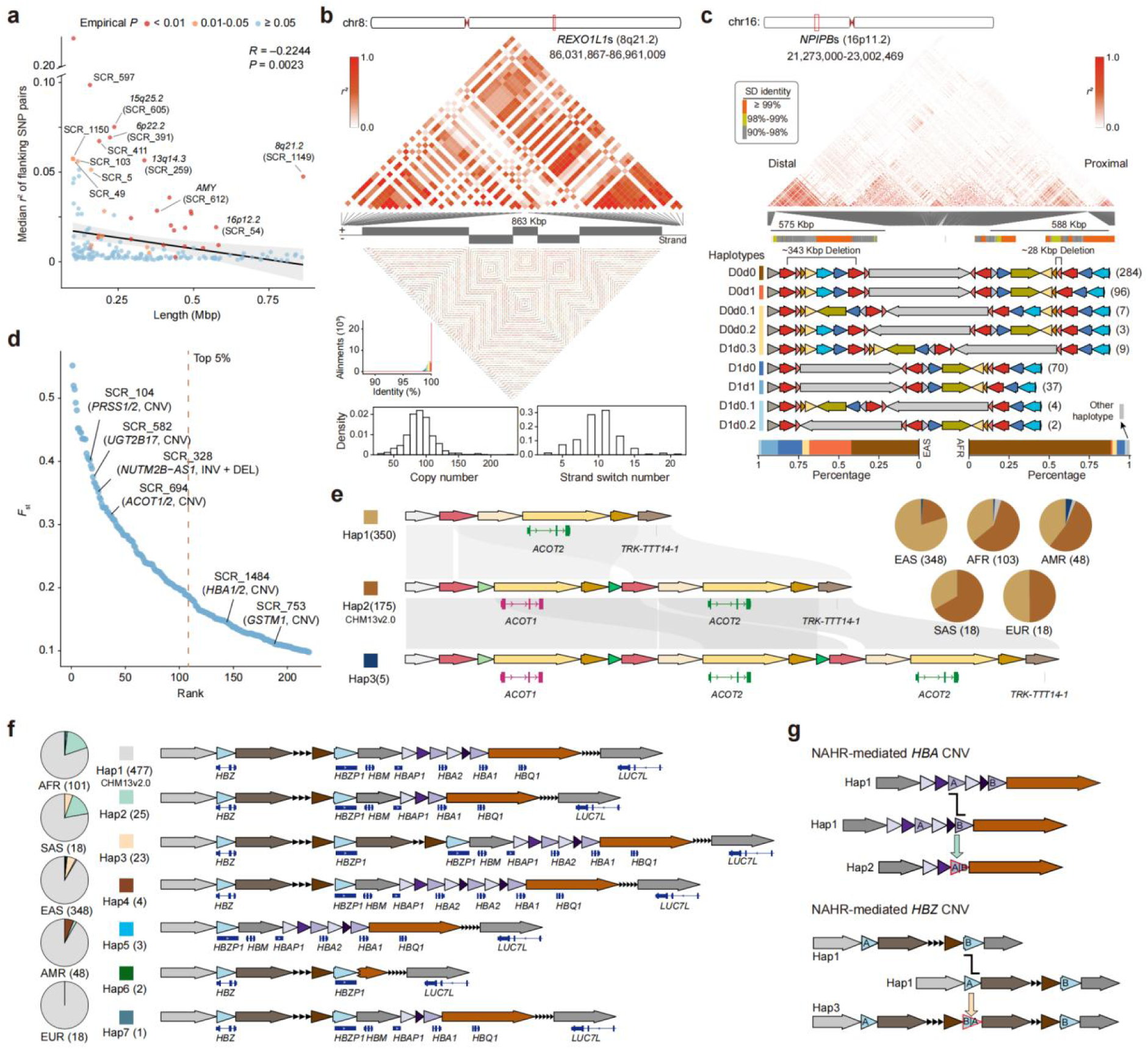
Haplotype structure and recombination features in SCRs. **a,** Relationship between flanking LD and the length of SCRs (100 kb−1 Mb). Each point represents an SCR, with flanking LD quantified as the median pairwise SNP *r*² across 100-kb flanking regions. Point colors indicate empirical *P* values calculated by comparing the observed median *r*² with those from 1,000 randomly sampled, matched easy regions. The black line represents the fitted linear regression, with shading indicating the 95% confidence interval. Pearson’s correlation coefficient (*R*) and the corresponding *P* value are shown. Loci with a maximum pairwise SNP *r*² > 0.8 across flanking regions are labeled. **b,** Flanking LD and internal structural architecture of the 8q21.2 VNTR. Top, LD heatmap of SNP pairs within the flanking 100-kb regions across 509 gapless assemblies. Middle, pairwise sequence identity of 863-kb region visualized using StainedGlass (Vollger et al. 2022b), with strand orientation of each assembly shown relative to CHM13v2.0. Bottom, distribution of copy number and strand-switch counts of the composite repeat unit across assemblies. **c,** LD patterns and non-singleton structural haplotypes at 16p12.2. Top, LD heatmap spanning the distal (575 kb) and proximal (588 kb) SCRs and the intervening region. Bottom, nine non-singleton structural haplotypes observed among 519 gapless assemblies, with principal bundle boundaries indicated by filled arrows. Haplotypes are named as D*x*d*y.z*, where *x* and *y* denote the presence (1) or absence (0) of the 334-kb and 28-kb deletions, respectively, and *z* indicates the inversion states within each D*x*d*y* haplotype. Haplotypes lacking the 334-kb deletion (D0) and those carrying it (D1) are ordered by AF; frequencies in EAS and AFR are shown as stacked bar plots. **d,** Population differentiation across SCRs. Hudson’s *F*_st_ between EAS and AFR populations was calculated for each SV site within SCRs; loci within the top 10% harboring common (MAF ≥ 0.05) large SVs with functional consequences affecting gene components are labeled. **e-f,** Structural haplotypes at the *ACOT1/2* cluster (**e**) and the α-globin cluster (**f**) identified in 536 and 534 gapless assemblies, respectively; pie charts indicate AFs of haplotypes by superpopulation. Two Hap6 haplotypes (C029-CHA-S09#Pat and HG00864_hap2) carry a 7.6 kb deletion (grey segment) encompassing *HBQ1*, which is depicted as a truncated arrow. **g,** NAHR-mediated gene copy-number changes at the α-globin locus. Top, unequal crossover between homologous segments involving *HBA1/2* (light purple) results in deletion of one *HBA* copy, generating Hap2. Bottom, unequal crossover between *HBZ* and *HBZP1* homologous segments (light blue) generates insertion of an *HBZ–HBZP1* chimeric gene, resulting in Hap3.

A particularly striking example is an 863-kb region on 8q21.2, one of the largest VNTR arrays in the human genome (Tyson et al. 2014; Logsdon et al. 2021) (maximum *D’* = 0.871; median *r*^2^ = 0.0475; **Fig. 5a−b**; **Supplementary Fig. 40a,b**). Haplotypes at this locus span 26–233 copies of a 12.2-kb repeat unit comprising a *REXO1L* pseudogene and multiple TEs, with frequent strand-orientation switches between copies (**Fig. 5b**; **Supplementary Fig. 40c**). Comparative analysis across ape genomes revealed rapid evolutionary turnover of the composite unit at this locus (**Supplementary Fig. 40d**). This locus is a recurrent neocentromere site (Hasson et al. 2011) sharing several features with centromeric arrays, including extensive TRs architecture, susceptibility to spontaneous DNA breakage (Saayman et al. 2023) and DNA hypermethylation (Gershman et al. 2022; Carty et al. 2026) (**Supplementary Fig. 41**). These parallels raise the possibility that DNA-repair mechanisms implicated at centromeres, including non-homologous end joining and break-induced replication (Maruta et al. 2024; Talbert and Henikoff 2010), may also facilitate intra-array structural diversification at this VNTR without disrupting the surrounding haplotype structure. However, the underlying mechanisms and whether meiotic recombination is directly suppressed at this locus remain to be established.

A mechanistically distinct example is the 16p12.2 locus, where two adjacent SCRs (∼575-kb SCR54, distal; 588-kb SCR108, proximal) encompass at least 14 structural haplotypes arising from the dynamic interplay of a ∼28-kb microdeletion, a ∼343-kb large deletion, and recurrent inversions mediated by widespread inverted SDs containing *NPIP* core duplicons (**Fig. 5c**; **Supplementary Fig. 42a**). This locus has been implicated in neurodevelopmental disorders, including autism and schizophrenia (Hempel et al. 2009; Girirajan et al. 2010). Notably, we found that the large deletion removes 76.9% of the homologous sequence in the distal region, reducing the sequence homology available for NAHR, consistent with the previously proposed protective effect against pathogenic microdeletion (Girirajan et al. 2010; Antonacci et al. 2010). The large deletion is nearly fivefold more frequent in EAS than AFR populations (26.5% vs 6.1%, **Fig. 5c**). Correspondingly, inter-flank LD of SCR54 (maximum *D’* = 0.924; median *r*^2^ = 0.0192) is substantially stronger in EAS than AFR, whereas no comparable difference is observed at the adjacent SCR108 (**Fig. 5c**; **Supplementary Fig. 42b,c**). Phylogenetic analysis of flanking sequences further revealed that most deletion-carrying haplotypes clustered within a distinct clade and exhibited stronger flanking LD than non-carrier haplotypes (**Supplementary Fig. 42d**, **43**), consistent with reduced genetic exchange involving deletion-carrying haplotypes.

### Population-stratified haplotypes across SCRs

To systematically quantify population differentiation across 2,111 autosomal SCRs, we identified individual SV sites within each SCR from PGR-TK-defined structural haplotypes and then estimated Hudson fixation indices (*F*_st_) for each structural haplotype and SV site between the EAS and AFR superpopulations (**Supplementary Table 21, 22**; **Methods**). Genes in the top 5% stratified SCRs are enriched for disease susceptibility, xenobiotic metabolism, and immune function (**Supplementary table 23**). Among the top 5% stratified regions, 31.5% contain CNVs (**Fig. 5d** and **Supplementary Fig. 44**; **Supplementary Table 21**), including *UGT2B17*, which was previously reported to be under positive selection in EAS with origins predating the human lineage (Xue et al. 2008; Saitou et al. 2018) (**Supplementary Fig. 45a**). Another example is a two-copy deletion haplotype at the *PRSS* gene cluster (**Supplementary Fig. 45b**), prevalent in non-AFR populations and associated with reduced risk of chronic pancreatitis (McCarroll et al. 2006; Masson et al. 2023).

Among the most strongly population-stratified signals is a common *ACOT1* deletion occurring at high frequency in EAS (AF = 0.813; **Fig. 5d,e**). *ACOT1* and *ACOT2* encode acyl-CoA thioesterases regulating intracellular lipid homeostasis (Brocker et al. 2010), and mouse knockout studies have shown that the loss of *Acot1* attenuates high-fat-diet−induced weight gain through increasing energy expenditure (Heden et al. 2023). Across 536 human haplotype-resolved assemblies, we identified eight structural haplotypes at the *ACOT1/2* locus, including the *ACOT1*-deletion haplotype (Hap1) and the two-copy configuration represented by T2T-CHM13 (Hap2), with distinct frequency distributions across populations (**Fig. 5e** and **Extended Data Fig. 4a**). Notably, the deletion polymorphism is also observed in chimpanzees, gorillas, orangutans, and macaques (**Extended Data Fig. 4b**; **Supplementary Fig. 46**). Phylogenetic analysis of the *ACOT* bundles indicated repeated loss of *ACOT1*, and distinct deletion breakpoints across species further supported repeated deletions (**Extended Data Fig. 4c–e**; **Supplementary Fig. 46**). Taken together, these analyses suggest that an ancient duplication at the *ACOT* locus was followed by recurrent, lineage-specific deletions across tested non-human primates, potentially mediated by NAHR. To investigate whether balancing selection played a role in maintaining this polymorphism, we calculated standardized unfolded β¹ (Siewert and Voight 2017) using high-confidence SNPs within Panmask-defined easy regions in APGp1-CHA (**Methods**). A cluster of 20 SNPs adjacent to the *ACOT1*-deletion breakpoint exhibit extreme β¹ scores exceeding the genome-wide 99th percentile and are in complete LD with the *ACOT1*-deletion haplotype (*r*^2^ = 1; **Extended Data Fig. 4f** and **Supplementary Fig. 47**), supporting the involvement of balancing selection in maintaining the *ACOT1/2* structural haplotypes. Additional population-stratified signals include exon copy variation at *CR1*, as well as complex rearrangements at *NUTM2B-AS1* and *NPHP1*, associated with capture and clearance of pathogens (Jacobson and Weis 2008), oculopharyngodistal myopathy (Gu et al. 2024) and nephronophthisis (Saunier et al. 2000), respectively (**Supplementary Fig. 48**).

Of the 2,111 SCRs, 51 regions contained GIAB-defined challenging medically relevant genes (CMRGs, v1.0) (Wagner et al. 2022). Among these, the 36-kb α-globin gene cluster contains CNVs at *HBA1* and *HBA2*, a primary determinant of α-thalassemia severity and the degree of malaria protection conferred (Higgs et al. 1989), making it one of the strongest and most geographically widespread targets of natural selection in the human genome (Lam and Jeffreys 2006; Hedrick 2011; He et al. 2025). Across 534 gapless assemblies, we resolved seven distinct haplotypes at the *α*-globin gene cluster, defined by recurrent CNVs, with strong population stratification (**Fig. 5f**). In addition to the well-characterized common *HBA2* deletion haplotype (Hap2, AF = 17.4% in AFR and SAS, **Fig. 5g**), associated with reduced risk of sickle-cell anaemia (May et al. 2007), we identified a distinct haplotype harboring an *HBA2* duplication (Hap4) in AMR and EAS, putatively arising through NAHR and observed exclusively in heterozygotes (**Fig. 5f**; **Supplementary Fig. 49a, 50**), a distribution consistent with the moderate dosage sensitivity and established constraints at the α-globin locus (**Supplementary Fig. 49b**) (Collins et al. 2022). Notably, Hap3 represents a common (AF = 0.06) haplotype in EAS and SAS, containing a duplication of the *HBZ/HBZP1* pseudogene arising through a single NAHR event (**Fig. 5g**; **Supplementary Fig. 51**). *HBZP1* carries a human-specific stop-gained variant (G→T, p.Glu7Ter), reducing the two-copy ancestral state to a single functional *HBZ* copy. Additionally, we found non-allelic gene conversion between *HBZ* and *HBZP1* restored an intact *HBZ*-like open reading frame of *HBZP1*, which was subsequently disrupted by a 4-bp frame-shift insertion. These events together generate haplotypes with zero to two functional copies, such that individuals carry between one and four functional copies (**Extended Data Fig. 5**). This configuration introduces strong dosage variation, with potential implications for ζ-globin expression during early erythroid development (King et al. 2021; Hardison 2025), and reveals how non-allelic exchange between paralogous segments contributes to previously uncharacterized haplotype diversity underlying functional gene copy-number variation.

### Assembly-derived panels improve short-read genotyping at challenging medically relevant loci

Next, we asked how much of the haplotype diversity resolved above can be carried over to SR-based genotyping, because SR sequencing remains the predominant platform for clinical and population genomic studies (Taliun et al. 2021; Bick et al. 2024; Carss et al. 2025). We assessed the practical gain from adding APGp1 haplotypes to the current HPRCy1+HGSVC3 panel and separated the effect of panel size from that of ancestry composition. We first performed pangenome-based SR genotyping using PanGenie (Ebler et al. 2022) across 1,273 samples selected from the 1kGP and Human Genome Diversity Project (HGDP) (**Supplementary Table 24**) (Bergström et al. 2020; Byrska-Bishop et al. 2022), using a pangenome graph of 538 assemblies from APGp1, HPRCy1, and HGSVC3 together with GRCh38 and T2T-CN1 (Yang et al. 2023a) (APGp1+; **Supplementary Table 25−27**; **Supplementary Fig. 52−53**; **Methods**). We detected an average of 27,296 SVs per individual, representing a mean increase of 287 SVs over the current HPRCy1+HGSVC3 pangenome graph (Logsdon et al. 2025) (APGp1−; **Extended Data Fig. 6a** and **Supplementary Fig. 54**). The largest relative gains were observed for rare variants (AF < 1%; mean increase 29.45%; **Supplementary Fig. 55**) and in low-mappability and SD regions (mean increase 2.13%; **Supplementary Fig. 56**). As expected, improvements were most pronounced in EAS, other Asian ancestry and Oceanian samples (**Extended Data Fig. 6b–c**; **Supplementary Fig. 57**). Because adding APGp1 simultaneously increased panel size and EAS representation, we separated their contributions using the same held-out samples across different reference panel sizes(**Methods**). We found that increasing panel size at a fixed 50:50 EAS composition improved genotyping in both ancestry groups, whereas varying ancestry composition at a fixed panel size shifted genotyping accuracy reciprocally between EAS and non-EAS samples (**Extended Data Fig. 6d–i**). Together, these results suggest that both increased panel diversity and size contribute to the gains in genotyping improvement following APGp1 inclusion.

We next applied Locityper (Prodanov et al. 2025) to genotype the 268 GIAB-defined CMRGs (v1.00) on CHM13v2.0, which are poorly resolved in GRCh38 or reside in highly repetitive regions (Wagner et al. 2022). Despite adding samples that are exclusively from EAS, APGp1 assemblies increased haplotype diversity at 61.6% of CMRGs by at least onefold relative to the graph without APGp1 (**Fig. 6a**). The proportion of haplotypes reconstructed at high-fidelity (quality value, QV > 45) rose from 30.6% to 43.5%, corresponding to an average of 2.36-fold reduction in genotyping error (**Fig. 6b**). Locus-level performance across the 268 CMRGs partitioned genes into three categories (**Methods**; **Supplementary Table 28**). Three loci, *SMN1*, *CANT1* and *IGHV3-21*, known to have compromised alignment fidelity even with long-read data (Cheng et al. 2022; Wagner et al. 2022; Schloissnig et al. 2025), remained refractory to accurate genotyping by Locityper under both tested panels (**Fig. 6c**). Accurate genotyping at these loci may therefore require direct assembly-based resolution. A further 54 loci (20.1%) were Panel-saturated, showing little further improvement on genotyping accuracy after APGp1 inclusion (**Supplementary Table 29**), indicating that common single-copy genes are well served by existing resources (**Fig. 6c**). Finally, the remaining 211 loci (78.7%) were classified as Panel-responsive, showing marked improvement upon APGp1 inclusion and enriched in immunity, metabolism, and neurological pathways (**Supplementary Table 29, 30**), with the proportion of haplotypes reconstructed at QV > 45 increased from 19.7% to 46.2% in EAS samples, compared with much smaller gains in non-EAS samples (**Fig. 6c−d**).

**Fig. 6.**
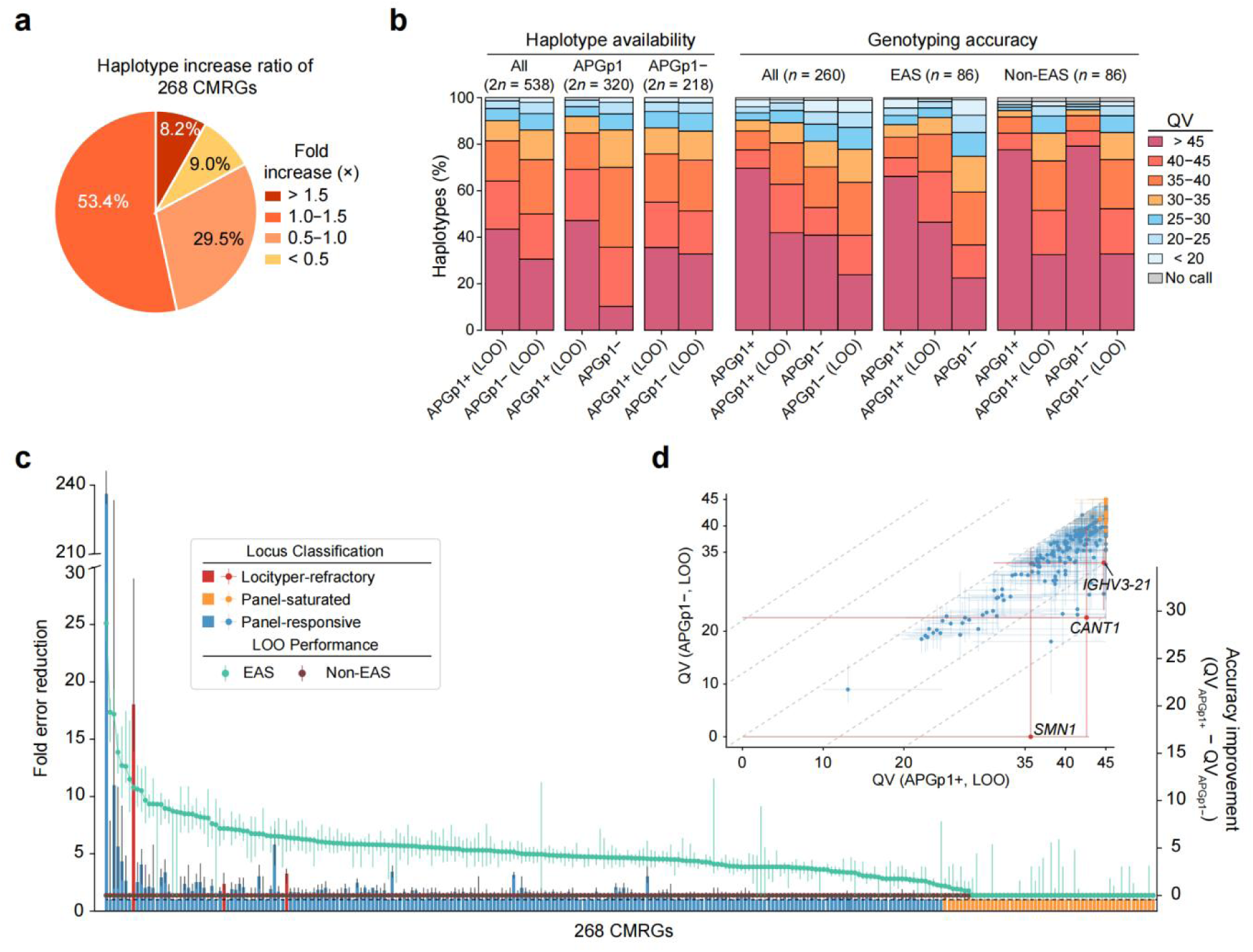
Haplotype panel enrichment improves genome-wide short-read genotyping across medically relevant loci. **a,** Fold increase in haplotype diversity across 268 CMRGs following integration of the 320 APGp1 EAS assemblies (APGp1+), expressed as the ratio relative to the APGp1− panel. **b,** Haplotype availability and genotyping accuracy across 268 CMRGs, quantified by variant-based QV using Locityper, shown for all samples (All), EAS samples and non-EAS samples. Panel definitions: APGp1+ = HPRCy1 + HGSVC3 + APGp1; APGp1− = HPRCy1 + HGSVC3; LOO, leave-one-out. **c,** Genotyping accuracy improvement across 268 CMRGs. Bar plots show the median fold error reduction (F_ER_), defined as the ratio of genotyping divergence under APGp1− to APGp1+, where F_ER_ > 1 indicates improvement, for 86 EAS (teal) and 86 non-EAS (crimson) samples. Genes are ranked by median EAS F_ER_ and coloured by locus category under the tested panels: Locityper-refractory (red), Panel-saturated (orange) and Panel-responsive (blue). The dashed line indicates F_ER_ = 1 (no improvement). Line plots show the median improvement in haplotyping accuracy (ΔQV) for EAS (green) and non-EAS (crimson) samples. **d,** QV differences across all 260 samples at 268 CMRGs between the two panels (APGp1+ and APGp1−). Genes are color-coded as above, with the three Locityper-refractory loci labeled with gene names.

One of the most prominent improvements was observed at *MUC1*, which encodes a glycoprotein essential for mucosal barrier function and harbors a highly polymorphic VNTR encoding 20-amino-acid repeats (Kirby et al. 2013; Pajic and Gokcumen 2026). Accurate genotyping at *MUC1* requires matching against haplotypes that span the full range of VNTR copy-number and sequence variation. Inclusion of the 320 APGp1 haplotypes improved genotyping accuracy by 17.5 QV (**Fig. 6c**), among the largest single-locus gains in the CMRG set. To further determine how panel size and ancestry composition contributed to genotyping improvements at individual loci, we extended the controlled panel comparisons to the 211 panel-responsive CMRGs (**Methods**). We found that 46 loci responded to panel-size alone, eight to ancestry-composition alone and 56 to both; the contributions at the remaining 101 loci could not be clearly resolved (**Supplementary Fig. 58** and **Supplementary Table 29**). Three representative loci illustrate the distinct effects identified by the controlled analysis. At *FSCN2*, increasing panel size from 40 to 160 individuals improved genotyping QV by 4.62 (95% CI, 2.42–7.97). At *PROZ*, changing ancestry composition while holding panel size constant improved QV by 3.16 (95% CI, 0.14–6.54). At *FLT4*, both panel expansion and ancestry composition contributed to improved genotyping, with ΔQV values of 4.71 (95% CI, 2.00–8.30) and 4.98 (95% CI, 1.73–7.66), respectively (**Supplementary Table 29**). Together, these results show that structural haplotype diversity captured by population-scale assemblies can be used to improve SR genotyping by providing larger and ancestry-matched reference panels.

## Discussion

By analyzing 536 haplotype-resolved assemblies in an assembly-native pangenome graph anchored on the T2T-CHM13 backbone, we show that assembly-derived haplotypes refine inference of human haplotype evolution at structurally complex loci. Assembly-based ARGs detect positive selection signals, including at *TCN2*, that are absent from matched SR-based ARGs, indicating that genealogical inference at these regions is sensitive to input haplotype completeness. Demographically calibrated selection scans of common biallelic SV identify 378 candidate SVs on positively selected haplotypes, more than half of which are absent from gnomAD v4.1 resources, highlighting candidate targets of selection that short-read resources have overlooked. At structurally complex loci, including *ACOT1/2*, the α-globin cluster and the 16p12.2 neuropsychiatric locus, NAHR, IGC and deletion-associated reduction in genetic exchange illustrate distinct mechanisms shaping structural diversification and population-stratified haplotype lineages. Structural analysis of 268 CMRGs further delineates where these gains can, and cannot, be propagated to SR-based genotyping.

These findings extend the characterization of human haplotype evolution established by the International HapMap (The International HapMap 3 Consortium 2010) and 1kGP (The 1000 Genomes Project Consortium et al. 2015), which characterized LD, recombination, and selection across the SR-accessible genome (Ebert et al. 2021). Several phenomena examined here, including inversion-mediated recombination suppression (Bansal et al. 2007; Hoffmann and Rieseberg 2008; Porubsky et al. 2022), NAHR-driven structural diversification (Ottaviani et al. 2014; Carvalho and Lupski 2016; Collins and Talkowski 2025), and deep coalescence at the HLA region (Leffler et al. 2013; Bitarello et al. 2023; Fortier and Pritchard 2025), have been the subjects of substantial prior works. While prior work might have been constrained by SR limitations, population-scale haplotype-resolved assemblies now enable better quantification of these effects. The empirical support for sequence-associated recombination propensity at duplicated loci, the identification of selection signals in assembly-derived genealogies, and the recovery of population-stratified haplotype lineages at SCRs each depend on the haplotype completeness or accuracies that assemblies provide.

Several alternative interpretations of these findings warrant explicit consideration. The 378 candidate SVs on putatively positively selected haplotypes were identified using cross-population statistics that depend on variant ascertainment power, which may differ across cohorts. Independent selection scans in 1kGP replicated 132 of 248 testable candidates, and external SV resources (1KCP, the 1kGP long-read cohort and UK Biobank) provide complementary evidence at representative loci, including *SLC19A2* and *EDARADD-LGALS8*. The correlation in recombination rate between fixed SD pairs is significant but modest; its persistence across interchromosomal pairs, which share no local genomic context, argues against pure technical confounding. Observed crossover events from orthogonal spermtyping or pedigree data would also strengthen conclusions drawn from recombination analyses. The elevation of TMRCA across the HLA region in assembly-based ARGs replicates is reproducible across inference methods, with broadly comparable TMRCA distributions across non-HLA regions arguing against a general upward bias in assembly-based estimates.

This study has several limitations that motivate specific next steps. Many downstream population-genetic analyses, including recombination rate estimation, ARG inference and selection scans still require variants to be projected onto a linear coordinate system, a step that reintroduces, albeit in reduced form, the reference-anchoring bias that assembly-native framework was designed to overcome. Variants that cannot be readily represented on a linear backbone may be dropped or collapsed, and nested alleles in complex bubbles are sometimes masked out, meaning the gains we report here likely represent a conservative lower bound on what assembly-native analyses can ultimately achieve. Primary ARG inference and SV selection scans were performed in unrelated APGp1-CHA samples, and replication in larger and more diverse cohorts with comparable sample size will be needed to establish the robustness and generality of these signals across populations. Most of the 378 candidate adaptive SVs lack direct functional validation, and experimental follow-up, including CRISPR-based interrogation at strong candidates such as *SLC19A2* and *EDARADD-LGALS8*, will be needed to establish functional roles in adaptation. In addition, population-genetic statistics, evolutionary models, and simulation frameworks for SVs remain less developed than those for SNPs. Even with assembly-derived haplotypes, using ARGs reconstructed solely from small variants can only detect a few SVs, all of which are within SCRs (see ARG-based inference of long-spanning clades using DoLoReS in **Supplementary Information**, **Supplementary Fig. 59**). This highlights the need to explicitly incorporate SVs into genealogical inference. Further methodological advances may improve selection inference and refine effect-size estimates by directly modeling structural alleles and complex structural haplotypes rather than relying on linked SNPs as proxies.

Our CMRG analyses extend this perspective to clinical genomics: while much of the structural variation at clinically relevant genes can be recovered from SR data with improved reference panels, a subset of loci remain refractory to Locityper under the tested panels, highlighting the value of haplotype-resolved sequencing for accurate genotyping. Together, population-scale haplotype-resolved assemblies, T2T reference and pangenome graph methods make it increasingly feasible to study and incorporate structurally complex sequences into human evolutionary and medical genomics.

## Methods

### Ethics and consent

As documented in the companion resource study (Wu et al. 2026), the APGp1 resource study was conducted in accordance with the Declaration of Helsinki and approved by the relevant ethics committees at the following institutions: the Fourth Affiliated Hospital of Zhejiang University School of Medicine (K2022126); the Second Affiliated Hospital of Zhejiang University School of Medicine (2022-0699); the People’s Hospital of Xinjiang Uygur Autonomous Region (KY2023020305); Shanxi Provincial People’s Hospital (2023-08); the First Affiliated Hospital of Guangxi Medical University (2022-K037-01); the Third People’s Hospital of Tibet Autonomous Region (202204); Huaihua City Maternal and Child Health Care Hospital (202204); the Affiliated Hospital of Guizhou Medical University (2023-022); the Second Affiliated Hospital of Heilongjiang University of Chinese Medicine (2022-K244); and the Kunming Institute of Zoology, Chinese Academy of Sciences (KIZRKX-2025-002). The resource was also generated in compliance with the Guidance of the Ministry of Science and Technology of China for the Review and Approval of Human Genetic Resources, with approval from the Human Genetic Resources Administration of China under registration numbers 2026BAT00614 and 2026BAT00479.

Participants provided written informed consent for biological sample collection and the generation and academic sharing of genomic information. Participating parents provided separate written informed consent. For participants younger than 18 years, consent was obtained from legal guardians together with assent from the participants. Access to APGp1 raw sequencing data is controlled through the APG Data Access Committee, as detailed in Data Availability. HPRCy1 and HGSVC3 assemblies were obtained from previously published public resources (Liao et al. 2023; Logsdon et al. 2025).

### Cohort composition and sample selection

The APGp1 resource comprises 160 East Asian male participants, including 152 recruited in China and eight recruited in South Korea (Wu et al. 2026). Male participants were selected to enable Y-chromosome assembly alongside the autosomes and chromosome X. Participants reported being in good health and having consistent ethnic and regional ancestry across three generations. Population labels were based on self-reported identity; Han Chinese regional labels additionally incorporated reported ancestral origins. These labels were distinguished from the population groupings used in the present genetic analyses.

We combined the 320 APGp1 haplotypes with 216 haplotypes from HPRCy1 and HGSVC3. Sample provenance, assembly versions, population labels and their sources, sex, relatedness and analysis-specific inclusion are provided in **Supplementary Table 1, 5**.

### Sequencing and assembly overview

Sampling, sequencing and assembly of the 160 APGp1 male individuals are described in detail in the companion resource study (Wu et al. 2026) and summarized here. Briefly, peripheral-blood DNA was sequenced using PacBio HiFi (mean 51.4×), ONT (mean 130×, including 62.0× from reads >100 kb) and PCR-free MGI short-read sequencing (mean 111.6×), supplemented with MGI Hi-C data (mean 188.6×). Parents of 142 individuals were sequenced with short reads (MGI, mean 115.4×). Haplotype-resolved assemblies were generated with hifiasm using HiFi and ultra-long ONT reads, with parental short-read data informing phasing for 142 individuals and Hi-C data for the remaining 18. Complementary Verkko and Hi-C-phased assemblies were incorporated for trio-informed individuals, followed by gap filling, structural curation and polishing as described by Wu et al. (2026).

Assembly quality was evaluated using consensus quality values (median diploid QV, 64.5) and assembly contiguity (median contig N50, 144.3 Mb) by Merqury. For trio-informed individuals, phasing accuracy was assessed using parental k-mers with yak *trioeval*. Mean switch error rates were 0.64% and 0.34% for maternal and paternal assemblies, respectively; the corresponding Hamming error rates were 1.68% and 0.68%. Parental information contributed to both assembly phasing and these k-mer-based assessments.

HPRCy1 assemblies were originally generated using trio-hifiasm with HiFi and parental Illumina data (Liao et al. 2023), whereas HGSVC3 used HiFi–ONT hybrid assembly with Verkko and complementary hifiasm assemblies, phased using Strand-seq through Graphasing (Logsdon et al. 2025). Assembly strategies, accession numbers, versions and available QC metrics for all samples are provided in **Supplementary Table 1**.

### Pangenome construction and data processing

#### Pangenome construction

We used a total of 539 haplotype-resolved assemblies throughout our analyses, including T2T-CHM13v2.0, T2T-CN1v1.0, GRCh38 and 536 assemblies from 268 diploid samples (**Supplementary Table 1**). All assemblies were hired to construct global pangenome graphs using Minigraph-Cactus (v2.7.2) (Hickey et al. 2024) and assign T2T-CHM13v2.0 as the backbone. Unanchored contigs and mitochondrial assemblies were excluded from graph construction. For data comparisons between SR-based and assembly-based analysis (see **Supplementary Methods**), we constructed the APGp1 pangenome following the same pipeline. Specifically, for pseudoautosomal regions (PARs), fragmented assemblies observed in some HPRCy1 and HGSVC3 samples were addressed by aligning contigs to CHM13v2.0 PARs using Minimap2 (v2.26) (Li 2021). Alignment intervals separated by < 50 kb were merged, and contigs shorter than 20 kb were excluded. Samples were excluded from downstream pangenome construction if either haplotype covered <90% of the reference PARs. Finally, 258 samples for PAR1 and 263 for PAR2 were retained for downstream analysis. For non-PAR regions of chromosome X and chromosome Y, all 331 chromosome X and 211 chromosome Y were included in the final analysis.

#### Variant calling and post-processing

Variants on each sampled haplotype were identified using the Minigraph-Cactus decomposition strategy using “vg deconstruct”, with large (>100 kb) and nested indels being removed using “vcfbub”. After masking variants overlapping with centromeric and telomeric regions, the resulted VCFs (bubble vcf) were subsequently processed using the VCF preparation pipeline (https://github.com/eblerjana/genotyping-pipelines/tree/main/prepare-vcf-MC), together with an SV collapsing workflow (https://github.com/Han-Cao/collapse-bubble/tree/pangenie-pipeline). Briefly, bubbles with >20% missing alleles (“.”) across haplotypes were removed. Remaining bubbles were decomposed to enumerate all nested variant alleles (decomposed vcf), while recording the IDs of nested alleles (in bubble vcf) in the INFO field. To further resolve long replacement-like alleles into primitive variant records when the alternative and reference sequences differ at multiple individual nucleotide positions, variants in the decomposed VCF were further fully decomposed and normalized by vcfwave (v1.0.13) (Garrison et al. 2022). This step resolves nucleotide-level differences embedded within complex graph alleles into individual records and therefore increases the number of SNP and indel records without additional variant discovery (**Supplementary Fig. 2**). Redundant SVs within the same bubble were merged, and overlapping variants were concatenated with their genotypes combined, yielding a deduplicated, non-overlapping variant set (final decomposed vcf). The bubble-level ID INFO annotations were subsequently updated to reflect the merged variant IDs. All these sequence-resolved SV alleles were then annotated based on their sequence features using SVAN (https://github.com/REPBIO-LAB/SVAN) with default parameters. Finally, a custom script was used to convert the pangenome-derived VCF into a standard phased VCF format for downstream analyses.

### Variant mask and stratification

For all variant callsets, telomeric and centromeric regions were first masked using the CHM13v2.0 telomere and centromere annotations (https://github.com/marbl/CHM13) to avoid artifacts arising from poor alignments and low-confidence variant calls. Genome-wide stratification into easy (SR-accessible) and difficult (SR-inaccessible) regions was then performed using the Panmask (Li 2025) lenient pm151a-v2 file (https://zenodo.org/records/15683328). For selection analyses, a more stringent mask file (pm151b-v3) was applied to further exclude low-complexity regions longer than 18bp identified by SDUST (Li 2021), which are prone to spurious or non-uniquely coalescent variants.

Where indicated, additional whole-genome stratifications defined by the Genome in a Bottle (GIAB) consortium (Dwarshuis et al. 2024) were applied, including the T2T-CHM13 difficult-region mask (v3.6; https://ftp-trace.ncbi.nlm.nih.gov/ReferenceSamples/giab/release/genome-stratifications/v3.6/CHM13@all/Union/CHM13_alldifficultregions.bed.gz) and the T2T-CHM13 short-read accessibility mask (https://s3-us-west-2.amazonaws.com/human-pangenomics/T2T/CHM13/assemblies/annotation/accessibility/combined_mask.bed.gz).

### Haplotype phasing and comparison

#### Reference panel and recombination maps

The CHM13-native SR-based reference panel for 3,202 samples from the 1kGP was obtained from https://s3-us-west-2.amazonaws.com/human-pangenomics/index.html?prefix=T2T/CHM13/assemblies/variants/1000_Genomes_Project/chm13v2.0/Phased_SHAPEIT5_v1.1/. The corresponding averaged and scaled genetic maps were obtained from https://zenodo.org/records/14891074. Statistical phasing was conducted separately for each chromosome. Downstream analyses were restricted to autosomes because of the highly unbalanced sex composition of the samples and the uneven quality of SR-based variant discovery on sex chromosomes.

#### Trio-based phasing for benchmarking callset

For 136 evaluated APGp1 trios with available GATK-based variant calls, the pedigree-informed phase was generated using SHAPEIT5 (v5.1.1) *phase_common_static* with “-*-pedigree ${trio.fam}*” (Hofmeister et al. 2023). SNPs and small indels from the corresponding SR-derived callset were combined with SVs genotyped from the short reads of probands and parents using PanGenie and the HPRCy1+HGSVC3 pangenome panel (Logsdon et al. 2025), allowing different variant classes to be evaluated across phase estimates. This approach leverages Mendelian transmission constraints to resolve haplotypes in offspring. The resulting phased VCFs provide high-confidence phase assignments, particularly for heterozygous transmission sites in offspring where parental information enables unambiguous phasing. These trio-informed haplotypes were treated as a ground truth (validation) set for benchmarking the performance of statistical phasing and assembly-derived physical phasing approaches. Notably, all 136 native assemblies were phased using parental information. Parental data therefore contributed to both the assemblies and the pedigree-informed reference, and their comparison measures pedigree concordance rather than independent assembly accuracy.

#### Panel-based statistical phasing for SR-derived callset

For all 160 APGp1 individuals, SR-derived variants were first phased at sites represented in T2T-CHM13-native 1kGP 3,202 reference panel (Lalli et al. 2025), using SHAPEIT5 (v5.1.1) (Hofmeister et al. 2023) *phase_common_static* with specified parameter “*--reference ${reference_panel.bcf}*”. These in-panel SR phase estimates were then fixed as a scaffold while the full SR-derived callset was phased using “*--scaffold ${scaffold}*”, extending phase assignment to variants absent from the panel. Missing genotypes were imputed during phasing. The resulting phased VCFs were used for performance comparisons between SR- and assembly-derived haplotypes, including switch error rate (SER), flip error rate (FER). The pedigree benchmark used the 136 probands shared by these datasets.

#### Scaffold-based statistical rephasing of assembly-derived callsets

To hold variant discovery constant, we performed scaffold-based statistical phasing for assembly-derived callset of the same 160 APGp1 individuals using SHAPEIT5 (Hofmeister et al. 2023) *phase_common_static* with the parameter “*--scaffold ${scaffold}*”. Assembly-native phasing information from variants present in the 1kGP panel and without missingness was used as a scaffold to guide phasing. The resulting phased VCFs were used to evaluate phasing performance relative to assembly-derived haplotypes at matched heterozygous sites after excluding all alleles used as scaffolds by SER and FER.

#### Estimation of switch and flip discordance

Phasing concordance was evaluated using standard metrics, including the SER and FER. SER was defined as the proportion of heterozygous variants that are incorrectly phased relative to the preceding heterozygous site, whereas FER was defined as the proportion of consecutive heterozygous variants exhibiting back-to-back switch errors. Variants shared between the statistically phased callset and assembly-derived callset were identified using BCFtools (v1.22) (Danecek et al. 2021) with “*isec -c none*”, and used for downstream evaluation against SR-based phased callset generated by trio-based strategy. For scaffold-based statistical rephasing of the assembly-derived callset, we evaluated the resulting haplotypes against the assembly-derived haplotypes, which served as the validation set. SER and FER were computed for each individual using WhatsHap (v2.8) (Martin et al. 2016) with parameters “*whatshap compare --sample ${sample} --switch-error-bed --longest-block-tsv --tsv-pairwise*” (**Supplementary Table 4**).

#### Variant-class-specific isolated flips

An isolated flip was defined as a maximal run of exactly two consecutive switches flanking a single heterozygous variant marker. For each variant class (SNPs, indels and SVs, with SVs further classified as insertions, deletions or other SVs), the isolated-flip rate was calculated as the number of isolated-flip centres divided by the total number of evaluated variant markers in that class.

### Linkage disequilibrium and haplotype structure

#### Assessment of genetic relatedness

Autosomal biallelic SNPs from 268 diploid samples across APGp1, HGSVC3 and HPRCy1 were merged, and genetic relatedness was assessed using KING (v2.3.2) (Manichaikul et al. 2010). Related pairs closer than third-degree relatives were identified using the recommended kinship coefficient threshold (0.04425−0.354). In total, 13 related pairs were identified (**Supplementary Table 5**). Based on SNP count, missingness, and the fraction of QC-passed biallelic SNPs with MAF > 0.01, 10 samples (5 APGp1 and 5 HGSVC3) were excluded. The final dataset comprised 258 unrelated individuals for downstream population genetic analyses.

#### LD decay and haploblock identification

LD decay was calculated for all pairs of phased autosomal SNPs with MAF ≥ 0.01 using PopLDdecay (v3.43) (Zhang et al. 2019) with following parameters: “*-MaxDist 100 -InVCF ${vcf} -OutType 2*”, specified for unrelated samples belong to each 1kGP-defined superpopulation and East Asians in APGp1 (EAS-APGp1). We identified autosome-wide haploblocks for different variant call sets comprising different classes of variants (SNP-only, SNP-Indel and SNP-Indel-SV). For each call set, variants with MAF ≥ 0.01 were retained using PLINK (v1.90b7.2) (Purcell et al. 2007). Haplotype blocks were then inferred based on LD statistics (confidence intervals of *D*′) following the definition of Gabriel et al. (2002), using common variant with MAF ≥ 0.05 and the parameters “*--vcf ${VCF} --blocks-min-maf 0.05 --blocks-max-kb 10000 --blocks ’no-pheno-req’*” applied separately to each chromosome. Block identification was performed using original assembly-derived and statistically phased SR-derived callsets from unrelated individuals. Centromeric and other predefined masked intervals contained no variants and therefore contributed no direct information to block inference. Masked bases were excluded from haploblock-coverage calculations, which were restricted to the predefined analyzable genomic intervals. Identical parameters and genomic coordinates were used across analyses to ensure direct comparability. To capture local LD structure changes upon integrating the full-variant spectrum (**Fig. 1d**), we inferred IBD-defined block segments using HaploBlocker (v1.7.2) (Pook et al. 2019) with parameters “*target_coverage = 0.999, min_share = 0.99, window_size = 8, overlap_remove = TRUE*”. HaploBlocker leverages linkage among neighboring variants to improve delineation between identity-by-state and identity-by-descent relationships (Pook et al. 2019). Each segment is defined as a run of contiguous markers shared by a group of haplotypes with locally matching sequences, and thus similar LD structure. As HaploBlocker accepts only SNP input, we recoded SVs and indels by converting reference alleles to “A” and alternative alleles to “T”.

#### SV linkage with GWAS hits and QTLs

We used GWAS hits from GWAS catalog (Cerezo et al. 2025) (version: 2025-09-04; https://www.ebi.ac.uk/gwas/docs/file-downloads) and QTL sites from GTEx v10 (The GTEx Consortium 2020) (https://www.gtexportal.org/home/downloads/adult-gtex/qtl), Coordinates were lifted from GRCh38 to CHM13v2.0 using LiftOver (Hinrichs et al. 2006). We used “*bcftools isec -c none*” to intersect matched alleles in both callsets.

#### SV-centric linkage disequilibrium analysis

We calculated pairwise *r*² between each common (MAF ≥ 0.01) biallelic SV and nearby biallelic short variants (< 50 bp) within sliding windows of 50 kb, 100 kb, 250 kb, 500 kb and 1 Mb using PLINK (v1.90b7.2) (Purcell et al. 2007). We also assigned common biallelic SVs to haploblocks defined by PLINK to classify in-block and out-of-block SVs. VCF files were converted to PLINK format prior to LD computation. For stratified analysis, the CHM13v2.0 genome was partitioned into GIAB-defined difficult and easy regions.

### Recombination rate estimation

We estimated fine-scale recombination rate along 22 autosomes of 99 unrelated APGp1-CHA samples with Pyrho (Spence and Song 2019) (https://github.com/popgenmethods/pyrho/tree/master/pyrho). Biallelic SNPs from the SR-derived and pangenome-derived callset (see Variant calling and processing) were used, respectively. Population demographic history between 100 and 5 × 10^5^ generations ago was inferred using SMC++ (v1.15.2) (Terhorst et al. 2017) (https://github.com/popgenmethods/smcpp). We assumed the mutation rate to be 1.25 × 10^−8^ and treated segments exceeding 100-kb without called variants as missing. As suggested in Pyrho, the lookup table was calculated with Moran approximation with an initial haplotype size = 300 and then downsampled to 198. The inference was run in unphased mode with “block penalty = 35, window size = 60”. Because we used the unphased mode of Pyrho for more robust recombination map inference, recombination map benefits directly from the expanded assembly-based variant call but not the haplotype phase.

### PRDM9 binding-site predictions

To identify potential PRDM9 binding sites across the CHM13v2.0 reference genome, we used FIMO (v5.5.7) (Grant et al. 2011) with “*--thresh 1e-4 ${motif} chm13v2.0.fa*” to scan DNA sequences matching the canonical degenerate13-mer motif “CCNCCNTNNCCNC” (Myers et al. 2008) and seven high-confident PRDM9-A/-B binding motif (Human1−Human7) (Altemose et al. 2017). According to the original description from Altemose et al. (2017), Human7 motif were regarded as a high-affinity binding-motif of the PRDM9-B allele.

### Recombination landscape comparison with CHM13-native 1kGP maps

We compared our inferred recombination landscape of APGp1-CHA with the published CHM13-native 1kGP inferred maps by Lalli et al. (2025). To assess the consistency among maps by Spearman correlation coefficient, 1,000 coordinates per autosome were randomly sampled for recombination rates, followed by filtering to remove inaccessible positions or extremely large values (defined by 1,000 folds of average recombination rate) in either map. Using the definition from Halldorsson et al. (2019), a recombination hotspot was defined by having a recombination rate ten-fold higher than the chromosome-wide average. As window sizes of pyrho maps are highly dependent on SNP density, we used a fixed-length non-overlapping window of 1 kb to avoid data batch effect. A window was classified as a hotspot if it contained any genomic span with a recombination rate exceeding ten times the chromosome-wide average. To investigate enrichment of recombination hotspots at PRDM9 binding motifs, we generated a null distribution of 1,000 replicates by counting hotspot-motif overlaps after shuffling. As PRDM9 binding motif distribution could be uneven on the chromosome, we performed block-wise shuffling (block size = 100 kb) of motif coordinates to preserve local motif density.

### Recombination rates in segmental duplications and inversions

For genome-wide identification of SDs, we combined SD annotations from CHM13v2.0 (https://s3-us-west-2.amazonaws.com/human-pangenomics/T2T/CHM13/assemblies/annotation/chm13v2.0_SD.full.bed) with fixed SDs (AF = 1) identified in each assembled haplotype using panSD (Han et al, 2026, unpublished). Pairwise alignments between SD sequences were further checked using MAFFT (https://mafft.cbrc.jp/alignment/server/index.html) (Katoh et al. 2019), and sequence divergence was estimated as pairwise proportional distance corrected using the Jukes-Cantor formula. Association of recombination rate between copies were calculated using Spearman’s rank correlation with segment length and Juke-Cantor distance controlled as covariates and clustering structure of one/many-to-many SDs being controlled (**Supplementary Table 7**), for all SDs identified above and a subset of SDs with length ≥ 10 kb. For 95% CIs, each subset’s G clusters were sampled G times with replacement in 9,999 bootstrap replicates, with ranks and covariate adjustment recalculated each time; intervals were the 2.5th and 97.5th percentiles. We separately generated 9,999 genomic-control datasets by drawing one uniformly sampled feasible integer translation per cluster per chromosome. The genomic-reference P value was (b + 1)/(9,999 + 1), where b was the number of control correlations whose absolute value was at least as large as the observed correlation.

For inversion analyses, we used a comprehensive inversion callset identified across 536 haplotypes, as described in the companion study (Wu et al. 2026). Briefly, inversions were identified relative to T2T-CHM13v2.0 using three complementary callers: PAV (v0.9.1) (Ebert et al. 2021), SVIM-asm (Heller and Vingron 2021) and LGvar (https://github.com/YafeiMaoLab/LGvar). Calls overlapping centromeres or their 5-Mb flanking regions were excluded. Calls sharing ≥50% reciprocal overlap were consolidated, prioritizing PAV, SVIM-asm and LGvar, in that order. Balanced inversions with clearly resolved breakpoints were retained, whereas unresolved overlapping or nested inversions were classified as complex regions. All retained large inversions (≥10 kb) were manually validated and their breakpoints refined using sequence alignments, dot plots spanning each inversion and its 50-kb flanks, and SafFire. The inversion calling pipeline was benchmarked against a published multi-technology callset in 41 shared individuals (Porubsky et al. 2023), recovering 71.9% (97/135) of previously reported large inversions. Selected East Asian-specific inversions were further validated using phased ONT read alignments and, where available, Bionano optical maps. We focused on inversions ≥1 kb in length with MAF ≥ 0.1 in the APGp1-CHA population. To assess recombination patterns, inversion-associated recombination rates were first compared against two baselines: (i) chromosome-wide average recombination rates and (ii) matched control segments of equal length randomly sampled from accessible regions on the same chromosome. To better control possible covariates, we generated a control set for each inversion by sampling 3,000 type (ii) segments and picking the 20 candidates with the shortest Mahalanobis distance in GC content, repeat content and position along the chromosome arm, with no two of the 20 overlapping to avoid repeat sampling. The geometric mean of the recombination rates of those 20 controls was taken and compared with the corresponding inversion. We also compared each inversion with its local flanks, which are two windows of the same length as the inversion, starting 10, 20 or 50 kb beyond its upstream and downstream breakpoints, shifted outward in 5-kb steps if they overlapped another inversion. *P* values were calculated from Wilcoxon signed-rank tests on per-inversion log ratios of inversion rate to control rate, and rate ratios were Hodges-Lehmann estimates with 95% CIs obtained by inverting the same test.

### Recombination rate decay around PRDM9 binding motifs

Two sets of PRDM9 binding motifs were used to profile recombination rate decay: Motif Human1−Human6 were aggregated to represent the common PRDM9 A-type binding motif, while motif Human7 was treated as PRDM9-B preferred binding motif. Motifs were restricted to autosomes and sites within SR-accessible regions for reliability and reproducibility. Using fine-scale recombination maps inferred in this study, the motif center was defined as the midpoint of the motif interval and a symmetric window of ±8 kb was divided into 50 bp steps, and recombination rates were sampled at each step. Rates were normalized by genome-wide mean recombination rate for each population and aggregated across all motif instances. For each step, the mean recombination rate and corresponding 95% confidence interval (mean ± 1.96 × s.e.m.) were calculated.

### Ancestral recombination graph inference

Ancestral recombination graphs (ARGs) were inferred from both assembly-derived and SR-derived datasets. To polarize variants, we used an eight-way great ape multiple sequence alignment (Yoo et al. 2025), in which the reconstructed human-chimpanzee common ancestor sequence was treated as the ancestral state (see **Supplementary Methods**). Population-averaged, masked recombination maps generated by Pyrho (Lalli et al. 2025) were applied during ARG inference. ARGs were constructed using tsinfer (Kelleher et al. 2019) (https://github.com/tskit-dev/tsinfer) and dated with tsdate (Pope et al. 2026) (https://github.com/tskit-dev/tsdate), assuming a mutation rate of 1.25 × 10^−8^ per site per generation. For the HLA region, ARGs were additionally inferred using SINGER (Deng et al. 2025) (https://github.com/popgenmethods/SINGER) and Relate (Speidel et al. 2019) (https://myersgroup.github.io/relate/) with a diploid effective population size of 20,000 and the same mutation rate.

All non-SNP variants were excluded prior to ARG inference. Multi-allelic SNPs and sites with unknown ancestral states were retained for tsinfer analysis but excluded from SINGER and Relate analysis. SNPs with missing genotypes were removed for SINGER and Relate but partially retained for tsinfer (see **Supplementary Methods**). The SR-derived dataset, which was imputed during phasing, was not subjected to additional missingness filtering. For the assembly-derived dataset, individuals with ≥5% missingness on any autosome were excluded, followed by removal of variants with >10% missingness.

### ARG-based positive selection scan

We adapted the selection statistic of Speidel et al. (2019) to operate on tree sequence representations implemented in tskit (Wong et al. 2024). Primarily, this adaptation enabled support for polytomies in local genealogies and allowed for cases in which a single SNP maps to multiple nodes within a tree. Method performance was evaluated using ARGs inferred by tsinfer from simulated data, including positive selection scenarios generated with SLiM (Haller et al. 2026) and neutral demographic models simulated with stdpopsim (Adrion et al. 2020) (https://github.com/popsim-consortium/stdpopsim) using msprime (Baumdicker et al. 2022) (https://github.com/tskit-dev/msprime) (see **Supplementary Methods**).

We filtered out all positive selection signals that met one of two criteria: (1) the flagged SNP or corresponding local tree is located within 35 kb of a “large gap” (defined as a ≥ 10-kb interval without any SNPs), or (2) the mutation mapping ratio of the tree is ≥ 2.5. The mutation mapping ratio of a tree was computed as the number of nodes with mutations mapped to them, divided by the number of unique SNPs within the region spanned by the tree. Lower ratios indicate greater consistency between observed SNPs and the inferred genealogical structure.

### Balancing Selection in the MHC region

Using the constructed ARGs in the HLA region (see **Supplementary Methods**), we calculated the average pairwise TMRCA for every non-overlapping 1-kb window, assuming a generation time of 25 years. We used a 12 Mya threshold to get putative balancing selection signals in the assembly-derived ARGs and scan for protein-coding genes overlapping with the signals.

### Positive selection scan of SVs

To perform a genome-wide scan for positive selection on SVs, we polarized all SNPs and SVs with MAF ≥ 0.05 into ancestral and derived states in VCF format (**Supplementary Methods**). We focused on biallelic SVs and applied five complementary summary statistics.

First, we used PBScan (Hämälä and Savolainen 2019) to compute frequency-based population branch statistics (PBS) across APGp1-CHA, AFR, and other non-EAS/AFR populations. PBS value was calculated for each SV and SNP windows with 100 SNPs with 50 SNP steps. Next, we applied selscan (v2.0.0) (Szpiech 2024) to calculate four haplotype-based statistics: iHH12 within the APGp1-CHA population, and cross-population XP-EHH and XP-nSL between APGp1-CHA and AFR. Genetic maps used in selection scans were derived from population-averaged recombination map using predictGMAP (https://github.com/szpiech/predictGMAP) with parameters “*--out ${predicted_map} --query ${variant_pos} --ref ${chm13_1kgp_averaged_map}*”. Raw scores for each variant were normalized using the companion tool norm (v1.3.0) (Szpiech 2024) with default parameters. Normalized scores for XP-EHH, XP-nSL and iHH12 scores were ranked without transformation. For each statistic, SV sites and 100-kb SNP-windows were ranked genome-wide to identify the top 5% outliers, and corresponding empirical *P*-values were calculated. SVs were initially nominated when both the focal SV site and its corresponding SNP window fell within the top 5% for the same statistic. Site and regional scores were then calibrated separately against neutral simulations under a fitted three-population demographic model (**Supplementary Methods**). Final candidates were retained from this initial set if both site and regional empirical *P* values were < 0.05 for at least one statistic. For each statistic, and for the union across statistics, we also estimated the FDR with a plug-in estimator, calculated as the ratio of the mean number of discoveries across the ten neutral simulation replicates to the number of observed discoveries under identical selection criteria. Replication used PanGenie-genotyped CHB, CEU and YRI samples, with the selection scans and calibration recalculated independently (**Supplementary Methods**).

For visualization, the normalized score of each SV and the mean normalized score of SNPs within each non-overlapping 100-kb window were used to generate Manhattan plots. For two representative SVs, extended haplotype homozygosity (EHH) profiles were computed and visualized using rehh (v3.2.2) (Gautier et al. 2017).

### Functional annotation and associations of candidate SVs

To assess the proportion of SVs that are absent from SR-derived public resources, 378 candidate SVs were lifted over from CHM13v2.0 to GRCh38 coordinates using CrossMap (v0.7.3) (Zhao et al. 2014). We then compared their genomic location, variant type, length, and sequence similarity against the gnomAD SVs v4.1 dataset (https://gnomad-public-us-east-1.s3.amazonaws.com/release/4.1/genome_sv/gnomad.v4.1.sv.sites.vcf.gz) using Truvari (v5.4.0) (English et al. 2022) with default parameters. To mitigate potential reference bias arising from differences between CHM13v2.0 and GRCh38, we additionally swapped reference and alternative alleles for each SV and repeated the comparison. SVs without matches in the reference dataset were manually inspected.

To assess the functional relevance of candidate SVs, we first identified SVs in strong LD (*r*² > 0.8) with GWAS hits from the GWAS catalog (Cerezo et al. 2025) (version: 2025-09-04) and QTL sites from GTEx v10 (The GTEx Consortium 2020). We then intersected the candidate adaptive SV callset with 1KCP SV callset (Wang et al. 2026) (https://yanglab.westlake.edu.cn/resources/1kcp/variant/1kcp.sv.vcf.gz). Concordant SV calls validated using Truvari were retained as overlapping SVs and subsequently integrated with the eQTL resource (https://yanglab.westlake.edu.cn/resources/1kcp/eqtl/merge/1kcp.eqtl.summary.tar.gz), which were reported as overlapping SV-eQTLs in the main text. SVs that did not pass Truvari benchmarking were re-evaluated by comparing their corresponding SV lengths and breakpoint offsets, and variants with positional differences of less than 100 bp between the two callsets were retained as alternatively represented SVs (**Supplementary Table 18**). For these matched SVs, we retrieved published 1KCP peripheral-blood cis-eQTL statistics (https://yanglab.westlake.edu.cn/1kcp/eqtls). Nominal associations were defined by *P* < 0.05, whereas significant cis-eVariants required eGene *q* < 0.05 and variant–gene *P* below its gene-specific nominal threshold. We assessed enrichment among nominally associated SVs against 10,000 random sets of non-candidate SVs (**Supplementary Methods**). In addition, we performed genome-wide and phenome-wide association analyses for concordant SV calls using the UK biobank SV callset (Carss et al. 2025) (**Supplementary Methods**).

Finally, genes located within ±100 kb of focal SV candidates were annotated to anchor potential targets. These genes were then used to perform Gene Ontology (GO) and KEGG pathway enrichment analyses using KOBAS-i (Bu et al. 2021).

### Graph-based stratification of structurally complex regions

Throughout this study, “structural complexity” refers broadly to genomic features that constrain population-scale inference using conventional SR-based approaches, including repeat arrays, SDs, inversion polymorphisms, CNVs, and complex SVs. Structurally complex regions (SCRs) are defined here specifically as autosomal loci larger than 10 kb in which multiple SVs co-occur, identified by integrating pangenome graph topology with an assembly-based SV callset, as described below.

SCRs were defined using 1-kb windows with a 500-bp step, based on pangenome graph-derived complexity annotations from Han *et al*. (2026, *companion paper*) (https://github.com/Hanjunmin/complex_region/tree/main/01_complexregion_decomposition). Windows were classified as “simple” (no nested bubbles) or into seven complexity categories (CC1–CC7). Briefly, CC1 represents inter-segmental homology and CC2 represents intra-segmental homology; both exhibit limited structural variability across populations, whereas CC3–CC7 capture different levels of population-scale structural diversity.

To identify regions with potential structural complexity and diversity, we focused on windows annotated as CC2–CC7. CC2 was retained to capture homologous sequences that may underlie recurrent variation (for example, INVs and CNVs), while regions composed exclusively of “simple”, CC1 or CC2 annotations were excluded due to their limited population variability. Windows annotated as CC2–CC7 were first merged using BEDTools (v2.31.1) (Quinlan and Hall 2010) with “*merge -d 10000*”. Adjacent regions were subsequently combined if both of the following criteria were met: (1) the length of each region exceeded the distance separating them; and (2) their combined length accounted for >80% of the merged interval. The resulting regions were then iteratively refined by splitting intervals until the cumulative length of contiguous “simple” or CC1 segments within any region did not exceed 40% of the total region length. Finally, regions composed entirely of “simple”, CC1 or CC2 annotations were removed. Overall, 47.2% of Panmask-stratified SR-inaccessible regions (the complement of lenient pm151a-v2 file) overlapped the resulting set of SCRs, and 92.5% of complex variants identified by PAV (see next section) overlapped SCRs on a per-haplotype basis (**Supplementary Fig. 38**).

### PAV SV calling

To characterize the variant types underlying structural diversity within SCRs, we used PAV (v3.0.0; https://github.com/BeckLaboratory/pav) (Ebert et al. 2021) to identify simple SVs and complex SVs (defined as a single event composed of simple SVs spanning more than one repair junction) (Logsdon et al. 2025) across 536 haplotypes, using T2T-CHM13v2.0 as the reference. Variants annotated in the output BED files with the prefixes “svindel_ins”, “svindel_del”, and “sv_inv” were extracted and merged to generate the final PAV-derived SV callset.

### Inter-flank linkage patterns of structurally complex regions

#### Median *r*^2^ of SCR 100-kb flanking regions

To quantify LD across each SCR, we calculated the median *r*² across SNP pairs flanking its core region (**Supplementary Methods**), with one SNP from the upstream 100-kb flanking interval and one from the downstream 100-kb flanking interval. Only SNPs with a MAF ≥ 0.05 and a missing genotype rate ≤ 0.05 were included. For each SCR, we made 20,000 sampling attempts to obtain 1,000 matched background intervals from simple regions. Background intervals were required to differ in length from the corresponding SCR by no more than 10 kb. We prioritized controls with SNP counts on each flank within 10% of those on the corresponding SCR flank, allowing upstream and downstream flanks to be swapped when assessing the match. If fewer than 1,000 backgrounds met both the length and SNP-count criteria, we selected additional backgrounds from the remaining length-matched candidates with the closest flanking SNP counts. For each SCR, the upper-tail empirical *P* value was calculated as

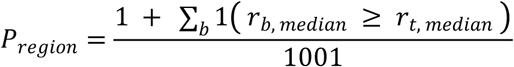

where *r_t, median_* is the median *r^2^* for the SCR and *r_b, median_* is the median *r^2^* of for background region *b. P* values were reported only when the target flanks were complete and the requested number of valid controls was obtained.

To assess whether elevated median *r^2^* persisted relative to a local genomic background, we repeated the analysis for SCRs with empirical *P* < 0.05. For each of these SCRs, backgrounds were sampled from regions within 5 Mb upstream or downstream of the SCR. Upper-tail empirical *P* values were recalculated using the same SNP-filtering and background-selection criteria.

#### Multiallelic Lewontin’s D′ analysis

For the *D′* analysis, we divided the 50-kb interval on each side of the SCR core into 20 non-overlapping 2.5-kb windows. Windows and window pairs were subjected to SNP-density, missingness and haplotype-completeness filters, with up to seven informative SNPs selected per window. We assessed the maximum cross-core *D′* against an empirical distribution from matched background regions. Individual window pairs were evaluated against distance-matched background pairs, and we summarized the overall proportion of eligible pairs with empirical *P* < 0.01 and its maximum across boundary-anchored ranges extended independently on the two sides. For SCRs with region-level empirical *P* < 0.05, we additionally assessed robustness using local genomic backgrounds. Full details of core definition, filtering, SNP selection, background matching, significance testing are provided in **Supplementary Methods**.

### Structure haplotype construction and *F*_st_ calculation

#### Construction of structural haplotypes using PGR-TK

To characterize structural haplotypes across 2,111 autosomal SCRs, we applied PGR-TK (v0.6.0) (Chin et al. 2023), a graph-based decomposition framework. For each SCR, the region together with its ±5-kb flanking sequences was lifted to the of 536 haplotypes using halLiftover (v2.2) with a pangenome HAL file. Resulting BED intervals were merged using “*bedtools merge -d 10000000*”, and sequences were then extracted using a custom script. Haplotypes containing assembly gaps were excluded from subsequent analyses. To improve PGR-TK decomposition performance, simple repeats were annotated using TRF (v4.10.0) (Benson 1999) with parameters “*2 7 7 80 10 50 2000 -d -h*”, and repeats with ≥80% sequence identity and length >600 bp were masked. PGR-TK was then applied to the masked FASTA sequences using nine parameter combinations for (*-k, -w, min-span, --min-branch-size, -bundle-length-cutoff*): (56,48,12,32,1000); (31,20,12,32,1000); (17,10,8,32,1000); (56,48,12,16,1000); (31,20,12,16,1000); (17,10,8,16,1000); (56,48,12,8,1000); (31,20,12,8,1000); and (17,10,8,8,1000). The *-r* parameter was further adjusted according to the average length of the masked FASTA sequences, following recommendations in Chin et al. (2023). For each region, the optimal parameter set was selected by maximizing the mean principal bundle coverage across gap-free assemblies. All downstream analyses were based on this PGR-TK result. The resulting ordered bundle composition for each haplotype was defined as its structural haplotype.

#### Refinement of structural haplotypes

We represented structural haplotypes at SCRs by the signed order of homologous PGR-TK bundles. We refined the initial calls through a ranked, iterative pipeline that used TRF annotations to remove or split repeat-associated bundles, remapped the existing library before adding uncovered sequences from less frequent haplotypes, and reconciled overlapping bundle consensuses by sequence alignment (**Supplementary Methods**). Population-wide remapping, internal indels identification, and short-bundle filtering further refined the library (**Supplementary Methods**). We then used conserved single-copy bundles as anchors to define bundle-based variable regions and estimated population differentiation (*F*_st_) for both regional SV sites and full-SCR structural haplotypes.

#### *F*_st_ calculating

Following the definition of Hudson et al. (1992), genetic differentiation (*F*_st_) for both regions and SV sites of each SCR between EAS and AFR was estimated by comparing the mean pairwise differences within the two groups (*H_w_*) to the genetic distance between groups (*D*). The difference for a given group was calculated as:

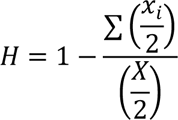

where *x_i_* is the allele count of structural haplotype *i* and *X* is the haplotype number of the group. The mean dissimilarity was then:

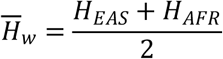

The genetic distance was:

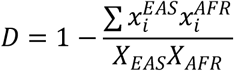

Finally, the Hudson *F*_st_ was calculated as:

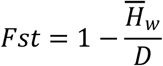

### Haplotype characterization in non-human primates

Genome assemblies for five great ape species were obtained from the public repository (https://github.com/marbl/Primates). Corresponding SCRs in great ape genomes were localized by mapping 5-kb flanking sequences using minimap2 (v2.21-r1071) (Li 2021) with parameters “*-x asm20 -p 0.6 -N 10 -g 10000*”.

For the 8q21.2 *REXO1L* VNTR array, the repeat motif was defined based on two adjacent transposable elements that are recurrently observed in gorilla, chimpanzee, and bonobo genome. Transposable element annotations were obtained from GenomeArk (https://genomeark.s3.amazonaws.com/species/Gorilla_gorilla/mGorGor1/assembly_curated/repeats/mGorGor1_v2.0.mat-pat.cur.20231122.out.gz, https://genomeark.s3.amazonaws.com/species/Pan_paniscus/mPanPan1/assembly_curated/repeats/mPanPan1_v2.0.mat-pat.cur.20231122.out.gz and https://genomeark.s3.amazonaws.com/species/Pan_troglodytes/mPanTro3/assembly_curated/repeats/mPanTro3_v2.0.hap1-2.cur.20231122.out.gz). The derived motifs were then mapped back to the corresponding genomic regions using minimap2 to assess their tandem repeat organization.

For *ACOT* loci, human bundle sequences were aligned to syntenic regions in five T2T great ape genomes and ten unpublished haplotype-resolved assemblies each for chimpanzees and gorillas using minimap2 (v2.21-r1071) (Li 2021) with parameters “*-x asm20 -p 0.2 -N 10 -g 10000 -c*”. To identify breakpoints of *ACOT1* deletion across species, we extracted the *ACOT1/2* bundles and aligned them to the Sumatran orangutan *ACOT2* bundles using Winnowmap (v2.0.3) (Jain et al. 2022) with parameters “*-k 9 -w 2 -ax map-ont*”. The resulting alignments were visualized in Integrative Genomics Viewer (IGV; v2.19.6) (Thorvaldsdóttir et al. 2013).

### Balancing selection scans using BetaScan

Balancing selection was assessed using unfolded BetaScan1 (Siewert and Voight 2017) (https://github.com/ksiewert/BetaScan) in 99 unrelated APGp1-CHA individuals. High-confidence, polarized common SNPs (MAF > 0.05) within Panmask-defined easy regions were analyzed using a 5-kb window and a Watterson’s *θ* of 0.0008, estimated from segregating sites and callable autosomal sequence length. BetaScan1 was run with “*-p 2 -std*”, and standardized scores were combined across autosomes. Genome-wide 99th (9.12) percentile thresholds were used to identify elevated balancing selection signals.

### Structural and phylogenetic analyses of α-globin gene cluster

To examine chimeric segments in Hap2 and Hap3, we extracted BED coordinates of the chimeric regions together with 100 copies each of segment A and segment B. For Hap2, segments A and B correspond to the bundles harboring *HBA2* and *HBA1*, respectively; for Hap3, they correspond to the bundles harboring *HBZ* and *HBZP1*, respectively. Sequences were retrieved from the corresponding assemblies based on these BED coordinates and aligned to a masked T2T-CHM13 chromosome 16 reference sequence, in which the bundles harboring *HBA1* and *HBZP1* were masked. Alignments were performed using Winnowmap (v2.0.3) (Jain et al. 2022) with parameters “*-k 9 -w 2 -ax map-ont*”, and subsequently visualized using IGV (v2.19.6) (Thorvaldsdóttir et al. 2013).

To investigate interlocus gene conversion (IGC) between *HBZ* and *HBZP1*, we applied an alignment-based approach adapted from Vollger et al. (2023) to haplotype-resolved assemblies. Candidate IGC tracts were identified by comparing sequence similarity between syntenic acceptor and non-syntenic donor regions, followed by stringent alignment and sequence-identity filtering. High-confidence tracts were retained based on a one-sided binomial test (nominal *P* < 0.05; **Supplementary Methods**).

To infer phylogenetic relationships of the flanking regions, SNPs and indels with AF ≥ 0.01 within 100-kb flanking regions were extracted from the pangenome-derived VCF. Maximum-likelihood phylogenies were reconstructed using IQ-TREE (v1.6.12) (Nguyen et al. 2015) under the HKY+F+I substitution model with 1,000 bootstrap replicates.

### Pangenie genotyping

We used the PanGenie (v4.2.1) (Ebler et al. 2022) to genotype 449 1kGP and 824 HGDP samples together presenting global diversity and balanced sample size (**Supplementary Table 24**), with the input panel APGp1+HGSVC3+HPRCy1 (APGp1+) and HGSVC3+HPRCy1 (APGp1−).

#### Data preprocessing

The original multiallelic VCF file (bubble VCF) for APGp1+ panel was decomposed from the MC graph, and was subsequently processed using the pipeline described above (see Pangenome construction and data processing), which generated the biallelic decomposed VCFs. The input VCF file for panel APGp1− was downloaded from https://s3-us-west-2.amazonaws.com/human-pangenomics/pangenomes/scratch/2024_02_23_minigraph_cactus_hgsvc3_hprc/hgsvc3-hprc-2024-02-23-mc-chm13.vcf.gz, which was also processed by the same pipeline. Next, the bubble VCFs were used to construct the Pangenie index file. After completing Pangenie, the resulted mutiallelic genotype file was converted to a biallelic file using the script (https://bitbucket.org/jana_ebler/hprc-experiments/src/master/genotyping-experiments/workflow/scripts/convert-to-biallelic.py) and the decomposed VCFs generated above.

#### Leave-one-out experiments

We performed leave-one-out experiments to assess improvement in genotyping accuracy achieved by our APGp1+ panel and custom pipeline. This was done by iteratively removing a single sample from the bubble VCFs and genotyping it with Pangenie based on the remaining samples. The original genotypes of the left-out sample were then used as the ground truth for evaluation. As PanGenie performs re-genotyping restricted to variants present in the input panel VCF, it cannot detect alleles unique to the left-out sample. Therefore, variant alleles private to the left-out sample were excluded from the truth set prior to evaluation. We next used the weighted genotype concordance metric (Liao et al. 2023; Logsdon et al. 2025). to evaluate the genotype performance in biallelic and multiallelic bubbles for SVs, including insertions (SV-INS), deletions (SV-DEL), and others (SV-Others).

#### Genotype filtering and quality assessment

We filtered the resulting genotypes for 449 1kGP and 824 HGDP samples using a previously described support vector regression approach (Ebert et al. 2021; Logsdon et al. 2025), where the failed sample size for feature *gq_fail* was adjusted to 20 (original 50), proportional to our genotyped sample size (*n* = 449+824). To evaluate the Pangenie genotypes, we compared AFs of SV alleles observed across all assembly samples in the decomposed VCFs to the AFs of the same variant alleles after genotype filtering. Concordance was quantified using Pearson correlation coefficients for the filtering SV-DEL (0.980), SV-INS (0.977), and SV-Others (0.977). Observed heterozygosity was calculated across allele frequency bins and compared with expectations under Hardy-Weinberg equilibrium (**Supplementary Fig. 53**).

### Locityper genotyping for target loci

#### Genotyping

We used Locityper (v1.0.0) (Prodanov et al. 2025) to genotype 160 APGp1 and 100 HGSVC3+HPRCy1 samples across 268 challenging medically relevant genes (CMRGs). Five genes (*KCNE1*, *CBS*, *U2AF1*, *CRYAA* and *TRAPPC10*) of the 273 GIAB-defined CMRGs (v1.00) not present in the T2T-CHM13 reference genome were excluded (Wagner et al. 2022). Locityper recruits and aligns sequencing reads to locus-specific haplotypes and infers the most likely haplotype pair by jointly optimizing read alignment, insert size, and read depth profiles. The MC “bubble vcfs” were used to construct the locus-specific genotype panels, which were subsequently used to estimate haplotype availability and diversity.

To evaluate haplotype availability, we iterated over samples and aligned them to unrelated haplotypes from the panel. Sequence divergence between haplotypes was then calculated as the edit distance normalized by alignment length and transformed into Phred-like quality values (QV) (Ewing et al. 1998). The haplotype pair yielding the highest QV was selected for comparison.

After target genotyping, we computed QV scores between predicted and actual haplotypes Predicted and actual haplotype pairs were permuted to minimize sequence divergence, and the resulting minimum divergence was used as a measure of genotyping accuracy. Genotypes were marked as low quality and discarded if either (i) the weighted distance to other highly probable genotypes was over 30, or (ii) there were over 1000 and over 20% unexplained reads. All locus-specific genotyping analyses were performed for APGp1+, APGp1+ (leave-one-out), APGp1− and APGp1− (leave-one-out) panels, respectively.

#### Locus-level categorization based on genotyping performance

To classify 268 CMRGs according to their targeted genotyping performance by panel expansion, we compared locus-level leave-one-out Locityper evaluations between the APGp1+ and APGp1− panels (**Supplementary Table 28**). QV values were capped at 45 for ΔQV-based analyses to avoid over-weighting effectively error-free calls. Next, improvement after APGp1 inclusion was then quantified for each paired haplotype as ΔQV = QV(APGp1+) − QV(APGp1−). Fold error reduction was defined as the ratio of genotyping divergence under the APGp1− panel to that under the APGp1+ panel. We then assigned each CMRG to one of three mutually exclusive locus categories using the thresholds selected in the sample-split analysis described below. First, loci with no-call fractions ≥ 10% under both APGp1+ and APGp1− leave-one-out evaluations were classified as “Locityper-refractory” under the tested panels. The remaining loci were classified using the randomly selected EAS subset, with the number of EAS samples matched to the non-EAS sample size (*n* = 86). For each locus, we calculated the median ΔQV across EAS haplotypes. Loci with median EAS ΔQV ≤ 1 were classified as “Panel-saturated”, reflecting little additional gain from APGp1 inclusion because genotyping performance was already largely saturated under the APGp1− panel. Loci with median EAS ΔQV > 1 were classified as “Panel-responsive”, indicating measurable improvement after adding the EAS-enriched APGp1 haplotypes. This procedure yielded 3 Locityper-refractory loci, 54 Panel-saturated loci and 211 Panel-responsive loci.

#### Controlled reference-panel analysis

We selected 20 assembly-resolved genomes as a fixed test set, comprising 10 EAS and 10 non-EAS individuals, and excluded these individuals from all sample panels. From a common sample pool, we generated three independently subsampled replicates of two panel series. Ancestry-balanced panels (BAL) contained 40, 100 and 160 individuals (BAL40, BAL100 and BAL160), respectively, while maintaining a 50:50 EAS:non-EAS composition. EAS20, BAL100 (same as EAS50) and EAS80 each contained 100 individuals, with EAS representation of 20%, 50% and 80%, respectively. Sample sets were nested within each replicate, and identical test genomes and reference panels were used for both PanGenie and Locityper analyses.

For PanGenie, assembly-derived genotypes served as the truth set. Non-reference alleles were defined as alternative SV alleles carried by held-out samples and present in the complete sample pool after excluding all test individuals. Panel representation was calculated as the proportion of these alleles present in each sampled reference panel, whereas exact non-reference genotype recovery was the proportion correctly genotyped by PanGenie at the diploid allele-dosage level. Non-reference precision was defined as the proportion of predicted non-reference alleles supported by the truth genotypes, and recall as the proportion of truth non-reference alleles detected, with the F1 score calculated as their harmonic mean. Thus, exact genotype recovery required correct allele dosage, whereas non-reference F1 measured allele detection irrespective of dosage.

For Locityper, QVs were capped at 45, with missing retained-haplotype QVs assigned a value of 0 for paired ΔQV analyses. For each individual–locus pair, effects were summarized as the median across the two haplotypes. Panel-size effects were calculated as BAL160 − BAL40, whereas ancestry-composition effects were calculated as EAS80 − EAS20 for EAS test genomes and EAS20 − EAS80 for non-EAS test genomes, such that positive values indicated improved genotyping with greater representation of the corresponding ancestry group. Stratum-specific medians were averaged with equal weight. Confidence intervals were estimated from 1,000 bootstrap replicates, resampling reference-panel replicates and held-out individuals, with individuals resampled separately within each ancestry group. Effects were considered supported when their 95% confidence intervals lay entirely above zero. Panel-responsive loci were classified as showing panel-size effects only, ancestry-composition effects only or both; loci supporting neither contrast were classified as unresolved (**Supplementary Table 29**). Haplotype availability was quantified as the QV of the alignment between each target haplotype and its closest eligible reference-panel haplotype.

#### Sample-split reproducibility and threshold sensitivity

Classification robustness was assessed using two mutually exclusive sample subsets. The 160 APGp1 EAS samples were randomly divided into two groups of 80, and the 86 public non-EAS samples were stratified by superpopulation and divided into two groups of 43. Fourteen public EAS samples were not included because their APGp1+ and APGp1− QV values were derived using a different metric construction. We applied nine combinations of no-call cutoffs (2.5%, 5% and 10%) and median EAS ΔQV cutoffs (0.5, 1 and 2) independently to both subsets. Reproducibility was summarized by overall agreement, Cohen’s *κ*, which measures agreement after accounting for chance, and macro-F1, defined as the unweighted mean of the three category-specific F1 scores. We selected the default settings based on between-subset agreement. A 10% no-call cutoff with median EAS ΔQV cutoffs of 0.5 and 1 gave equally high agreement; we selected 1 because it gave higher κ and macro-F1 among these tied settings (**Supplementary Table 31**). For each locus, threshold retention was the fraction of the nine settings retaining its selected default label. Sampling retention was the fraction of 1,000 stratified individual-level bootstrap replicates retaining that label at the selected thresholds. Joint retention was calculated by applying all nine settings to each bootstrap resample. Retention was summarized across the 268 loci in each subset (**Supplementary Table 32, 33**).

## Data availability

The 320 haplotype-resolved APGp1 genome assemblies and matched sequencing datasets analysed here were generated in the companion resource study (Wu et al. 2026). Genome assemblies generated by APGp1, along with the derived pangenomes, indices, and variant calls derived from the pangenomes are available at the APG portal (https://genome.zju.edu.cn/APG/graph/) and through the National Genomic Data Center (NGDC, https://ngdc.cncb.ac.cn/) under accession numbers PRJCA030428 (BioProject), HRA010014 (raw sequencing reads) and PRJCA030428 (genome assemblies). Access to these raw data requires a formal request to the Data Access Committee via NGDC. Genome assemblies of HPRCy1 were downloaded from the Human Pangenome Reference Consortium at https://data.humanpangenome.org/assemblies. HGSVC3 assemblies were downloaded from https://ftp.1000genomes.ebi.ac.uk/vol1/ftp/data_collections/HGSVC3/working/. WGS short reads from 3,202 1kGP samples and HGDP samples were obtained from http://ftp.sra.ebi.ac.uk/vol1/fastq/ and https://ftp.1000genomes.ebi.ac.uk/vol1/ftp/data_collections/HGDP/data/, respectively. The phased 1,019 1kGP long-read SV callset is available at https://ftp.1000genomes.ebi.ac.uk/vol1/ftp/data_collections/1KG_ONT_VIENNA/release/v1.1/shapeit5-phased-callset/. The CHM13-native 1kGP small variant reference panel was downloaded from https://s3-us-west-2.amazonaws.com/human-pangenomics/index.html?prefix=T2T/CHM13/assemblies/variants/1000_Genomes_Project/chm13v2.0/Phased_SHAPEIT5_v1.1/. 8-way ape multiple sequence alignment is downloaded from https://cgl.gi.ucsc.edu/data/cactus/t2t-apes/8-t2t-apes-2023v2/. GIAB genome stratifications (v3.6), including difficult-region, tandem-repeat and homopolymer annotations, are available at https://ftp-trace.ncbi.nlm.nih.gov/ReferenceSamples/giab/release/genome-stratifications/v3.6/CHM13. Study-specific summary results for PRDM9 variation, recombination analyses, ARG-based selection scans, SV selection and association analyses, structural haplotypes, and PanGenie and Locityper genotyping are provided in the Supplementary Tables and are available at https://genome.zju.edu.cn/APG/download/. Additional data analyzed in this study are available in the Methods section and Supplementary Methods.

## Code availability

The computational pipelines and all custom scripts used in this study are publicly available via Github at https://github.com/Asian-Pan-Genome/APGp1-Haplotype-Popgen. The graph-complexity framework, model resources and annotations used to derive SCRs are available at https://github.com/Hanjunmin/complex_region/tree/main/01_complexregion_decomposition. The list of all tools, including versions and/or code commits, used for this study is available in the detailed methods section. Any additional information required to reanalyze the data reported in this paper is available from the lead contact upon request.

## Acknowledgements

We thank all three anonymous reviewers for their constructive suggestions. We thank all members of the APGp1 project for valuable discussions and suggestions. This work was supported by <u>the National Key R&D Program of China (2024YFA1802500);</u> the Fundamental and Interdisciplinary Disciplines Breakthrough Plan of the Ministry of Education of China (JYB2025XDXM508); the International Institutes of Medicine of Zhejiang University (KY2022-098); the Basic Research Center Program (32388102); the New Cornerstone Science Foundation through the XPLORER PRIZE; and the K.C. Wong Education Foundation (to G.Z.). Additional support was provided by the National Key R&D Program of China (2025YFC3410300) to D.W.

Computational resources were provided by the Super-computing platform of Innovation Center of Yangtze River Delta, Zhejiang University; the High-Performance Computing cluster of Zhejiang lab; Qizhen HPC of Zhejiang University, the Information Technology Center of Zhejiang University and China Mobile Zhejiang Co., Ltd (Hangzhou Branch).

## Author Contributions

G.Z. conceived the project and designed the research. G.Z., X.W. and D.W. supervised the study. A.L., L.N., L.Y. and Q.C. performed the majority of the analyses, with contributions from all authors. A.L. led the haplotype analyses with input from N.L. and Q.C. L.Y. led the recombination rate analyses with input from A.L. A.L. and Q.C. performed PRDM9 allele identification and analysis. D.D. led the ARG and selection analyses with input from J.L. and A.L. L.N. and A.L. analyzed genomic complex variants and regions. Q.C. and A.L. evaluated the performance of short-read genotyping using pangenome- and assembly-based methods. A.B., M.S., Y.S., J.H., F.Z., H.W., H.G., and Y.M. contributed to data interpretation and provided analytical guidance. A.L. and N.L. drafted the manuscript with input from all authors; G.Z., X.W., and D.W. revised the manuscript.

## Figure Legends

**Extended Data Fig. 1.**
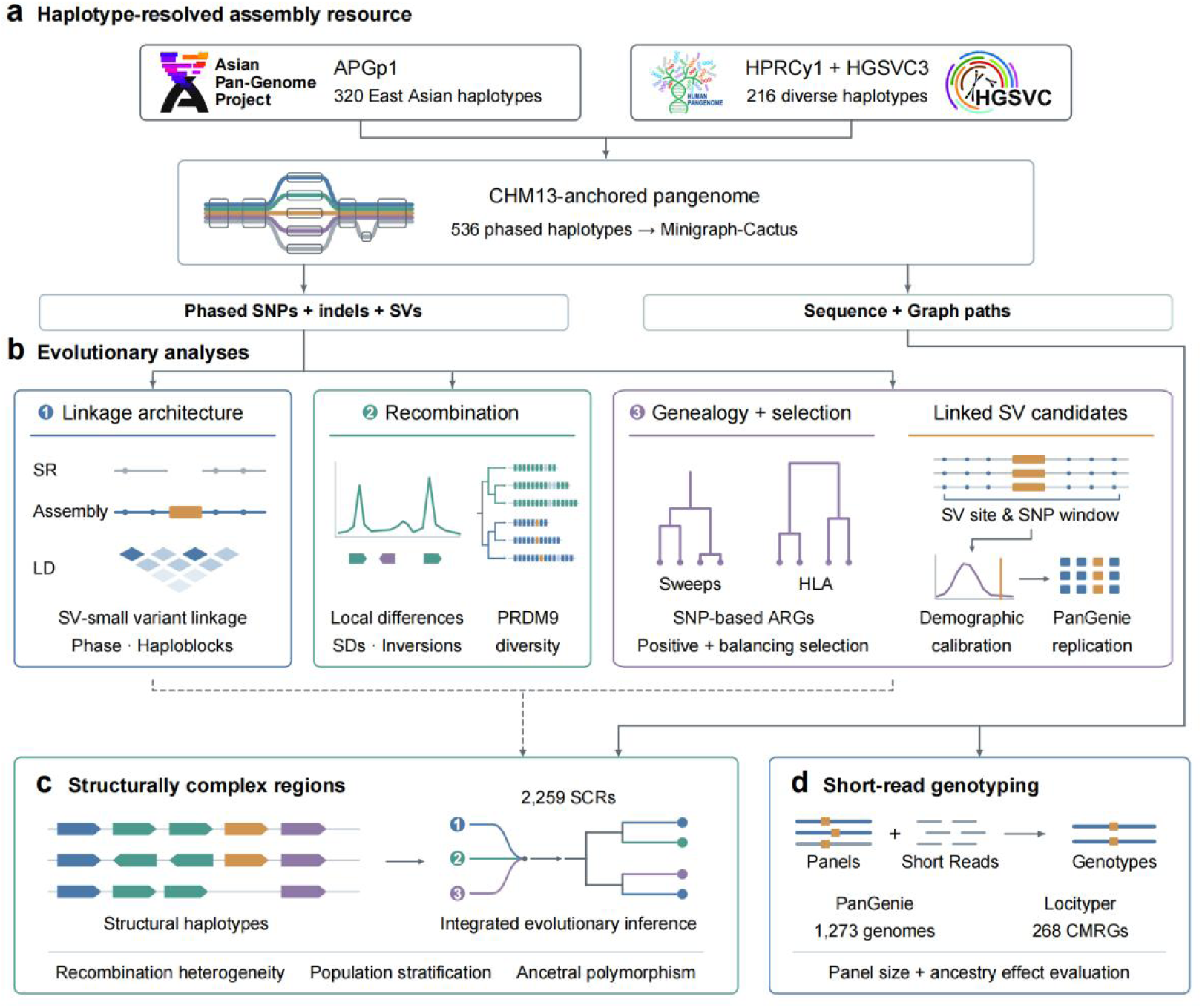
Overview of the study design. **a**, Construction of a T2T-CHM13–anchored pangenome using Minigraph-Cactus and 536 haplotype-resolved assemblies, comprising 320 East Asian haplotypes from APGp1 and 216 haplotypes from HPRCy1 and HGSVC3. Phased SNPs, indels and SVs, together with assembly sequences and graph paths, provided shared inputs for downstream analyses. **b**, Complementary analyses of linkage architecture, recombination and selection. Phasing, linkage disequilibrium and haplotype blocks were assessed using assembly-derived and matched SR-derived data. SNP-based analyses characterized recombination patterns associated with inversions, SDs and specific PRDM9 alleles, whereas ancestral recombination graphs were used to investigate recent positive selection and balancing selection across HLA. SV-centered selection signals were evaluated at focal sites and surrounding SNP windows, followed by demographic calibration and independent PanGenie-based replication. **c**, Identification of 2,259 structurally complex regions from assembly-derived SVs and graph topology. Structural haplotype reconstruction was integrated with linkage, recombination and population differentiation analyses to characterize population-stratified lineages. **d**, Evaluation of assembly-derived reference panels for short-read genotyping using PanGenie in 1,273 individuals from the 1kGP and HGDP and Locityper at 268 GIAB-defined challenging medically relevant genes. Controlled panel comparisons assessed contributions from panel size and ancestry composition. Solid arrows indicate data inputs; dashed arrows indicate analytical context. All graphical representations are schematic for visualization.

**Extended Data Fig. 2.**
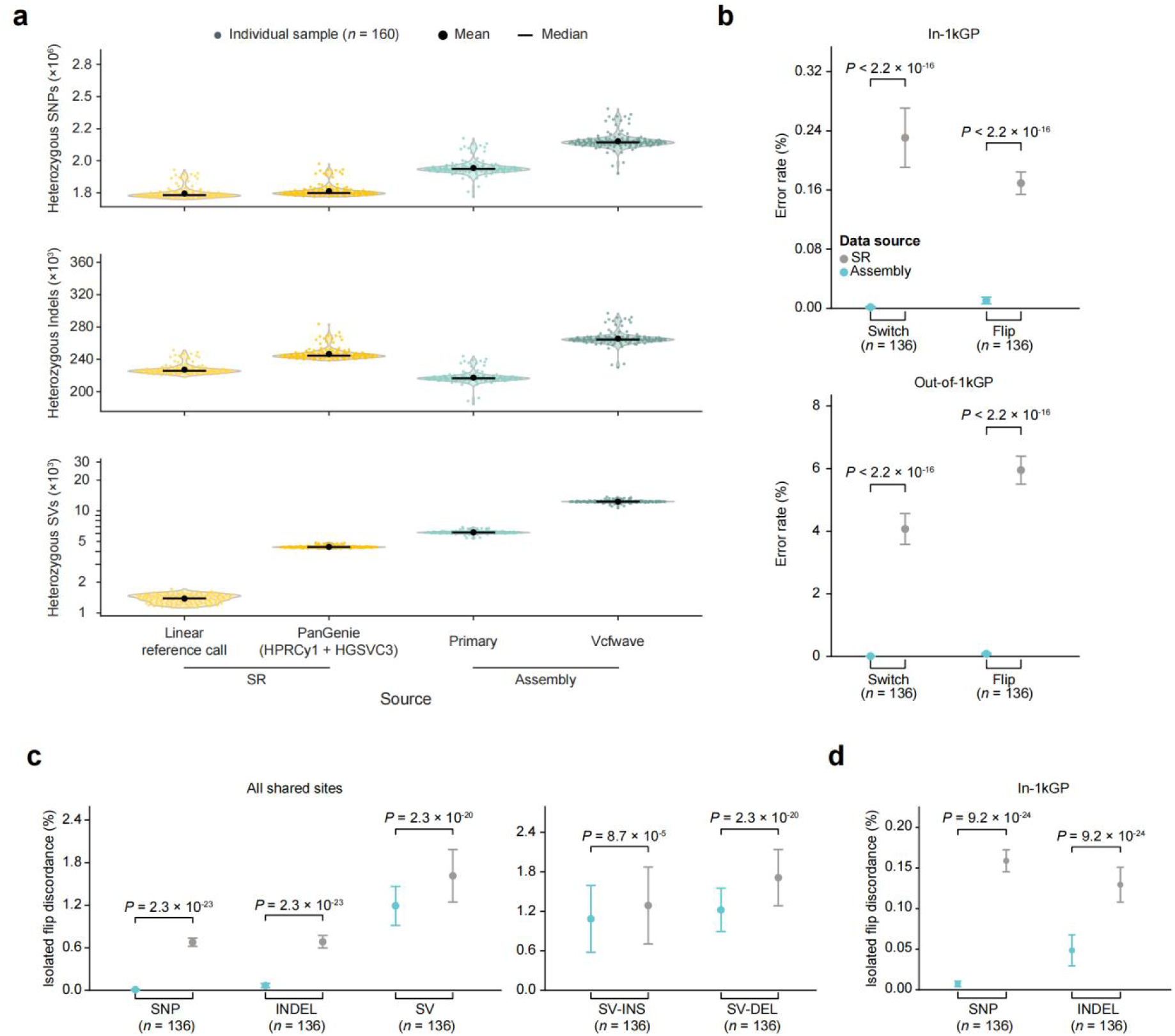
Heterozygous variant recovery and phasing concordance across SR- and assembly-based approaches. **a**, Per-individual autosomal heterozygous SNP (top), small-indel (middle) and SV (bottom) counts in 160 APGp1 individuals. From left to right, the callsets comprise linear-reference short-read variant calls generated using GATK for SNPs and indels, and Manta for SVs; PanGenie genotypes obtained from short reads using the HPRCy1 + HGSVC3 pangenome panel (Logsdon et al. 2025); primary Minigraph–Cactus pangenome calls and the corresponding vcfwave-decomposed calls. All callsets were restricted to autosomal biallelic variants with complete genotype within the same PanMask-defined SR-accessible regions (Li 2025). Each coloured point represents one diploid individual, violin widths indicate the sample distributions, black circles denote means and horizontal black lines denote medians. SR, short-read. **b**, Switch and flip rates relative to pedigree-informed phase in 136 APGp1 probands, shown separately for variants represented in the 1kGP reference panel (In-1kGP) and variants absent from that panel (Out-of-1kGP). Switch rates count switches remaining after switch/flip decomposition. **c**, Isolated-flip rates across all shared markers, classified as SNPs, small indels or SVs (left), and as SV insertions or deletions (right). **d**, Corresponding isolated-flip rates for SNPs and small indels represented in the 1kGP panel. In **b–d**, grey and cyan denote SR-based statistical phasing and assembly-derived phasing, respectively. Comparisons used matched alleles with concordant, phased heterozygous genotypes. Isolated flips were identified from the mixed SNP–indel–SV marker sequence as maximal runs of exactly two consecutive switches; class-specific rates were calculated as the number of isolated-flip markers divided by all evaluated markers of that class. Points and error bars show mean ± s.d. across individuals; n denotes the number of individuals. *P* values were calculated using two-sided paired Wilcoxon signed-rank tests. Pedigree-informed phase is a concordance reference because parental information also contributed to trio-based assembly phasing.

**Extended Data Fig. 3.**
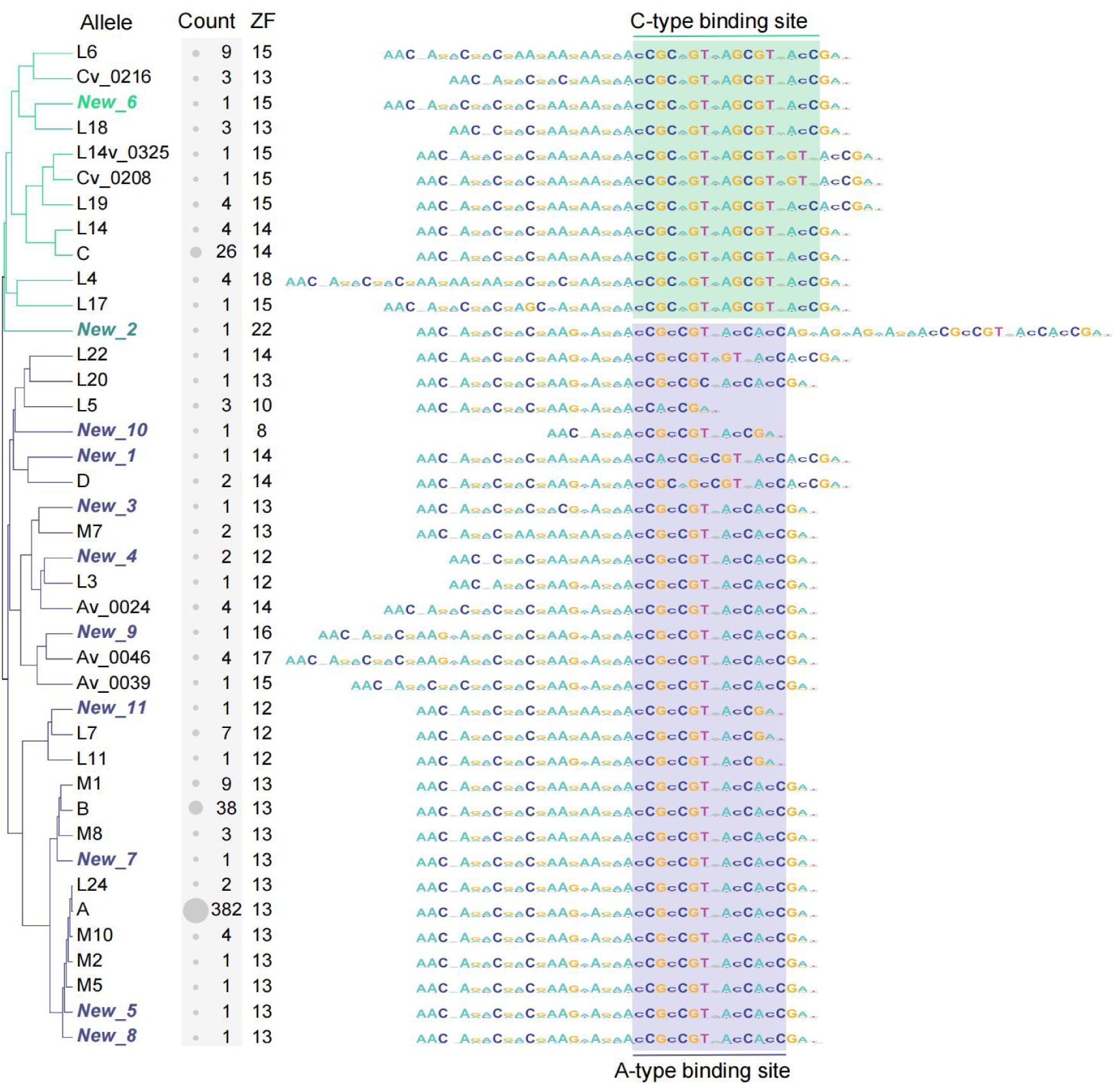
Direct ascertainment of *PRDM9* alleles from 536 assemblies. The phylogenetic tree depicts relationships among alleles, with allele counts indicated by circle size. One haplotype (the maternal haplotype of HG03579) containing a fragmented allele was excluded. For each allele, the number of corresponding 84-bp zinc-finger motifs and predicted binding site sequence are indicated. Alleles are classified as C-type (top) or A-type (bottom) according to the zinc-finger recognition motifs.

**Extended Data Fig. 4.**
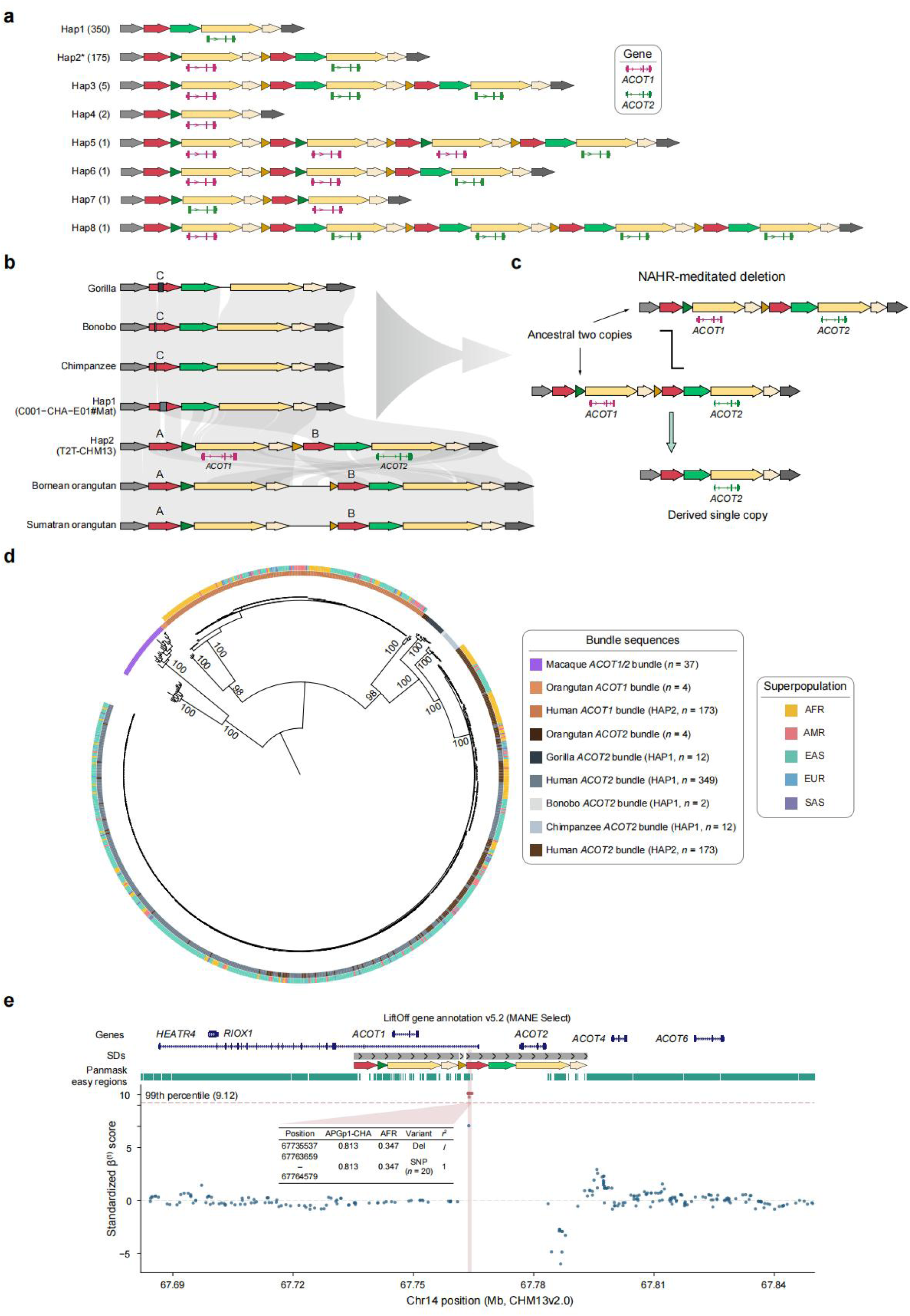
Cross-species structural polymorphism and balancing selection signals at the *ACOT1/2* locus. **a,** Eight structural haplotypes identified at the *ACOT1/2* locus across 536 human haplotypes. The T2T-CHM13 reference haplotype (Hap2) is marked with an asterisk, and numbers indicate haplotype counts. **b,** Comparative alignments of the *ACOT1/2* locus across gorilla, bonobo, chimpanzee, Bornean orangutan, Sumatran orangutan and two representative human haplotypes (Hap1 and Hap2). Gray ribbons indicate sequence correspondences between homologous regions, with the Sumatran orangutan arrangement used to represent the inferred ancestral configuration. Vertical marks within bundle C indicate breakpoints associated with the *ACOT1* deletion in gorilla, bonobo, chimpanzee and human Hap1. **c,** Schematic illustration of the proposed NAHR-mediated deletion of *ACOT1* from an ancestral two-copy configuration, resulting in a derived single-copy configuration retaining *ACOT2*. **d,** Phylogenetic relationships among *ACOT1/2* bundle sequences from humans and non-human primates. The inner ring indicates the species of origin, structural haplotype and *ACOT1/2* gene copy represented by each bundle, whereas the outer ring indicates the superpopulation assignments of human haplotypes. Numbers at internal nodes indicate bootstrap support values, and sample sizes (*n*) are provided for each bundle category. **e,** Balancing selection signals at the *ACOT1/2* locus inferred from standardized β^(1)^ scores calculated using high-confidence SNPs within Panmask-defined easy regions in 99 unrelated APGp1-CHA individuals. The red dashed horizontal line indicates the genome-wide 99th percentile (9.12) of standardized β^(1)^ scores. Gene annotations, SDs and Panmask-defined easy regions are shown above. The shaded vertical region highlights elevated BetaScan scores near the *ACOT1*-deletion breakpoint. The shaded vertical region highlights a cluster of 20 SNPs (chr14:67,763,659–67,764,579) exhibiting elevated β^(1)^ scores and complete LD (*r*² = 1) with the *ACOT1* deletion. The inset summarizes the genomic positions, derived AFs in APGp1-CHA and AFR populations, and LD between the deletion and associated SNPs.

**Extended Data Fig. 5.**
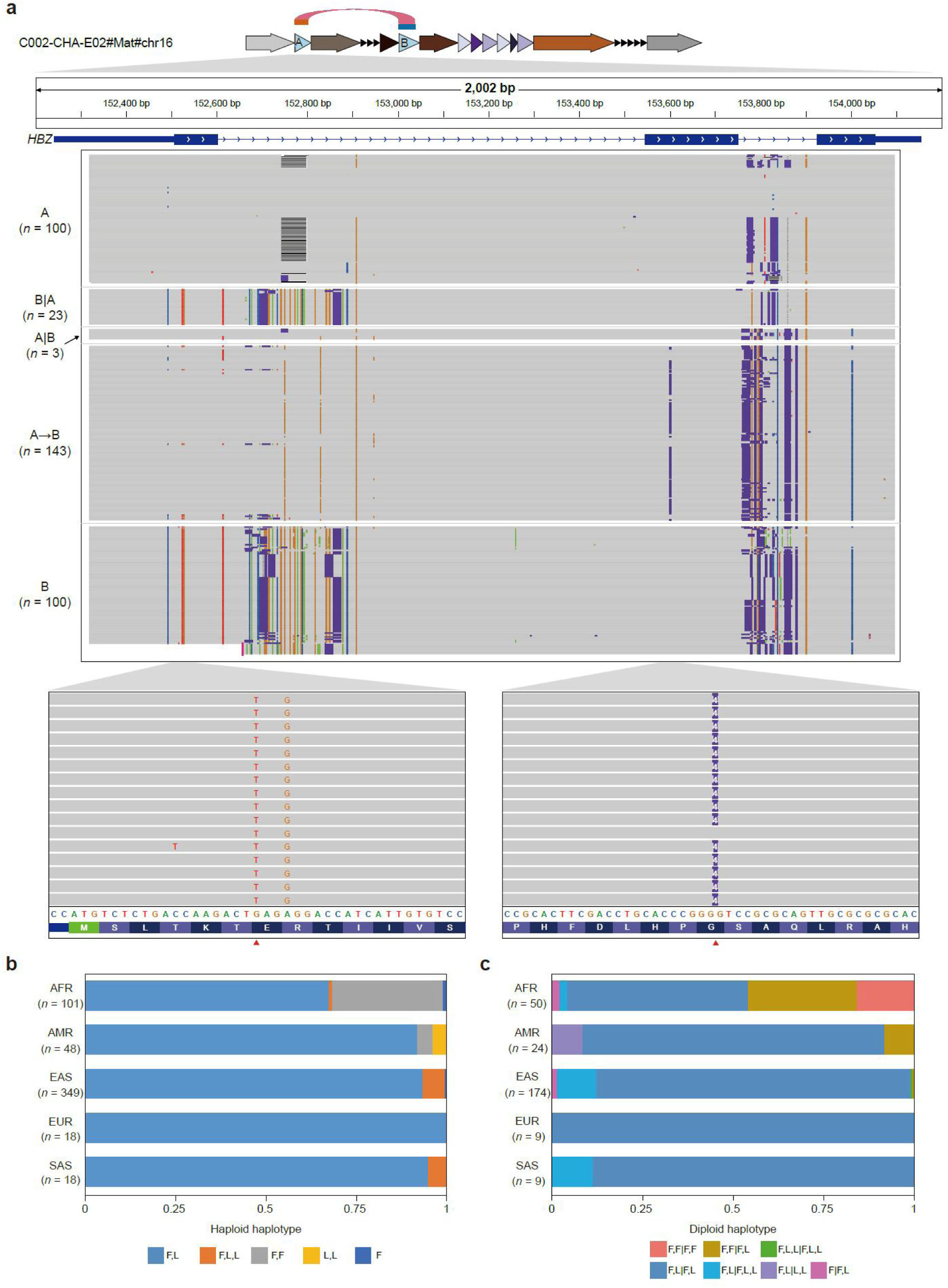
Haplotypes of the *HBZ/HBZP1* loci. **a,** Gene conversion events and NAHR at the *HBZ/HBZP1* loci. The upper schematic depicts gene conversion events, while the lower IGV tracks show *HBZ* and *HBZP1* sequences aligned to the reference locus (C002-CHA-E02#Mat#chr16), revealing gene conversion patterns and chimeric segments generated by NAHR. Red dashed boxes highlight two loss-of-function (LoF) variants, with zoom-in sequence alignments shown below. **b,c,** Frequencies of *HBZ/HBZP1* haplotypes (**b**) and diplotypes (**c**) across five human superpopulations. Individual gene copies were classified as functional (F) or loss-of-function (L) based on the two LoF variants highlighted in **a**. The relative frequencies of the resulting haplotype and diplotype configurations are shown.

**Extended Data Fig. 6.**
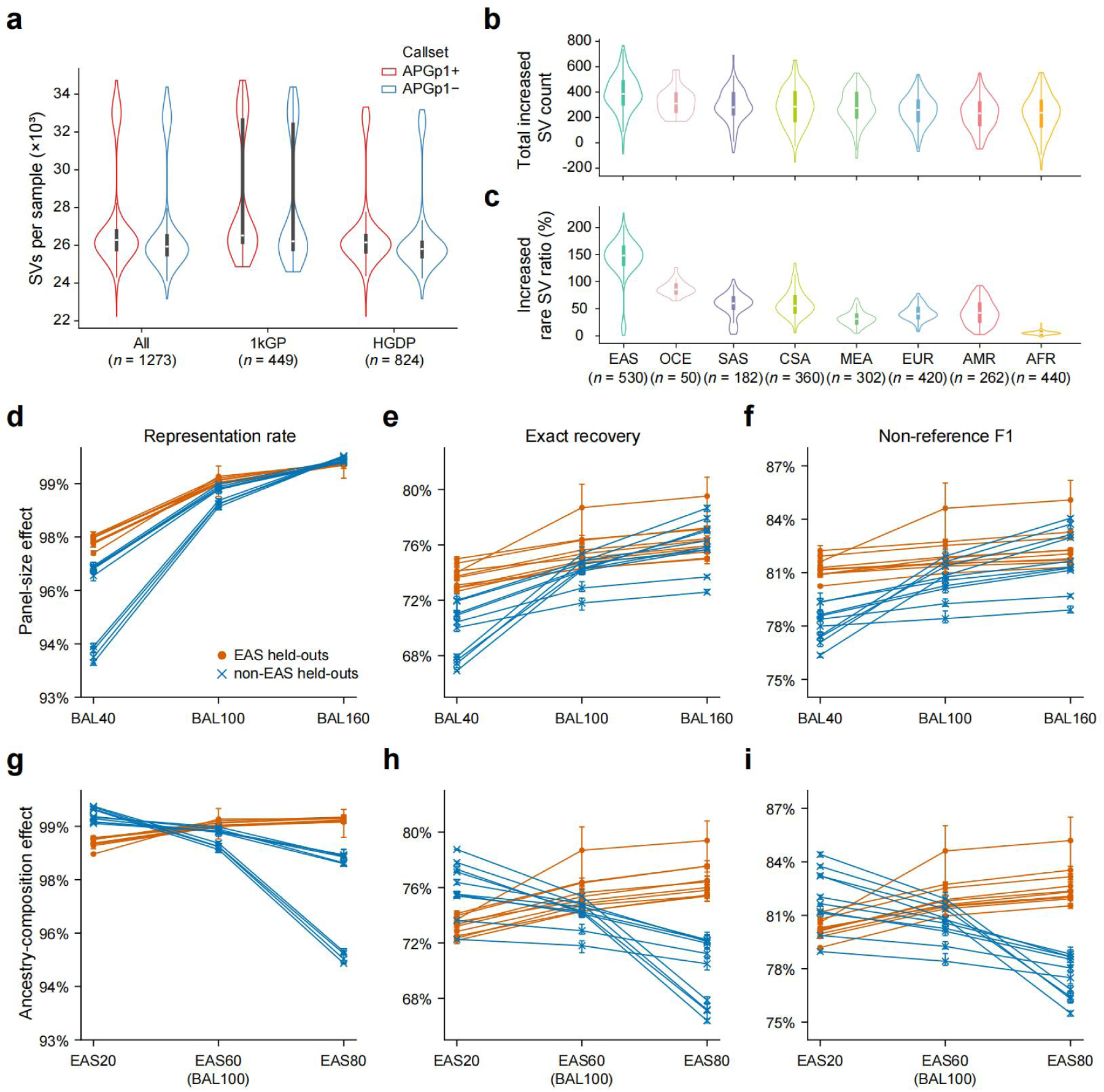
Genome-wide improvements in short-read SV genotyping across ancestries using PanGenie. **a,** Distribution of the number of SVs genotyped per sample across 1,273 selected individuals from the 1kGP and HGDP, comparing reference panels with (APGp1+) and without (APGp1−) the 320 APGp1 EAS assemblies. **b,** Per-sample increase in the number of total genotyped SVs upon APGp1 inclusion, stratified by superpopulation. **c,** Per-sample increase in the proportion of rare SVs (AF < 1%) upon APGp1 inclusion, stratified by superpopulation. In **b** and **c**, violin plots show distributions; box plots indicate the interquartile range (first and third quartiles), median (white dots) and full data range (black lines). Panel definitions: APGp1+ = HPRCy1 + HGSVC3 + APGp1; APGp1− = HPRCy1 + HGSVC3; LOO, leave-one-out. **d–i,** Controlled effects of panel size and ancestry composition on PanGenie genotyping. Panel representation of eligible non-reference truth alleles (**d**), exact non-reference genotype recovery (**e**) and non-reference F1 (**f**) across BAL40, BAL100 and BAL160, which vary panel size while maintaining a 50:50 EAS:non-EAS sample composition. **g–i,** Corresponding metrics across EAS20, BAL100 and EAS80, which vary EAS representation from 20% to 80% at a fixed panel size of 100 individuals. Twenty genomes (10 EAS and 10 non-EAS) were held out from all donor panels. Each trajectory represents one held-out genome averaged across three independently subsampled reference -panel replicates; bars indicate the replicate range. Orange circles and blue crosses denote EAS and non-EAS genomes, respectively.

## Reference

Adrion JR, Cole CB, Dukler N, Galloway JG, Gladstein AL, Gower G, Kyriazis CC, Ragsdale AP, Tsambos G, Baumdicker F, et al. 2020. A community-maintained standard library of population genetic models eds. G. Coop, P.J. Wittkopp, J. Novembre, A. Sethuraman, and S. Mathieson. eLife 9: e54967.

Alkan C, Coe BP, Eichler EE. 2011. Genome structural variation discovery and genotyping. Nat Rev Genet 12: 363–376.

Altemose N, Noor N, Bitoun E, Tumian A, Imbeault M, Chapman JR, Aricescu AR, Myers SR. 2017. A map of human PRDM9 binding provides evidence for novel behaviors of PRDM9 and other zinc-finger proteins in meiosis ed. M. Przeworski. eLife 6: e28383.

Antonacci F, Kidd JM, Marques-Bonet T, Teague B, Ventura M, Girirajan S, Alkan C, Campbell CD, Vives L, Malig M, et al. 2010. A large and complex structural polymorphism at 16p12.1 underlies microdeletion disease risk. Nat Genet 42: 745–750.

Audano PA, Sulovari A, Graves-Lindsay TA, Cantsilieris S, Sorensen M, Welch AE, Dougherty ML, Nelson BJ, Shah A, Dutcher SK, et al. 2019. Characterizing the Major Structural Variant Alleles of the Human Genome. Cell 176: 663–675.e19.

Bailey JA, Eichler EE. 2006. Primate segmental duplications: crucibles of evolution, diversity and disease. Nat Rev Genet 7: 552–564.

Bansal V, Bashir A, Bafna V. 2007. Evidence for large inversion polymorphisms in the human genome from HapMap data. Genome Res 17: 219–230.

Barreiro LB, Quintana-Murci L. 2010. From evolutionary genetics to human immunology: how selection shapes host defence genes. Nat Rev Genet 11: 17–30.

Baudat F, Buard J, Grey C, Fledel-Alon A, Ober C, Przeworski M, Coop G, De Massy B. 2010. PRDM9 Is a Major Determinant of Meiotic Recombination Hotspots in Humans and Mice. Science 327: 836–840.

Baumdicker F, Bisschop G, Goldstein D, Gower G, Ragsdale AP, Tsambos G, Zhu S, Eldon B, Ellerman EC, Galloway JG, et al. 2022. Efficient ancestry and mutation simulation with msprime 1.0 ed. S. Browning. Genetics 220: iyab229.

Benson G. 1999. Tandem repeats finder: a program to analyze DNA sequences. Nucleic Acids Res 27: 573–580.

Benton ML, Abraham A, LaBella AL, Abbot P, Rokas A, Capra JA. 2021. The influence of evolutionary history on human health and disease. Nat Rev Genet 22: 269–283.

Berg IL, Neumann R, Lam K-WG, Sarbajna S, Odenthal-Hesse L, May CA, Jeffreys AJ. 2010. PRDM9 variation strongly influences recombination hot-spot activity and meiotic instability in humans. Nat Genet 42: 859–863.

Bergström A, McCarthy SA, Hui R, Almarri MA, Ayub Q, Danecek P, Chen Y, Felkel S, Hallast P, Kamm J, et al. 2020. Insights into human genetic variation and population history from 929 diverse genomes. Science 367. https://www.science.org/doi/10.1126/science.aay5012 (Accessed May 23, 2025).

Beyter D, Ingimundardottir H, Oddsson A, Eggertsson HP, Bjornsson E, Jonsson H, Atlason BA, Kristmundsdottir S, Mehringer S, Hardarson MT, et al. 2021. Long-read sequencing of 3,622 Icelanders provides insight into the role of structural variants in human diseases and other traits. Nat Genet 53: 779–786.

Bick AG, Metcalf GA, Mayo KR, Lichtenstein L, Rura S, Carroll RJ, Musick A, Linder JE, Jordan IK, Nagar SD, et al. 2024. Genomic data in the All of Us Research Program. Nature 627: 340–346.

Bitarello BD, Brandt DYC, Meyer D, Andrés AM. 2023. Inferring Balancing Selection From Genome-Scale Data. Genome Biology and Evolution 15: evad032.

Bolognini D, Halgren A, Lou RN, Raveane A, Rocha JL, Guarracino A, Soranzo N, Chin C-S, Garrison E, Sudmant PH. 2024. Recurrent evolution and selection shape structural diversity at the amylase locus. Nature 1–9.

Boranijasevic S, Smirnov V, Navarro J, Tjon-Fo-Sang M, Condroyer C, Haer-Wigman L, Antonio A, Dhaenens C-M, Verhoeven VJM, Sahel J-A, et al. 2026. EGFLAM Pathogenic Variants and Congenital Stationary Night Blindness. JAMA Ophthalmol 144: 79–88.

Brocker C, Carpenter C, Nebert DW, Vasiliou V. 2010. Evolutionary divergence and functions of the human acyl-CoA thioesterase gene (ACOT) family. Hum Genomics 4: 411.

Browning BL, Browning SR. 2022. Genotype error biases trio-based estimates of haplotype phase accuracy. The American Journal of Human Genetics 109: 1016–1025.

Bu D, Luo H, Huo P, Wang Z, Zhang S, He Z, Wu Y, Zhao L, Liu J, Guo J, et al. 2021. KOBAS-i: intelligent prioritization and exploratory visualization of biological functions for gene enrichment analysis. Nucleic Acids Res 49: W317–W325.

Bukowicki M, Franssen SU, Schlötterer C. 2016. High rates of phasing errors in highly polymorphic species with low levels of linkage disequilibrium. Molecular Ecology Resources 16: 874–882.

Byrska-Bishop M, Evani US, Zhao X, Basile AO, Abel HJ, Regier AA, Corvelo A, Clarke WE, Musunuri R, Nagulapalli K, et al. 2022. High-coverage whole-genome sequencing of the expanded 1000 Genomes Project cohort including 602 trios. Cell 185: 3426–3440.e19.

Carss K, Halldorsson BV, Hou L, Liu J, Wheeler E, Lo Y, Kundu K, Huang Z, Lacey B, Dhindsa RS, et al. 2025. Whole-genome sequencing of 490,640 UK Biobank participants. Nature 1–10.

Carty BL, Dubocanin D, Murillo-Pineda M, Dumont M, Volpe E, Mikulski P, Humes J, Whittingham O, Fachinetti D, Giunta S, et al. 2026. Heterochromatin boundaries maintain centromere position, size and number. Nat Struct Mol Biol 33: 220–234.

Carvalho CMB, Lupski JR. 2016. Mechanisms underlying structural variant formation in genomic disorders. Nat Rev Genet 17: 224–238.

Cerezo M, Sollis E, Ji Y, Lewis E, Abid A, Bircan KO, Hall P, Hayhurst J, John S, Mosaku A, et al. 2025. The NHGRI-EBI GWAS Catalog: standards for reusability, sustainability and diversity. Nucleic Acids Res 53: D998–D1005.

Chen H, Patterson N, Reich D. 2010. Population differentiation as a test for selective sweeps. Genome Res 20: 393–402.

Cheng H, Jarvis ED, Fedrigo O, Koepfli K-P, Urban L, Gemmell NJ, Li H. 2022. Haplotype-resolved assembly of diploid genomes without parental data. Nat Biotechnol 40: 1332–1335.

Chiang CWK, Mangul S, Robles C, Sankararaman S. 2018. A Comprehensive Map of Genetic Variation in the World’s Largest Ethnic Group—Han Chinese. Mol Biol Evol 35: 2736–2750.

Chikhi R, Dufresne Y, Medvedev P. 2024. Constructing and personalizing population pangenome graphs. Nat Methods 1–2.

Chin C-S, Behera S, Khalak A, Sedlazeck FJ, Sudmant PH, Wagner J, Zook JM. 2023. Multiscale analysis of pangenomes enables improved representation of genomic diversity for repetitive and clinically relevant genes. Nat Methods 20: 1213–1221.

Collins RL, Glessner JT, Porcu E, Lepamets M, Brandon R, Lauricella C, Han L, Morley T, Niestroj L-M, Ulirsch J, et al. 2022. A cross-disorder dosage sensitivity map of the human genome. Cell 185: 3041–3055.e25.

Collins RL, Talkowski ME. 2025. Diversity and consequences of structural variation in the human genome. Nat Rev Genet 1–20.

Cong P-K, Bai W-Y, Li J-C, Yang M-Y, Khederzadeh S, Gai S-R, Li N, Liu Y-H, Yu S-H, Zhao W-W, et al. 2022. Genomic analyses of 10,376 individuals in the Westlake BioBank for Chinese (WBBC) pilot project. Nat Commun 13: 2939.

Conrad DF, Hurles ME. 2007. The population genetics of structural variation. Nat Genet 39: S30–S36.

Danecek P, Bonfield JK, Liddle J, Marshall J, Ohan V, Pollard MO, Whitwham A, Keane T, McCarthy SA, Davies RM, et al. 2021. Twelve years of SAMtools and BCFtools. GigaScience 10: giab008.

Deng Y, Nielsen R, Song YS. 2025. Robust and accurate Bayesian inference of genome-wide genealogies for hundreds of genomes. Nat Genet 57: 2124–2135.

Dwarshuis N, Kalra D, McDaniel J, Sanio P, Alvarez Jerez P, Jadhav B, Huang W (Eddy), Mondal R, Busby B, Olson ND, et al. 2024. The GIAB genomic stratifications resource for human reference genomes. Nat Commun 15: 9029.

Ebert P, Audano PA, Zhu Q, Rodriguez-Martin B, Porubsky D, Bonder MJ, Sulovari A, Ebler J, Zhou W, Serra Mari R, et al. 2021. Haplotype-resolved diverse human genomes and integrated analysis of structural variation. Science 372: eabf7117.

Ebler J, Ebert P, Clarke WE, Rausch T, Audano PA, Houwaart T, Mao Y, Korbel JO, Eichler EE, Zody MC, et al. 2022. Pangenome-based genome inference allows efficient and accurate genotyping across a wide spectrum of variant classes. Nat Genet 54: 518–525.

Edenberg HJ. 2007. The Genetics of Alcohol Metabolism: Role of Alcohol Dehydrogenase and Aldehyde Dehydrogenase Variants. Alcohol Res Health 30: 5–13.

Emanuel BS, Shaikh TH. 2001. Segmental duplications: an “expanding” role in genomic instability and disease. Nat Rev Genet 2: 791–800.

English AC, Menon VK, Gibbs RA, Metcalf GA, Sedlazeck FJ. 2022. Truvari: refined structural variant comparison preserves allelic diversity. Genome Biol 23: 271.

Ewing B, Hillier L, Wendl MC, Green P. 1998. Base-Calling of Automated Sequencer Traces UsingPhred. I. Accuracy Assessment. Genome Res 8: 175–185.

Falconer E, Hills M, Naumann U, Poon SSS, Chavez EA, Sanders AD, Zhao Y, Hirst M, Lansdorp PM. 2012. DNA template strand sequencing of single-cells maps genomic rearrangements at high resolution. Nat Methods 9: 1107–1112.

Fan S, Hansen MEB, Lo Y, Tishkoff SA. 2016. Going global by adapting local: A review of recent human adaptation. Science 354: 54–59.

Farré M, Micheletti D, Ruiz-Herrera A. 2013. Recombination Rates and Genomic Shuffling in Human and Chimpanzee—A New Twist in the Chromosomal Speciation Theory. Molecular Biology and Evolution 30: 853–864.

Fiddes IT, Lodewijk GA, Mooring M, Bosworth CM, Ewing AD, Mantalas GL, Novak AM, Bout A van den, Bishara A, Rosenkrantz JL, et al. 2018. Human-Specific NOTCH2NL Genes Affect Notch Signaling and Cortical Neurogenesis. Cell 173: 1356–1369.e22.

Fortier AL, Pritchard JK. 2025. Ancient trans-species polymorphism at the Major Histocompatibility Complex in primates eds. D. Enard and G.H. Perry. eLife 14: RP103547.

Gabriel SB, Schaffner SF, Nguyen H, Moore JM, Roy J, Blumenstiel B, Higgins J, DeFelice M, Lochner A, Faggart M, et al. 2002. The Structure of Haplotype Blocks in the Human Genome. Science 296: 2225–2229.

Gao Y, Yang X, Chen H, Tan X, Yang Z, Deng L, Wang B, Kong S, Li S, Cui Y, et al. 2023. A pangenome reference of 36 Chinese populations. Nature 619: 112–121.

Garg S. 2021. Computational methods for chromosome-scale haplotype reconstruction. Genome Biol 22: 101.

Garimella KV, Li Q, Wertz J, Lee SK, Cunial F, Huang Y, Mostovoy Y, Lorig-Roach R, English A, Su H, et al. 2025. Population-scale Long-read Sequencing in the All of Us Research Program. 2025.10.02.25336942. https://www.medrxiv.org/content/10.1101/2025.10.02.25336942v1 (Accessed October 9, 2025).

Garrison E, Kronenberg ZN, Dawson ET, Pedersen BS, Prins P. 2022. A spectrum of free software tools for processing the VCF variant call format: vcflib, bio-vcf, cyvcf2, hts-nim and slivar. PLOS Computational Biology 18: e1009123.

Gautier M, Klassmann A, Vitalis R. 2017. rehh 2.0: a reimplementation of the R package rehh to detect positive selection from haplotype structure. Molecular Ecology Resources 17: 78–90.

Gershman A, Sauria MEG, Guitart X, Vollger MR, Hook PW, Hoyt SJ, Jain M, Shumate A, Razaghi R, Koren S, et al. 2022. Epigenetic patterns in a complete human genome. Science 376: eabj5089.

Giner-Delgado C, Villatoro S, Lerga-Jaso J, Gayà-Vidal M, Oliva M, Castellano D, Pantano L, Bitarello BD, Izquierdo D, Noguera I, et al. 2019. Evolutionary and functional impact of common polymorphic inversions in the human genome. Nat Commun 10: 4222.

Girirajan S, Rosenfeld JA, Cooper GM, Antonacci F, Siswara P, Itsara A, Vives L, Walsh T, McCarthy SE, Baker C, et al. 2010. A recurrent 16p12.1 microdeletion supports a two-hit model for severe developmental delay. Nat Genet 42: 203–209.

Grant CE, Bailey TL, Noble WS. 2011. FIMO: scanning for occurrences of a given motif. Bioinformatics 27: 1017–1018.

Gu X, Yu J, Jiao K, Deng J, Xia X, Qiao K, Yue D, Gao M, Zhao C, Dong J, et al. 2024. Non-coding CGG repeat expansion in LOC642361/NUTM2B-AS1 is associated with a phenotype of oculopharyngodistal myopathy. Journal of Medical Genetics 61: 340–346.

Halldorsson BV, Palsson G, Stefansson OA, Jonsson H, Hardarson MT, Eggertsson HP, Gunnarsson B, Oddsson A, Halldorsson GH, Zink F, et al. 2019. Characterizing mutagenic effects of recombination through a sequence-level genetic map. Science 363: eaau1043.

Haller BC, Ralph PL, Messer PW. 2026. SLiM 5: Eco-evolutionary Simulations Across Multiple Chromosomes and Full Genomes. Mol Biol Evol 43: msaf313.

Hämälä T, Savolainen O. 2019. Genomic Patterns of Local Adaptation under Gene Flow in Arabidopsis lyrata. Mol Biol Evol 36: 2557–2571.

Han Y, Gu S, Oota H, Osier MV, Pakstis AJ, Speed WC, Kidd JR, Kidd KK. 2007. Evidence of Positive Selection on a Class I ADH Locus. The American Journal of Human Genetics 80: 441–456.

Hardison RC. 2025. Mechanisms of Globin Gene Regulation in Mammals. Annual Review of Genetics 59: 341–367.

Hasson D, Alonso A, Cheung F, Tepperberg JH, Papenhausen PR, Engelen JJM, Warburton PE. 2011. Formation of novel CENP-A domains on tandem repetitive DNA and across chromosome breakpoints on human chromosome 8q21 neocentromeres. Chromosoma 120: 621–632.

He Y, Zhang X, Peng M-S, Li Y-C, Liu K, Zhang Y, Mao L, Guo Y, Ma Y, Zhou B, et al. 2025. Genome diversity and signatures of natural selection in mainland Southeast Asia. Nature 1–10.

Headon DJ, Emmal SA, Ferguson BM, Tucker AS, Justice MJ, Sharpe PT, Zonana J, Overbeek PA. 2001. Gene defect in ectodermal dysplasia implicates a death domain adapter in development. Nature 414: 913–916.

Heden TD, Franklin MP, Dailey C, Mashek MT, Chen C, Mashek DG. 2023. ACOT1 deficiency attenuates high-fat diet–induced fat mass gain by increasing energy expenditure. JCI Insight 8. https://insight.jci.org/articles/view/160987 (Accessed January 18, 2026).

Hedrick PW. 2011. Population genetics of malaria resistance in humans. Heredity 107: 283–304.

Hempel M, Rivera Brugués N, Wagenstaller J, Lederer G, Weitensteiner A, Seidel H, Meitinger T, Strom TM. 2009. Microdeletion syndrome 16p11.2-p12.2: Clinical and molecular characterization. American Journal of Medical Genetics Part A 149A: 2106–2112.

Hickey G, Monlong J, Ebler J, Novak AM, Eizenga JM, Gao Y, Human Pangenome Reference Consortium, Abel HJ, Antonacci-Fulton LL, Asri M, et al. 2024. Pangenome graph construction from genome alignments with Minigraph-Cactus. Nat Biotechnol 42: 663–673.

Higgs DR, Vickers MA, Wilkie AOM, Pretorius IM, Jarman AP, Weatherall DJ. 1989. A Review of the Molecular Genetics of the Human α-Globin Gene Cluster. Blood 73: 1081–1104.

Hinch AG, Altemose N, Noor N, Donnelly P, Myers SR. 2014. Recombination in the Human Pseudoautosomal Region PAR1. PLOS Genetics 10: e1004503.

Hinrichs AS, Karolchik D, Baertsch R, Barber GP, Bejerano G, Clawson H, Diekhans M, Furey TS, Harte RA, Hsu F, et al. 2006. The UCSC Genome Browser Database: update 2006. Nucleic Acids Res 34: D590–D598.

Ho SS, Urban AE, Mills RE. 2020. Structural variation in the sequencing era. Nat Rev Genet 21: 171–189.

Hoffmann AA, Rieseberg LH. 2008. Revisiting the Impact of Inversions in Evolution: From Population Genetic Markers to Drivers of Adaptive Shifts and Speciation? Annual Review of Ecology, Evolution, and Systematics 39: 21–42.

Hofmeister RJ, Ribeiro DM, Rubinacci S, Delaneau O. 2023. Accurate rare variant phasing of whole-genome and whole-exome sequencing data in the UK Biobank. Nat Genet 55: 1243–1249.

Hollox EJ, Zuccherato LW, Tucci S. 2022. Genome structural variation in human evolution. Trends in Genetics 38: 45–58.

Hudson RR, Slatkin M, Maddison WP. 1992. Estimation of levels of gene flow from DNA sequence data. Genetics 132: 583–589.

Ignatieva A, Favero M, Koskela J, Sant J, Myers SR. 2025. The Length of Haplotype Blocks and Signals of Structural Variation in Reconstructed Genealogies. Mol Biol Evol 42: msaf190.

Iskow RC, Gokcumen O, Lee C. 2012. Exploring the role of copy number variants in human adaptation. Trends in Genetics 28: 245–257.

Jacobson AC, Weis JH. 2008. Comparative Functional Evolution of Human and Mouse CR1 and CR21,2. J Immunol 181: 2953–2959.

Jäger D, Stockert E, Güre AO, Scanlan MJ, Karbach J, Jäger E, Knuth A, Old LJ, Chen Y-T. 2001. Identification of a Tissue-specific Putative Transcription Factor in Breast Tissue by Serological Screening of a Breast Cancer Library1. Cancer Res 61: 2055–2061.

Jain C, Rhie A, Hansen NF, Koren S, Phillippy AM. 2022. Long-read mapping to repetitive reference sequences using Winnowmap2. Nat Methods 19: 705–710.

Ju D, Zhao M, Li C, Wei X, Stoneking M, Liu T, Feng X, Cao P, Fu Q. 2026. Ancient genomes chronicle the history of adaptive evolution in East Asia. 2026.10.16.759767. https://www.biorxiv.org/content/10.64898/2026.10.16.759767v1 (Accessed October 23, 2026).

Kamberov YG, Wang S, Tan J, Gerbault P, Wark A, Tan L, Yang Y, Li S, Tang K, Chen H, et al. 2013. Modeling Recent Human Evolution in Mice by Expression of a Selected EDAR Variant. Cell 152: 691–702.

Katoh K, Rozewicki J, Yamada KD. 2019. MAFFT online service: multiple sequence alignment, interactive sequence choice and visualization. Brief Bioinform 20: 1160–1166.

Kelleher J, Wong Y, Wohns AW, Fadil C, Albers PK, McVean G. 2019. Inferring whole-genome histories in large population datasets. Nat Genet 51: 1330–1338.

Kidd JM, Newman TL, Tuzun E, Kaul R, Eichler EE. 2007. Population Stratification of a Common APOBEC Gene Deletion Polymorphism. PLOS Genetics 3: e63.

King AJ, Songdej D, Downes DJ, Beagrie RA, Liu S, Buckley M, Hua P, Suciu MC, Marieke Oudelaar A, Hanssen LLP, et al. 2021. Reactivation of a developmentally silenced embryonic globin gene. Nat Commun 12: 4439.

Kirby A, Gnirke A, Jaffe DB, Barešová V, Pochet N, Blumenstiel B, Ye C, Aird D, Stevens C, Robinson JT, et al. 2013. Mutations causing medullary cystic kidney disease type 1 lie in a large VNTR in MUC1 missed by massively parallel sequencing. Nat Genet 45: 299–303.

Koenen J, Bachelerie F, Balabanian K, Schlecht-Louf G, Gallego C. 2019. Atypical Chemokine Receptor 3 (ACKR3): A Comprehensive Overview of its Expression and Potential Roles in the Immune System. Molecular Pharmacology 96: 809–818.

Koren S, Rhie A, Walenz BP, Dilthey AT, Bickhart DM, Kingan SB, Hiendleder S, Williams JL, Smith TPL, Phillippy AM. 2018. De novo assembly of haplotype-resolved genomes with trio binning. Nat Biotechnol 36: 1174–1182.

Krumsiek J, Arnold R, Rattei T. 2007. Gepard: a rapid and sensitive tool for creating dotplots on genome scale. Bioinformatics 23: 1026–1028.

Lalli JL, Bortvin AN, McCoy RC, Werling DM. 2025. A T2T-CHM13 recombination map and globally diverse haplotype reference panel improves phasing and imputation. http://biorxiv.org/lookup/doi/10.1101/2025.02.24.639687 (Accessed May 8, 2025).

Lam K-WG, Jeffreys AJ. 2006. Processes of copy-number change in human DNA: The dynamics of α-globin gene deletion. Proceedings of the National Academy of Sciences 103: 8921–8927.

Leffler EM, Gao Z, Pfeifer S, Ségurel L, Auton A, Venn O, Bowden R, Bontrop R, Wall JD, Sella G, et al. 2013. Multiple Instances of Ancient Balancing Selection Shared Between Humans and Chimpanzees. Science 339: 1578–1582.

Li H. 2025. Finding easy regions for short-read variant calling from pangenome data. Gigascience 14: giaf103.

Li H. 2021. New strategies to improve minimap2 alignment accuracy. Bioinformatics 37: 4572–4574.

Li H, Borinskaya S, Yoshimura K, Kal’ina N, Marusin A, Stepanov VA, Qin Z, Khaliq S, Lee M-Y, Yang Y, et al. 2009. Refined Geographic Distribution of the Oriental ALDH2*504Lys (nee 487Lys) Variant. Annals of Human Genetics 73: 335–345.

Li H, Durbin R. 2024. Genome assembly in the telomere-to-telomere era. Nat Rev Genet 25: 658–670.

Li P, Huang L, Zheng Y, Pan X, Peng R, Jiang Y, Finnell RH, Li H, Qiao B, Wang H-Y. 2017. A missense mutation in TCN2 is associated with decreased risk for congenital heart defects and may increase cellular uptake of vitamin B12 via Megalin. Oncotarget 8: 55216–55229.

Liao W-W, Asri M, Ebler J, Doerr D, Haukness M, Hickey G, Lu S, Lucas JK, Monlong J, Abel HJ, et al. 2023. A draft human pangenome reference. Nature 617: 312–324.

Logsdon GA, Ebert P, Audano PA, Loftus M, Porubsky D, Ebler J, Yilmaz F, Hallast P, Prodanov T, Yoo D, et al. 2025. Complex genetic variation in nearly complete human genomes. Nature 1–12.

Logsdon GA, Vollger MR, Eichler EE. 2020. Long-read human genome sequencing and its applications. Nat Rev Genet 21: 597–614.

Logsdon GA, Vollger MR, Hsieh P, Mao Y, Liskovykh MA, Koren S, Nurk S, Mercuri L, Dishuck PC, Rhie A, et al. 2021. The structure, function and evolution of a complete human chromosome 8. Nature 593: 101–107.

Luo H, Zhang P, Zhang W, Zheng Y, Hao D, Shi Y, Niu Y, Song T, Li Y, Zhao S, et al. 2023. Recent positive selection signatures reveal phenotypic evolution in the Han Chinese population. Science Bulletin 68: 2391–2404.

Ma X, Xu S. 2022. Archaic introgression contributed to the pre-agriculture adaptation of vitamin B1 metabolism in East Asia. iScience 25: 105614.

Ma Y, Liu S, Gao J, Chen C, Zhang X, Yuan H, Chen Z, Yin X, Sun C, Mao Y, et al. 2021. Genome-wide analysis of pseudogenes reveals HBBP1’s human-specific essentiality in erythropoiesis and implication in β-thalassemia. Developmental Cell 56: 478–493.e11.

Manichaikul A, Mychaleckyj JC, Rich SS, Daly K, Sale M, Chen W-M. 2010. Robust relationship inference in genome-wide association studies. Bioinformatics 26: 2867–2873.

Mao Y, Harvey WT, Porubsky D, Munson KM, Hoekzema K, Lewis AP, Audano PA, Rozanski A, Yang X, Zhang S, et al. 2024. Structurally divergent and recurrently mutated regions of primate genomes. Cell 187: 1547–1562.e13.

Marcus JH, Novembre J. 2017. Visualizing the geography of genetic variants. Bioinformatics 33: 594–595.

Martin M, Patterson M, Garg S, Fischer SO, Pisanti N, Klau GW, Schöenhuth A, Marschall T. 2016. WhatsHap: fast and accurate read-based phasing. 085050. https://www.biorxiv.org/content/10.1101/085050v2 (Accessed March 5, 2026).

Maruta G, Maeoka H, Tsunoda T, Akiyoshi K, Takagi S, Shirasawa S, Ishikura S. 2024. RAD52-mediated repair of DNA double-stranded breaks at inactive centromeres leads to subsequent apoptotic cell death. Nucleic Acids Res 52: 12961–12975.

Masson E, Ewers M, Paliwal S, Kume K, Scotet V, Cooper DN, Rebours V, Buscail L, Rouault K, Abrantes A, et al. 2023. The *PRSS3P2* and *TRY7* deletion copy number variant modifies risk for chronic pancreatitis. Pancreatology 23: 48–56.

Mathieson S, Mathieson I. 2018. *FADS1* and the Timing of Human Adaptation to Agriculture ed. E. Heyer. Molecular Biology and Evolution 35: 2957–2970.

May J, Evans JA, Timmann C, Ehmen C, Busch W, Thye T, Agbenyega T, Horstmann RD. 2007. Hemoglobin Variants and Disease Manifestations in Severe Falciparum Malaria. JAMA 297: 2220–2226.

McCarroll SA, Hadnott TN, Perry GH, Sabeti PC, Zody MC, Barrett JC, Dallaire S, Gabriel SB, Lee C, Daly MJ, et al. 2006. Common deletion polymorphisms in the human genome. Nat Genet 38: 86–92.

Mendez FL, Watkins JC, Hammer MF. 2013. Neandertal Origin of Genetic Variation at the Cluster of OAS Immunity Genes. Mol Biol Evol 30: 798–801.

Moorjani P, Amorim CEG, Arndt PF, Przeworski M. 2016. Variation in the molecular clock of primates. Proceedings of the National Academy of Sciences 113: 10607–10612.

Myers S, Freeman C, Auton A, Donnelly P, McVean G. 2008. A common sequence motif associated with recombination hot spots and genome instability in humans. Nat Genet 40: 1124–1129.

Nguyen L-T, Schmidt HA, von Haeseler A, Minh BQ. 2015. IQ-TREE: A Fast and Effective Stochastic Algorithm for Estimating Maximum-Likelihood Phylogenies. Mol Biol Evol 32: 268–274.

Nielsen MJ, Rasmussen MR, Andersen CBF, Nexø E, Moestrup SK. 2012. Vitamin B12 transport from food to the body’s cells—a sophisticated, multistep pathway. Nat Rev Gastroenterol Hepatol 9: 345–354.

Nielsen R, Vaughn AH, Deng Y. 2024. Inference and applications of ancestral recombination graphs. Nat Rev Genet 1–12.

Nurk S, Koren S, Rhie A, Rautiainen M, Bzikadze AV, Mikheenko A, Vollger MR, Altemose N, Uralsky L, Gershman A, et al. 2022. The complete sequence of a human genome. Science 376: 44–53.

Ottaviani D, LeCain M, Sheer D. 2014. The role of microhomology in genomic structural variation. Trends in Genetics 30: 85–94.

Pajic P, Gokcumen O. 2026. Evolutionary Balancing of Genetic Consequence and Innovation in Mammals Through Variable Number Tandem Repeats. Genome Biol Evol 18: evaf250.

Perry GH, Dominy NJ, Claw KG, Lee AS, Fiegler H, Redon R, Werner J, Villanea FA, Mountain JL, Misra R, et al. 2007. Diet and the evolution of human amylase gene copy number variation. Nat Genet 39: 1256–1260.

Pickrell JK, Coop G, Novembre J, Kudaravalli S, Li JZ, Absher D, Srinivasan BS, Barsh GS, Myers RM, Feldman MW, et al. 2009. Signals of recent positive selection in a worldwide sample of human populations. Genome Res 19: 826–837.

Pook T, Schlather M, de los Campos G, Mayer M, Schoen CC, Simianer H. 2019. HaploBlocker: Creation of Subgroup-Specific Haplotype Blocks and Libraries. Genetics 212: 1045–1061.

Pope NS, Tallman S, Jeffery B, Robertson D, Wong Y, Karthikeyan S, Ralph PL, Kelleher J. 2026. Tracing the evolutionary histories of ultra-rare variants using variational dating of large ancestral recombination graphs. 2026.01.07.698223. https://www.biorxiv.org/content/10.64898/2026.01.07.698223v1 (Accessed February 22, 2026).

Porubsky D, Harvey WT, Rozanski AN, Ebler J, Höps W, Ashraf H, Hasenfeld P, Paten B, Sanders AD, Marschall T, et al. 2023. Inversion polymorphism in a complete human genome assembly. Genome Biol 24: 100.

Porubsky D, Höps W, Ashraf H, Hsieh P, Rodriguez-Martin B, Yilmaz F, Ebler J, Hallast P, Maggiolini FAM, Harvey WT, et al. 2022. Recurrent inversion polymorphisms in humans associate with genetic instability and genomic disorders. Cell 185: 1986–2005.e26.

Pratto F, Brick K, Khil P, Smagulova F, Petukhova GV, Camerini-Otero RD. 2014. Recombination initiation maps of individual human genomes. Science 346: 1256442.

Prodanov T, Plender EG, Seebohm G, Meuth SG, Eichler EE, Marschall T. 2025. Locityper enables targeted genotyping of complex polymorphic genes. Nat Genet 57: 2901–2908.

Purcell S, Neale B, Todd-Brown K, Thomas L, Ferreira MAR, Bender D, Maller J, Sklar P, de Bakker PIW, Daly MJ, et al. 2007. PLINK: a tool set for whole-genome association and population-based linkage analyses. Am J Hum Genet 81: 559–575.

Quinlan AR, Hall IM. 2010. BEDTools: a flexible suite of utilities for comparing genomic features. Bioinformatics 26: 841–842.

Racimo F. 2016. Testing for Ancient Selection Using Cross-population Allele Frequency Differentiation. Genetics 202: 733–750.

Racimo F, Marnetto D, Huerta-Sánchez E. 2016. Signatures of Archaic Adaptive Introgression in Present-Day Human Populations. Mol Biol Evol msw216.

Raymond CK, Kas A, Paddock M, Qiu R, Zhou Y, Subramanian S, Chang J, Palmieri A, Haugen E, Kaul R, et al. 2005. Ancient haplotypes of the HLA Class II region. Genome Research 15: 1250–1257.

Refsum H, Johnston C, Guttormsen AB, Nexo E. 2006. Holotranscobalamin and Total Transcobalamin in Human Plasma: Determination, Determinants, and Reference Values in Healthy Adults. Clin Chem 52: 129–137.

Rhie A, Nurk S, Cechova M, Hoyt SJ, Taylor DJ, Altemose N, Hook PW, Koren S, Rautiainen M, Alexandrov IA, et al. 2023. The complete sequence of a human Y chromosome. Nature 621: 344–354.

Saayman X, Graham E, Nathan WJ, Nussenzweig A, Esashi F. 2023. Centromeres as universal hotspots of DNA breakage, driving RAD51-mediated recombination during quiescence. Molecular Cell 83: 523–538.e7.

Sabeti PC, Varilly P, Fry B, Lohmueller J, Hostetter E, Cotsapas C, Xie X, Byrne EH, McCarroll SA, Gaudet R, et al. 2007. Genome-wide detection and characterization of positive selection in human populations. Nature 449: 913–918.

Saitou M, Masuda N, Gokcumen O. 2022. Similarity-Based Analysis of Allele Frequency Distribution among Multiple Populations Identifies Adaptive Genomic Structural Variants. Mol Biol Evol 39. 10.1093/molbev/msab313 (Accessed November 11, 2025).

Saitou M, Satta Y, Gokcumen O. 2018. Complex Haplotypes of GSTM1 Gene Deletions Harbor Signatures of a Selective Sweep in East Asian Populations. G3 Genes|Genomes|Genetics 8: 2953–2966.

Sams AJ, Dumaine A, Nédélec Y, Yotova V, Alfieri C, Tanner JE, Messer PW, Barreiro LB. 2016. Adaptively introgressed Neandertal haplotype at the OAS locus functionally impacts innate immune responses in humans. Genome Biol 17: 246.

Saunier S, Calado J, Benessy F, Silbermann F, Heilig R, Weissenbach J, Antignac C. 2000. Characterization of the NPHP1 Locus: Mutational Mechanism Involved in Deletions in Familial Juvenile Nephronophthisis. The American Journal of Human Genetics 66: 778–789.

Schloissnig S, Pani S, Ebler J, Hain C, Tsapalou V, Söylev A, Hüther P, Ashraf H, Prodanov T, Asparuhova M, et al. 2025. Structural variation in 1,019 diverse humans based on long-read sequencing. Nature 1–11.

Schraiber JG, Akey JM. 2015. Methods and models for unravelling human evolutionary history. Nat Rev Genet 16: 727–740.

Selvaraj S, R Dixon J, Bansal V, Ren B. 2013. Whole-genome haplotype reconstruction using proximity-ligation and shotgun sequencing. Nat Biotechnol 31: 1111–1118.

Siewert KM, Voight BF. 2017. Detecting Long-Term Balancing Selection Using Allele Frequency Correlation. Molecular Biology and Evolution 34: 2996–3005.

Speidel L, Forest M, Shi S, Myers SR. 2019. A method for genome-wide genealogy estimation for thousands of samples. Nat Genet 51: 1321–1329.

Spence JP, Song YS. 2019. Inference and analysis of population-specific fine-scale recombination maps across 26 diverse human populations. Science Advances 5: eaaw9206.

Sudmant PH, Mallick S, Nelson BJ, Hormozdiari F, Krumm N, Huddleston J, Coe BP, Baker C, Nordenfelt S, Bamshad M, et al. 2015a. Global diversity, population stratification, and selection of human copy-number variation. Science 349: aab3761.

Sudmant PH, Rausch T, Gardner EJ, Handsaker RE, Abyzov A, Huddleston J, Zhang Y, Ye K, Jun G, Hsi-Yang Fritz M, et al. 2015b. An integrated map of structural variation in 2,504 human genomes. Nature 526: 75–81.

Sun Q, Li Y. 2025. Advances in haplotype phasing and genotype imputation. Nat Rev Genet 1–15.

Szpiech ZA. 2024. selscan 2.0: scanning for sweeps in unphased data. Bioinformatics 40: btae006.

Talbert PB, Henikoff S. 2010. Centromeres Convert but Don’t Cross. PLOS Biology 8: e1000326.

Taliun D, Harris DN, Kessler MD, Carlson J, Szpiech ZA, Torres R, Taliun SAG, Corvelo A, Gogarten SM, Kang HM, et al. 2021. Sequencing of 53,831 diverse genomes from the NHLBI TOPMed Program. Nature 590: 290–299.

Taylor DJ, Eizenga JM, Li Q, Das A, Jenike KM, Kenny EE, Miga KH, Monlong J, McCoy RC, Paten B, et al. 2024. Beyond the Human Genome Project: The Age of Complete Human Genome Sequences and Pangenome References. Annual Review of Genomics and Human Genetics 25: 77–104.

Terhorst J, Kamm JA, Song YS. 2017. Robust and scalable inference of population history from hundreds of unphased whole genomes. Nat Genet 49: 303–309.

The 1000 Genomes Project Consortium, Corresponding authors, Auton A, Abecasis GR, Steering committee, Altshuler DM, Durbin RM, Abecasis GR, Bentley DR, Chakravarti A, et al. 2015. A global reference for human genetic variation. Nature 526: 68–74.

The GTEx Consortium. 2020. The GTEx Consortium atlas of genetic regulatory effects across human tissues. Science 369: 1318–1330.

The International HapMap 3 Consortium. 2010. Integrating common and rare genetic variation in diverse human populations. Nature 467: 52–58.

Thorvaldsdóttir H, Robinson JT, Mesirov JP. 2013. Integrative Genomics Viewer (IGV): high-performance genomics data visualization and exploration. Brief Bioinform 14: 178–192.

Tribulatti MV, Carabelli J, Prato CA, Campetella O. 2020. Galectin-8 in the onset of the immune response and inflammation. Glycobiology 30: 134–142.

Tyson C, Sharp AJ, Hrynchak M, Yong SL, Hollox EJ, Warburton P, Barber JC. 2014. Expansion of a 12-kb VNTR containing the REXO1L1 gene cluster underlies the microscopically visible euchromatic variant of 8q21.2. Eur J Hum Genet 22: 458–463.

Vitti JJ, Grossman SR, Sabeti PC. 2013. Detecting Natural Selection in Genomic Data. Annual Review of Genetics 47: 97–120.

Voight BF, Kudaravalli S, Wen X, Pritchard JK. 2006. A Map of Recent Positive Selection in the Human Genome ed. L. Hurst. PLoS Biol 4: e72.

Vollger MR, Dishuck PC, Harvey WT, DeWitt WS, Guitart X, Goldberg ME, Rozanski AN, Lucas J, Asri M, Human Pangenome Reference Consortium, et al. 2023. Increased mutation and gene conversion within human segmental duplications. Nature 617: 325–334.

Vollger MR, Guitart X, Dishuck PC, Mercuri L, Harvey WT, Gershman A, Diekhans M, Sulovari A, Munson KM, Lewis AP, et al. 2022a. Segmental duplications and their variation in a complete human genome. Science 376: eabj6965.

Vollger MR, Kerpedjiev P, Phillippy AM, Eichler EE. 2022b. StainedGlass: interactive visualization of massive tandem repeat structures with identity heatmaps. Bioinformatics 38: 2049–2051.

Wagner J, Olson ND, Harris L, McDaniel J, Cheng H, Fungtammasan A, Hwang Y-C, Gupta R, Wenger AM, Rowell WJ, et al. 2022. Curated variation benchmarks for challenging medically relevant autosomal genes. Nat Biotechnol 40: 672–680.

Wang Y, Duan Z, Chen D, Shi D, Ding Y, Wang Z, Li B, Wang Z, Guo M, Yang W, et al. 2026. The 1000 Chinese Pangenome empowers medical and population genetics. Nature 1–10.

Wong Y, Ignatieva A, Koskela J, Gorjanc G, Wohns AW, Kelleher J. 2024. A general and efficient representation of ancestral recombination graphs. Genetics 228: iyae100.

Wu D, Yang C, Chen Q, Suo M, Zhou F, Liu A, Yu D, Nie L, Yang T, Sun Y, et al. 2026. Hidden genetic diversity in 320 nearly-complete East Asian genome assemblies. 2026.07.27.740875. https://www.biorxiv.org/content/10.64898/2026.07.27.740875v1 (Accessed August 23, 2026).

Xue Y, Sun D, Daly A, Yang F, Zhou X, Zhao M, Huang N, Zerjal T, Lee C, Carter NP, et al. 2008. Adaptive Evolution of UGT2B17 Copy-Number Variation. The American Journal of Human Genetics 83: 337–346.

Yan SM, Sherman RM, Taylor DJ, Nair DR, Bortvin AN, Schatz MC, McCoy RC. 2021. Local adaptation and archaic introgression shape global diversity at human structural variant loci ed. G.H. Perry. eLife 10: e67615.

Yang C, Zhou Y, Song Y, Wu D, Zeng Y, Nie L, Liu P, Zhang S, Chen G, Xu J, et al. 2023a. The complete and fully-phased diploid genome of a male Han Chinese. Cell Res 33: 745–761.

Yang X, Wang X, Zou Y, Zhang S, Xia M, Fu L, Vollger MR, Chen N-C, Taylor DJ, Harvey WT, et al. 2023b. Characterization of large-scale genomic differences in the first complete human genome. Genome Biol 24: 157.

Yilmaz F, Karageorgiou C, Kim K, Pajic P, Scheer K, HUMAN GENOME STRUCTURAL VARIATION CONSORTIUM, Beck CR, Torregrossa A-M, Lee C, Gokcumen O. 2024. Reconstruction of the human amylase locus reveals ancient duplications seeding modern-day variation. Science 386: eadn0609.

Yoo D, Rhie A, Hebbar P, Antonacci F, Logsdon GA, Solar SJ, Antipov D, Pickett BD, Safonova Y, Montinaro F, et al. 2025. Complete sequencing of ape genomes. Nature 1–18.

Zhang C, Dong S-S, Xu J-Y, He W-M, Yang T-L. 2019. PopLDdecay: a fast and effective tool for linkage disequilibrium decay analysis based on variant call format files ed. R. Schwartz. Bioinformatics 35: 1786–1788.

Zhao H, Sun Z, Wang J, Huang H, Kocher J-P, Wang L. 2014. CrossMap: a versatile tool for coordinate conversion between genome assemblies. Bioinformatics 30: 1006–1007.

Zhao Y, Lockhart S, Liu J, Li X, Cortes A, Hua X, Gardner EJ, Kentistou KA, Cañadas-Garre M, Fabian L, et al. 2025. Population-scale gene-based analysis of whole-genome sequencing provides insights into metabolic health. Nat Genet 57: 2436–2444.

