## SUPPLEMENTARY INFORMATION for "Population-scale human genome assemblies reveal haplotype structure and natural selection at structurally complex loci"

E-mail: aprilwei@cornell.edu (X.W.); guojiezhang@zju.edu.cn (G.Z.)


This file includes:

1. Supplementary Methods;

2. Supplementary Figures 1–59;

3. Supplementary References.

### CONTENT


- CONTENT ... 2
- Supplementary Methods ... 3
  - Short-read sequencing data processing ... 3
  - Variant filter and allele frequency comparison ... 3
  - Validation of pangenome-specific SNPs using HiFi read alignments ... 4
  - Genotype imputation for assembly-derived callsets ... 4
  - PRDM9 allele diversity ... 5
  - Inference of ancestral and derived states of SNPs and SVs ... 6
  - ARG inference on assembly-derived and SR-derived datasets ... 7
  - ARG Statistics ... 7
  - ARG-based Positive Selection Scan ... 9
  - Probability of Reaching a Specific Allele Frequency ... 12
  - ARG-based Balancing Selection Scan ... 13
  - Pairwise TMRCA of the HLA region ... 13
  - SV selection scan and statistical calibration ... 14
  - 1KCP eQTLs analysis ... 16
  - UK Biobank SV association ... 17
    - Genotyping 378 candidate SVs in 490,086 UK Biobank individuals ... 17
    - Association Analysis ... 18
  - Block-wide multiallelic Lewontin’s $D'$ estimation of the SCRs ... 18
  - Structure haplotype construction ... 21
  - Detection of interlocus gene conversion between *HBZ* and *HBZP1* ... 23
  - ARG-based inference of long-spanning clades using DoLoReS ... 23
- Supplementary Figures ... 25
  - Section 1 (Supplementary Fig. 1−10) ... 25
  - Section 2 (Supplementary Fig. 11–15) ... 36
  - Section 3 (Supplementary Fig. 16−32) ... 41
  - Section 4 (Supplementary Fig. 33−37) ... 59
  - Section 5 (Supplementary Fig. 38−51) ... 64
  - Section 6 (Supplementary Fig. 52−58) ... 79
- Supplementary Reference ... 87

### Supplementary Methods

#### Short-read sequencing data processing

**Small variant calling using GATK.** Briefly, for 160 APGp1 samples, we processed all paired-end 150-bp short reads (SR) using fastp (v0.23.4) (Chen et al. 2018) with the parameters ‘*-u 30 -q 20*’ for quality trimming and adapter removal. Clean reads were uniformly down-sampled to 33× and aligned to CRGh38 and T2T-CHM13v2.0+HG002Y using *bwa mem* (Li 2013). Small variants were called using GATK HaplotypeCaller (v4.1.8.1) (Auwera et al. 2013), and merged with bcftools concat (v1.16) (Danecek et al. 2021). For the resulting VCF, variant call accuracy was estimated via Variant Quality Score Recalibration (VQSR) with lifted public resources of dbsnp, hapmap, omni, 1KG phase 1, known_indels and Mills_and_1000G_gold_standard.indels (download from: https://s3-us-west-2.amazonaws.com/human-pangenomics/index.html?prefix=T2T/CHM13/assemblies/variants/GATK_CHM13v2.0_Resource_Bundle/) and further filtered using VariantFiltration in GATK with “Filter != PASS, alt allele = “*”, Missing rate > 5%, Hardy-Weinberg $P$-value $< \times 10^{-10}$ (for autosome and PAR only), Mendelian Error Rate > 5%, VQSLOD < 0”.

**SR-based structural variant calling using Manta.** Structural variants (SVs) were independently identified for each sample using Manta (v1.6.0) (Chen et al. 2016). Sorted and indexed BAM files aligned to T2T-CHM13v2.0 using BWA-MEM were provided to Manta using “*configManta.py --bam ${BAM} --referenceFasta ${chm13v2.0.fa} --runDir ${DIR}*”. Germline SV calling was performed using “*runWorkflow.py -m local -j 16*”, with all other parameters set to default values. Given the well-documented limitations of SR-based *de novo* SV discovery, single-caller results were considered a conservative estimate of SR-based SV recovery rather than a comprehensive callset. Autosomal heterozygous SVs were therefore used exclusively for per-sample comparisons with PanGenie-genotyped, assembly-derived SVs.

**SR-based SV genotyping using PanGenie.** For 160 APGp1 individuals and 136 parents with available GATK-based variant calls, we additionally performed PanGenie-based genotyping, using the HPRCy1+HGSVC3 (APGp1−) reference panel and the pipeline detailed in the main text (see Methods, Pangenome genotyping). Subsequently, PanGenie-genotyped SVs were combined with GATK-called small variants for phasing comparisons. The genotyped SVs were also used to evaluate candidate SVs linked to positively selected haplotypes.

#### Variant filter and allele frequency comparison

For variants in autosomes and PAR1/2, we applied the following conditions for variant filtering: (1) Genotype missingness < 5%; (2) minor allele count (MAC) ≥ 1; (3) Hardy-Weinberg equilibrium (HWE) $P$-value $> 1 \times 10^{-10}$. For variants in non-PAR chrX and non-PAR chrY, we kept the VCF in a haploid format and did not apply HWE filtration in consideration of relatively small and unbalanced sample size (60 females and 208 males; **Supplementary Table 1**). We used ‘*bcftools isec -c none*’ to intersect assembly-derived and SR-derived small variants called on autosomes, then extracted the AF information for all shared variants.

#### Validation of pangenome-specific SNPs using HiFi read alignments

To assess the reliability of SNPs uniquely identified by the pangenome-based approach, we performed an alignment-based validation using PacBio HiFi sequencing data (down-sampled to 33×) from 160 APGp1 individuals. Autosomal biallelic SNPs were classified as pangenome-specific or shared with SR-based variant calls using BCFtools with “*isec -c none*”, requiring identical chromosome, position, reference and alternative alleles. Corresponding HiFi-based germline variant calls were obtained from conventional linear-reference alignments against CHM13v2.0 followed by DeepVariant (v1.6.0) (Poplin et al. 2018) with default parameters. Validation was performed at both the variant and genotype levels. For site-level comparisons between pangenome-specific and shared SNPs, one alternative-allele carrier was reproducibly selected per site, whereas all alternative-allele carriers were retained for genotype-level assessment of pangenome-specific SNPs. Phasing information was disregarded when comparing genotypes.

For each pangenome alternative-allele carrier, we first queried the corresponding HiFi-derived DeepVariant callset for an exact allele match. Variants were considered independently re-called when the matching DeepVariant record passed quality filtering (`FILTER=PASS`), with genotype quality (GQ) $\geq 20$, read depth (DP) $\geq 8$ and a genotype containing the same alternative allele. Exact-genotype concordance additionally required agreement in alternative-allele dosage. High-confidence homozygous-reference calls (`0/0`; `FILTER=PASS` or `RefCall`, GQ $\geq 20$ and DP $\geq 8$) were classified as reference-discordant. For sites without an informative DeepVariant call, we further examined the corresponding HiFi alignments using targeted SAMtools *mpileup* (v1.19.2) (Danecek et al. 2021), retaining bases with mapping quality $\geq 20$ and base quality $\geq 20$. Additional read-level support required a depth of at least eight reads, at least three alternative-allele-supporting reads and an alternative-allele fraction $\geq 0.20$. Allele fractions of 0.20–0.80 for heterozygous genotypes and $\geq 0.80$ for homozygous-alternative genotypes were considered genotype-compatible. Sites with adequate coverage but no alternative-allele-supporting reads were classified as reference-discordant, whereas sites with insufficient alternative-allele evidence were considered ambiguous. Sites with fewer than eight usable reads or without evaluable coverage were excluded from the evaluable denominator.

We calculated three complementary validation metrics: (i) the DeepVariant re-call rate, defined as the proportion of evaluable alternative-allele carriers independently re-called by DeepVariant; (ii) the combined HiFi support rate, defined as the proportion supported by either DeepVariant or additional direct HiFi read evidence; and (iii) conditional exact-genotype concordance, defined as the proportion of matching genotypes among carriers with high-confidence DeepVariant genotype calls. Validation metrics were summarized genome-wide and across individuals and stratified by allele frequency and genomic context (**Supplementary Fig. 4**). Allele frequencies were recalculated from the 160 individuals, with singleton variants defined by a minor allele count of one and additional categories defined by minor allele frequencies of $< 1\%$, 1–5% and $\geq 5\%$. Genomic stratification used GIAB-defined accessibility masks to distinguish easy and difficult regions, together with annotations of homopolymers, tandem repeats, low-mappability regions and segmental duplications.

#### Genotype imputation for assembly-derived callsets

Current phasing and imputation tools do not support imputing missing genotypes in phased VCFs without altering the original phasing status and genotypes. To preserve the phasing structure of assembly-derived haplotypes, we implemented a two-step procedure combining standard imputation with post hoc correction. Briefly, imputation was first performed using conventional phasing/imputation tools, after which a custom script reconciled the imputed genotypes with the original pangenome phasing. For each sample, heterozygous variants shared between the original and imputed VCFs were compared to classify genomic segments into three categories: switched, non-switched, and undetermined. Missing genotypes were then filled according to local phasing consistency. In non-switched regions, missing alleles were imputed using the corresponding haplotype genotype, whereas in switched regions they were assigned from the opposite haplotype. In undetermined regions, if a genotype observed in one haplotype of the original VCF was present in either haplotype of the imputed VCF, the missing genotype was assigned to the alternative haplotype; otherwise, the imputed genotype from the phased VCF was retained. This procedure preserves the original pangenome haplotype structure while producing a fully imputed phased VCF suitable for downstream analyses.

For pangenome-derived phased VCFs from 536 globally distributed haplotype-resolved assemblies, we applied the same SHAPEIT5-based phasing pipeline together with the custom post-correction script to generate a fully imputed pangenome VCF. The resulting dataset was used for SV-centric selection scans.

#### PRDM9 allele diversity

**Identification of the *PRDM9* allele and the ZF unit.** Nucleotide sequences for *PRDM9* $C_2H_2$ zinc fingers (ZFs) were obtained from Alleva et al. (2021), which were then used as the custom library for RepeatMasker (v4.1.2-pl) (https://www.repeatmasker.org/RepeatMasker/) to locate the range of ZFs in reference CHM13v2.0 with the following command: “*RepeatMasker -pa 6 -nolow -lib ZF.fa CHM13v2.PRDM9.exon11.fa*”. Subsequently, ZF sequences for each sample were extracted from the pangenome HAL file using the command:

```
halLiftover CHM13v2_APGp1-HPRCp1-HGSVCp3_MC_chr5.full.hal CHM13_Hap_chr5 <(echo -e "CHM13_Hap_chr5\t23634386\t23635478") ${sample_name} ${sample_name}.bed

start=`head -1 ${sample_name}.bed | cut -f 2`

end=`tail -1 ${sample_name}.bed | cut -f 3`

chrom=`rg '>' $fa_file | sed 's/>//g'`

fxTools getseq $fa_file -r <(echo -e "$chrom\t$start\t$end") > ${sample_name}.fa
```

One haplotype (HG03579_Mat) contained a truncated ZF array, likely resulting from misassembly, and was excluded from downstream analyses. For the remaining samples, we assigned known ZFs to each 84-bp unit to annotate the *PRDM9* ZF alleles and designated previously unreported ZFs as *ZF_New_i*. In total, we identified four novel ZFs and 40 *PRDM9* alleles, including 11 previously unreported alleles.

**Motif binding analysis.** By scoring alleles based on similarity of predicted DNA-contact residues, we assigned ten novel alleles to the A-type and one to the C-type (Alleva et al. 2021). Binding preferences (position weight matrices, PWMs) for each *PRDM9* allele were predicted from the amino acid sequences using a polynomial support vector machine model (Persikov and Singh 2014). Alleles were then clustered into A-type and C-type groups based on their PWMs using the *motifStack* function in the R package *motifPiles*. Residues corresponding to known PRDM9-A and PRDM9-C binding sites were highlighted, and motifs were aligned to facilitate comparison of these positions.

#### Inference of ancestral and derived states of SNPs and SVs

**T2T-CHM13-native ancestral sequence.** We used the recently released 10-way CHM13v2-based T2T apes alignment (downloaded from: https://cgl.gi.ucsc.edu/data/cactus/t2t-apes/8-t2t-apes-2023v2/) generated by progressive Cactus and pairwise chains produced by wfmash (Yoo et al. 2025). The reconstructed ancestral sequence was obtained from https://vertgenlab.cloud.duke.edu/publications/primateT2THAQER/recon.hcaT2T.humanT2T/chr*.mleRecon.fa.gz (Luo et al. 2026) and was used to determine the ancestral and derived states of biallelic SNPs.

**Inference of ancestral and derived states of biallelic SNPs.** Ancestral alleles were extracted using “*samtools faidx ancestro.fa -r biallelic_SNPs.txt*”. Sites with ambiguous ancestral bases (N or “-”) were excluded. The inferred ancestral allele was added to VCF records using “*bcftools annotate -c CHROM, POS, INFO/AA*”. Reference and alternative allele of each SNP in VCFs were then polarized into ancestral and derived allele using “*bcftools +fixref -f ancestor.fa -i AA -m flip*”.

**Inference of ancestral and derived states of biallelic SVs.** To infer the ancestral state of each biallelic structural variant (SV), we used chimpanzee, bonobo and gorilla as outgroup species and referred to the method used in previous studies (The 1000 Genomes Project Consortium et al. 2015). For each SV, 5-kb flanking sequences on both sides were independently lifted to each outgroup genome using the UCSC liftOver (parameters: *-minMatch=0.80 -multiple*) with the chain files (downloaded from https://cgl.gi.ucsc.edu/data/cactus/t2t-apes/8-t2t-apes-2023v2/chains/). Only SVs for which both flanking regions were uniquely lifted to the same chromosome in a given outgroup species were retained for ancestral state determination in that species; all others were labelled “Indeterminate”.

For each retained SV, the reference sequence comprising the SV and flanking regions was extracted from T2T-CHM13v2.0, and the alternative sequence was generated by replacing the reference allele with the alternative allele. Homologous regions from the three outgroup genomes were retrieved based on liftOver coordinates. These five sequences (reference, alternative, and the three outgroup homologous sequences) were then aligned using MUSCLE (v3.8.31) (Edgar 2022). Sequence identity between each allele and the corresponding outgroup sequence was calculated. An SV allele was considered present in an outgroup if either (i) the reference allele showed $>80\%$ identity and the alternative allele $< 20\%$, or (ii) the alternative allele showed $>80\%$ identity and the reference allele $< 20\%$. The higher-identity allele was recorded as the ancestral state for that species. SVs supported by fewer than two outgroups, or showing discordant states across outgroups, were classified as “Indeterminate”. For all remaining SVs, the ancestral state was defined as the consistent allele state observed across the outgroup species.

#### ARG inference on assembly-derived and SR-derived datasets

We constructed ARGs using both assembly-derived and SR-derived datasets. The short-read dataset comprised APGp1-CHA samples and was imputed during phasing; therefore, no missingness filters were applied. The assembly-based dataset included the same APGp1-CHA samples, from which we removed variants with >10% missingness and individuals with ≥5% missing variants on any autosomes. After filtering, we restricted both datasets to the same overlapping 97 unrelated samples.

ARGs were then inferred on three subsets:

1. Assembly CHA: APGp1-CHA-only individuals from the assembly-derived dataset.
2. SR CHA: CHA-only individuals from the SR-derived dataset.
3. Assembly EAS: 173 individuals from the EAS superpopulation (a superset of the 100 APGp1-CHA individuals) from the assembly-derived dataset.

For all datasets, CHM13v2.0 was used as the reference. We used the ape multiple alignment from Yoo et al. (2025) for polarizing the data during ARG inference, specifically the human-chimpanzee common ancestor aligned sequence. We used the pyrho-generated, masked, population-averaged recombination maps from Lalli et. al. (2025) during ARG inference. All non-SNP sites were removed before inference, whereas multi-allelic SNP sites were retained.

ARGs were constructed using tsinfer (Kelleher et al. 2019) and tsdate (Pope et al. 2026) with a mutation rate of $1.25 \times 10^{-8}$. A known challenge in ARG inference on real data is the handling of missing information and site filtering. In tsinfer, missing alleles do not contribute to local tree construction but can be “imputed” after the trees are created, and subsequently used for coalescence time calculations. The same principle also applies to sites without a known ancestral state (e.g., those falling in gaps of the multiple alignment). ARG tree topology relies solely on non-missing alleles at each site; thus, a high proportion of missingness reduces the accuracy of the affected coalescent trees. However, SNPs with high missingness can still serve as informative sites for coalescence time estimation. This motivated our missingness thresholds, which ensure sufficient signal for local tree construction.

Many other ARG inference tools do not support missing alleles or missing ancestral states, requiring such sites to be filtered out entirely. Extensive missing information can lead to the removal of many sites, altering the distribution of segregating sites in a way that biases coalescent time estimates. A similar issue arises from the presence or absence of large SVs, which can create large gaps between SNPs and thereby affect coalescence time inference. Specifically, the coalescent model may interpret the areas around the gaps as locally reduced mutation rates, whereas in fact they may result from SVs being absent in a particular subset of samples.

#### ARG Statistics

We compare ARGs for the assembly-derived and SR-derived datasets (**Supplementary Fig. 16**). The SR-derived dataset contains fewer SNPs than the assembly-derived dataset, likely for two reasons: (1) assembly resolves more regions of the genome, and (2) the SR-derived dataset was phased against the 1kGP panel, so sites mismatching that panel were discarded. The number of unique alternate alleles follows the same pattern as the number of SNPs, because most sites are bi-allelic. These two simple measures are shown primarily as a reference to compare with the ARG-based statistics.

Since there are more polymorphic sites in the assembly-derived dataset, and thus more opportunities to detect recombinations, we would expect the assembly-derived dataset to have more local trees in the ARG. For most chromosomes, this is not the case, which may indicate improved data quality in the assembly-derived dataset: phasing or genotyping errors may cause discrepancies in the sample set and tree topology conflicts, which can be resolved via adding new trees (i.e., spurious recombinations) to the ARG.

The mapped mutation ratio is defined as the proportion of mutation nodes in the ARG compared to the proportion of unique variants. Under the infinite sites model and perfect ARG inference, every variant would map perfectly to a single node, yielding a ratio of 1. We interpret this ratio as a measure of “consistency” of the data for ARG inference: if the phasing is incorrect, or there are genotyping errors in the dataset, then this likely will introduce hard-to-map mutations. The assembly-derived data include additional regions not captured or called by the SR data, many of which harbor complex variants. Consequently, the overall per-chromosome mutation mapping ratio is often similar or worse for the assembly-derived dataset compared to the SR-derived dataset (see **Supplementary Fig. 19** for an extreme example on chromosome 22, unmasked assembly-derived callset was used and shown). However, when we restrict analysis to SNPs shared between assembly- and SR-derived datasets, the ARG from the assembly-derived dataset exhibits a lower mutation mapping ratio. When we built ARGs from variants only at sites that are polymorphic in both the Assembly and SR datasets (“intersection data”, **Supplementary Fig. 17**) we see this same pattern of Assembly-derived ARGs having lower mutation mapping ratio, indicating this may be a property of the improved phasing or variant ascertainment of the Assembly dataset. As expected the *Ne* estimates from Assembly and SR-derived ARGs are very similar on the intersection data.

We estimated the effective population size as $1/(2 \times \text{coalescence rate})$, where the coalescence rate was computed via tskit's “*pair_coalescence_rates()*” method using a single window spanning 0 to infinity. In the SR data, the effective population size is estimated to be smaller, which means that, on average, haplotypes coalesce more rapidly. Faster coalescence implies that the distribution of times at the coalescence nodes is shifted downward (toward more recent times). This could be an artifact of the SR data having fewer sites: given a constant mutation rate, more segregating sites between a pair of haplotypes imply that more time has elapsed since their coalescence. The total branch length ($T_{total}$, **Supplementary Fig. 18**) has a higher mean across all autosomes in the assembly-derived data. Again, this could be explained by the assembly-derived data having more segregating sites, if those sites increase SNP density (not just range) along the genome.

Assembly-based ARGs are expected to be improved in multiple respects: phasing accuracy, variant calling quality, and coverage of genomic regions that are inaccessible to short reads (**Supplementary Fig. 19**). On chromosome 22, the assembly-based ARG covers regions near the beginning of the chromosome that are absent from the SR-derived data. However, some of these regions contain structural variation that violates key ARG assumptions (linear genome coordinates, a molecular clock, the infinite sites model, etc.), resulting in localized poor mutation mapping. Poor mutation mapping is a sign that the local tree in the ARG is discordant with some of the mutations that the tree spans, or that assumptions of the ARG inference method have been violated.

#### ARG-based Positive Selection Scan

**Definition.** In Speidel et al. (2019), they gave the following formulation for the probability that a mutation spreads to $f_N$ haplotypes in a dataset of $N$ haploid samples:

$$P(f_N) = \frac{(f_N - 1)\frac{N - f_N - 1}{k - 3}}{\frac{N - 1}{k - 1}} \tag{1}$$

Here, $k$ is the number of disjoint lineages at time $t$ when one lineage containing the mutation of interest splits into two. The relevant equation from Griffiths and Tavaré (1998) concerns a particular lineage (mutation node) having $b$ descendants at the time when there are $k$ lineages (ancestors) present. Here we continue to use $f_N$ (instead of $b$ from Griffiths and Tavaré) as the number of haploid samples reached by the mutation at time 0.

In the tskit tree-sequence format (Wong et al. 2024), mutations are mapped to edges above a node (the "mutation node"). The time $t$ of the mutation node, equivalent to Speidel et al. (2019), is then the time that the tree below the mutation splits. For general tree-sequences, each node may split into more than 2 children, so we need to extend the test to handle more than 2 lineages (for example, tsinfer often creates nodes with more than 2 children).

Assuming all samples are exchangeable, the total number of combinations for splitting $N$ samples into $k$ ancestral lineages is $\frac{N - 1}{k - 1}$: if all samples are listed in a row, there are $(N\text{-}1)$ possible gaps between the adjacent samples where each gap can have at most one split, and if we place a total number of $(k\text{-}1)$ splits into the gaps, we would get $k$ groups of the samples, where each group has at least one sample.

Let $x$ be the number of lineages ancestral to $f_N$ present-day samples carrying the mutation at time $t$, and $(k - x)$ the number of lineages ancestral to the other $(N - f_N)$ samples carrying the ancestral allele at time $t$. Similar to the above derivation, there are $\frac{f_N - 1}{x - 1}$ number of combinations for splitting $f_N$ number of samples into x ancestral lineages and $\frac{N - f_N - 1}{k - x - 1}$ number of combinations to split $(N - f_N)$ samples into $(k\text{-}x)$ ancestral lineages. Therefore, we get:

$$P(f_N) = \frac{\frac{f_N - 1}{x - 1}\frac{N - f_N - 1}{k - x - 1}}{\frac{N - 1}{k - 1}} \tag{2}$$

Equation (2) is the more general form, setting $x=2$ leads equation (2) to become equation (1). In this equation, we do not consider the order of nodes.

Alternatively, we can derive the combinatorics using a forward-in-time branching process (assuming an enforced order). Suppose that at each time there can be only one branching event, and at each branching event, the number of possible lineages to choose from is the same as the current number of lineages. This leads to:

| | **MT** | **AA** | **Total** |
|---|---|---|---|
| $t_x$ | $x$ | $k-x$ | $k$ |

| | | | |
|---|---|---|---|
| $t_N$ | $f_N$ | $N-f_N$ | $N$ |
| $C_b$ | $\frac{(f_N-1)!}{(x-1)!}$ | $\frac{(N-f_N-1)!}{(k-x-1)!}$ | $\frac{(N-1)!}{(k-1)!}$ |

We also need to consider the order of bifurcating events of mutation (MT) and ancestral allele (AA) by choosing ($f_N$ - $x$) events from ($N$ - $k$) bifurcating events, which is simply: $\frac{N-k}{f_N-x}$.

Therefore, we get:

(3)

$$P=\frac{C_{b(WT)}C_{b(MT)}\frac{N-k}{f_N-x}}{C_{b(total)}}$$

$$=\frac{\frac{f_N-1}{x-1}\frac{N-f_N-1}{k-x-1}}{\frac{N-1}{k-1}}$$

The above derivation assumes a tree is observed with a particular node order (node order in the time period from $x$ to $N$ matters), and results in the same form as equation (2). This means that the two derivations would arrive at the same result, so it is safe to ignore the node order in the tree when actually computing the probability.

We can then compute an analytical *P*-value for each mutation under the null hypothesis ($H_0$) that the mutation is neutral (i.e., lineages with and without the mutation are equally likely to have descendants) versus the alternative hypothesis ($H_1$) that the x lineages carrying the mutation are more likely to have descendants:

$$p=\sum_{f=f_N}^{f=N-(k-x)} P(f)$$

With tsinfer ARGs, there are two additional scenarios that we need to consider. First, a single mutation can be mapped to two disjoint subtrees (**Supplementary Fig. 20**). Second, a single mutation can be mapped to two nested subtrees (**Supplementary Fig. 21**). In the second case, another mutation (represented by the blue X in **Supplementary Fig. 21**) occurs at the same site, producing a different allele (at the same site) for a subset of the outer tree. This different allele could be the ancestral allele (a “back mutation”), or not (if the data is not bi-allelic).

For the second scenario (recurrent mutation), we only need to consider cases where “blocking mutation” (i.e., another mutation of the same site but with a different allele) is immediately below mutations of interest (as illustrated in **Supplementary Fig. 21**). In this case, we need to continue searching down the other (unblocked) child for the node where the number of lineages splits below the mutation of interest. Alternatively, we can simply skip this mutation, as immediate blocking should happen very rarely.

For the first scenario (separate subtrees), we have both a conservative approach and an aggressive approach to approximate the actual test statistic value that assumes there is a single subtree. The conservative *P*-value is computed from the oldest mutation subtree in each set of equivalent mutations (same position and allele), and $f_N$ is computed only from that mutation subtree. The aggressive *P*-value uses $k$ from the oldest mutation subtree but the $f_N$ from all equivalent mutation subtrees, which can yield a smaller *P*-value.

Finally, we use the average mapped mutation ratio as a measure of tree quality. If a tree contains many mutations that are poorly mapped (they must be mapped to multiple nodes instead of a single node), this may indicate that the topology (which is critical for the positive selection scan) is inaccurate. We ignore all results for trees exceeding 2.5 nodes per mutation on average.

**Testing.** We simulated data under different scenarios to evaluate the behavior of our ARG-based positive selection test. For each scenario, we exported simulated data to VCF, and subsequently to IGD (DeHaas and Wei 2025) and then inferred ARGs using tsinfer.

First, we used SLiM (Haller et al. 2026) to simulate a neutral test and two different levels of selection, with 50 individuals in a single population. As shown in **Supplementary Fig. 22**, the *P*-values form a peak around the selected SNP for both selection coefficients.

For neutral simulations, we used stdpopsim (Gower et al. 2025) with the GRCh38 chromosome length and the recombination map of chromosome 12, employing the OutOfAfrica_4J17 demographic model. To test the impact of demography and multiple populations, we performed three additional tests on:

1. single population but complex demography: OutOfAfrica_4J17, 100 individuals from CHB.
2. two populations that are more closely related than other populations in the model: OutOfAfrica_4J17, 50 individuals from CHB and 50 individuals from JPT.
3. OutOfAfrica_4J17, 34 individuals from CHB, 33 individuals from JPT, and 33 individuals from CEU.

**Supplementary Fig. 23** shows that demographic history alone does appear to produce one significant *P*-value at random, and generally elevates the scores ($-\log_{10}(P\text{-value})$) of SNPs across the chromosome. Using two populations, there is still only one *P*-value that exceeds our threshold, but the number of *P*-values below 0.01 (our threshold for plotting) has increased by 28%. When we add samples from a third (less recently related) population, the results are similar to having two populations (no further increase in *P*-values below 0.01).

**Results.** We performed the positive selection scan on both SR-derived and assembly-derived ARGs across all 22 autosomes. Any results where the corresponding ARG coalescent tree was of poor quality (mapped mutation ratio $\geq 2.5$) were discarded. For each SNP with a *P*-value less than $1 \times 10^{-8}$, we examined nearby NCBI CHM13v2.0 annotations (GCF_009914755.1), up to 10 kb on either side. **Supplementary Fig. 26** summarizes the differences between assembly- and SR-derived results based on the annotations discovered.

To further investigate results that illustrate the value of using assembly-based data, we applied the following filtering steps of the positive selection “hits” described above:

1. Keep only annotated results related to protein-coding gene or functional gene sub-regions (V-region, V-segment, D-segment, J-segment, C-region, tRNA, rRNA, snRNA, snoRNA, tmRNA, miscRNA).

2. Remove any results within 35 Kb of a “large gap” (region without any SNPs in the dataset), since these gaps change the segregating sites distribution and may cause in the branch lengths of local trees nearby. A large gap is defined as a region of 10-Kb or larger without any SNPs.
3. Keep results found only in the assembly-derived ARGs.

These filtering steps yielded 78 annotations (**Supplementary Fig. 24**). We further filtered these results to retain only those in regions known to be challenging for short-read mapping. The 12 annotated results from this further subset are shown (**Supplementary Fig. 25**).

To further examine the robustness of these results, we compared results from two assembly-based datasets: the 100 CHA-population individuals and the 173 EAS-population individuals (the latter includes the 100 CHA individuals as a subset). The EAS dataset comprises individuals from the following populations: CHA, CZA, CUG, CMG, CKZ, CZH, CYI, CMH, CBY, CHU, CMA, CTJ, CBA, KOR, CHS, CDX, KHV, CHB, and JPT (**Supplementary Table 1**). We analyzed only chromosomes 5, 11, 12, 13, 15, and 22. This dataset was used solely to identify CHA results that might extend to other populations (**Supplementary Fig. 27**); we did not use it to discover new results, because the *P*-values from the positive selection test are likely less well-calibrated for data from multiple populations (the balls-in-bins formulation presupposes a uniform probability distribution for each lineage).

#### Probability of Reaching a Specific Allele Frequency

To further evaluate the signal at *TCN2*, we approximated the probability of a novel neutral mutation rising to the observed allele frequency.

In the assembly-derived CHA ARG inferred from tsinfer+tsdate, the mutation rs75680863 in gene *TCN2* is placed on an edge spanning from 761 generations ago to 1,071 generations ago. To assess how likely such an event would happen under neutrality, we computed the probability that the allele rises to the observation frequency by a given time, conditional on it not being lost. Specifically, we modeled the allele frequency dynamics over time using a forward-in-time Wright-Fisher (WF) process with variable effective population size. The pairwise coalescent rates were estimated from the inferred ARG using the “*tskit.pair_coalescence_rates()*” method, with time-windows breakpoints at generations [500,1000,1250,1500] from the present. Only putatively neutral regions were used for coalescent rate estimation. These regions were selected from pre-binned, non-overlapping 10-Mb windows, and only windows with nucleotide diversity between 0.0001 and 0.01 were used. The estimated coalescent rates were then converted into effective population sizes by taking the floor of their inverse, yielding piecewise-constant population sizes for 4 time intervals: [1500,1250), [1250,1000), [1000,500), [500,0).

Let N0 be the haploid effective population size for the time interval [1500, 1250] generations. We initialize the process with a $(N_0+1)$-by-1 vector representing the allele count, where all entries take a probability mass of 0, except the entry for count 1, which takes a probability of 1. We then iteratively computed the allele frequency distribution of the next generation by multiplying the WF transition matrix. For the first time interval, with constant population size $N_0$, the WF transition matrix is $(N_0+1)$-by-$(N_0+1)$. The transition from time interval i to i+1 involves a change in population size from $N_i$ to $N_{i+1}$. This transition is assumed to happen in one generation, with a WF transition matrix of $(N_i+1)$-by-$(N_{i+1}+1)$. Finally, we computed and plotted the probability of observing an allele frequency exceeding a given threshold by a given time conditional on it not having been lost by that time (**Supplementary Fig. 28**).

#### ARG-based Balancing Selection Scan

To scan for signals of balancing selection, we computed the estimated pairwise TMRCA of ARGs inferred from both assembly-derived and SR-derived callsets of 99 unrelated APGp1-CHA samples. Detecting balancing selection is generally known to be challenging, with low power and a high false-positive rate (Fijarczyk and Babik 2015; Bitarello et al. 2023). As discussed in the **ARG Statistics** section, the assembly-derived callset shows an overall higher pairwise TMRCA, consistent with the higher genetic diversity observed. Beyond this genome-wide increase in estimated coalescent times, certain genomic regions displayed elevated pairwise TMRCA, which may be attributable to the richer set of variants resolved by assembly.

Consistent with the previous section (see **ARG-based Positive Selection Scan** section), we used ARGs inferred with tsinfer+tsdate across all autosomes. The average pairwise TMRCA was computed for every 1-kb non-overlapping window. We used the 0.01% quantile of all average pairwise TMRCA values (excluding the HLA region) to get outliers. For each outlier exceeding this threshold, we examined the protein-coding genes located within ±10-kb using NCBI CHM13 annotations (GCF_009914755.1, https://ftp.ncbi.nlm.nih.gov/genomes/all/GCF/009/914/755/GCF_009914755.1_T2T-CHM13v2.0/GCF_009914755.1_T2T-CHM13v2.0_genomic.gff.gz). The pairwise TMRCA values and gene outliers are plotted (**Supplementary Fig. 29**). The two datasets showed little overlap in outlier regions. Most previously reported genes from Deng et al. (2025) also did not exceed the threshold. We argued that this is because the additional SNPs introduced by the pangenome graph, often located in complex regions, violate the assumptions of simple, independent SNPs underlying the ARG model.

#### Pairwise TMRCA of the HLA region

The HLA region is known for long-term balancing selection, exhibiting elevated nucleotide diversity and pairwise TMRCA. Previous studies have estimated pairwise TMRCAs in the HLA region using 1000 Genomes Project short-read data (Deng et al. 2025). Here, to highlight differences between assembly-derived and SR-derived data as well as to compare different ARG inference methods, we investigated pairwise TMRCAs in the HLA region inferred from different datasets using multiple methods.

We used two datasets for inference: the assembly-derived dataset with further decomposition by vcfwave (Garrison et al. 2022) and the SR-derived dataset. Both datasets contain 99 unrelated APGp1-CHA individuals. In this section, we applied three ARG inference methods: SINGER (Deng et al. 2025), tsinfer+tsdate (Kelleher et al. 2019; Pope et al. 2026), and Relate (Speidel et al. 2019).

**SINGER.** We restricted analysis to the 2.9−3.4 Mb region on chromosome 6 for both datasets. The VCF file was filtered to retain only non-missing and segregating biallelic SNVs. We used the ape’s multiple alignment for polarization and discarded sites with missing ancestral states. Parameters were set as follows: Ne=20,000, mutation rate $1.25 \times 10^{-8}$, polarization ratio 0.99, n = 100, thin = 50. The pyrho-generated, masked, population-averaged recombination map was applied.

**tsinfer+tsdate.** We constructed ARGs for the entire chromosome 6 following the same procedure as in the **ARG-based Positive Selection Scan** section. We removed variants with >10% missingness and retained only segregating biallelic SNVs. We used the pyrho-generated recombination map and supplied the ape's multiple alignment as the ancestral file in tsinfer. As described in the **ARG-based Positive Selection Scan** section, providing an ancestral file rather than pre-polarized data allows tsinfer to include sites with missing ancestral alleles. In tsdate, we used a mutation rate of $1.25 \times 10^{-8}$.

**Relate.** We used whole-chromosome data filtered for non-missing and segregating biallelic SNVs. Similar to the SINGER procedure, we polarized the data with the ape's multiple alignment and removed sites with missing ancestral states. We set Ne = 20,000 and mutation rate $1.25 \times 10^{-8}$, and the pyrho-generated recombination map was applied. We further ran the “ReEstimateBranchLengths” and “SampleBranchLength” scripts in Relate to re-estimate branch lengths under default settings.

From the inferred ARGs, we computed the average TMRCA for non-overlapping 1-kb windows, assuming 25 years per generation. To take the advantage of posterior samplings in SINGER, we use the mean average TMRCA of 60 ARG samples from the MCMC chain, with burn-in of 2000 and thinning of 50. The pairwise TMRCAs are shown separately for three ARG inference methods (**Supplementary Fig. 30**). We applied a threshold of 12 Mya to identify regions with pairwise TMRCA exceeding this value. For each such region, we examined the protein-coding genes located within ±10-kb. Genes were plotted with vertical dashed lines indicating their median position and annotated with black text. We also selected several important genes that did not exceed the threshold and annotated them in grey.

To assess uncertainty in ARG inference and compare TMRCA estimates from a single inferred ARG with those obtained across MCMC samples, we calculated pairwise TMRCA using the SINGER-inferred ARG at MCMC iteration 2,500. In this single-ARG analysis, *HLA-DPA1*, *HLA-DPB1*, *MUC22* and *BRD2* exhibited elevated TMRCA exceeding our predefined threshold. To evaluate the robustness of these signals, we further examined the empirical distributions of TMRCA estimates across SINGER MCMC samples, alongside local LD patterns and recombination landscapes (**Supplementary Fig. 31**).

To compare the HLA gene region with the rest of the interval, we selected HLA genes from the three HLA classes. The HLA gene region was defined by extending 100 kb on either side of these genes. The neutral region was defined as the remaining regions of the 2.9−3.4 Mb interval. Heatmaps for the two regions are shown separately (**Supplementary Fig. 32**).

#### SV selection scan and statistical calibration

**Analysis cohorts.** Assembly-based discovery used 99 unrelated APGp1-CHA individuals, with 40 non-EAS/non-AFR individuals (OTH) and 49 AFR individuals as comparison groups. PBS population order was CHA, OTH and AFR; XP-EHH and XP-nSL compared CHA with AFR, whereas iHH12 were calculated within CHA. Here, OTH represents the operational PBS comparison group, rather than a single biological population. Independent PanGenie-based replication analyses used 103 CHB, 99 CEU and 108 YRI individuals (see Independent replication using PanGenie-genotyped 1kGP callsets), with the corresponding order CHB, CEU and YRI.

**Selection scores and regional evidence for focal SVs.** PBS was calculated with PBScan (Hämälä and Savolainen 2019), and haplotype statistics with selscan (v2.0.0) (Szpiech 2024). All *selscan* scores were normalized across autosomes with norm (v1.3.0) (Szpiech 2024). We tested upper-tail PBS, signed normalized XP-EHH, XP-nSL, and iHH12. Positive cross-population scores support the focal East Asian population. Regional PBS was the maximum score among overlapping 100-SNP windows with a 50-SNP step. For haplotype statistics, regional evidence was the fraction of remaining normalized variant markers in the same non-overlapping 100-kb interval with scores $\geq 2$ after removing the focal SV, using normalized $Z$ score for the other statistics. These intervals included SNPs and SVs present in the scan and required at least ten variant markers after focal removal.

**Demographic model.** For demographic-informed calibration of the assembly-derived scan, we constructed a folded three-population site-frequency spectrum from callable autosomal biallelic SNPs without minor allele frequency (MAF) filtering, projecting each population to 80 haploid chromosomes. Using moments (Jouganous et al. 2017), callable sequence length and a mutation rate of $1.25 \times 10^{-8}$ per base per generation, we fitted an AFR,(CHA,OTH) Demes model with population-specific effective sizes, successive population splits and symmetric migration among descendant population pairs. Parameters were optimized within predefined bounds using L-BFGS-B, with no perturbation and up to 5,000 iterations. The highest-likelihood model was used for subsequent simulations. PanGenie-based simulations used the *stdpopsim* Homo sapiens OutOfAfrica_3G09 model (Adrion et al. 2020).

**Neutral simulations for PBS.** To generate neutral reference distributions for population branch statistics (PBS), we simulated 2-Mb genomic blocks using msprime (Baumdicker et al. 2022), with sample sizes matching the observed populations. Simulations followed the discrete-time Wright–Fisher (DTWF) model for the most recent 50 generations and the standard coalescent thereafter. We simulated biallelic neutral mutations across five bins of CHM13v2.0 recombination rates, using the median rate of each bin and generating approximately five million usable variant markers per analysis dataset. For each simulated variant, we calculated PBScan-compatible PBS scores using pairwise Hudson’s $F_{\mathrm{st}}$ estimates and the standard log-transformed branch-length formula (Hämälä and Savolainen 2019). We verified the implementation by comparing recalculated scores for observed variants against PBScan outputs. To construct regional neutral scores, each simulated variant was treated in turn as a surrogate SV (pseudo-SV) and excluded from the surrounding marker set. We then calculated PBS in sliding windows of 100 markers with a step size of 50 markers, aggregating Hudson’s $F_{\mathrm{st}}$ numerator and denominator components within each window. The regional null score for each pseudo-SV was defined as the maximum PBS score among windows overlapping its position.

**Neutral simulations for haplotype-based statistics.** To generate neutral reference distributions for haplotype-based statistics, we simulated ten replicates of each autosome using the corresponding demographic model and CHM13v2.0 recombination map. Simulations followed the Wright–Fisher model for the most recent 20 generations and the standard coalescent for earlier generations. Within each replicate, cross-population (XP) and within-population statistics were calculated from the same simulated genealogies. To ensure comparability with the observed data, we assigned simulated biallelic neutral mutations to the positions of observed markers within each 100-kb interval, preserving their order, variant classes and local marker density. Neutral mutations assigned to SV positions were used as proxies for observed SVs and matched as closely as possible by focal allele frequency and, for XP statistics, reference-population allele frequency. When the same SV was evaluated using multiple statistics, we retained the same simulated neutral proxy wherever possible and supplemented the pool of neutral mutations when necessary. Finally, we applied the same *selscan* pipeline to the simulated data as to the observed data, including normalization across autosomes within each replicate. Using the normalized statistics, we recalculated both site-level scores and regional scores excluding the focal variant (leave-focal-out), thereby generating neutral reference distributions under the same analytical framework as the observed data.

**Empirical probabilities.** We calculated empirical upper-tail $P$ values separately for site-level and regional statistics using a plus-one correction:

$$P = (1 + \text{number of control scores} \geq \text{observed score})/(1 + \text{total number of controls}).$$

For PBS, neutral controls were matched to each SV by global MAF (bins of 0.05–0.10, 0.10–0.20, 0.20–0.30 and 0.30–0.50) and local recombination rate (five bins). Matched bins containing fewer than 200,000 controls fell back to the same MAF bin across recombination bins and then to the global pool. For haplotype-based statistics, site-level controls were matched by focal MAF or reference-population MAF for XP statistics. When fewer than 300 matched controls were available, matching was relaxed to focal MAF alone and then to the global control pool. MAF bin boundaries were 0, 0.01, 0.05, 0.10, 0.20, 0.30, 0.40 and 0.50. Regional controls were matched using three quantile-based bins of the number of remaining markers, with the global control pool used when necessary. For each SV, we recorded the matching criteria ultimately applied and the number of controls used.

**Candidate filtering.** Within each calibration framework, statistical support required both site-level and regional empirical $P$ values $< 0.05$ for the same statistic. SVs were retained as candidates if at least one of the four statistics met both criteria, and the number of supporting statistics was recorded for each SV (**Supplementary Table 14–15**). Finally, 378 retained support under demographic calibration and constituted the final discovery set, including 120 supported by at least two statistics.

**Independent replication using PanGenie-genotyped 1kGP callsets.** To independently assess the discovery signals, we performed PanGenie-based SV genotyping in 103 CHB, 99 CEU and 108 YRI individuals using the APGp1+ reference panel and the same genotyping parameters (see Methods, Pangenome genotyping). Selection scans, neutral simulations, matched controls and empirical $P$ value calculations were performed independently for the PanGenie dataset. Replication required concordant selection signals in CHB that met the same site-level and regional significance criteria used for discovery (**Supplementary Fig. 34**). Of the 378 discovery candidates, 248 met the complete-genotype requirements and 132 were successfully replicated.

#### 1KCP eQTLs analysis

We used the publicly released chromosome-level nominal *cis*-eQTL summary statistics (https://yanglab.westlake.edu.cn/resources/1kcp/eqtl/1kcp.eqtl.chr*.summary.gz) and the table of significant associations obtained on request from the authors (see also https://yanglab.westlake.edu.cn/1kcp/eqtls). Records were matched by 1KCP variant ID. The original 1KCP analysis used peripheral blood expression from 1,101 unrelated individuals and tensorQTL (v1.0.9; ±1 Mb from the TSS), adjusting for age, sex, 60 PEER factors, 20 genotype PCs and assembly method; eGenes were identified at 5% FDR using 10,000 adaptive permutations (Wang et al. 2026).

An SV was nominally associated with expression if any SV–gene pair had nominal $P < 0.05$, without an effect-size cutoff. Significant *cis*-eVariants required at least one pair with both eGene $q < 0.05$ and nominal $P < P_{\text{nominal\_threshold}}$ (the gene-specific 1KCP cutoff). Each SV was counted once irrespective of the number of associated genes. For enrichment, the background SV set comprises 1KCP SVs with at least one nominal association (nominal $P < 0.05$), excluding our SV candidates. We generated 10,000 random SV sets by sampling without replacement from the background pool, with each set containing the same number of SVs as the nominally associated candidate SV set. The one-sided empirical $P$ value was calculated as $((b + 1)/10,001)$, where (b) was the number of random sets containing at least as many significant eVariants as observed in the candidate set.

#### UK Biobank SV association

##### Genotyping 378 candidate SVs in 490,086 UK Biobank individuals

We first used CrossMap (v0.7.3) (Zhao et al. 2014) to lift over 378 candidate SVs from T2T-CHM13v2.0 to GRCh38, which is the reference used for the UK Biobank (UKB) DRAGEN SV callsets (Carss et al. 2025). To retrieve corresponding SVs from individual UKB callsets, we applied *truvari bench* followed by *truvari collapse* using Truvari (v5.3.0) (English et al. 2022), thereby accommodating differences in SV calling strategy, breakpoint resolution, and allele decomposition. For this comparison, the genotype of each SV record in both the candidate SV set and the individual SV VCFs was fixed to ‘1/1’, allowing matching to be performed at the variant level rather than being constrained by genotype representation. Candidate-associated SVs were identified for each individual using:

```
truvari bench  -b sv.hg38.vcf.gz  -c $sample.fix_gt.vcf.gz  -o $sample \
    -r 2000  --passonly  --pick ac  -C 5000  -f hg38.fa
truvari refine \
    --use-original-vcfs \
    -a mafft \
    -t $threads \
```

True-positive (TP) records from the Truvari output were extracted and further collapsed to remove potentially redundant or overlapping calls using:

```
truvari collapse  -k common  -r 2000  -p 0.7  -P 0.7  -D  --passonly   -f hg38.fa \
    -i $sample.tp.vcf.gz \
    -o $sample.tp.collapsed.vcf.gz \
    -c $sample.tp.removed.vcf.gz
```

After renaming samples to their corresponding UKB EIDs, all individual VCFs were merged and collapsed, yielding a final set of 970 SV calls.

##### Association Analysis

We assessed the phenotypic effects of candidate SVs in UKB by testing their associations with plasma proteomic biomarkers, metabolomic traits, and disease phenotypes. All association analyses used an additive SV genotype dosage encoded as 0, 1, or 2.

Individuals were retained using a stringent genetic quality-control procedure before association testing. We first required concordance between self-reported sex and genetically inferred sex. We then restricted analyses to participants of European/Caucasian ancestry according to the UKB ancestry annotations used in this study. Individuals with putative sex chromosome aneuploidy were excluded. To minimize confounding from relatedness and poor genotype quality, we retained individuals included in the UK Biobank principal-component calculation set, removed participants with ten or more third-degree relatives, and excluded heterozygosity or missingness outliers. Participants were further required to have complete covariate information for age at recruitment, sex, and the first ten genetic principal components. This finally resulted in 328,896 samples. For each association test, individuals with missing SV genotype, outcome value, or covariates were removed.

For plasma proteomic and metabolomic association analyses, quantitative biomarker measurements were merged with the SV genotype matrix and covariates by participant ID. Each biomarker was transformed using rank-based inverse normal transformation before association testing. For each SV-biomarker pair, we fitted an ordinary least-squares regression model under an additive genetic model:

$$\text{RINT(biomarker)} \sim \text{SV genotype} + \text{age} + \text{sex} + \text{PC1} + ... + \text{PC10}$$

where the biomarker represents either a plasma protein or a metabolomic trait. Tests with fewer than 100 complete samples or without genotype variation were excluded. The regression coefficient, standard error, and P value for the SV genotype term were recorded. Bonferroni correction was applied separately to the proteomic and metabolomic association results.

For phenome-wide association analysis, ICD-10 diagnosis records were restricted to the same QC-passed individuals. ICD-10 codes were converted to PheCodes using the R PheWAS package (https://github.com/PheWAS/PheWAS), with PheCode exclusion rules applied and sex-specific exclusions handled using participant sex. PheCode phenotypes were generated with a minimum code count of 2. For each SV, we tested associations with all available PheCodes using logistic regression under an additive genotype model:

$$\text{PheCode status} \sim \text{SV genotype} + \text{age} + \text{sex} + \text{PC1} + ... + \text{PC10}$$

Models with insufficient cases or controls, non-varying phenotypes, or non-varying SV genotypes were excluded. Odds ratios, regression coefficients, standard errors, and $P$-values were recorded for the SV genotype term. Bonferroni correction was applied to the PheWAS results to account for multiple phenotype testing.

#### Block-wide multiallelic Lewontin’s $D'$ estimation of the SCRs

To further provide flanking LD measurement for structurally complex regions (SCRs), we assessed LD around SCRs using the multiallelic extension of Lewontin’s $D'$ between SNP blocks (Bansal et al. 2007).

Some SCR annotations included terminal intervals annotated as “CC2” adjacent to the structurally complex core. We trimmed these intervals from the annotated SCR boundaries to define the core region. All subsequent flanking-window coordinates and target-region length measurements were referenced to these core boundaries.

For the block-based analysis, we divided the 50-kb interval immediately flanking each side of the core into 20 consecutive, non-overlapping 2.5-kb blocks. We retained biallelic SNPs with a MAF of at least 5% and a genotype missingness rate of no more than 5%. Blocks were excluded if they contained fewer than three retained SNPs or if more than 10% of biallelic SNPs with MAF > 5% were removed by the missingness filter. Identical QC and SNP-selection procedures were applied to target and background regions.

For each cross-core block pair, we defined a fixed set of haplotype chromosomes with non-missing allele calls at every QC-passing candidate SNP in both blocks, including SNPs subsequently omitted during SNP selection. A pair was retained only if this set contained at least 20% of the original cohort’s haplotype chromosomes and at least two distinct block haplotypes on each side. Blocks containing three to seven eligible SNPs were represented by all of those SNPs. For blocks containing more than seven, we selected a seven-SNP subset using a haplotype-entropy criterion evaluated on the fixed haplotype set. We used exhaustive maximization when the number of possible subsets did not exceed 100,000 and a deterministic greedy approximation otherwise. SNP selection and $D'$ estimation were therefore performed on the same haplotype set for each block pair. Each block was treated as a multiallelic marker whose alleles corresponded to its observed haplotypes.

Following Bansal et al. (2007), at the region level, we defined the linkage statistic as the maximum $D'$ across all eligible cross-core block pairs. We evaluated this statistic against maximum $D'$ values calculated for background regions sampled from predefined simple genomic regions. Candidate background regions were required to have central-region lengths differing from the focal core length by no more than 10 kb. Their complete central intervals and both 50-kb flanks were required to lie within the predefined simple genomic regions.

To match the availability of informative flanking blocks while allowing for left–right symmetry, we calculated

$$d_{block} = min\left\{max(|L_b - L_t|, |R_b - R_t|), max(|L_b - R_t|, |R_b - L_t|)\right\},$$

where $L_t$ and $R_t$ denote the numbers of eligible blocks on the left and right sides of the target core, and $L_b$ and $R_b$ denote the corresponding background counts. An eligible block was defined as a block participating in at least one eligible cross-core block pair.

Background regions with $d_{block} \leq 1$ were considered strict matches. Candidate regions were sampled until 1,000 strict matches were obtained or 20,000 candidates had been evaluated. If fewer than 1,000 strict matches were obtained, the remaining controls were selected from the evaluated candidates in ascending order of $d_{block}$. For each selected background region, we calculated the maximum $D'$ across its own eligible cross-flank block pairs. The empirical P value for the target maximum was

$$P_{region} = \frac{1 + \sum_b 1\left(D'_{b,max} \geq D'_{t,max}\right)}{B_{region} + 1},$$

where $D'_{t,max}$ is the target maximum, $D'_{b,max}$ is the maximum for background region $b$, and $B_{region}=1,000$. Maximization $D'$ for all regions are selected from the strongest block-pair among the eligible block pairs.

At the individual block-pair level, we compared each target $D'$ value with a pool of 1,000 eligible background block pairs sampled from the simple genomic regions. Background pairs satisfied the same QC and SNP-selection criteria and had physical distances between block centers within ±10% of the target pair’s distance. Both background blocks were required to lie within the simple genomic regions. The empirical $P$ value was

$$P_{pair}=\frac{1+\sum_{b} 1(D'_b \geq D'_t)}{B_{pair}+1},$$

where $D'_t$ is the target block-pair value, $D'_b$ is a background value, and $B_{pair}=1,000$.

To summarize the distribution of elevated LD across the flanks, we calculated the proportion of eligible block pairs with nominal empirical $P_{pair}<0.01$. We also identified the maximum significant-pair fraction by independently extending the included blocks outward from the core boundary on each side. Specifically, let $E_{ij}$ denote the eligible pairs formed by the first $i$ left-flanking blocks and the first $j$ right-flanking blocks. We calculated

$$F_{ij}=\frac{\sum_{(a,b)\in E_{ij}} 1(P_b<0.01)}{|E_{ij}|}, \qquad F_{max}=max_{1\leq i,j\leq 20}F_{ij}$$

Thus, all examined ranges were anchored at the core boundaries and included consecutive blocks; QC-failed pairs were excluded from the denominator. We recorded both the full-flank proportion and the maximum fraction together with the corresponding numbers of eligible pairs (**Supplementary Table 21)**. The maximum fraction was treated as a descriptive statistic and was not assigned a region-level $P$ value.

For SCRs with region-level empirical $P < 0.05$ in the primary analysis, we performed a targeted sensitivity analysis to assess whether the elevated LD remained significant relative to a local genomic background. For each SCR, we restricted background sampling to regions within 5 Mb of either core boundary, excluding the target core. All other filtering and matching criteria were unchanged. Using these local backgrounds, we repeated the empirical test of maximum $D'$ and recalculated the empirical P values for individual cross-core window pairs. We then summarized the proportion of eligible window pairs with nominal empirical $P < 0.01$. The scripts for all related analysis of $D'$ statistics is deposited in https://github.com/Asian-Pan-Genome/APGp1-Haplotype-Popgen/tree/main/05_complex_regions/02_structural_haplotype/flank_ld.

#### Structure haplotype construction

Reference-based assembly variant callers such as PAV identify variation by comparing assembled haplotypes with a selected reference genome. At SCRs, independently reported reference-relative variants may not readily convey the relationships among alternative arrangements of homologous sequence. We therefore represented each SCR haplotype as the signed order of homologous sequence bundles.

We observed three features of the initial PGR-TK output that could affect structural-haplotype assignment: imprecise bundle boundaries near tandem repeats, redundant representation of sequence by overlapping bundles, and inconsistent detection of short bundles in otherwise similar haplotypes. Before assigning preliminary haplotype groups, we filtered bundle classes using Tandem Repeats Finder (TRF, v4.10.0) annotations (Benson 1999). An occurrence was classified as predominantly repetitive if a single merged TRF interval covered $\geq 90\%$ of its length. All occurrences of a bundle class were removed when $\geq 50\%$ of its occurrences met this criterion. The sequences were grouped by their complete signed bundle order, including orientation and copy number, and groups were ranked by the number of distinct samples they contained.

We constructed a unified bundle library iteratively, beginning with the most frequent preliminary haplotype group. Occurrence sequences belonging to each source bundle were aligned with MAFFT (v7.490) (Nakamura et al. 2018), and one or more consensus alleles were generated from the resulting alignments. TRF annotations on the contributing sequences were projected into multiple-alignment coordinates and combined into population-level repeat intervals. An internal repeat interval longer than 1 kb was removed, and the bundle was partitioned at its boundaries, when it showed variation in repeat presence, repeat length, or nucleotide sequence across the population. Retained non-repeat fragments were required to satisfy minimum length and population-support criteria.

The rank-1 library was first mapped to rank-1 sequences to identify supported truncation boundaries; no new bundles were introduced during this mapping pass. The resulting library was then self-aligned with minimap2 (v2.26-r1175) (Li 2021). An overlap was considered substantial when its aligned span exceeded 20% of either consensus or 10 kb. Overlapping sequences with identity greater than 90% were represented by one shared-region consensus; lower-identity sequences were retained as alternative alleles assigned to the same numeric bundle class. Sufficiently long non-overlapping flanks were assigned separate bundle identifiers. Self-alignment and reconciliation were repeated until no further actionable overlap remained.

For each subsequent haplotype group, in descending order of sample count, the existing library was mapped to that group’s sequences and assessed for supported bundle truncations. After any required splitting, the updated library was remapped to the same sequences. Regions covered by this remapping were subtracted from the original PGR-TK bundle occurrences, and only uncovered sequence fragments were considered as candidate additions. These candidates underwent the same TRF-aware refinement, multiple-sequence alignment, and consensus-generation procedures before being added to or reconciled with the library. Whenever additions were made, the completely updated library was again self-aligned and reconciled.

After all groups had been processed, the unified library was mapped to all population sequences. For each numeric bundle class, its consensus alleles and retained genomic occurrences were again aligned with MAFFT (v7.490) (Nakamura et al. 2018) to detect internal deletions and insertions. Events longer than 1 kb were retained when supported by at least $\max(5, 0.01\mathrm{N})$ population units, where $N$ is the number of mapped units for that class. A supported deletion introduced cuts at both boundaries of the deleted interval; sequence between those boundaries was retained as a separate child bundle when present in a consensus. A supported insertion relative to the consensus introduced a cut at its insertion position. Following mapping-based or common-indel splitting, the library was self-aligned and reconciled before population-wide remapping.

We next examined pairs of different bundle classes whose coverage-qualified mappings overlapped on the same population sequence by > 20% of either mapped interval or by more than 10 kb. Candidate pairs were globally aligned with EMBOSS (v6.6.0, http://emboss.open-bio.org/) needle (Rice et al. 2000), and actionable sequence overlaps were reconciled using the identity-based rules described above. After each reconciliation, the library was remapped and overlap candidates were recalculated. Finally, a repeat filter removed bundle classes for which a single merged TRF interval covered at least 95% of a mapped occurrence in ≥ 50% of the sequences carrying that class. For final locus resolution, only alignment chains covering ≥ 70% of the corresponding consensus were admitted, and redundant mappings to the same locus were resolved by local maximum selection.

Bundle classes no longer than 500 bp were evaluated for removal in ascending order of length. For each proposed deletion, sequence coverage was calculated as the length of the union of the remaining bundle-mapping intervals and, when provided, TRF-annotated intervals, divided by the full length of each FASTA sequence. Overlapping intervals were counted only once. A deletion was permitted only if no more than 0.01 of all population sequences had coverage below 0.8 after removal. In addition, the deletion had to merge structural haplotypes through permissible presence/absence or indel-like differences without erasing a protected distinction: an orientation difference at the same structural position, a difference in the relative order of shared bundles, or a copy-number difference involving a bundle observed in a consecutive tandem run. These conditions were reassessed against the original signed bundle orders after each successive deletion.

To decompose each SCR into bundle-defined structural-variation regions, we first assessed conservation of its terminal signed bundle signatures. Regions with > 1% of paths differing from the dominant terminal signatures were not decomposed further. Among the remaining paths, candidate anchors were bundles present exactly once in every path and with a consistent orientation. We selected the largest subset whose relative order was identical across all paths. Adjacent anchors and their intervening bundles were merged into composite anchors whenever the complete intervening signed order was invariant. Each interval between successive composite anchors defines a variable region, with its reference coordinates extending from the end of the left boundary bundle to the start of the right boundary bundle. Paths with identical signed bundle orders within an interval were assigned the same regional structural allele. Full-SCR structural haplotypes were defined by their complete signed bundle orders. Regions lacking sufficient anchors or detectable regional variation retained their original PGR-TK representation.

#### Detection of interlocus gene conversion between *HBZ* and *HBZP1*

To identify interlocus gene conversion (IGC) between *HBZ* and *HBZP1*, we adapted the approach of Vollger et al. (2023). Three haplotype-specific references were selected: C002-CHA-E02#Mat#chr16 for HAP1, HAP2, HAP4, HAP6 and HAP7; C013-CHA-E13#Pat#chr16 for HAP3; and C086-CHA-C06#Mat#chr16 for HAP5. Assemblies were aligned to their corresponding references using minimap2 (v2.26-r1175) (Li 2021), followed by redundant-alignment trimming with rustybam (v0.2.2) (Vollger 2026) and alignment splitting at indels ≥ 10 kb. Only blocks spanning ≥ 10% of the reference SCR were retained.

Retained query sequences were scanned in 500-bp windows with 200-bp steps. Windows with ≥ 90% syntenic alignment coverage were independently realigned to the corresponding reference genome. Candidate IGC windows were required to have a best-matching non-syntenic interval that did not overlap the original syntenic acceptor interval. Donor alignments were further required to cover $\geq$ 90% of the window, contain $\geq$ 90% as many non-gap aligned bases as the acceptor alignment and have at least as many matching bases. Candidate windows within the same syntenic block were merged if they overlapped in both query and donor coordinates, with donor alignments mapping to the same chromosome and strand.

Merged tracts were realigned to the reference genome and retained only when donor and acceptor intervals did not overlap and the donor alignment met three criteria: (i) higher sequence identity than the acceptor; (ii) substitution identity $\geq$ 99.5%, calculated as matches/(matches + mismatches); and (iii) at least two fewer mismatches per 10 kb of query sequence or less than half the mismatch count of the acceptor alignment.

Statistical support was assessed using the one-sided binomial test of Vollger et al. (2023), with $P = \Pr(X \leq k)$, where $X \sim \text{Binomial}(n, 0.5)$, $n$ is the number of informative sites distinguishing donor and acceptor sequences, and $k$ is the number matching the acceptor. High-confidence IGC tracts were defined as those passing all alignment filters with an unadjusted $P < 0.05$.

#### ARG-based inference of long-spanning clades using DoLoReS

To understand whether ARGs built from simple variants also capture signatures from SCRs, we applied DoLoReS (Ignatieva et al. 2025), an ARG-based inversion detection method, to the assembly-based Relate ARG of 97 CHA individuals. We filtered out non-biallelic SNPs and sites with missingness and polarized SNPs against an ancestral sequence in CHM13 coordinates. We used Relate (Speidel et al. 2019) to infer genealogies for each chromosome with a mutation rate of $1.25 \times 10^{-8}$ and -N 40000, and CHB recombination map inferred with pyrho (Lalli et al. 2025), in which rates within masked gaps were set to zero. Following that, DoLoReS was run on each chromosomal ARG with parameters “*-c 1.0 -m 0.0 -M 1 -u 1*”.

Applying the same filtering criteria in Ignatieva et al. (2025) ($\geq$ 10 supporting mutations, span $\geq$ 50 kb, and $10 < x < \text{N}-10$ carrier haplotypes), we got 19,154 clades out of the original 553,707 clades. Among them, six reach genome-wide significance (both test 1 and test 2 have $P < 10^{-12}$). These six signals were found on chromosomes 1, 6 and 11, all overlapping SCRs (**Supplementary Fig. 59a**). The strongest signal occurred in the HLA class II region on chromosome 6, with four overlapping clades of 62–118 haplotypes, and deeper coalescences than neighboring regions (**Supplementary Fig. 59b–d**). This region is rich in short indels and haplotypes differ in the number of DRB genes they carry. Although a handful of SVs are detected, the vast majority of known SVs cannot be detected by this approach.

We also investigated whether inversions may generally increase clade spans using 94 autosomal common inversions called in the CHA population ($\geq$ 1 kb, allele frequency $0.1 < f < 0.9$). We defined a clade as overlapping an inversion when the span between its first and last supporting mutation overlaps the inversion, and detected 66 clades overlapping with 24 inversions. Compared with same-length segments placed randomly on the same chromosome 1,000 times or randomly within 5 Mb of each inversion, the median clade span at actual inversions was shorter than in random regions (16 kb at inversions versus 26 kb genome-wide random and 21 kb nearby random). This is consistent with Ignatieva et al. (2025), who likewise found no significant clades within many known large inversions except two strong ones at 17q21.31 and 10q22.3 with GRCh37-based 1kGP data, and suggested that inversion signals are generally difficult to recover from ARGs reconstructed from SNP data. This might be expected because many of these inversions contain very few SNPs, for example, 16 of them contain less than one SNP per 100 kb. These findings highlight challenges of studying SVs using current SNP-based ARG inference methods and point to the need for frameworks that can reconstruct genealogical histories in SCRs.

### Supplementary Figures

#### Section 1 (Supplementary Fig. 1–10)

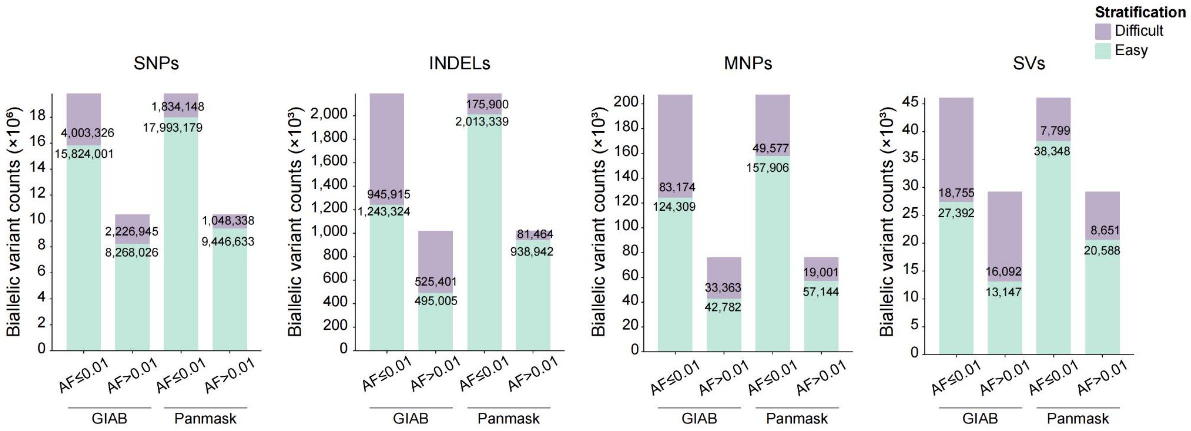



**Supplementary Fig. 1 | Biallelic variant calls from 536 haplotype-resolved human assemblies generated using the MC-graph decomposition pipeline.** Variant counts are stratified by MAF and by short-read accessibility (Dwarshuis et al. 2024; Li 2025).

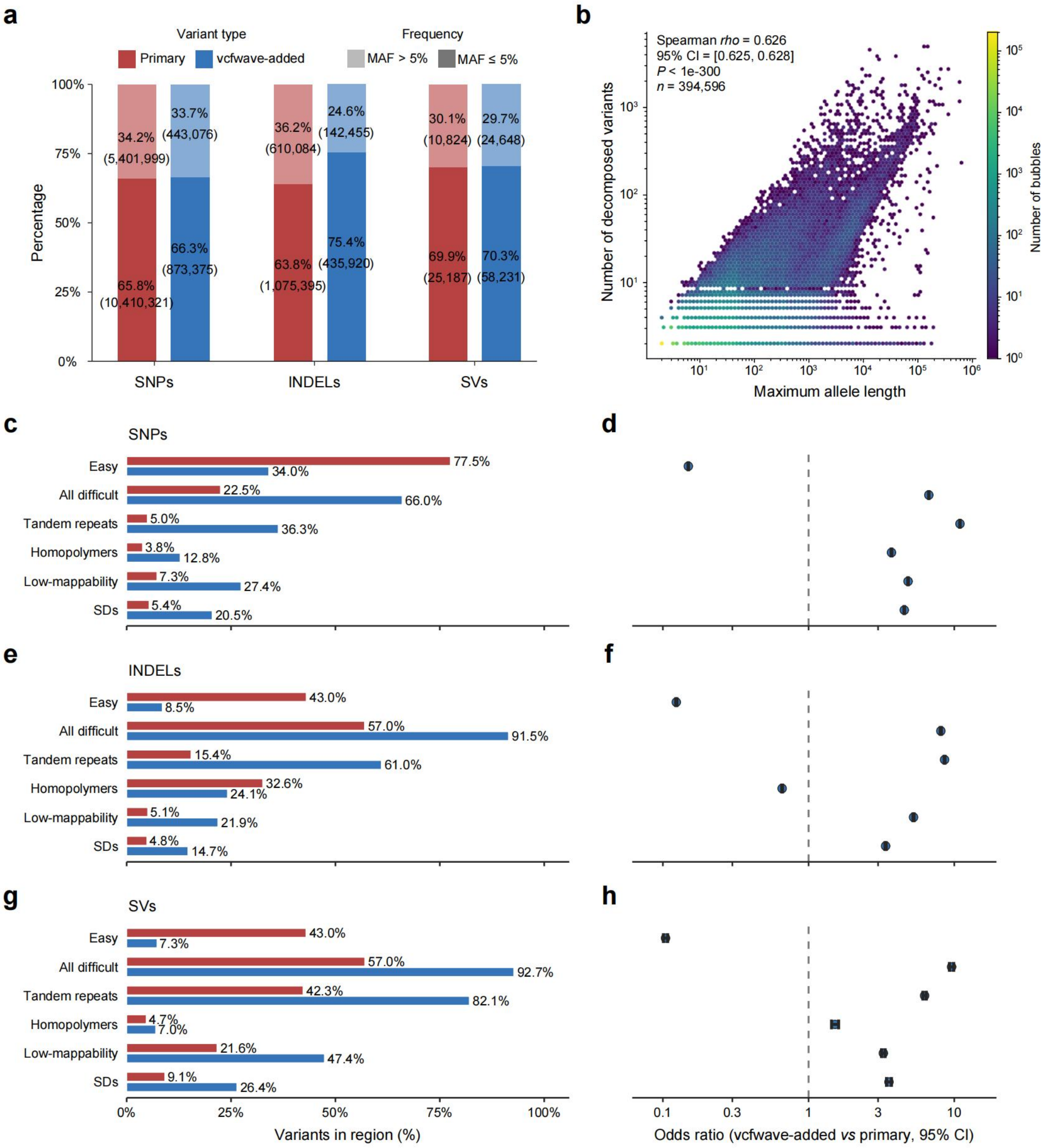


**Supplementary Fig. 2 | Genomic stratification of vcfwave-added variants in APGp1 cohort.** **a,** Minor-allele-frequency distribution of autosomal biallelic primary and vcfwave-added variants, shown separately for SNPs, indels and SVs. Variants were stratified as common (MAF > 5%) or low-frequency (MAF ≤ 5%); percentages and variant counts are shown within each category. **b,** Relationship between the maximum allele length of each primary variant bubble and the number of biallelic variants generated by vcfwave decomposition. Hexagon colour indicates the number of primary bubbles within each bin. **c,e,g,** Percentage of primary and vcfwave-added variants overlapping GIAB genomic stratifications for the T2T-CHM13v2.0 reference, shown separately for **c,** SNPs, **e,** indels and **g,** SVs. **d,f,h,** Enrichment of vcfwave-added relative to primary variants within the corresponding genomic stratifications for **d,** SNPs, **f,** indels and **h,** SVs. Points indicate odds ratios and horizontal error bars indicate 95% confidence intervals; the dashed vertical line denotes an odds ratio of 1. Stratification categories are not mutually exclusive, and enrichment was therefore tested independently for each genomic context.

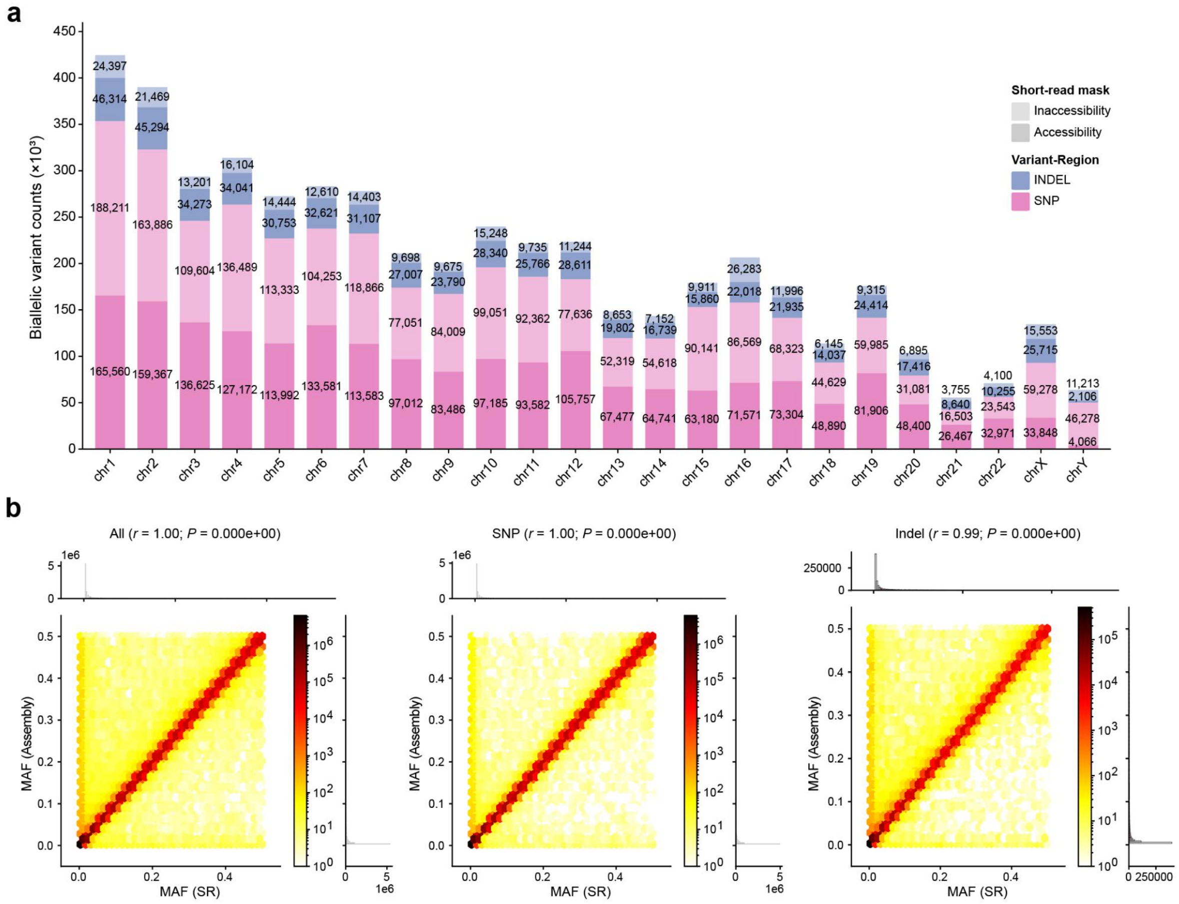


**Supplementary Fig. 3 | Comparison of biallelic variant calling between SR- and assembly-based strategies in 160 APGp1 samples. a,** Number of pangenome-private biallelic small variants in Panmask-defined accessible and inaccessible regions for SR-based calls. **b,** Minor allele frequency comparison for shared variants detected by both SR- and assembly-based strategies.

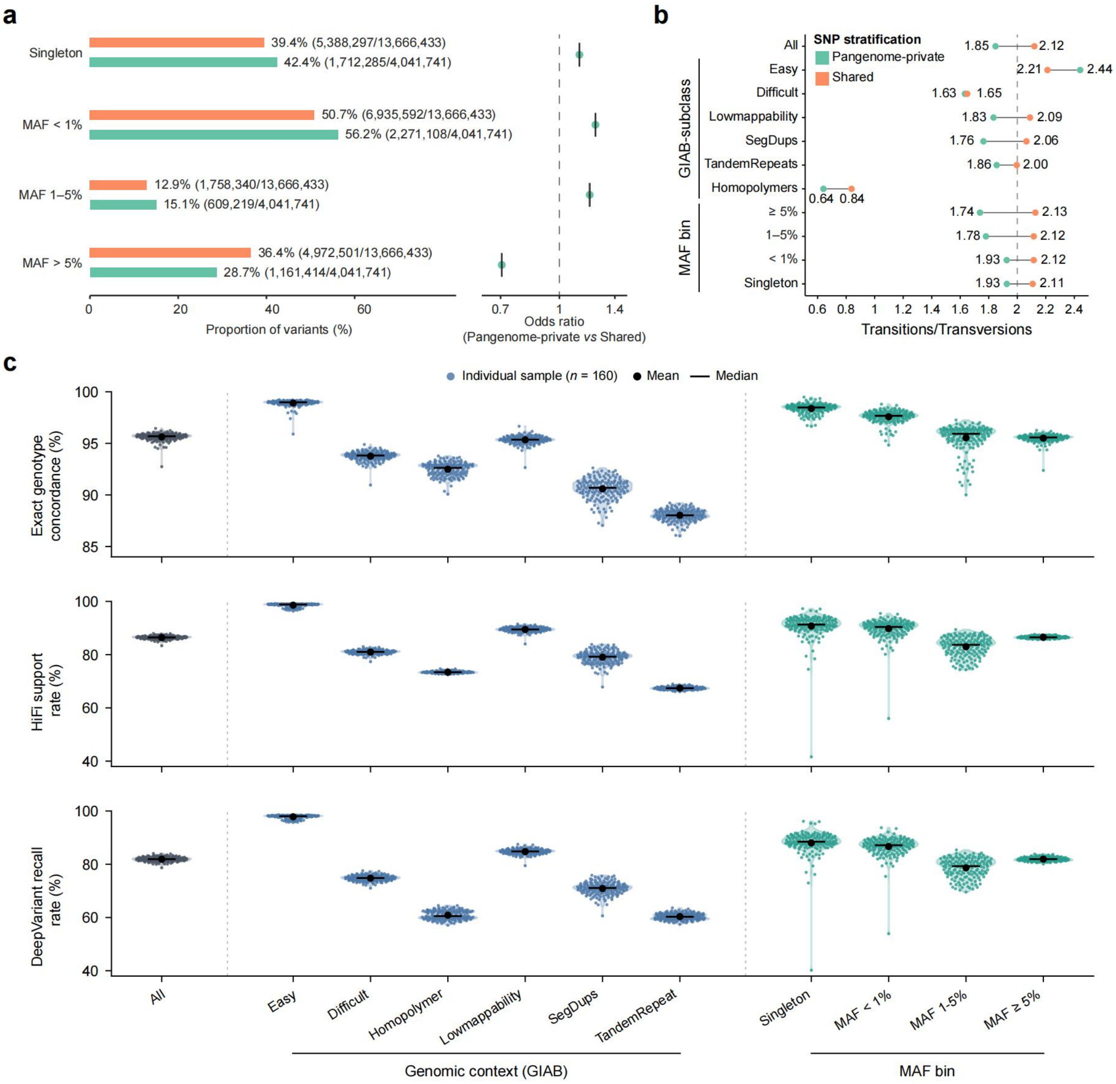


**Supplementary Fig. 4 | Frequency spectrum, sequence context and long-read validation of pangenome-private SNPs. a,** Left, proportions of pangenome-private and shared SNPs classified as singletons or assigned to the indicated MAF bins. Right, odds ratios comparing the representation of each category among pangenome-private versus shared SNPs; error bars denote 95% confidence intervals and the dashed line indicates an odds ratio of 1. An odds ratio greater than 1 indicates enrichment among pangenome-private SNPs. Singletons are a subset of the MAF <1% category. **b,** Transition-to-transversion ratios (Ts/Tv) of pangenome-private and shared biallelic SNPs, shown for all variants, GIAB-defined genomic subclasses and MAF bins. The vertical dashed line denotes Ts/Tv = 2.0. GIAB subclasses are not mutually exclusive. **c,** Per-sample validation of pangenome-private alternate genotypes in 160 APGp1 individuals, stratified by GIAB genomic context and MAF. From top to bottom, panels show exact genotype concordance, combined PacBio HiFi read support rate and DeepVariant recall rate. DeepVariant recall is the proportion of evaluable alternate genotypes recovered by independent DeepVariant calling from PacBio HiFi read alignments (30× depth). HiFi support is the proportion either recalled by DeepVariant or satisfying the read-support criteria: a DeepVariant-unresolved pangenome ALT genotype, at least three high-quality HiFi reads support the same ALT allele, with usable depth $\geq 8$ and ALT allele fraction $\geq 20\%$. Exact genotype concordance is calculated among genotypes for which an independent DeepVariant genotype was evaluable. Each coloured point represents one individual; violin widths indicate the sample distribution, black circles indicate means and horizontal black lines indicate medians. SegDups: Segmental duplications.

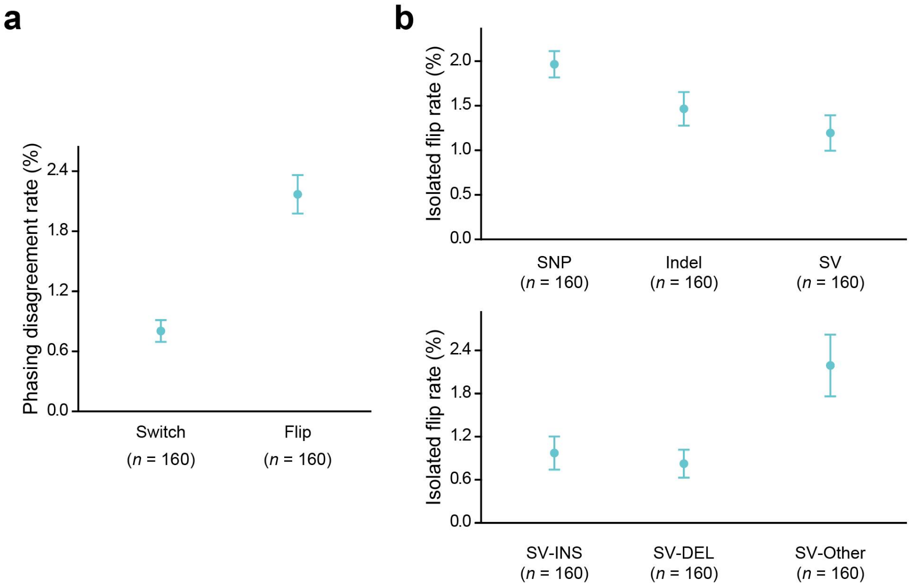


**Supplementary Fig. 5 | Phase disagreement between statistically inferred and original assembly-derived haplotypes.** Statistical phasing of assembly-derived genotypes was compared with the original assembly phases at evaluated non-scaffold sites in 160 APGp1 individuals. **a**, Overall switch and flip disagreement calculated from pooled SNP–indel–SV markers. **b**, Isolated-flip rates classified as SNPs, small indels or SVs (top), and as SV insertions, deletions or other SVs (bottom). An isolated flip was defined as a maximal run of exactly two consecutive switches around a single marker. Class-specific rates were calculated as the number of isolated-flip markers divided by all evaluated markers of that class. SV-Other includes SVs not classified as insertions or deletions following PanGenie-defined classification. Points and error bars show mean ± s.d. across individuals; $n$ denotes the number of individuals.

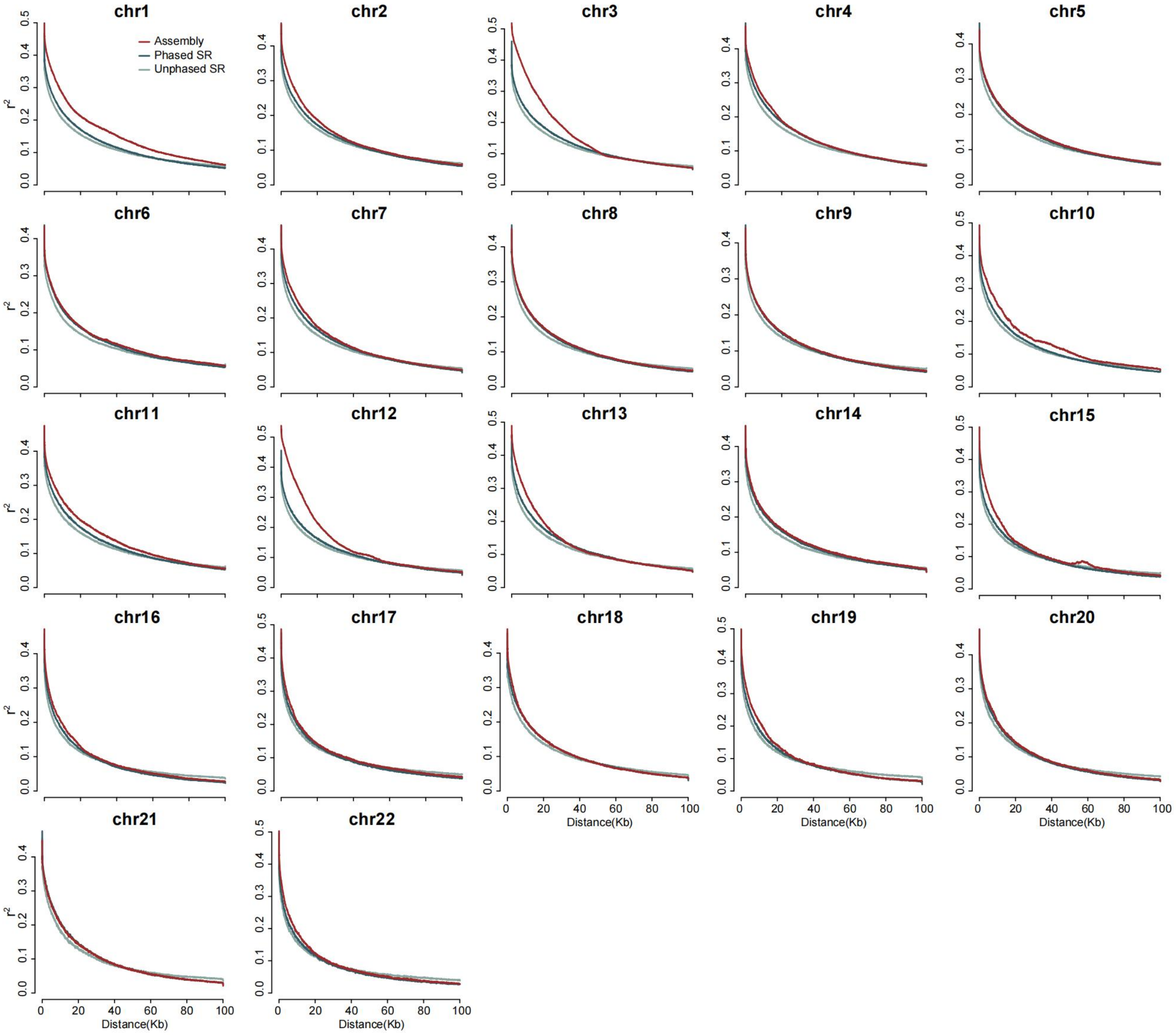


**Supplementary Fig. 6 | Chromosome-level comparison of LD decay between paired SR- and assembly-based callsets from unrelated APGp1 samples.** For each autosome, LD decay is shown as a function of physical distance. LD was calculated using common biallelic SNPs (MAF $\geq$ 0.01) in each callset.

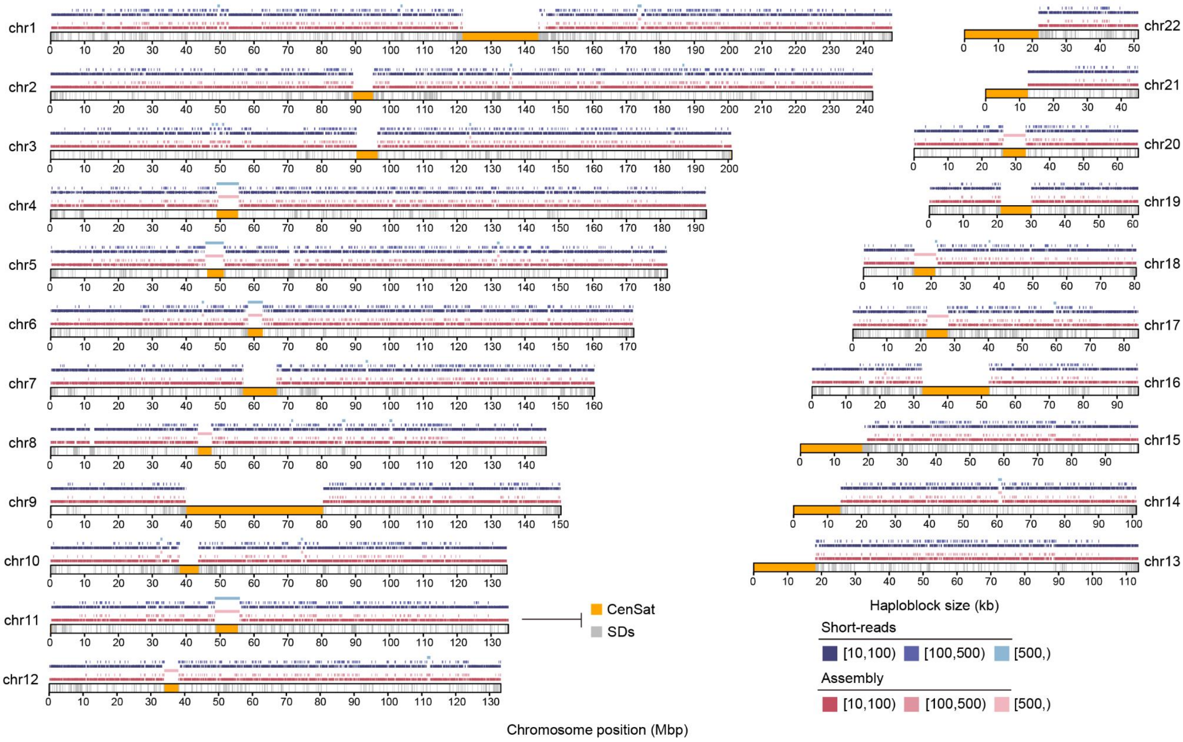


**Supplementary Fig. 7 | Autosome-wide blocks in assembly-based and SR-based variant callsets.** Ideogram of hapblocks from 155 APGp1 unrelated samples. CenSat, centromeric and pericentromeric satellite. SDs, segmental duplications.

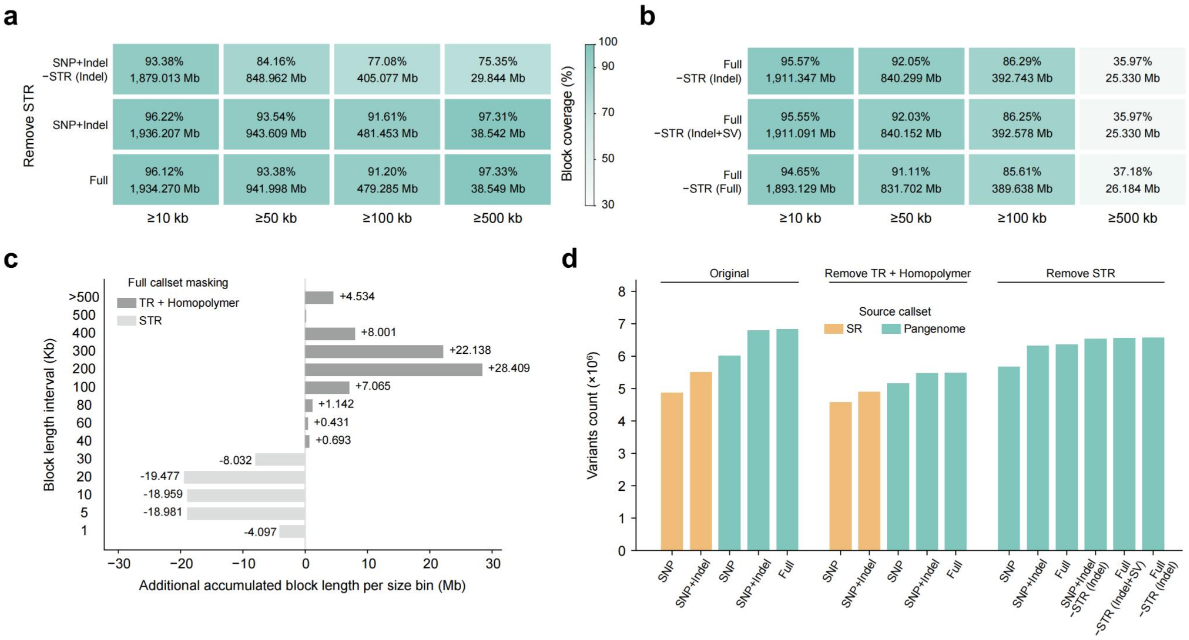


**Supplementary Fig. 8 | Coverage and counts for autosomal-wide haploblocks. a,** Block coordinate overlap with the SNP-only block set after removal of STR-associated SNPs. Pairwise comparisons are shown for the SNP + indel sets after removal of STR-associated indels or both SNPs and indels, and the full SNP + indel + SV callset (Full) after removal of all STR-associated variants. **b,** Block coordinate overlap with the original, unmasked full block set after removal of STR-associated indels, indels and SVs, or all three variant classes. In **a** and **b**, both sets are restricted to blocks meeting the indicated cumulative length threshold. Heatmap colour and the upper value in each cell show the percentage of reference block-covered bases retained in the final comparison; the lower value gives their shared physical span. Overlapping block intervals are merged before calculating coverage. **c,** Difference in accumulated block length between the TR/homopolymer-filtered and all-STR-filtered full callsets within mutually exclusive length bins. Positive values indicate greater span after TR/homopolymer filtering. **d,** Counts of common variants with MAF $\geq 0.05$ in the original, TR/homopolymer-filtered and STR-filtered input sets for block identification, coloured by SR- or pangenome-derived callset.

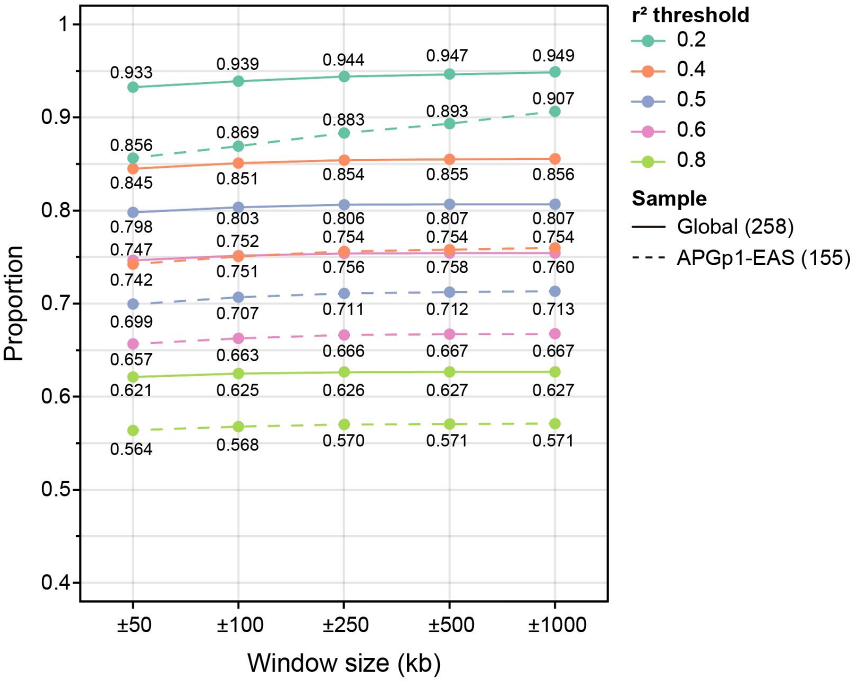


**Supplementary Fig. 9 | Linkage disequilibrium of biallelic SVs and nearby short variants.** Proportions of biallelic SVs exhibiting different $r^2$ thresholds with nearby short variants across multiple distance ranges. Distinct sample sets were used for comparison, and the number of unrelated individuals included in each analysis is indicated.

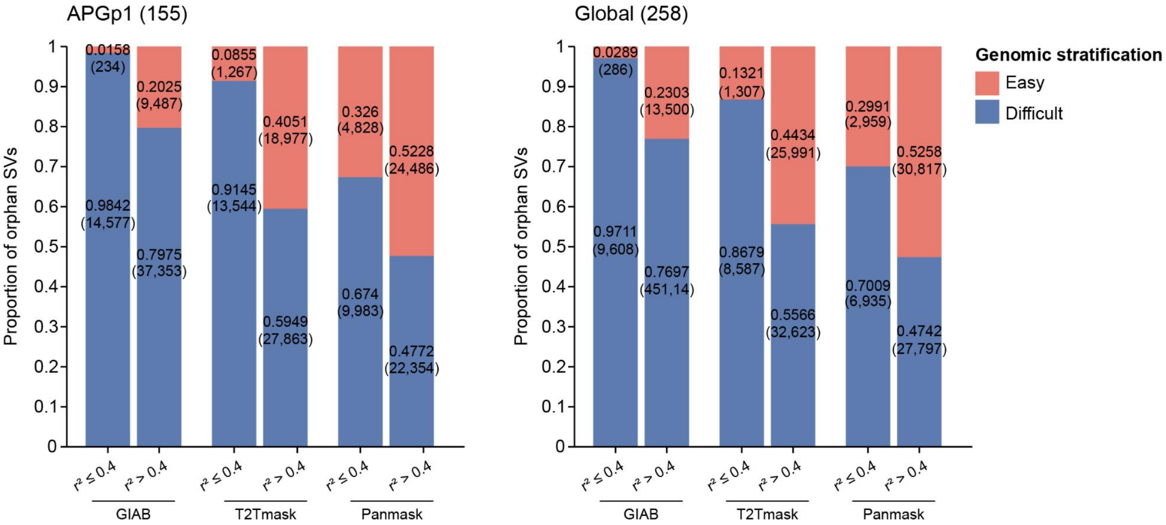


**Supplementary Fig. 10 | Distribution of biallelic SVs with weak LD to nearby short variants, stratified by genomic context.** Proportions and counts of biallelic SVs exhibiting low LD with nearby short variants are shown for Genome in a Bottle (GIAB)-defined easy and difficult regions. Two $r^2$ thresholds are used for comparison.

### Section 2 (Supplementary Fig. 11–15)

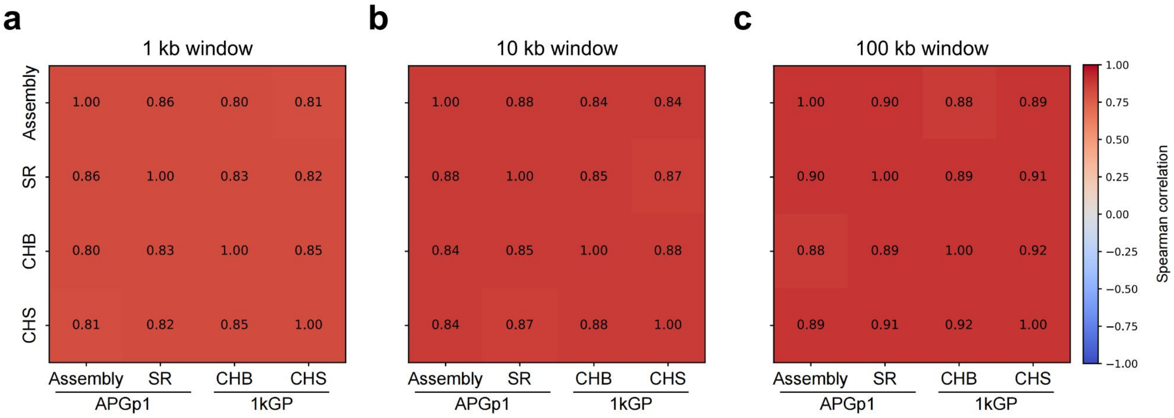


**Supplementary Fig. 11 | Pairwise correlation of recombination rates across datasets and genomic scales.** Spearman correlations of population-scale recombination rates are shown at 1-kb, 10-kb and 100-kb resolutions, inferred from haplotype-resolved assemblies and matched SR-derived callset in APGp1-CHA, and compared with corresponding maps from the 1kGP-CHB and 1kGP-CHS populations. Correlation coefficients are reported for pairwise comparisons between assembly-based and SR-based recombination maps.

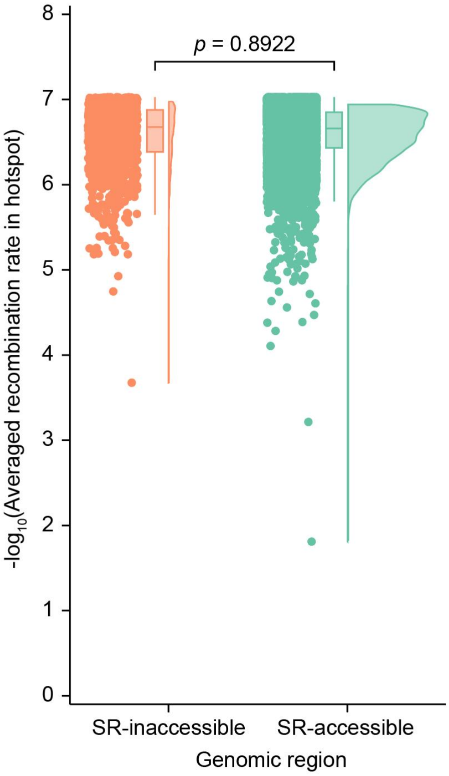


**Supplementary Fig. 12 | Recombination rates in hotspots stratified by genomic regions defined by Panmask.** Average recombination rates in hotspots are compared between SR-accessible regions and assembly-resolved regions.

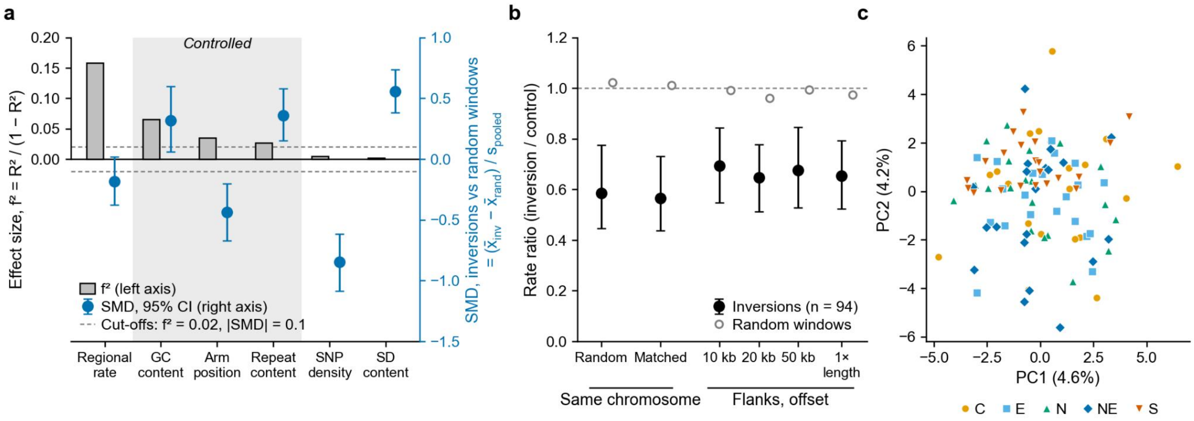


**Supplementary Fig. 13 | Recombination inside inversions. a,** Each feature's effect on recombination ($f^2$, bars) and its difference at inversions (standardized mean difference ± 95% CI, points); dashed lines, cut-offs; shaded, controlled. **b,** Inversion/control rate ratio (95% CI) versus covariate-controlled matched windows and flanking windows. Circle, randomly sampled length-matched segment from the same chromosome. **c,** Principal component analysis of APGp1-CHA samples by inversion genotype, coloured by region.

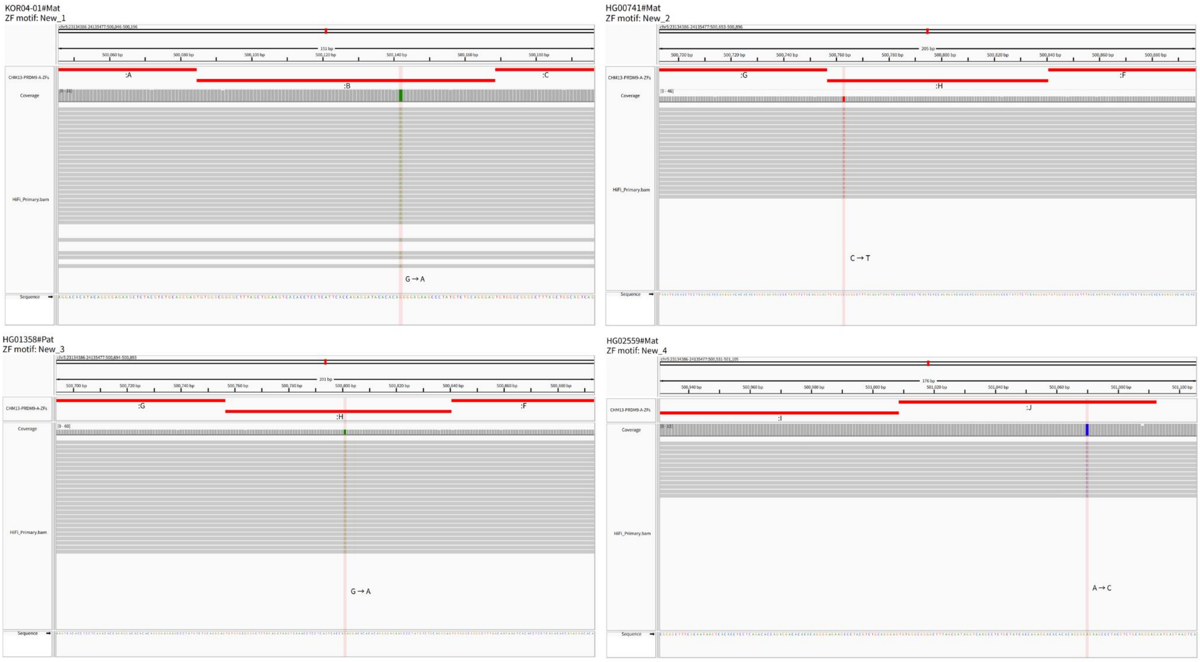


**Supplementary Fig. 14 | Read-based validation of four novel PRDM9 84-bp zinc-finger motifs.** PacBio HiFi reads were mapped to the T2T-CHM13v2.0 reference genome, which includes annotation of zinc-finger motifs corresponding to the typical PRDM9-A allele. The newly identified PRDM9 zinc-finger motifs are visualized in Integrative Genomics Viewer (IGV), with *de novo* mutations highlighted by red boxes.

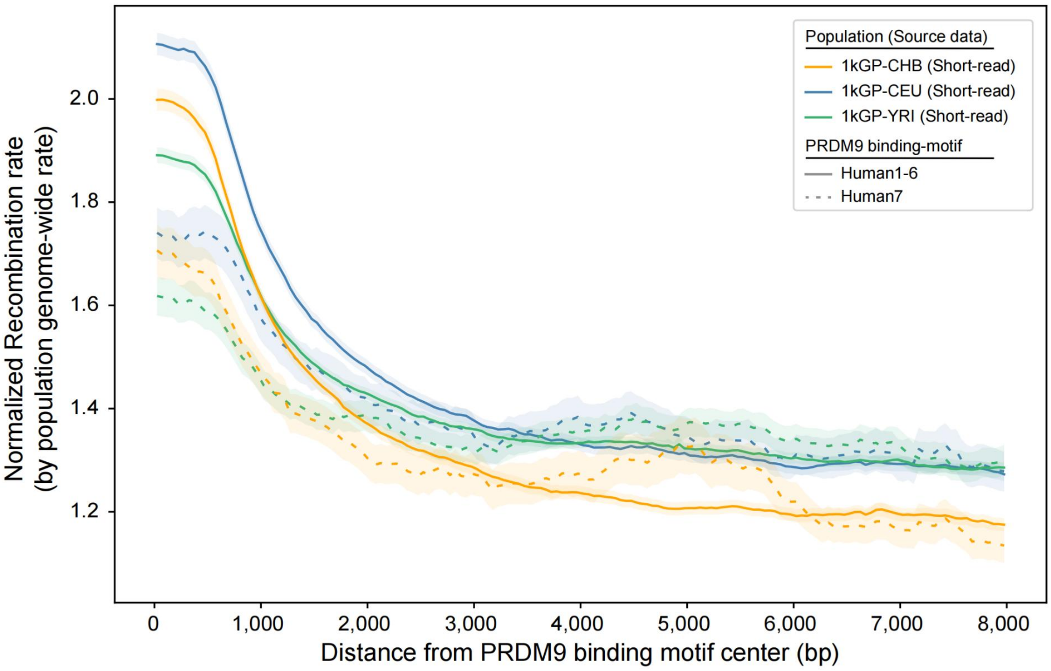


**Supplementary Fig. 15 | Recombination decay profiles around PRDM9-binding motifs at LD-inferred hotspots in three representative 1kGP populations.** Normalized recombination rate is shown as a function of distance from the hotspot centre, relative to the PRDM9-B high-affinity binding motif (Human7) (Altemose et al. 2017) and the common PRDM9-A binding motifs (Human1–6). Shaded bands indicate 95% confidence intervals. A secondary recombination enrichment peak approximately 5 kb from the Human7 motif centre is not observed for the Human1–6 decay profile.

### Section 3 (Supplementary Fig. 16−32)

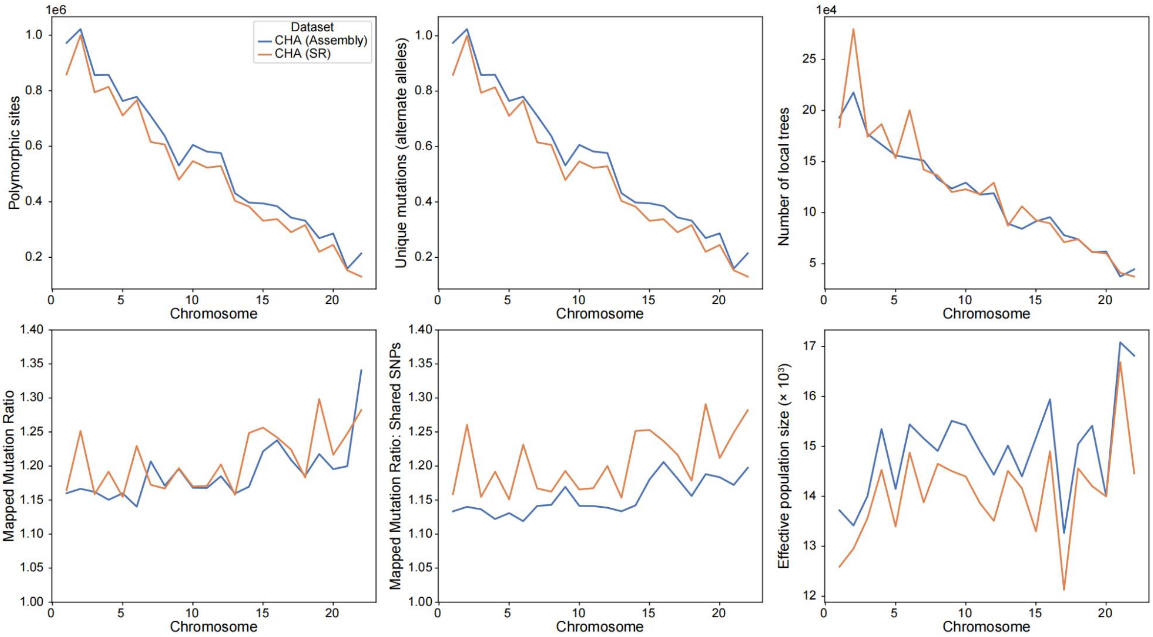


**Supplementary Fig. 16 | Summary statistics of ARGs inferred from 97 unrelated APGp1-CHA samples.** Assembly-derived and SR-derived ARGs are compared in terms of the number of polymorphic sites, unique mutations, local trees, total mutation mapping ratio, mutation mapping ratio for shared SNPs, and inferred effective population size.

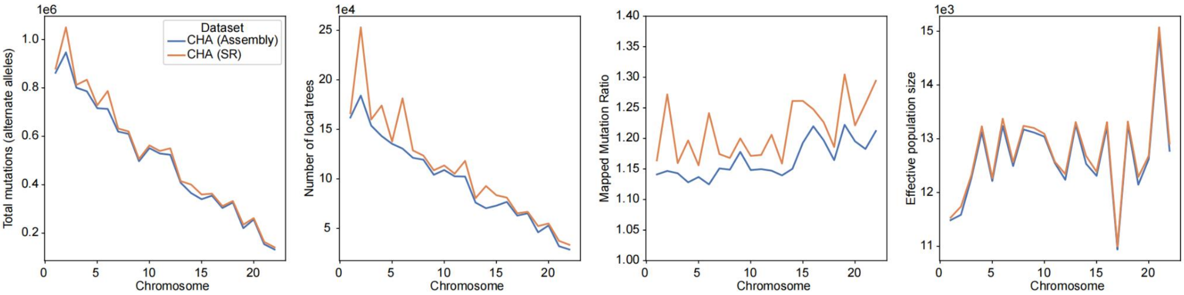


**Supplementary Fig. 17 | Summary statistics of ARGs inferred from the intersection of Assembly and SR sites (APGp1-CHA samples).** Assembly-derived and SR-derived ARGs were generated from only the sites polymorphic in both datasets. The ARGs are compared in terms of the number of unique mutations, local trees, total mutation mapping ratio, and inferred effective population size.

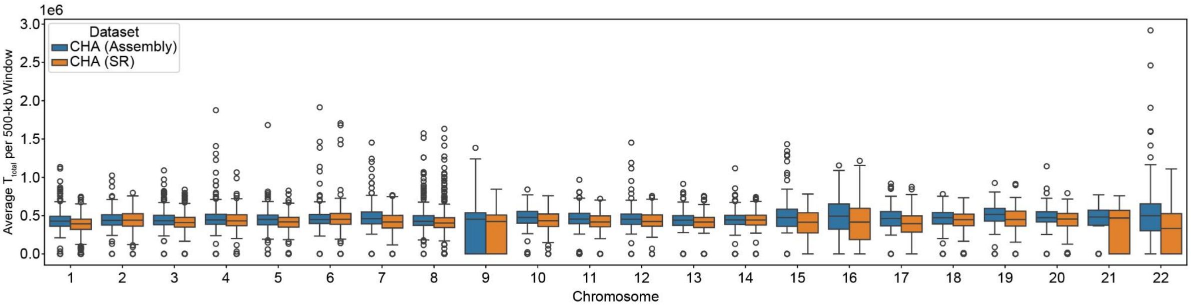


**Supplementary Fig. 18 | Average total branch length across 500-kb windows in ARGs inferred from APGp1-CHA samples.** Average total branch length ($T_{total}$) is shown for assembly-derived and SR-derived ARGs computed across the same 500-kb windows.

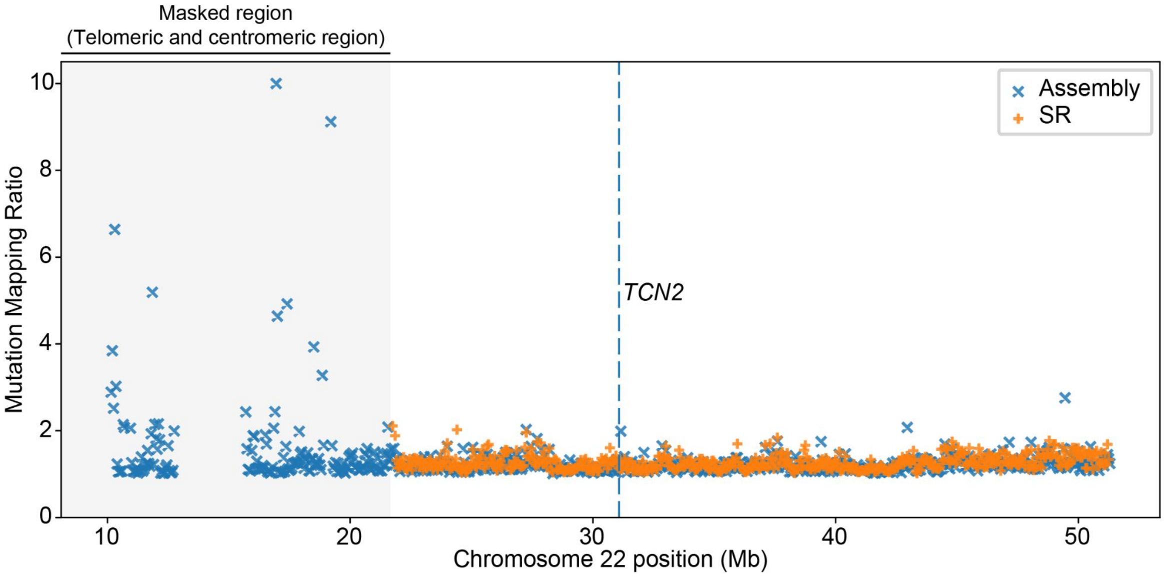


**Supplementary Fig. 19 | Mutation mapping ratio along chromosome 22.** The mutation mapping ratio is shown along chromosome 22, averaged across 50-kb windows. This metric is defined as the average number of nodes in the local ARG tree to which each mutation is mapped to explain its presence across haplotypes; a value of 1 indicates that mutations map perfectly to a single node, consistent with the local coalescent tree. The location of *TCN2*, a gene exhibiting a significant signal of positive selection, is highlighted for reference. The masked region for the final assembly-derived callset is shown in the grey shaded window.

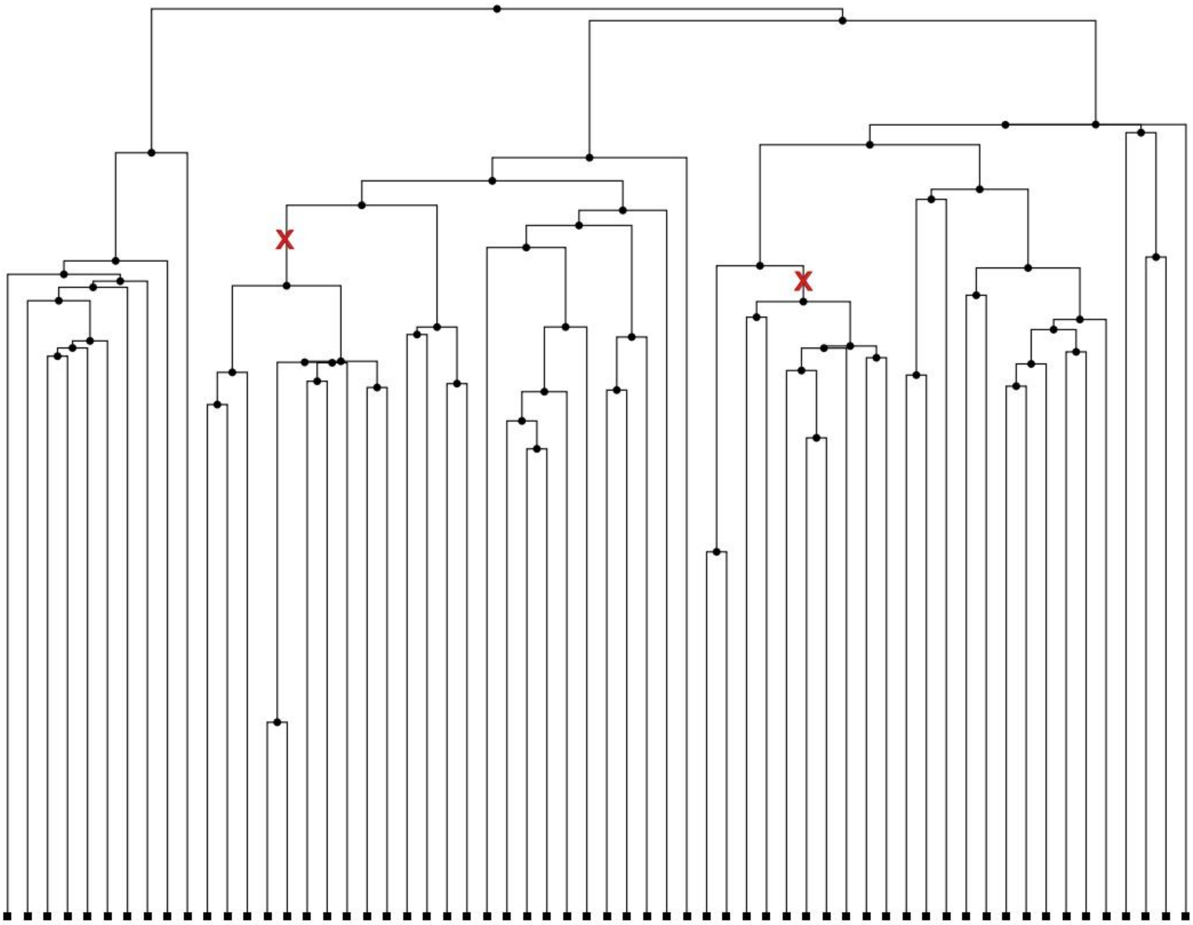

**Supplementary Fig. 20 | The same mutation mapped to two different subtrees of the current local tree.** Red crosses indicate this mutation on two subtrees.

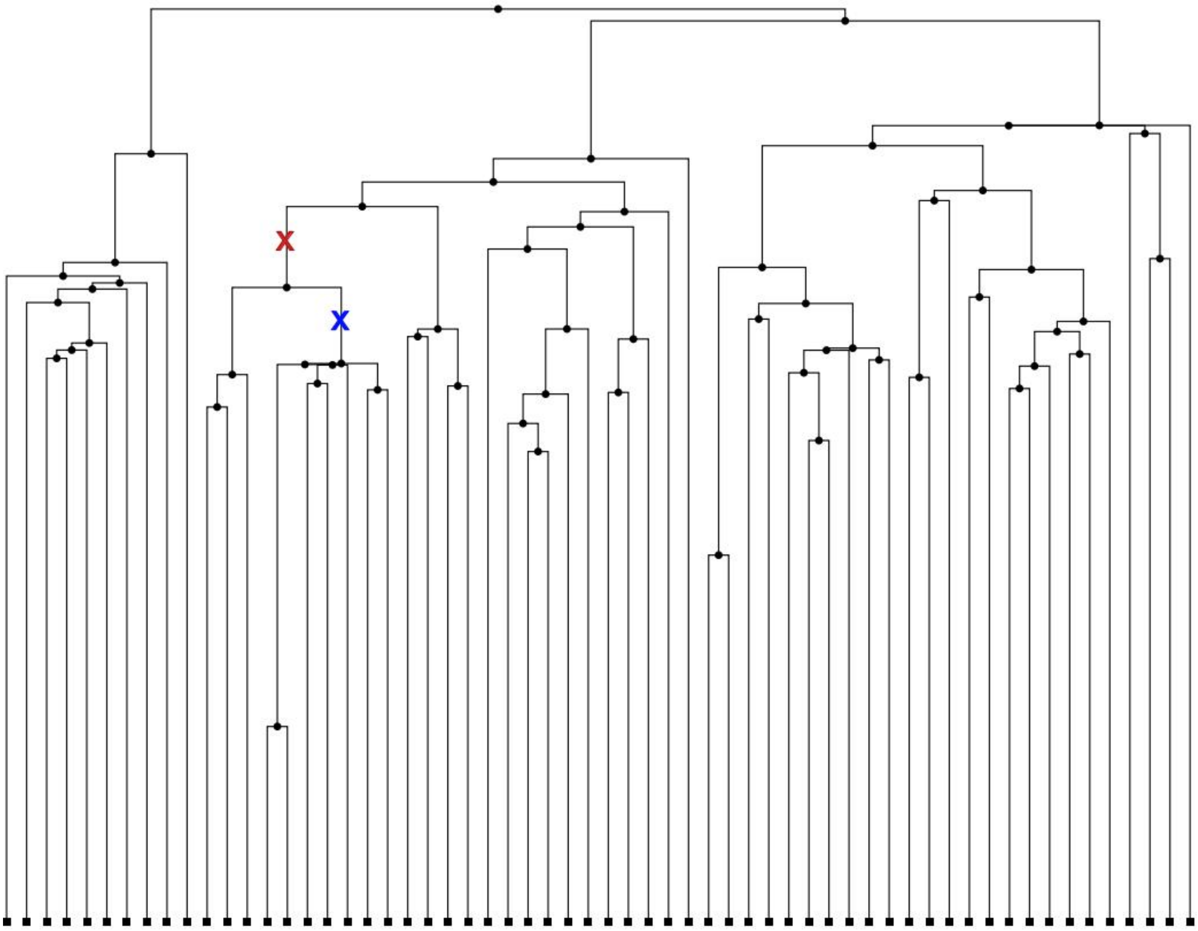



**Supplementary Fig. 21 | Parent mutation (red cross) blocked by a child mutation at the same site (blue cross).** This configuration affects the selection statistic only when the child mutation occurs immediately below the parent node, altering the inferred expansion of the parent mutation from one to two lineages.

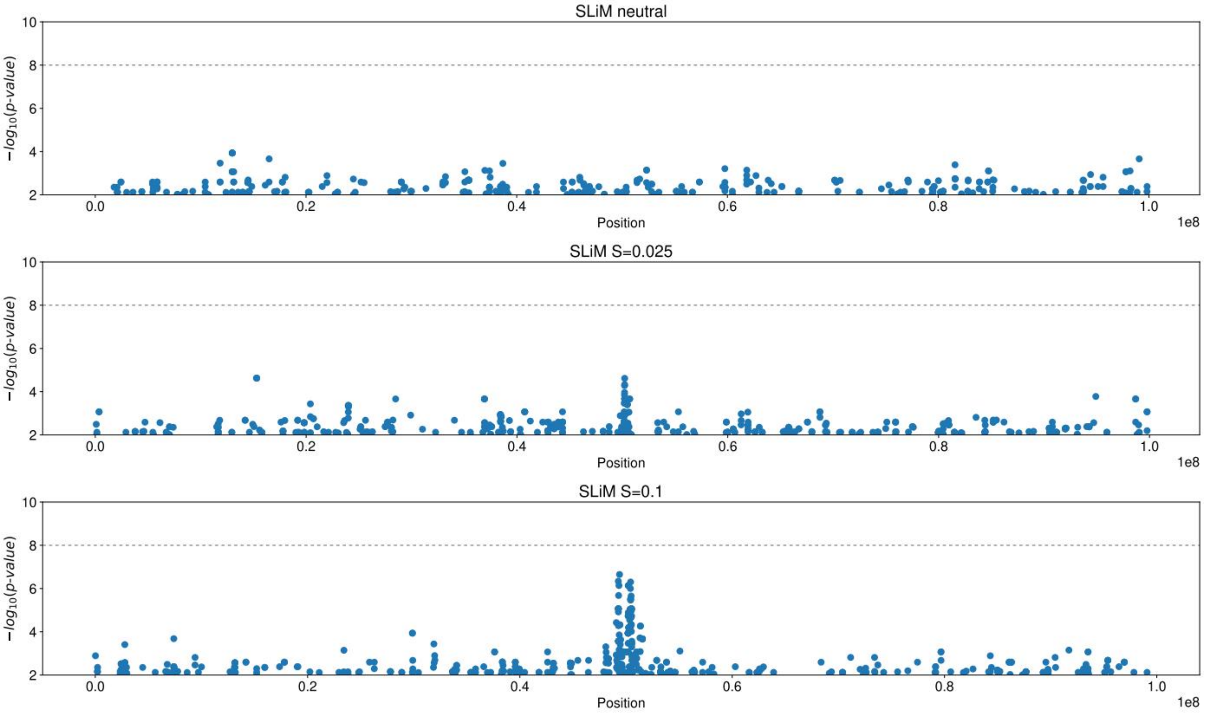


**Supplementary Fig. 22 | Simulations of 50 individuals using SLiM.** $-\log_{10}(P\text{-value})$ is plotted on the y-axis for the positive selection test on tsinfer-inferred ARGs from simulated data. From top to bottom, panels show a neutral simulation, a selected SNP with selection coefficient $s = 0.025$, and a selected SNP with $s = 0.1$. The selected SNP is at position $5 \times 10^7$ (center of the plot).

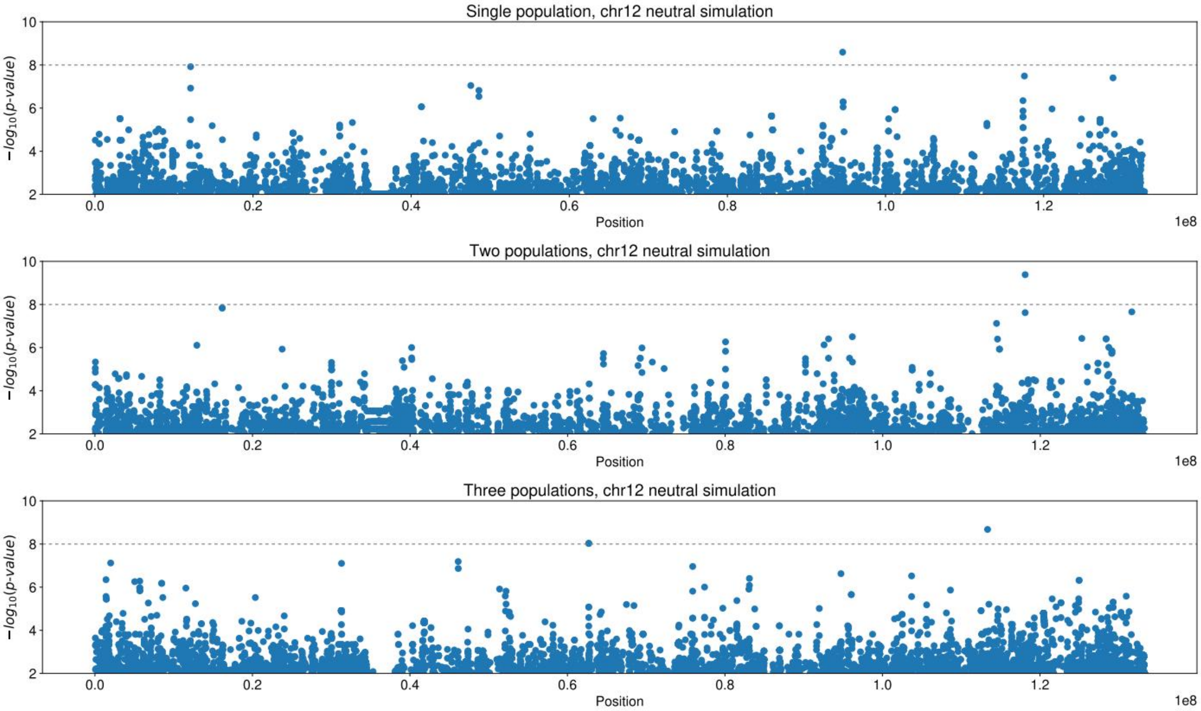


**Supplementary Fig. 23 | Neutral simulation of 100 individuals via msprime.** From top to bottom, panels show the results of the positive selection scans for 100 individuals from a single population, 50 individuals each from 2 populations, and 100 individuals (34, 33, and 33) from 3 populations.

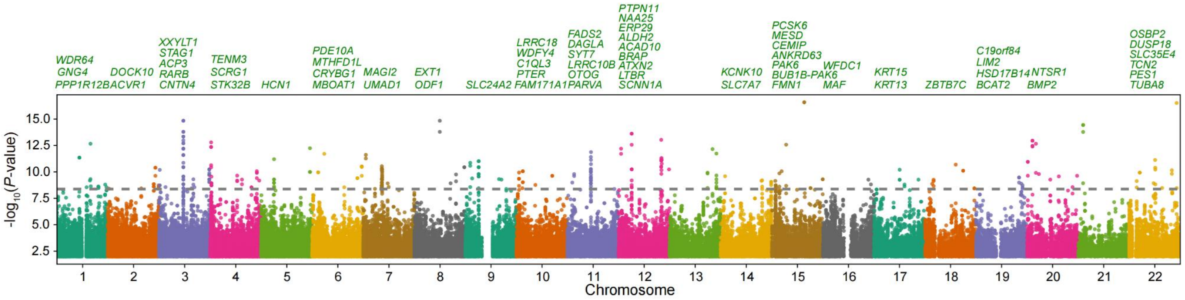


**Supplementary Fig. 24 | Manhattan plot of SNPs with positive selection signals detected exclusively in assembly-based ARGs.** Gene annotations within 10 kb of SNPs showing positive selection signals exclusively identified in ARGs inferred from assembly-derived callset are displayed. The dashed horizontal line indicates the significance threshold ($P = 4.1 \times 10^{-9}$).

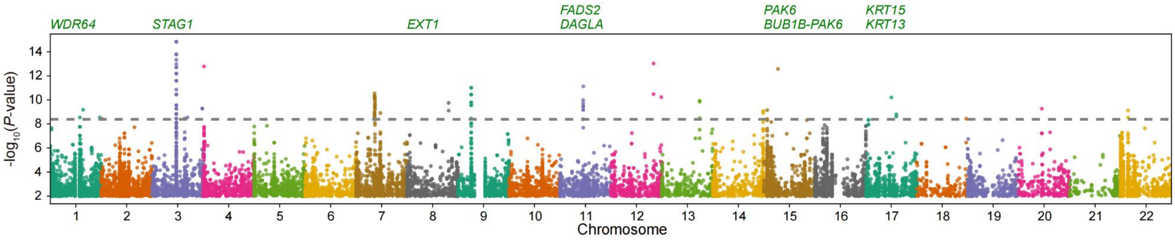


**Supplementary Fig. 25 | Manhattan plot of SNPs with positive selection signals detected exclusively by assembly-based ARGs in difficult-to-map regions.** Gene annotations within 10 kb of SNPs showing positive selection signals, identified only in ARGs inferred from assembly-derived callset and located in regions that are challenging for short-read mapping are shown. The dashed horizontal line indicates the significance threshold ($P = 4.1 \times 10^{-9}$).

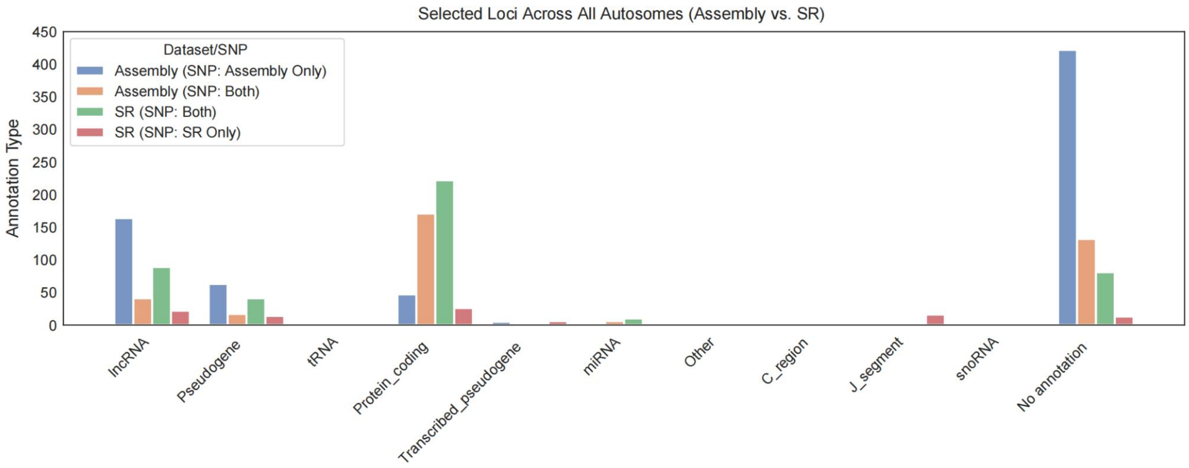


**Supplementary Fig. 26 | Comparison of positive selection signals inferred from assembly- and SR-based ARGs of 97 unrelated APGp1-CHA samples.** Histogram showing the distribution of candidate regions under positive selection identified from assembly-based and SR-based ARGs. “SR” denotes regions detected only in SR-based ARGs, “Assembly” denotes regions detected only in assembly-based ARGs, and “Both” denotes regions identified in both datasets. “SNP: Both” indicates SNPs detected in both datasets, whereas “SNP: Assembly only” and “SNP: SR only” indicate SNPs detected exclusively in the corresponding dataset. The x-axis indicates annotation categories based on CHM13 annotation, and the y-axis shows the number of regions identified in each category.

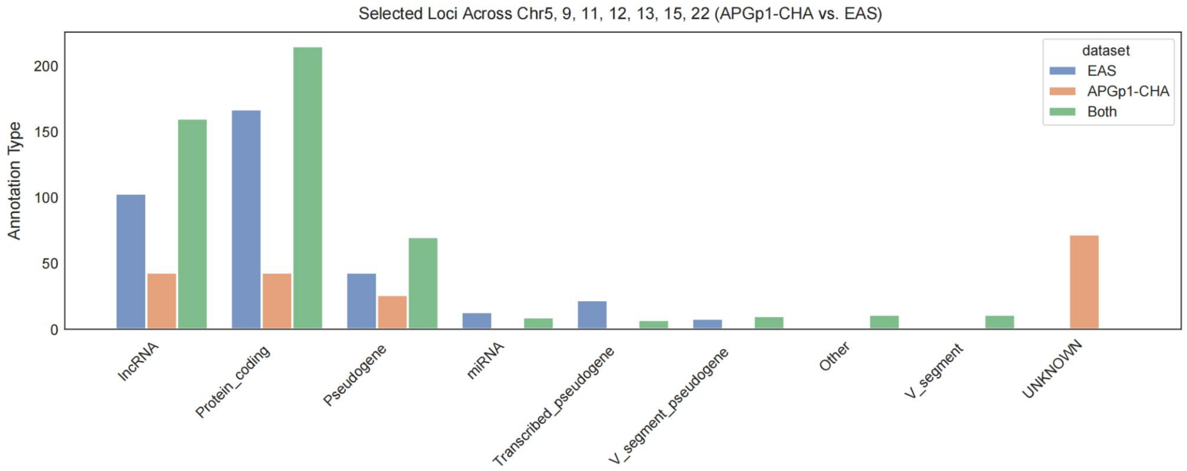


**Supplementary Fig. 27 | Comparison of positive selection signals inferred from ARGs using assembly-based callsets in unrelated APGp1-CHA and EAS cohorts.** Histogram showing the distribution of candidate regions under positive selection identified in APGp1-CHA ($n = 97$) and EAS ($n = 173$). “APGp1-CHA” denotes regions detected only in the APGp1-CHA dataset, “EAS” denotes regions detected only in the EAS dataset, and “Both” denotes regions identified in both datasets. The x-axis indicates annotation categories based on CHM13v2.0 annotation, and the y-axis shows the number of regions identified in each category.

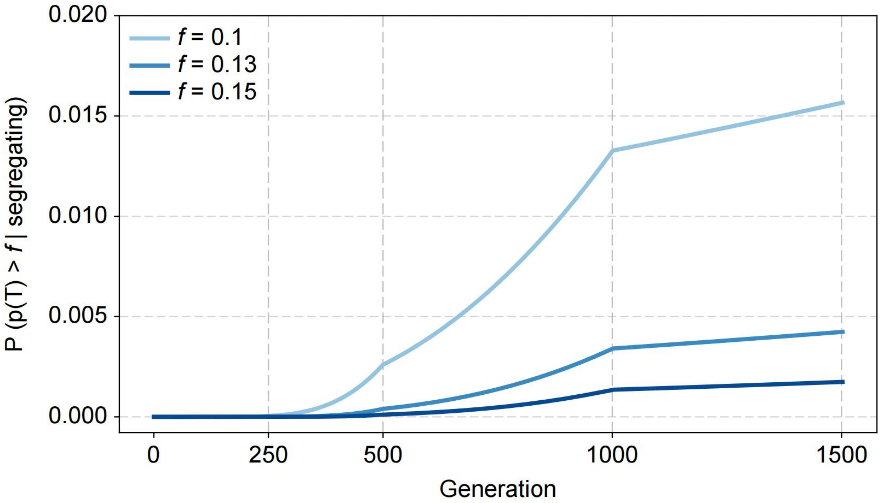


**Supplementary Fig. 28 | Probability that allele frequency of *TCN2* rs75680863 exceeds a given threshold over time, conditional on segregation.** The probability that allele frequency exceeds $f$ is shown as a function of time, conditional on the allele remaining segregating. The allele was initialized as a single copy 1,500 generations ago, and its trajectory was modelled using approximate WF transitions across four time intervals with estimated population sizes.

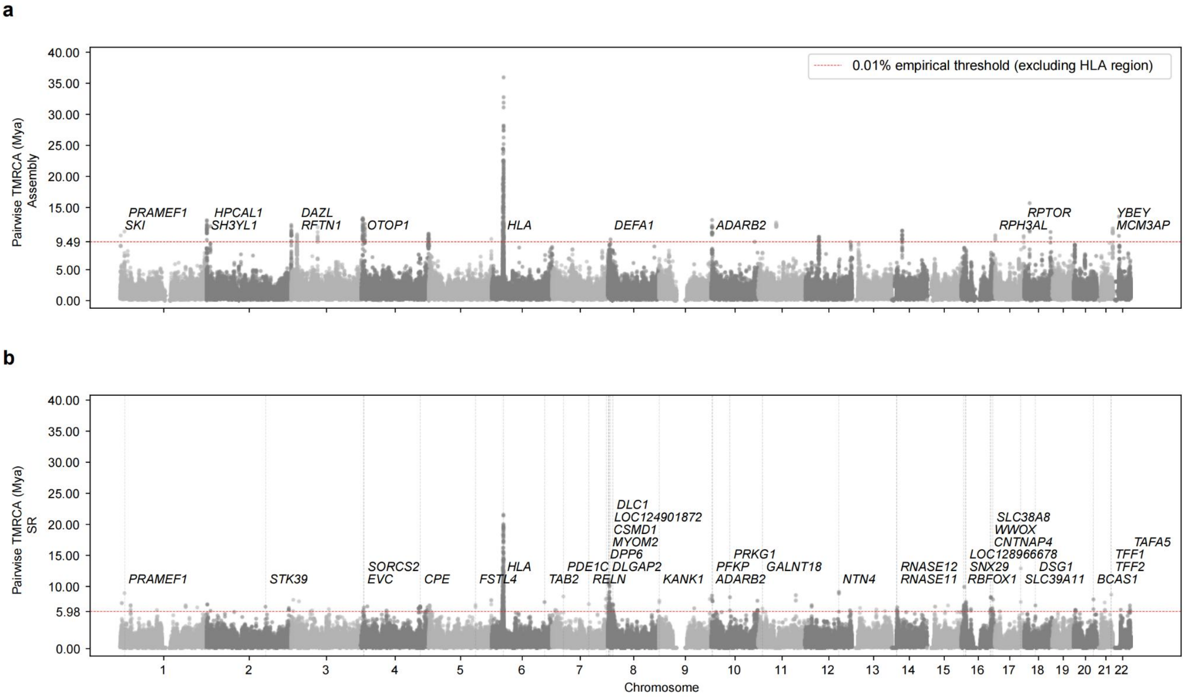


**Supplementary Fig. 29 | Genome-wide pairwise TMRCA with annotated gene outliers inferred from Assembly- and SR-derived callsets. a**, Assembly-derived callset, showing genome-wide pairwise TMRCA across 1-kb windows. **b**, SR-derived callset, showing genome-wide pairwise TMRCA across 1-kb windows. The horizontal red line indicates the 0.01% empirical threshold of pairwise TMRCA obtained from 1-kb windows passing the mappability mask, excluding the HLA region. Protein-coding genes exceeding this threshold are labelled in black.

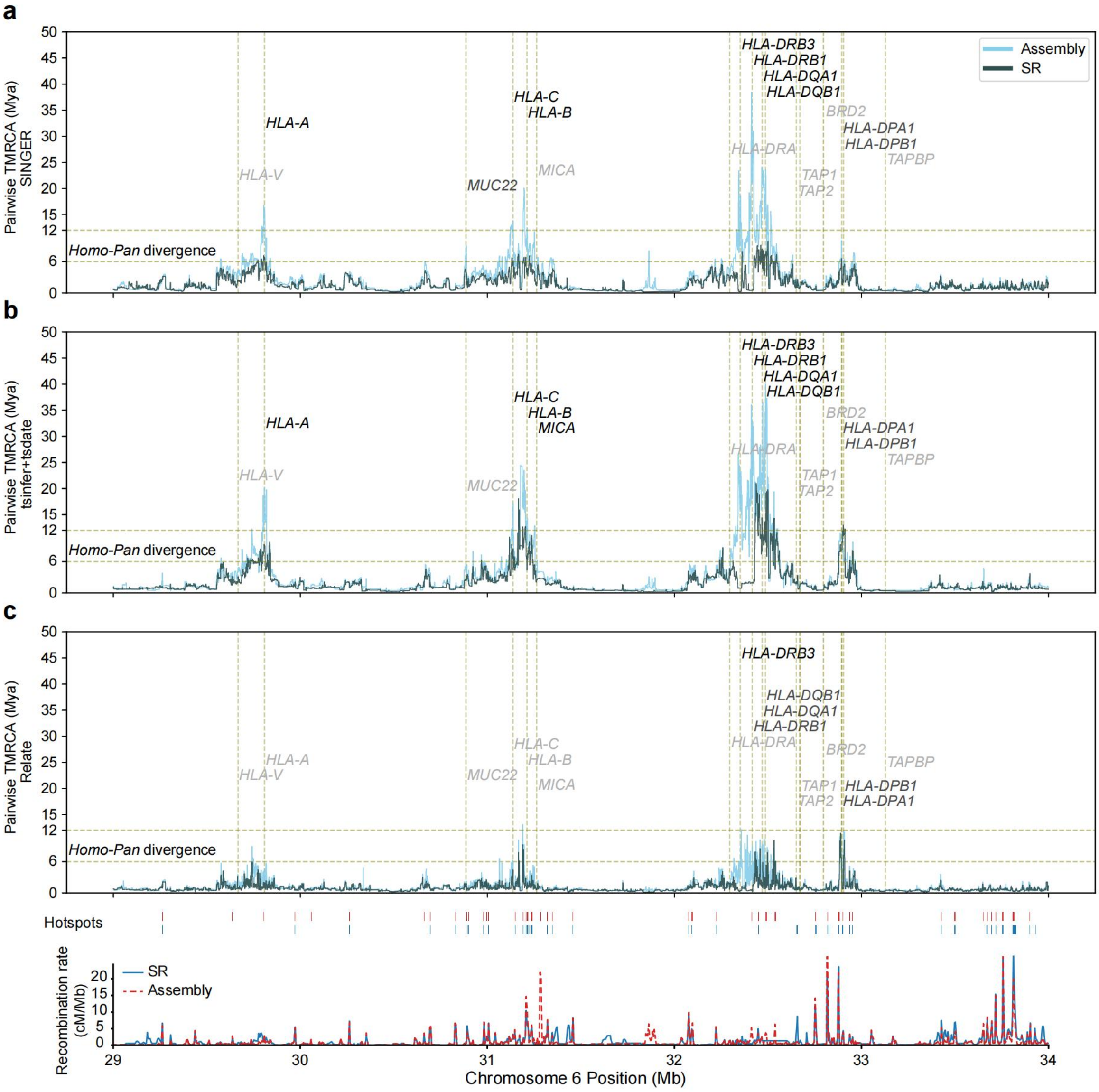


**Supplementary Fig. 30 | Pairwise TMRCA in the HLA region inferred using different ARG methods. a–c,** Pairwise TMRCA estimates inferred using SINGER (**a**), tsinfer + tsdate (**b**) and Relate (**c**). For each method, ARGs inferred from assembly-derived and SR-derived callsets are compared. Dashed horizontal lines indicate the 12 Mya threshold and the *Homo-Pan* divergence time (6Mya). Protein-coding genes with pairwise TMRCA estimates exceeding 12Mya are labelled in black, whereas those exceeding 6 Mya but not 12 Mya are labelled in dark grey. Selected genes with estimates below 6 Mya are shown in light grey. Lower tracks show local recombination rates (cM/Mb) inferred from SR-derived (solid blue) and assembly-derived (dashed red) variants, together with the corresponding recombination hotspots.

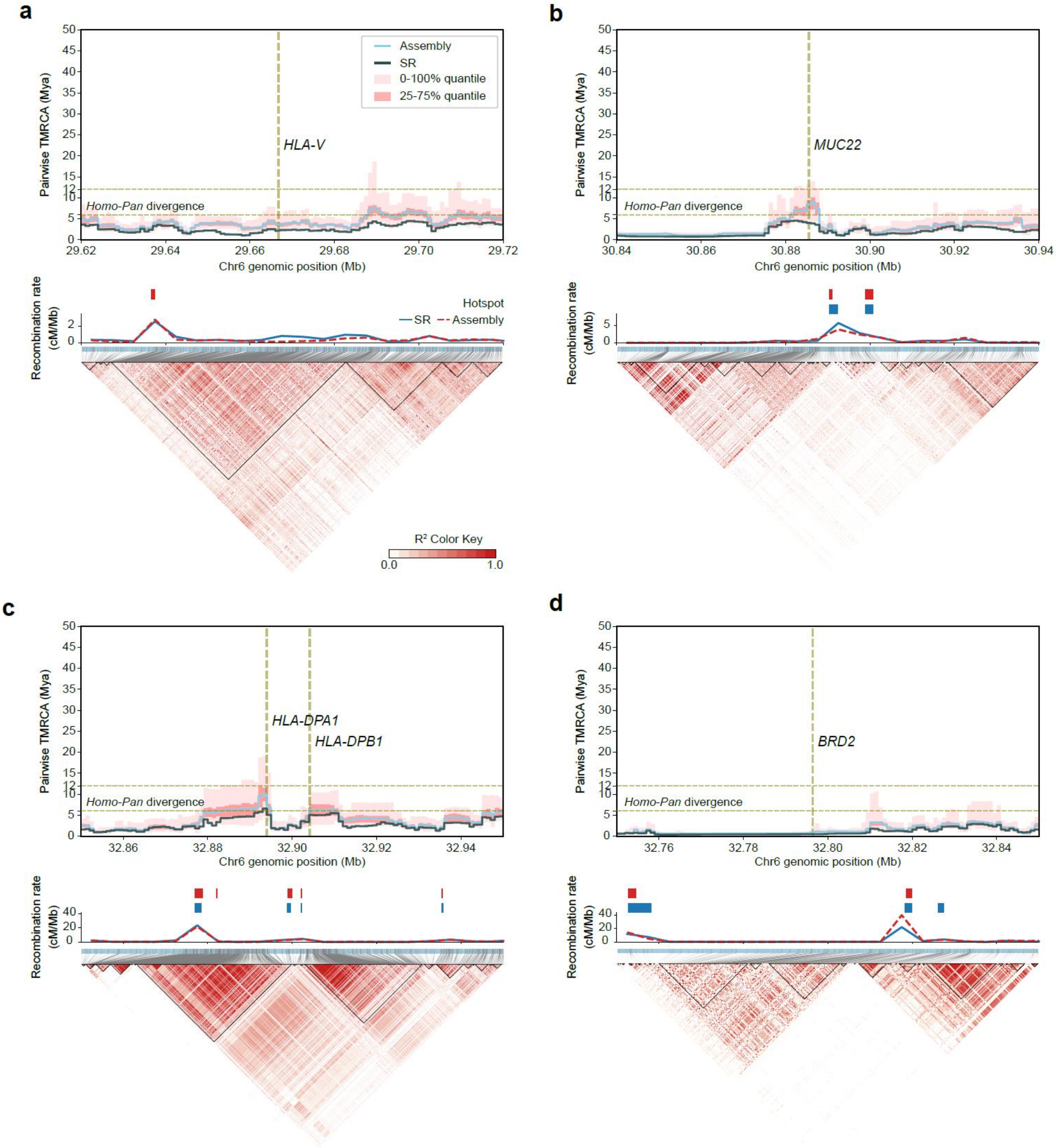


**Supplementary Fig. 31 | Local variation in pairwise coalescence times, recombination rates and linkage disequilibrium across representative HLA-region loci. a–d,** Regional pairwise TMRCA and recombination landscape spanning *HLA-V* (**a**), *MUC22* (**b**), *HLA-DPA1/HLA-DPB1* (**c**) and *BRD2* (**d**). Upper panels show posterior-averaged pairwise times to TMRCA inferred from assembly-derived (cyan) and SR-derived (dark grey) variants. For each dataset, 20 posterior ARGs were sampled using SINGER at 200-iteration intervals following a burn-in of 6,000 iterations. Dark- and light-pink shading represent the interquartile (25th–75th percentile) and full (minimum–maximum) ranges, respectively, across assembly-derived posterior samples. Vertical dashed lines mark the indicated gene positions, and horizontal dashed lines indicate the 12 Mya threshold and *Homo-Pan*

divergence time (6Mya) used to highlight exceptionally deep coalescence. Middle panels show local recombination rates (cM/Mb) inferred from SR-derived (solid blue) and assembly-derived (dashed red) variants, together with the corresponding recombination hotspots. Lower panels show pairwise LD ($r^2$) heatmaps, with darker red indicating stronger LD and black outlines marking inferred haploblocks.

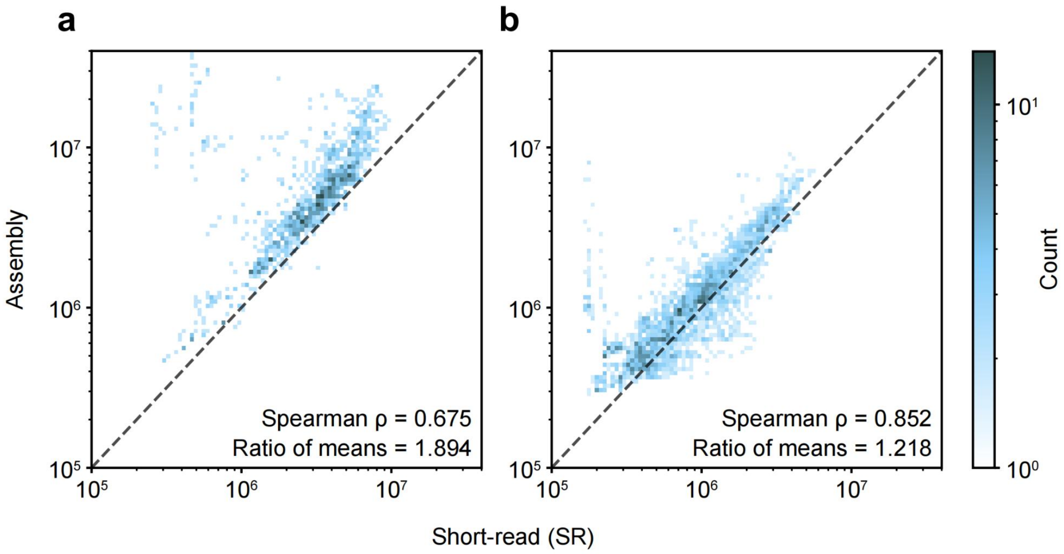


**Supplementary Fig. 32 | Pairwise TMRCA heatmaps comparing assembly- and SR-inferred SINGER ARGs across different genomic categories. a,** HLA gene regions. **b,** Neutral regions. The HLA region was divided into two disjoint categories: HLA gene regions were defined by extending 100 kb upstream and downstream of each HLA gene and merging overlapping intervals, whereas all remaining regions were classified as neutral. For each category, the average pairwise TMRCA was computed and visualized as a heatmap. Spearman’s correlation and the ratio of mean pairwise TMRCA between assembly- and SR-inferred ARGs are also shown for both categories.

### Section 4 (Supplementary Fig. 33−37)

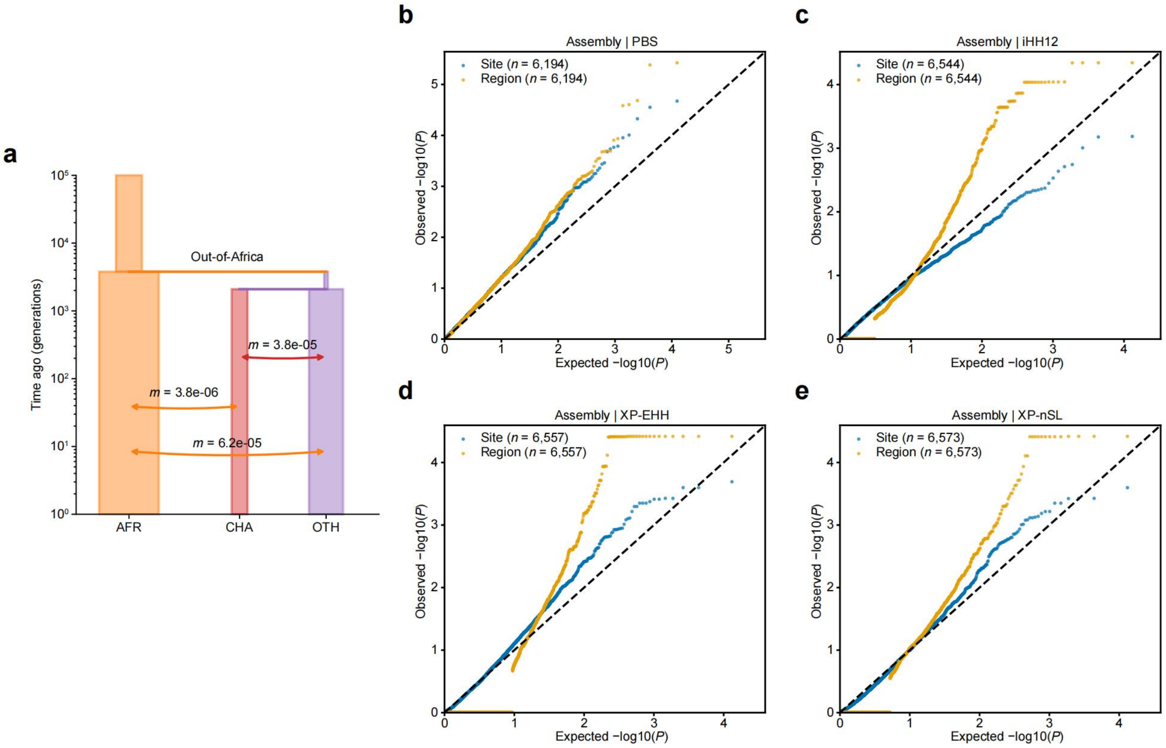


**Supplementary Fig. 33 | Demographic-informed calibration of SV selection statistics. a**, Demographic model fitted to the CHA, AFR and nonAFR/non-EAS(OTH) populations and used to generate the neutral simulations. The model includes the out-of-Africa split and subsequent population divergence, with fitted symmetric migration rates ($m$) between population pairs; time is shown in generations. **b–f**, Quantile–quantile plots comparing observed empirical $P$ values with their expected null distributions for PBS (**b**), iHH12 (**c**), XP-EHH (**d**) and XP-nSL (**e**). Blue and orange points denote site-level and regional empirical $P$ values, respectively. Numbers indicate the SVs evaluated for each statistic. The dashed diagonal denotes the null expectation. Regional $P$ values for the haplotype-based statistics were more discrete because regional evidence was defined as the fraction of neighboring markers with normalized scores ≥2; genomic neighborhoods containing no markers above this threshold therefore showed a regional score of zero and an empirical $P$ value of 1.

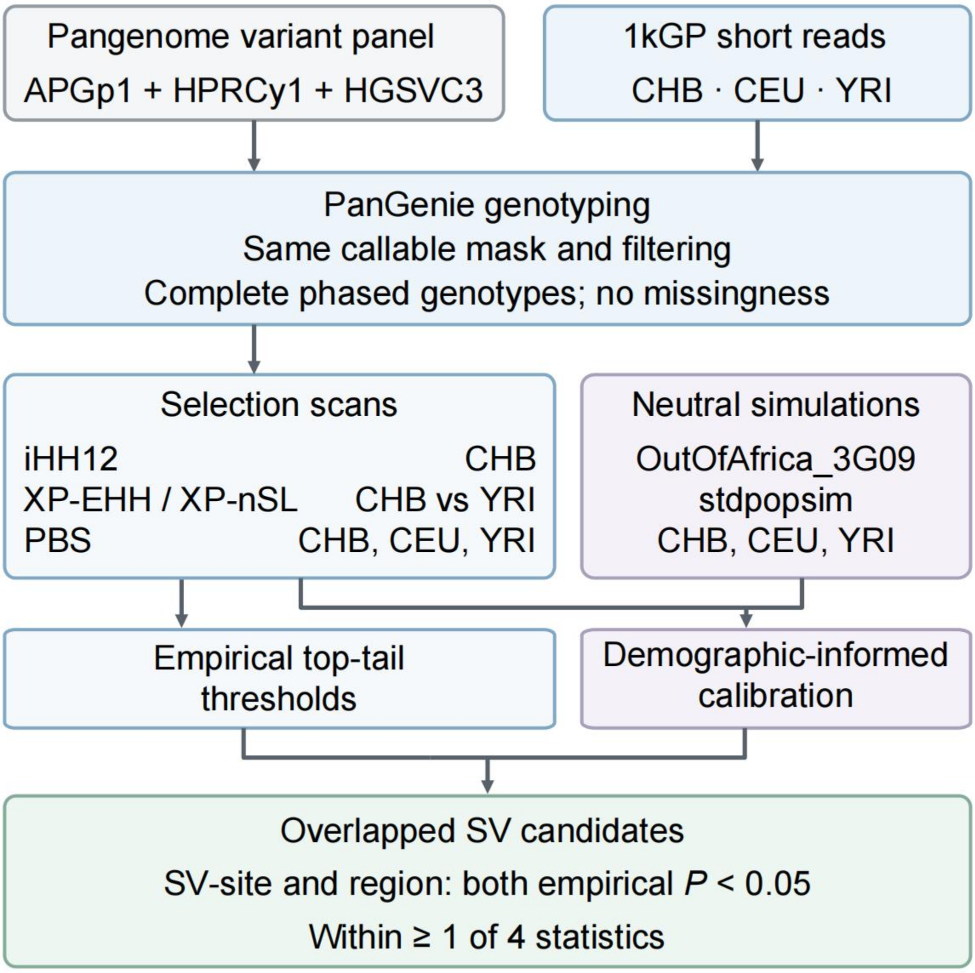


**Supplementary Fig. 34 | Independent replication workflow of SV selection signals using pangenome-based genotyping and demographic calibration.** Pangenome-discovered variants were genotyped with PanGenie in three representative 1KGP populations (CHB, CEU and YRI), followed by the same variant filtering, selection scans and neutral calibration framework used for the assembly-based analysis. CHB was treated as the focal population, YRI as the reference population for XP-EHH and XP-nSL, and PBS was calculated using CHB, CEU and YRI. Neutral simulations were generated under the corresponding OutOfAfrica_3G09 demographic model in *stdpopsim*.

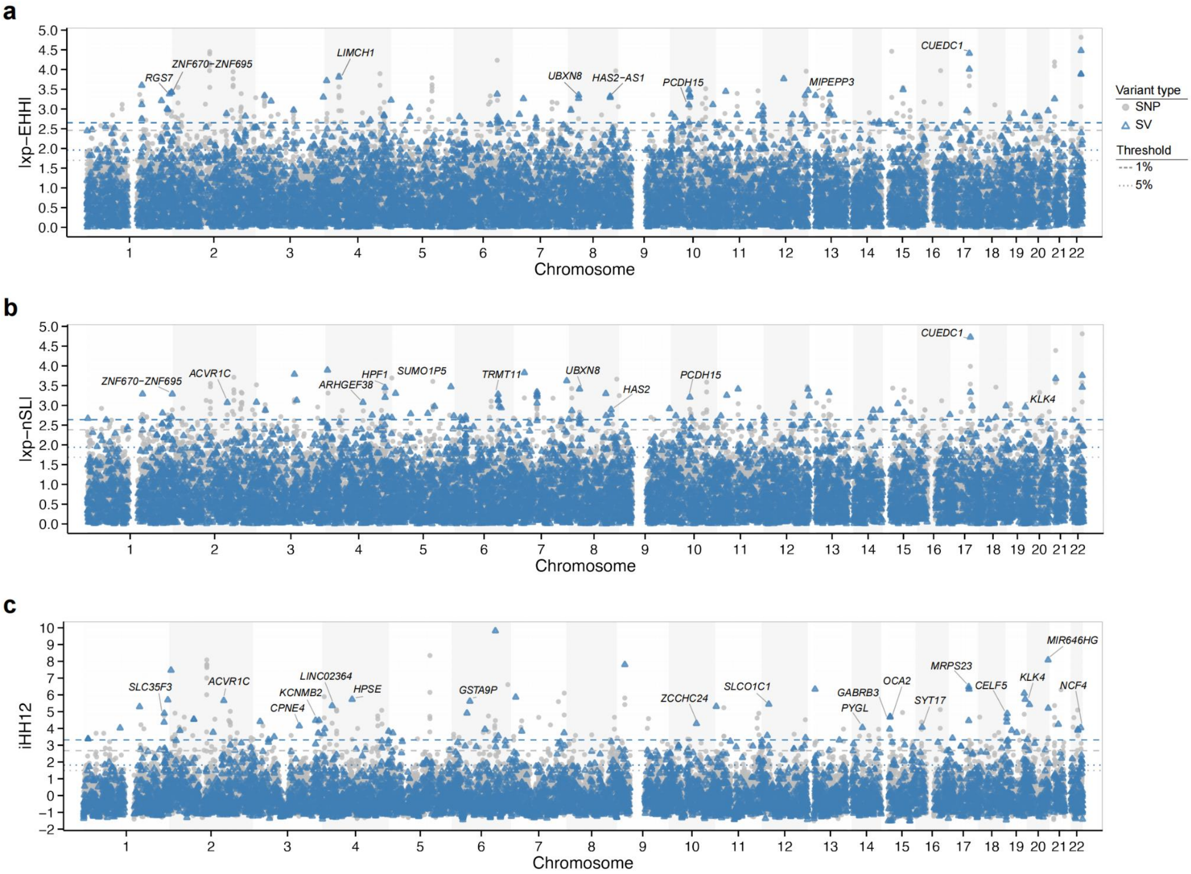


**Supplementary Fig. 35 | Positive selection signals of SVs in the EAS-CHA population inferred using haplotype-based methods.** Genome-wide summary statistics for polarized biallelic SVs and SNPs are shown for (**a**) XP-EHH, (**b**) XP-nSL, (**c**) iHH12. Variants with MAF $\geq$ 5% were included. Statistic values were computed at individual variant sites and normalized using 100 allele-frequency bins spanning [0,1]. For SVs, values are shown at individual sites, whereas for SNPs, mean scores are shown within 100-kb non-overlapping windows. Horizontal dashed lines indicate the top 1% and top 5% thresholds for SNPs and SVs, respectively.

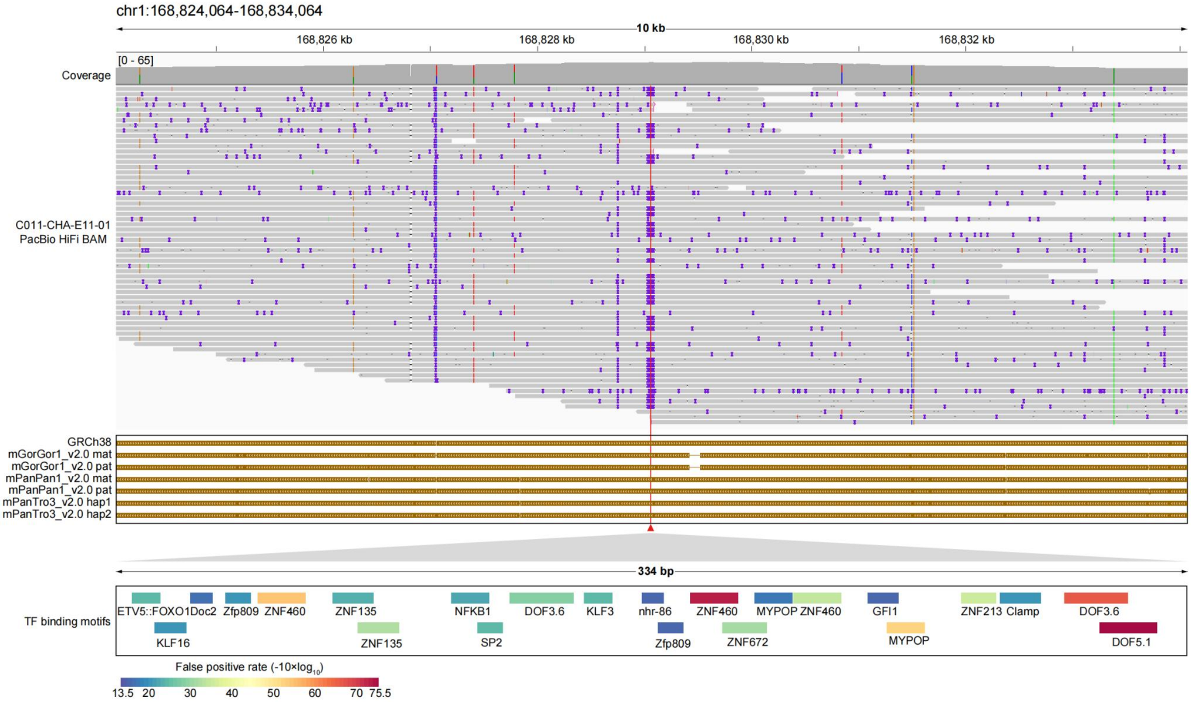


**Supplementary Fig. 36 | Read-based validation and identification of predicted TF binding motifs within the derived 334-bp insertion at *SLC19A2*.** IGV screenshot of a heterozygous APGp1 sample carrying the derived 334-bp *AluY* insertion. The derived SV is highlighted in red line and triangle, with a zoomed-in view showing predicted internal TF-binding motifs identified using non-redundant position frequency matrices from the JASPAR vertebrate CORE collection with FIMO (v5.7.7) (Grant et al. 2011).

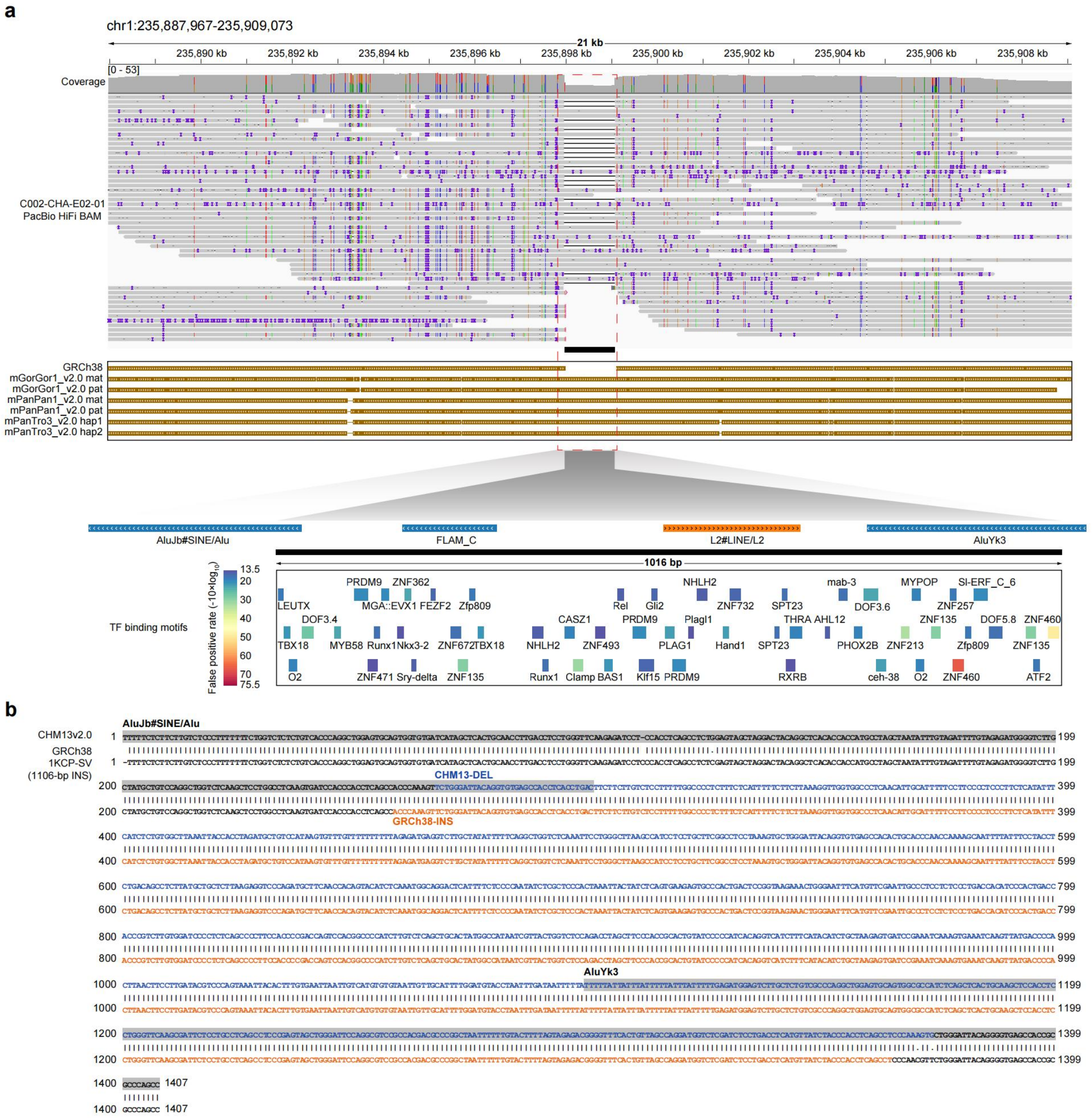


**Supplementary Fig. 37 | Read-based validation of the derived 1,106-bp deletion at *EDARADD-LGALS8* and reference-dependent representation bias. a,** IGV screenshot of a heterozygous APGp1 sample carrying the derived 1,106-bp deletion. The SV and local transposable elements are highlighted in red dotted rectangle, with a zoomed-in view showing predicted internal TF-binding motifs identified using non-redundant position frequency matrices from the JASPAR vertebrate CORE collection with FIMO (v5.7.7) (Grant et al. 2011). **b,** Shift in SV coordinates resulting from the use of different reference genomes. Unlike CHM13v2.0, GRCh38 carries the derived allele, leading to allele differences at this locus between the two references. The alignment compares the sequence between two *Alu* elements in CHM13v2.0 spanning the SV with the corresponding sequence obtained after inserting the SV sequence from the 1KCP call set into the chimeric *Alu* in GRCh38. *Alu* elements are shaded in grey; the two SV representations are highlighted in orange and blue, respectively. A 9-bp shift is observed, indicating reference-dependent bias in SV calling.

#### Section 5 (Supplementary Fig. 38−51)

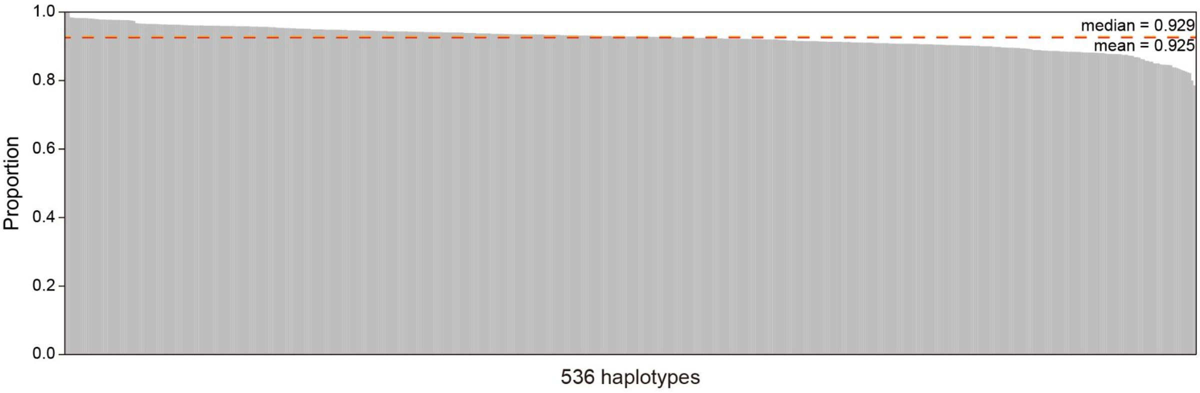


**Supplementary Fig. 38 | Proportion of PAV-based complex variant calls located in SCRs per haplotype.** For each haplotype, the proportion of complex structural variants located within SCRs is shown. Complex structural variants are defined as those not arising from a single insertion, deletion, or inversion (Logsdon et al. 2025). The proportion was calculated as the number of complex variants overlapping SCRs divided by the total number of complex variants for each haplotype. Haplotypes are ordered from the highest to the lowest proportion.

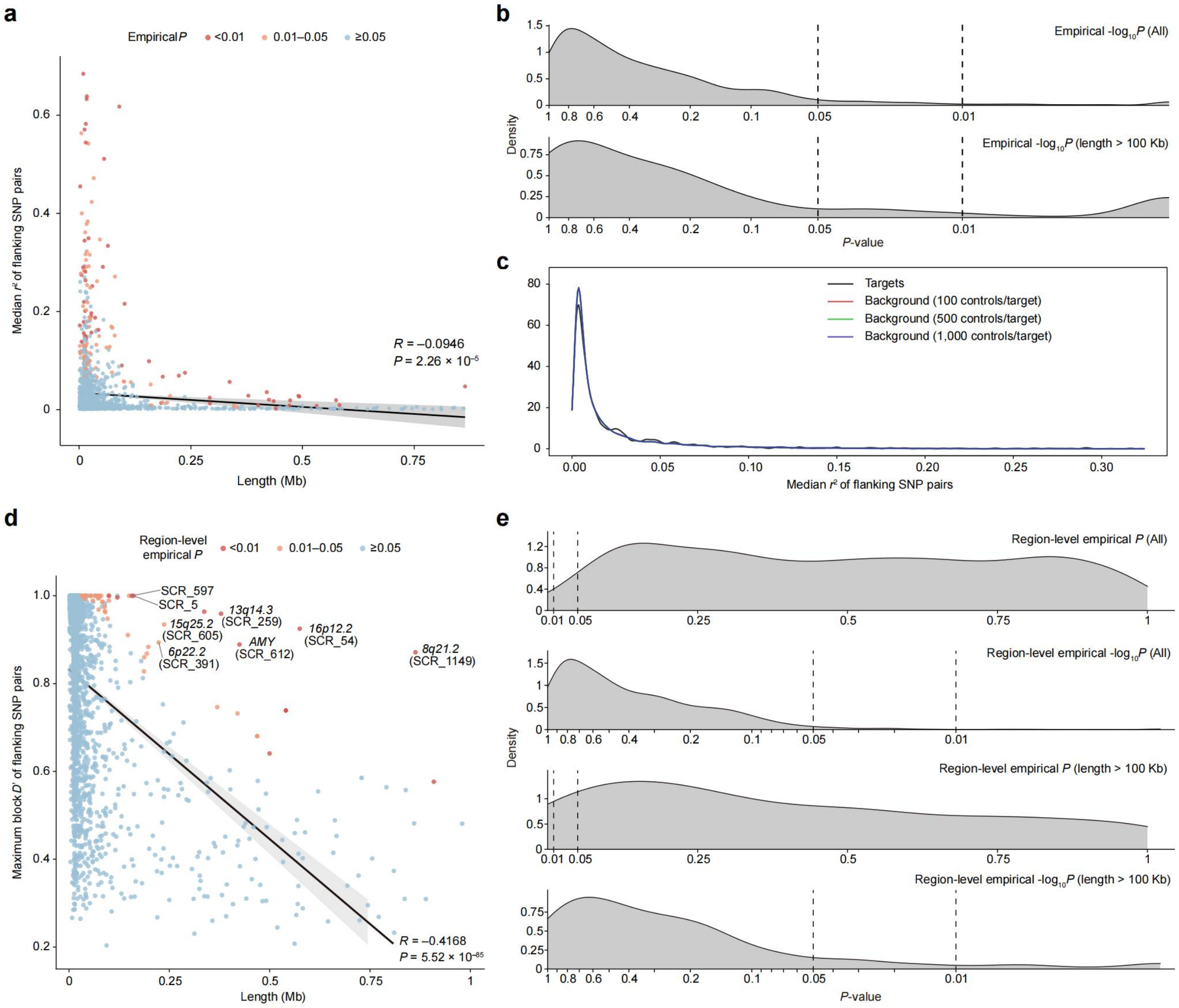


**Supplementary Fig. 39 | Flanking LD of SCRs. a,** Relationship between flanking LD and SCR length. Point colors indicate empirical $P$ values, calculated by comparing the observed median $r^2$ against the corresponding median from 1,000 randomly sampled easy regions. The black line represents the fitted linear regression, with the shaded area indicating the 95% confidence interval. Pearson's correlation coefficient (R) and the associated $P$ value are shown. **b**, Distributions of region-level empirical $P$ values for SCRs. From top to bottom, the panels show log-transformed empirical $P$ values for all SCRs, their log-transformed values, empirical $P$ values for SCRs >100 kb. **c**, The distribution of SCR median $r^2$ versus the corresponding background regions. **d,** Relationship between flanking LD and SCR length measured as the maximum multiallelic $D'$ between pairs of 2.5-kb blocks on opposite flanks (20 blocks per flank). Point colors indicate region-level empirical $P$ values, calculated by comparing the observed maximum $D'$ against the corresponding maxima from 1,000 randomly sampled simple regions. **e**, Distributions of region-level empirical $P$ values for SCRs. From top to bottom, the panels show empirical $P$ values for all SCRs, their log-transformed values, empirical $P$ values for SCRs >100 kb and their log-transformed values.

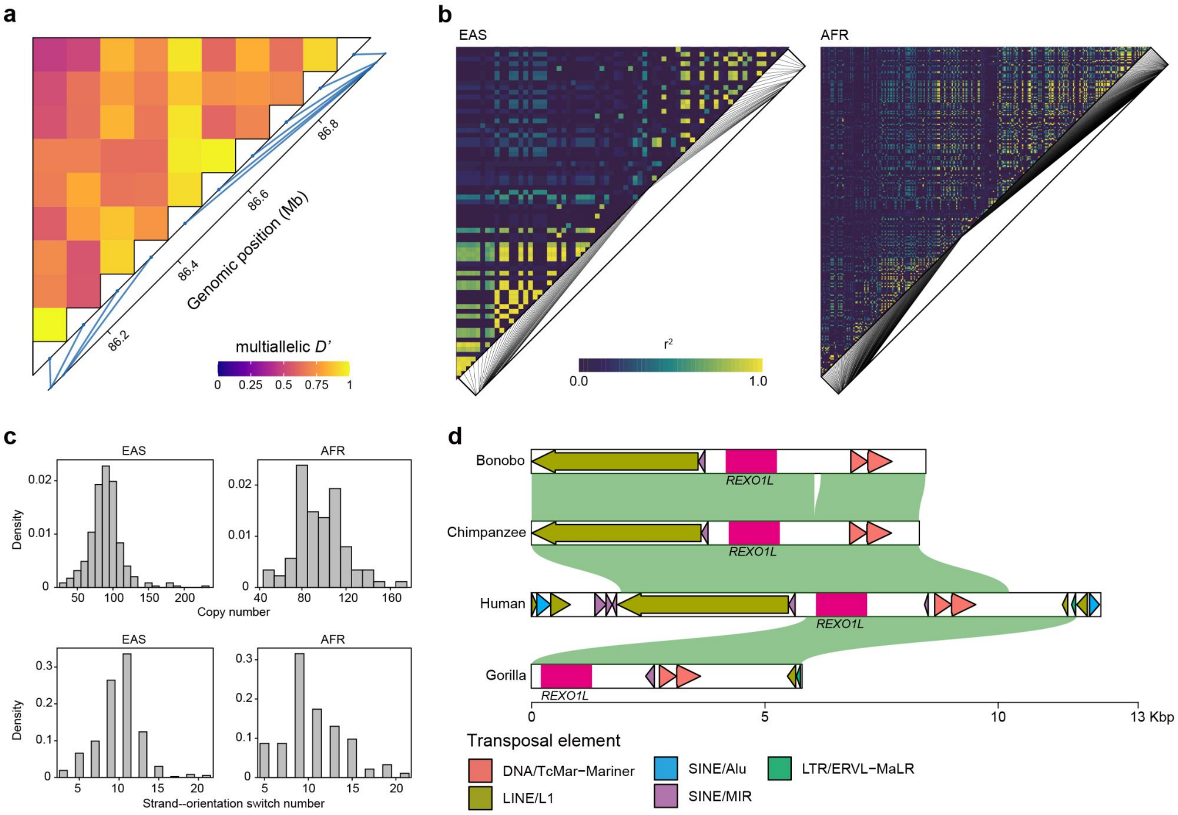


**Supplementary Fig. 40 | LD pattern, variation and repeat unit evolution of the 8q21.2 VNTR array.** **a,** Heatmap of multiallelic Lewontin’s $D'$ between pairs of 2.5-kb blocks flanking the 8q21.2 VNTR array. **b,** SNP-based LD heatmaps of the 100-kb regions flanking the VNTR array in EAS and AFR superpopulations. **c,** Copy number variation and frequency of strand-orientation switches within the VNTR in the two populations. **d,** Cross-species alignment of the VNTR repeat unit in human, gorilla, bonobo and chimpanzee.

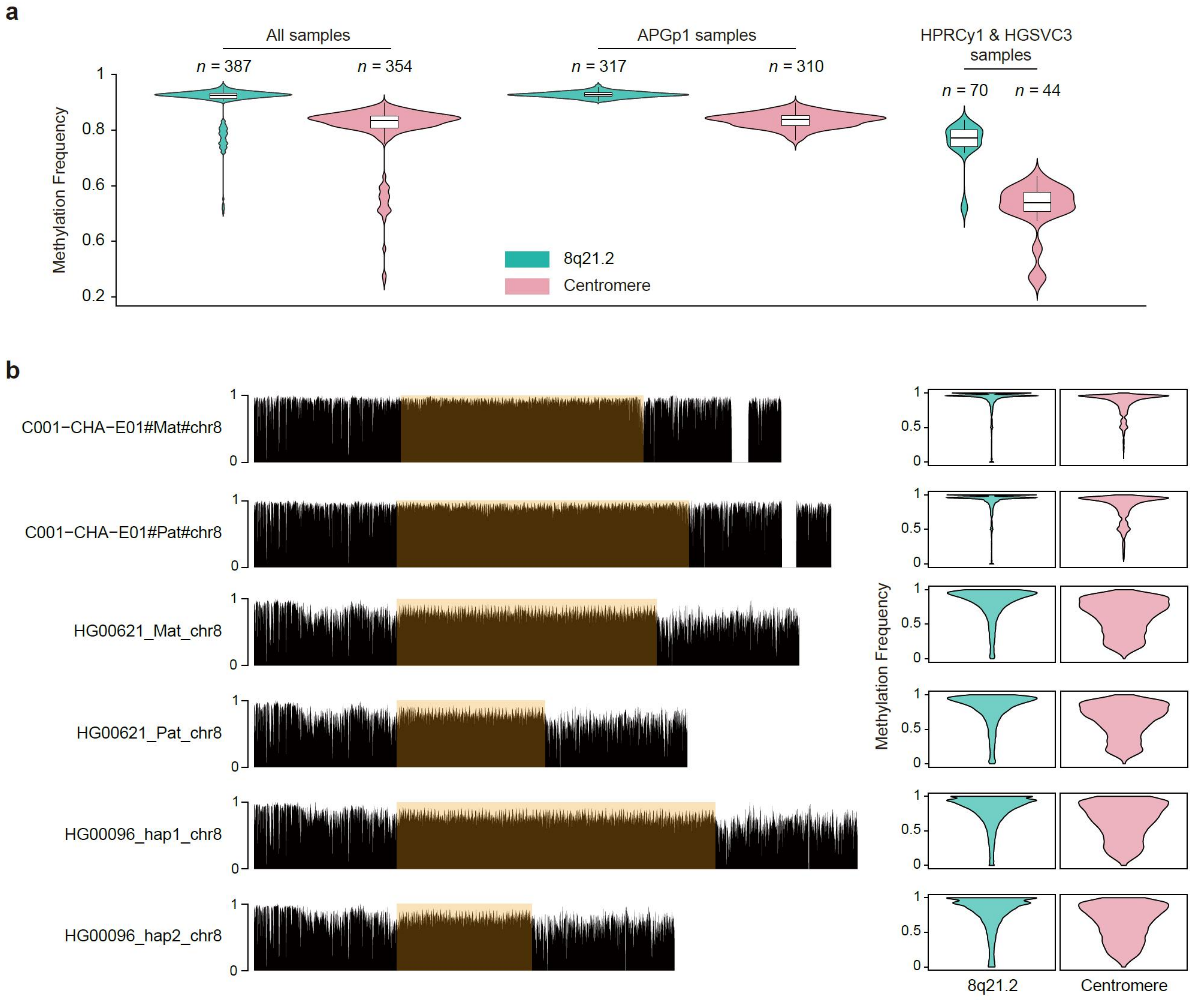


**Supplementary Fig. 41 | CpG methylation patterns at the 8q21.2 VNTR array. a,** Comparison of mean CpG methylation frequencies between the 8q21.2 VNTR array and non-centromere dip regions of active higher-order repeat arrays on chromosome 8. The two leftmost violin plots show the distributions across all samples, whereas the four rightmost plots show the corresponding distributions stratified by dataset (APGp1 versus HPRCy1 and HGSVC3). CpG methylation frequencies were estimated from PacBio HiFi sequencing data generated from peripheral blood for APGp1 and Oxford Nanopore Technologies sequencing data generated from lymphoblastoid cell lines for HPRCy1 and HGSVC3. **b,** Haplotype-resolved CpG methylation profiles of three representative individuals: C001-CHA-E01 (APGp1), HG00621 (HPRCy1) and HG00096 (HGSVC3). For each haplotype, the left panel shows CpG methylation frequencies across the 8q21.2 VNTR array and its 500-kb flanking regions on either side, whereas the right panel compares the distributions of CpG methylation frequencies between the chromosome 8 centromere and the 8q21.2 VNTR array using violin plots.

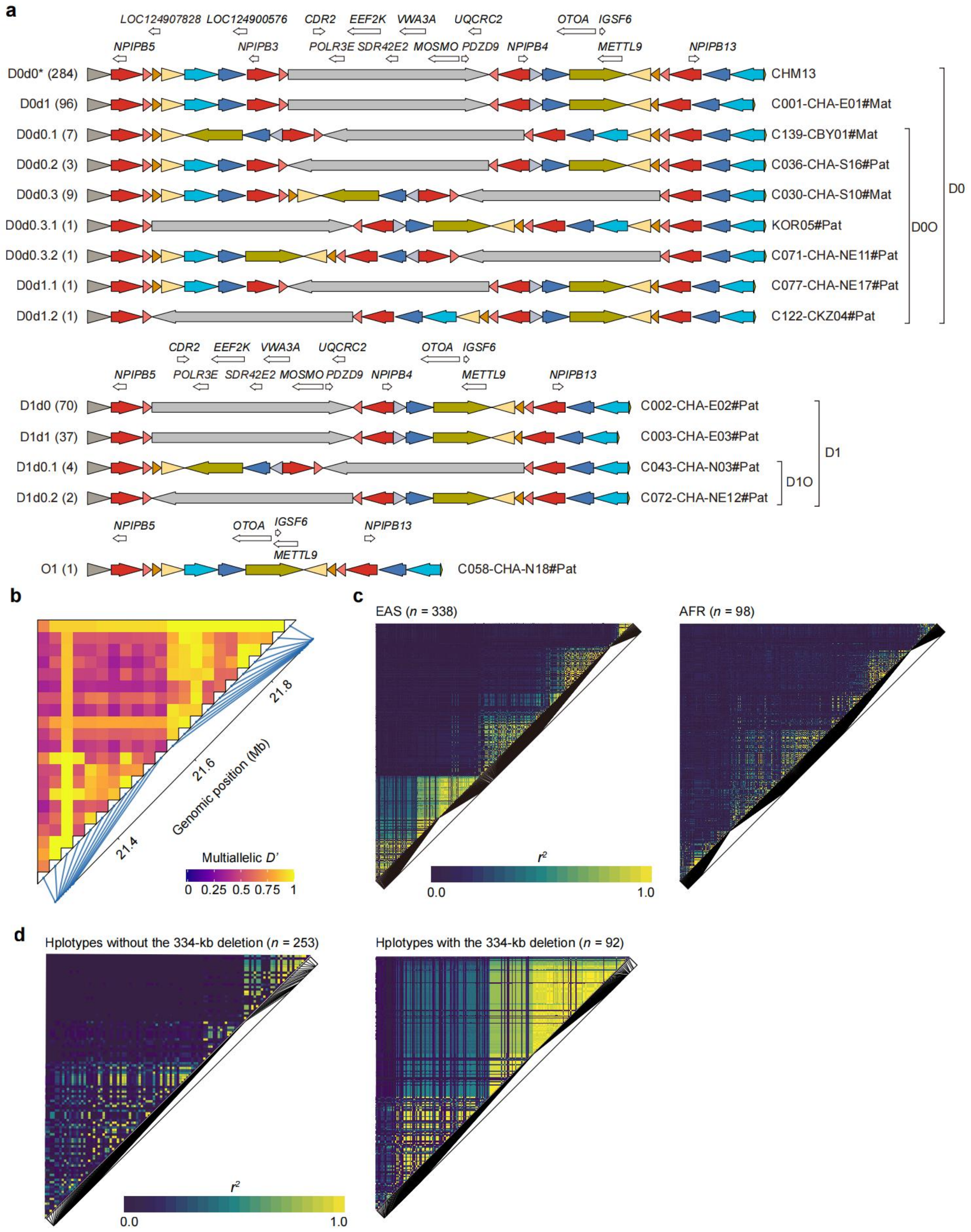


**Supplementary Fig. 42 | LD pattern and structural haplotypes of the 16p12.2 structural polymorphism region. a,** Fourteen structural haplotypes identified from 519 gapless assemblies. The T2T-CHM13 haplotype is marked with an asterisk. Filled arrows denote homolog sequences, and distinct combinations of the arrows define each structural haplotype. Genes are shown as open arrows above the corresponding haplotype structures for three representative haplotypes (D0d0, D1d0, and

O1). Haplotype O1 carries the pathogenic deletion described by Antonacci et al. (2010). **b,** Heatmap of multiallelic Lewontin’s $D'$ between pairs of 2.5-kb blocks flanking the SCR_54. **c,** LD heatmap of SNPs within the structural polymorphism region and its 100-kb flanking regions in EAS and AFR populations. **d,** SNP-based LD heatmaps of the 100-kb regions flanking the of the SCR_54, shown for EAS haplotypes without and with the 334-kb deletion, separately.

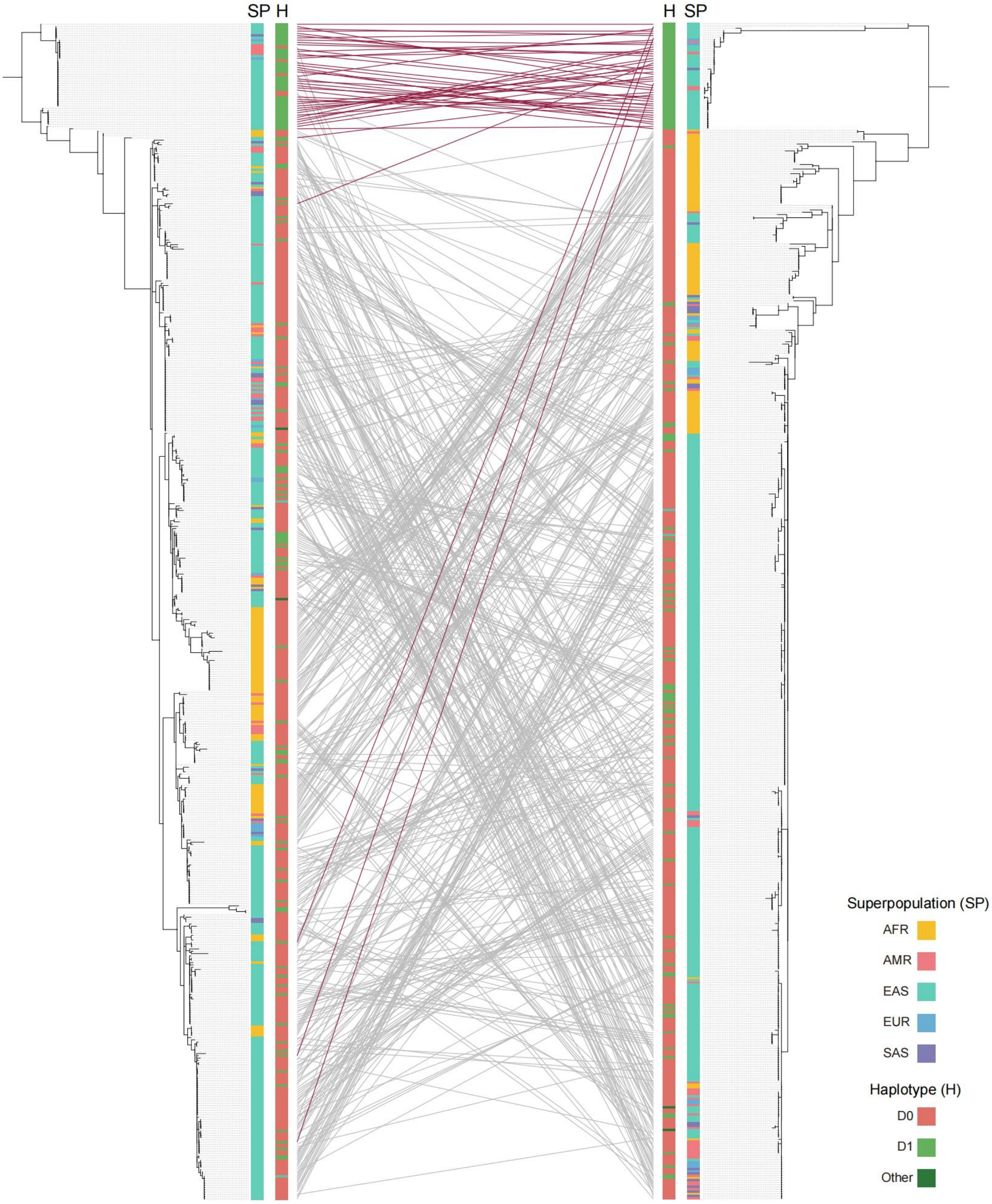


**Supplementary Fig. 43 | Phylogeny relation of the flanking regions of SCR54 in the chromosome 16p12.2 structural polymorphism region**. Maximum-likelihood phylogenetic trees of the left and right flanking regions are annotated by population and haplotype. Haplotypes segregate into two distinct clades with nearly identical topology between the trees, indicating limited recombination between the clades. Notably, one clade predominantly comprises haplotypes carrying the 334-kb deletion, whereas the other mainly consists of haplotypes lacking this deletion, suggesting that recombination is suppressed in heterozygous individuals.

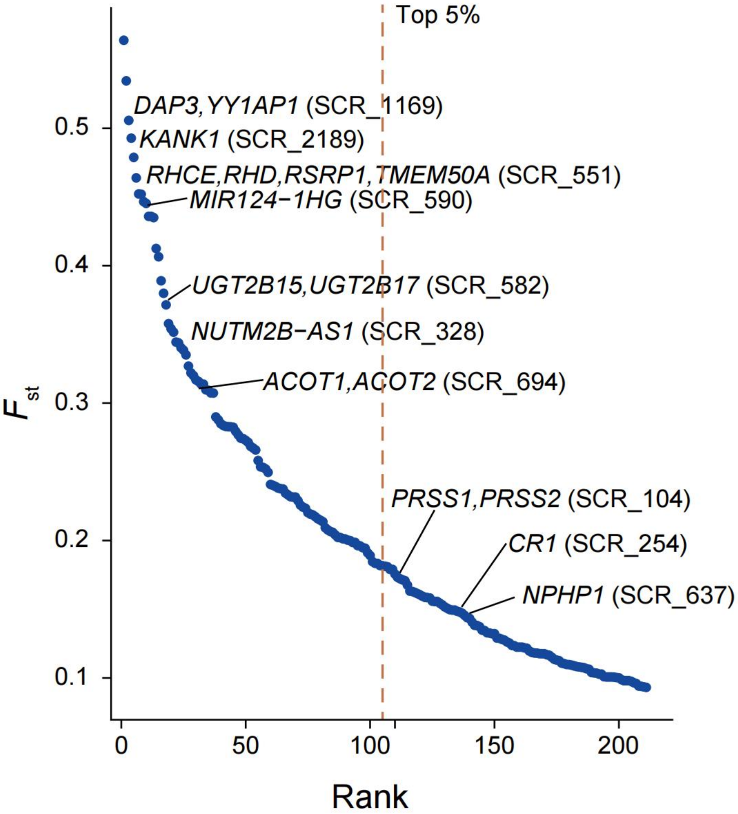


**Supplementary Fig. 44 | SCRs with the highest 10% of $F_{st}$ values.** Rank plot of SCRs with region-level $F_{st}$ values in the top 10%. The dashed line marks the threshold for the top 5%.

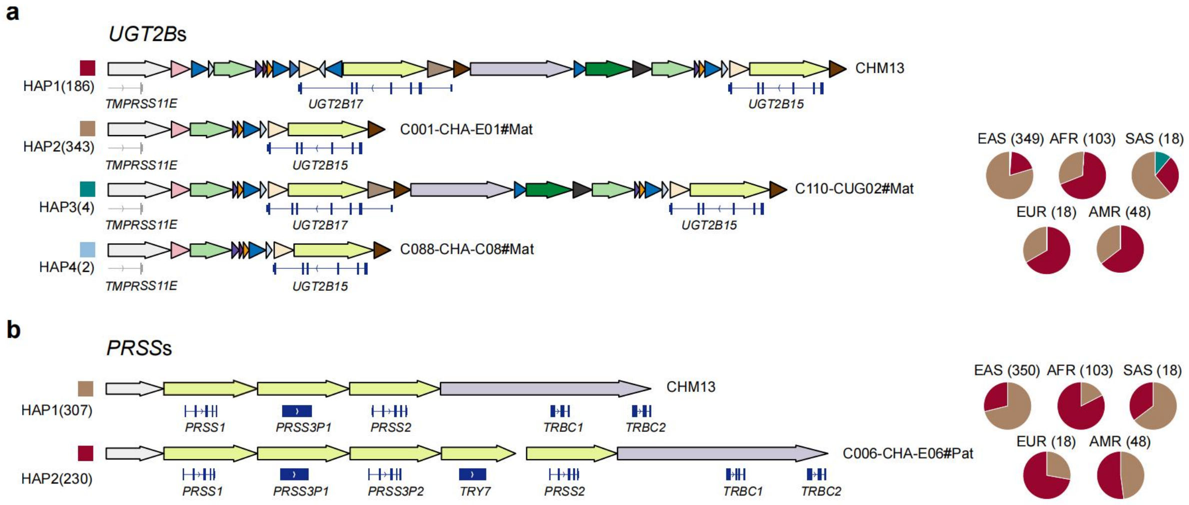


**Supplementary Fig. 45 | The haplotype structure and corresponding frequency distribution of *UGT2B*s and *PRSS*s loci.** For each gene locus, structural haplotypes are represented by a combination of the filled arrows, and genes are labeled with open arrows beneath the corresponding haplotype structures. Superpopulation labels and the corresponding numbers of haplotypes are indicated.

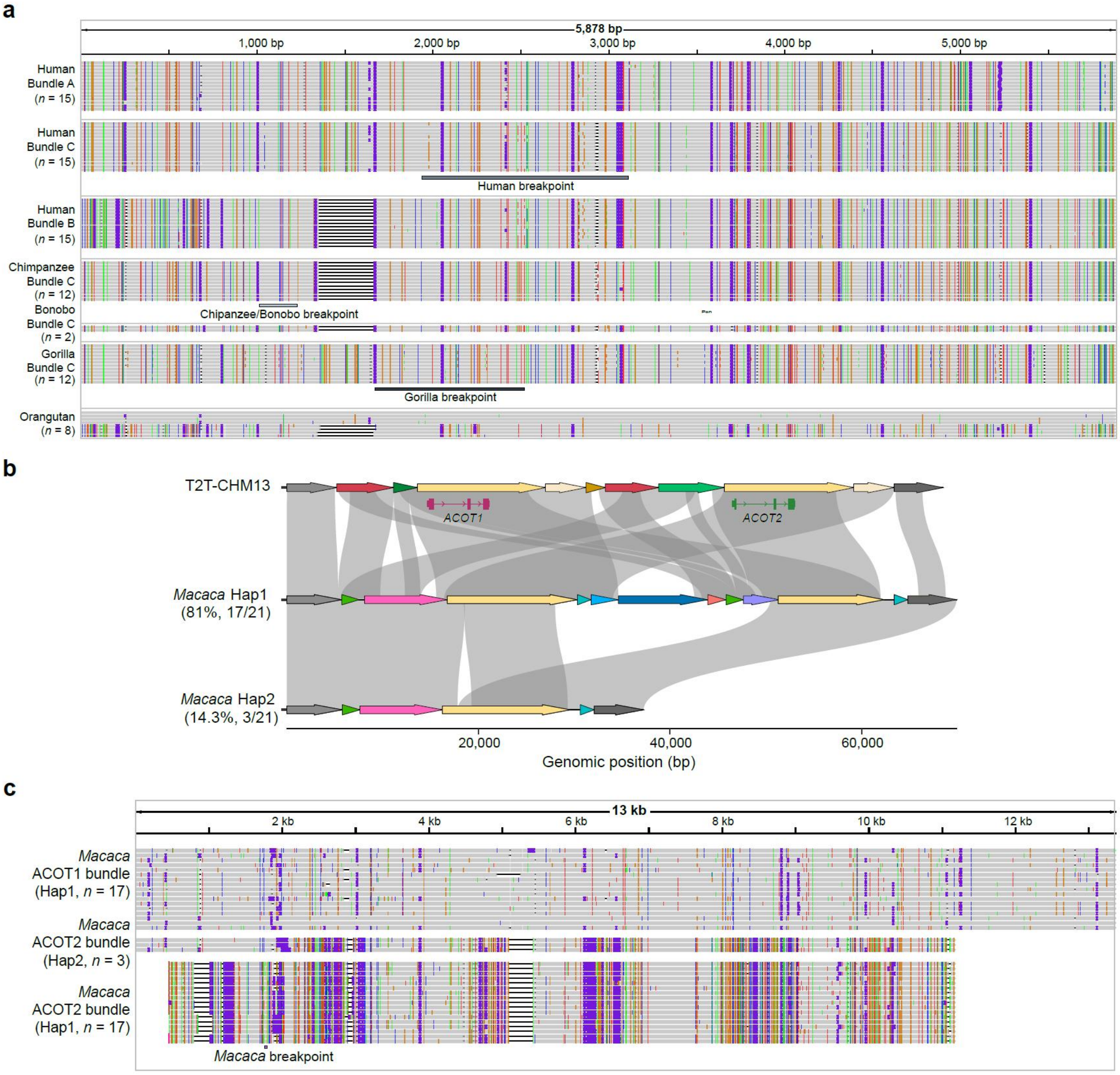


**Supplementary Fig. 46 | Deletion breakpoints at the *ACOT1/2* loci across species. a,** Comparison of deletion breakpoints across species.IGV screenshots show alignments of the red bundle sequences from each species to the corresponding Sumatran orangutan sequences, which represent the ancestral state. Sample sizes ($n$) are indicated beside each track, and inferred breakpoint intervals are marked below the corresponding alignments. **b,** Alignments of two macaque structural haplotypes (Hap1 and Hap2) and the human T2T-CHM13 haplotype at the *ACOT1/2* loci. The macaque dataset comprises 10 individuals from Zhang et al. (2025), including five crab-eating macaques and five rhesus macaques. **c,** Sequence alignments showing the inferred breakpoint associated with *ACOT1* copy loss in macaque Hap2. The *ACOT1* bundle from genome assembly GCA_037993035.2 was used as the reference sequence. The number of aligned bundle sequences ($n$) is indicated beside each track, and the inferred breakpoint is marked below the alignments.

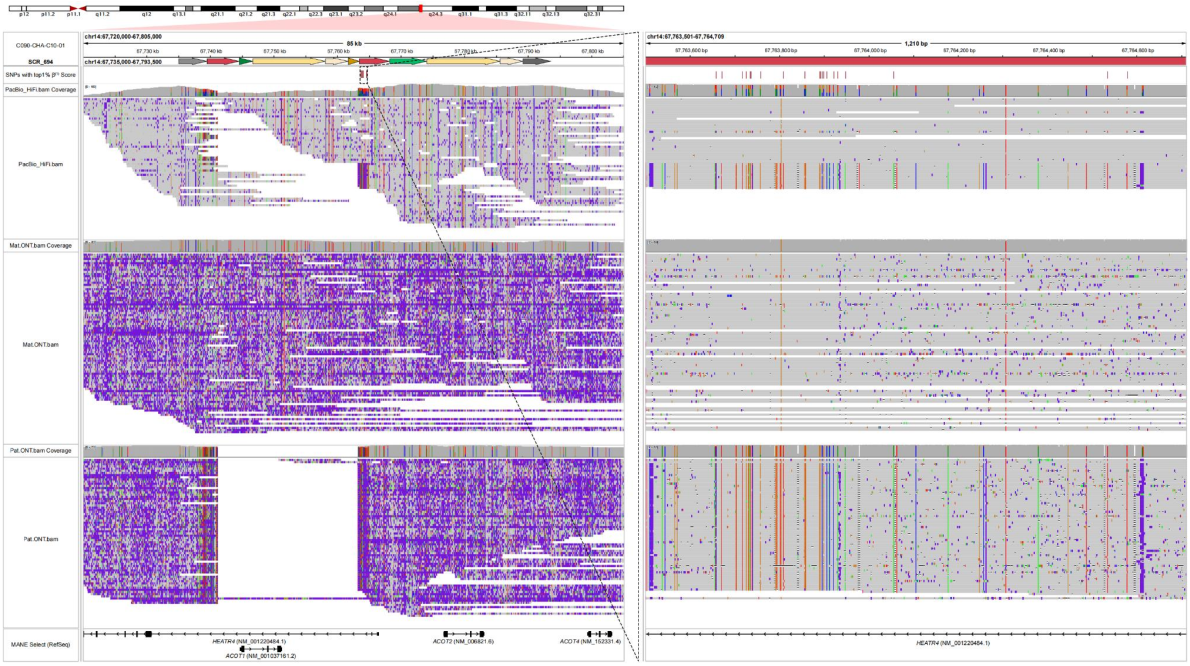


**Supplementary Fig. 47 | Read-based validation of SNPs associated with the *ACOT1*-deletion haplotype (Hap1).** IGV visualization of PacBio HiFi and haplotype-resolved parental Oxford Nanopore Technologies (ONT) read alignments against T2T-CHM13v2.0 from individual C090-CHA-C10, who is heterozygous for the structural haplotypes Hap1 and Hap2 at the *ACOT1/2* locus. The left panel shows an 85-kb region encompassing SCR_694, with coverage profiles and read alignments from PacBio HiFi, maternal ONT and paternal ONT sequencing. Paternal ONT alignments reveal the *ACOT1* deletion (Hap1), whereas maternal ONT alignments retain coverage across the corresponding region (Hap2). The right panel provides a magnified view of a 1,210-bp interval adjacent to the deletion, highlighting read-level support for SNPs exhibiting genome-wide top 1% BetaScan scores (red vertical ticks). Colored bases within individual reads indicate nucleotide differences relative to the reference sequence.

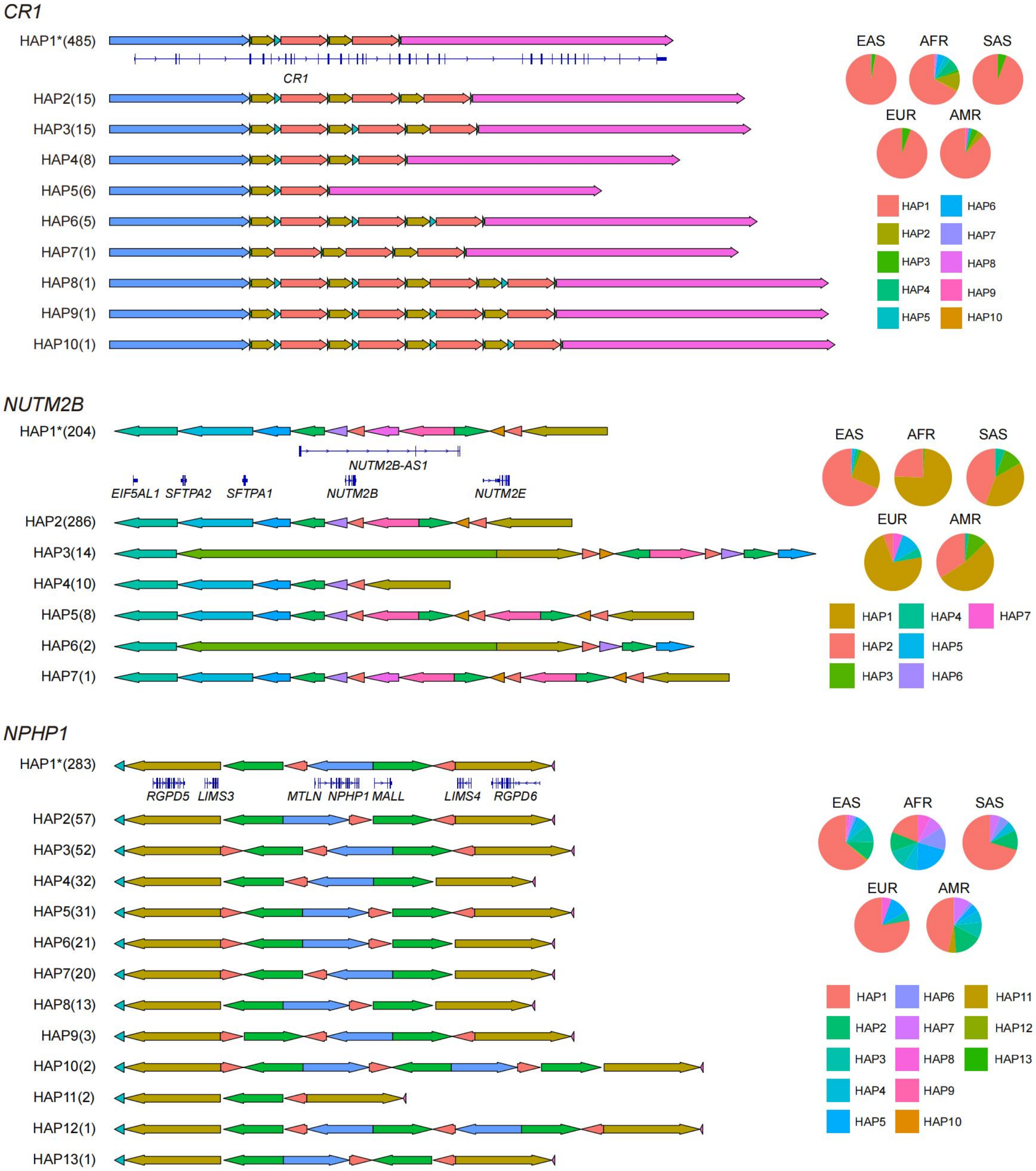


**Supplementary Fig. 48 | Structural haplotypes and corresponding population distributions of *CR1*, *NUTM2B-AS1* and *NPHP1* loci.** For each locus, structural haplotypes are represented by combinations of filled arrows. The T2T-CHM13 haplotype is marked with an asterisk and genes are shown beneath the corresponding structure. Numbers in parentheses indicate haplotype counts.

**a**

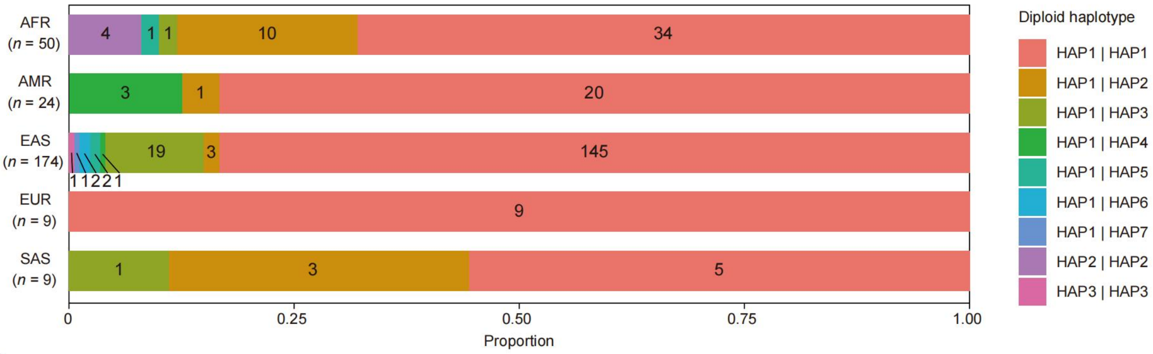


**b**

| Gene | pHaplo | pTriplo |
| --- | --- | --- |
| *HBZ* | 0.52436925 | 0.41879633 |
| *HBQ1* | 0.687657748 | 0.107078836 |
| *HBM* | 0.875854735 | 0.055271345 |
| *HBA2* | 0.501175152 | 0.258634376 |
| *HBA1* | 0.537947435 | 0.237139416 |

**Supplementary Fig. 49 | Structural haplotype frequencies of the α-globin gene cluster in five superpopulations. a,** Diploid allele frequencies of the α-globin gene cluster across five superpopulations. **b,** Dosage sensitivity of genes within the α-globin gene cluster. Gene-level haploinsufficiency (pHaplo) and triplosensitivity (pTriplo) scores (Collins et al. 2022) for genes in the α-globin gene cluster are shown. pHaplo represents the probability that a gene is intolerant to loss of a single copy (haploinsufficiency), whereas pTriplo reflects the probability that increased gene dosage (e.g., duplication) is deleterious (triplosensitivity). Higher scores indicate greater predicted dosage sensitivity.

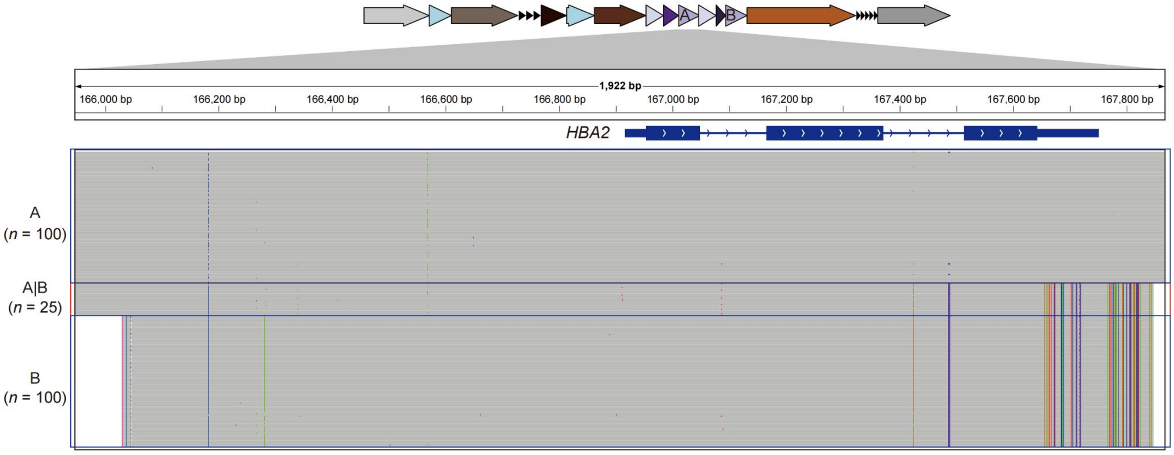


**Supplementary Fig. 50 | Chimeric segments containing *HBA2*/*HBA1* in HAP2 of the α-globin gene cluster loci.** IGV view of the chimeric segment in HAP2 containing *HBA2/HBA1*. A total of 100 A (harbouring *HBA2*) and 100 B (harbouring *HBA1*) were selected: 25 of each derived from HAP2 haplotypes and the remaining 75 of each randomly selected from HAP1 haplotypes. Together with all 25 "A|B" segments from HAP2, these segments (including 100-bp flanking regions) were aligned to the CHM13 *HBA2* locus.

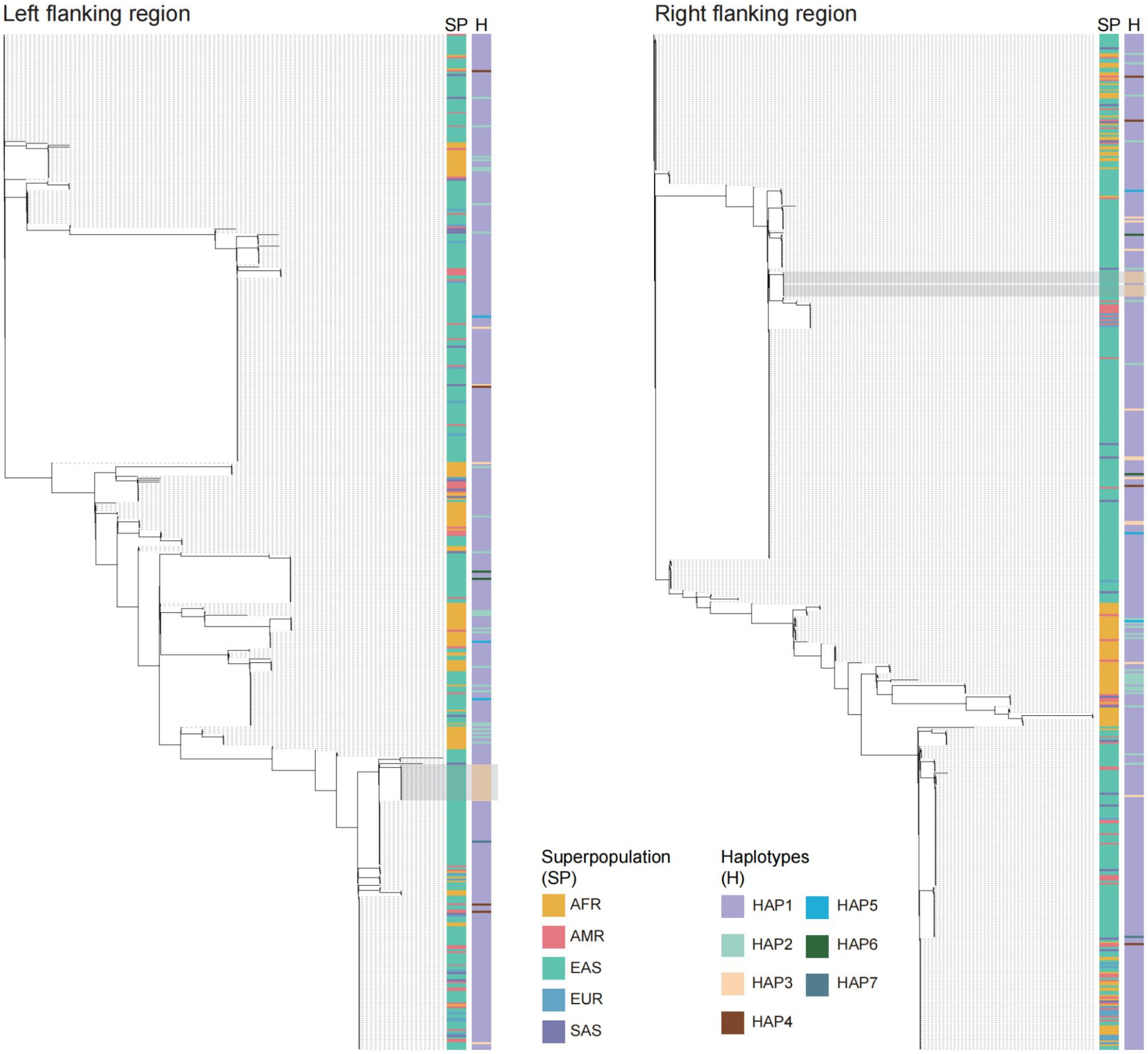


**Supplementary Fig. 51 | The phylogeny of flanking regions of the α-globin gene cluster.** Variants with AF > 0.01 in the 100-kb flanking regions were used to construct maximum-likelihood phylogenetic trees. Gray shading denotes HAP3 haplotypes that cluster together in both trees, suggesting that HAP3 originated from one NAHR event.

### Section 6 (Supplementary Fig. 52−58)

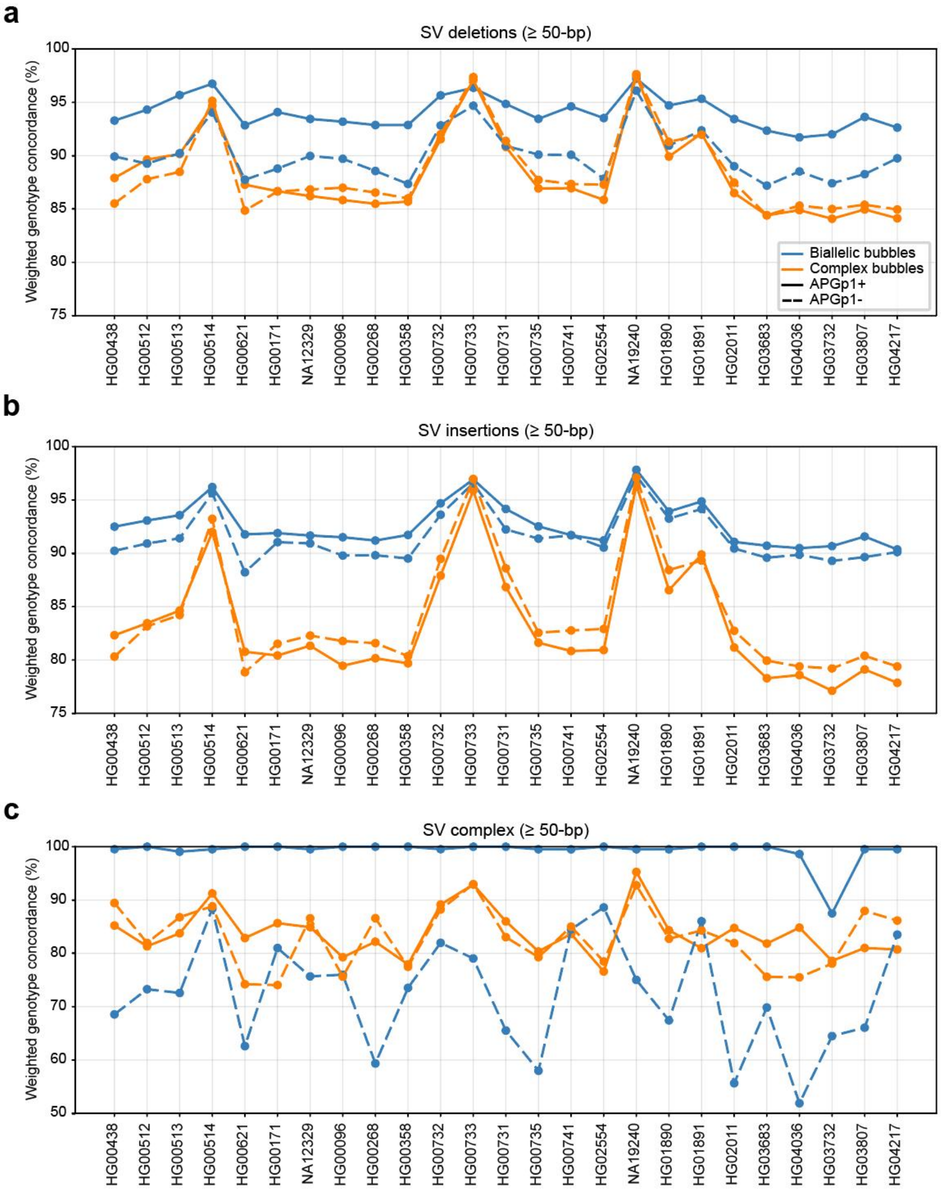


**Supplementary Fig. 52 | Leave-one-out experiment of PanGenie SV genotyping.** The leave-one-out analysis was performed by iteratively excluding each selected sample from the MC-based APGp1+ panel VCF, followed by genotyping it using PanGenie (Ebler et al. 2022). The left-out sample was treated as ground truth for evaluation, and performance was assessed using weighted genotype concordance. Concordance is shown for deletions (**a**), insertions (**b**), and other SVs (**c**), stratified by graph context: biallelic bubble regions (blue) and multiallelic bubble regions (orange). Panel definitions: APGp1+ = HPRCy1 + HGSVC3 + APGp1; APGp1− = HPRCy1 + HGSVC3.

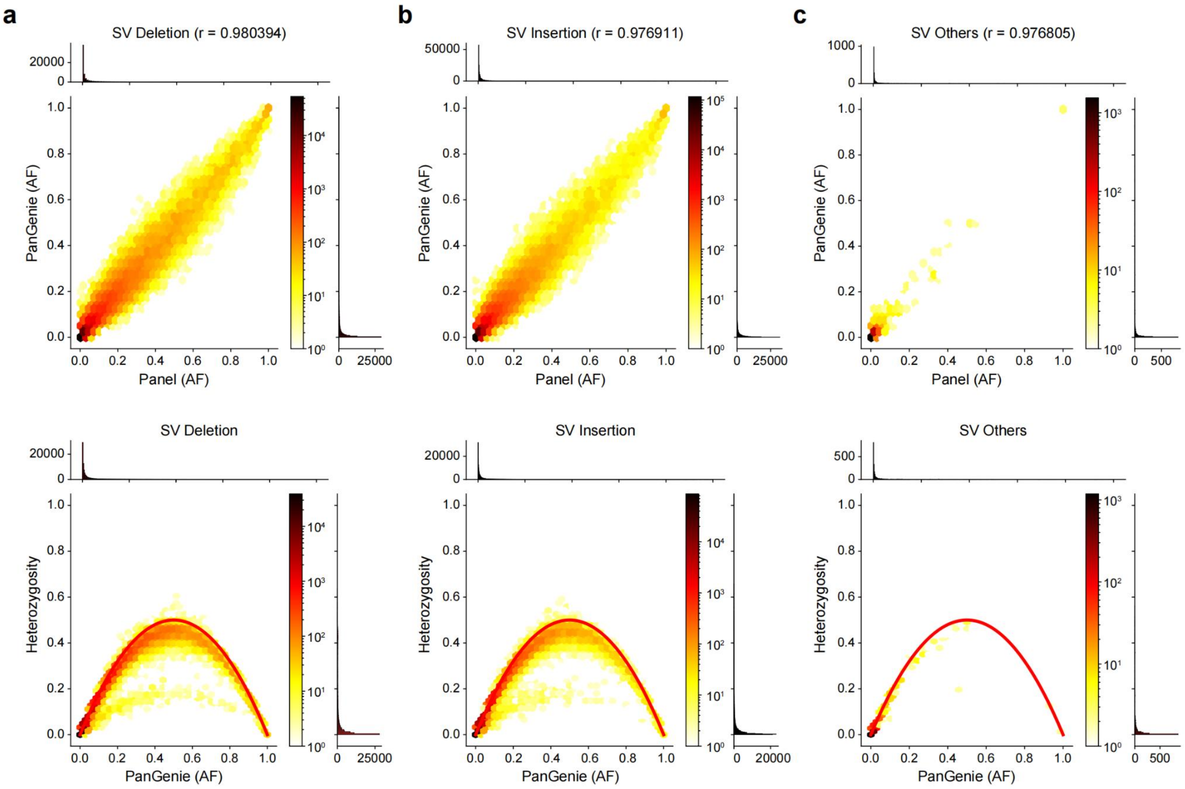


**Supplementary Fig. 53 | Comparison of AFs and Hardy-Weinberg Equilibrium between PanGenie genotypes and panels.** Allele frequencies (AFs) were compared between assembly samples ($n = 538$) in the APGp1+ panel VCF and PanGenie genotypes across 1,273 unrelated samples (449 from 1KGP and 824 from HGDP) for deletions (**a**), insertions (**b**), and other SVs (**c**) (top). For PanGenie genotypes in unrelated samples, heterozygosity and AF were evaluated (bottom) to assess consistency with the Hardy–Weinberg equilibrium.

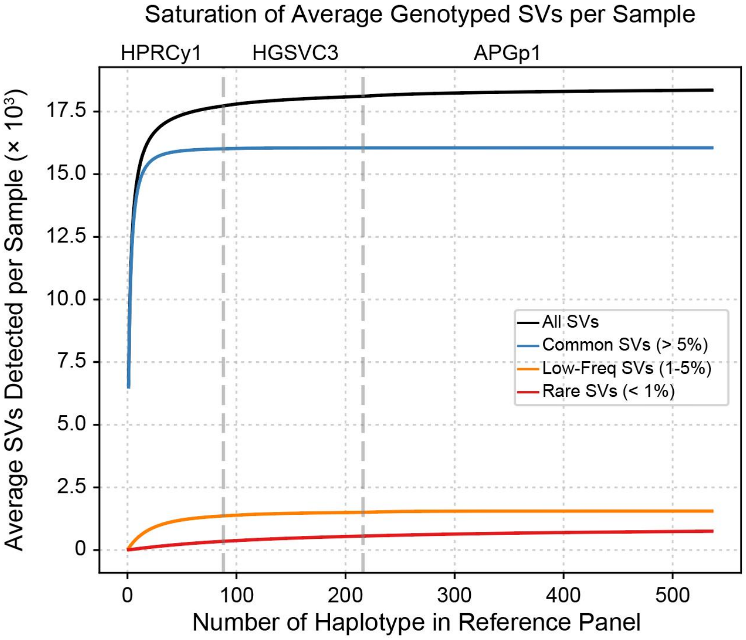


**Supplementary Fig. 54 | Growth curve of average SVs detected per sample.** The accumulation of the average number of SVs detected per individual is shown following the sequential inclusion of HGSVC3 and APGp1 samples, stratified by allele frequency.

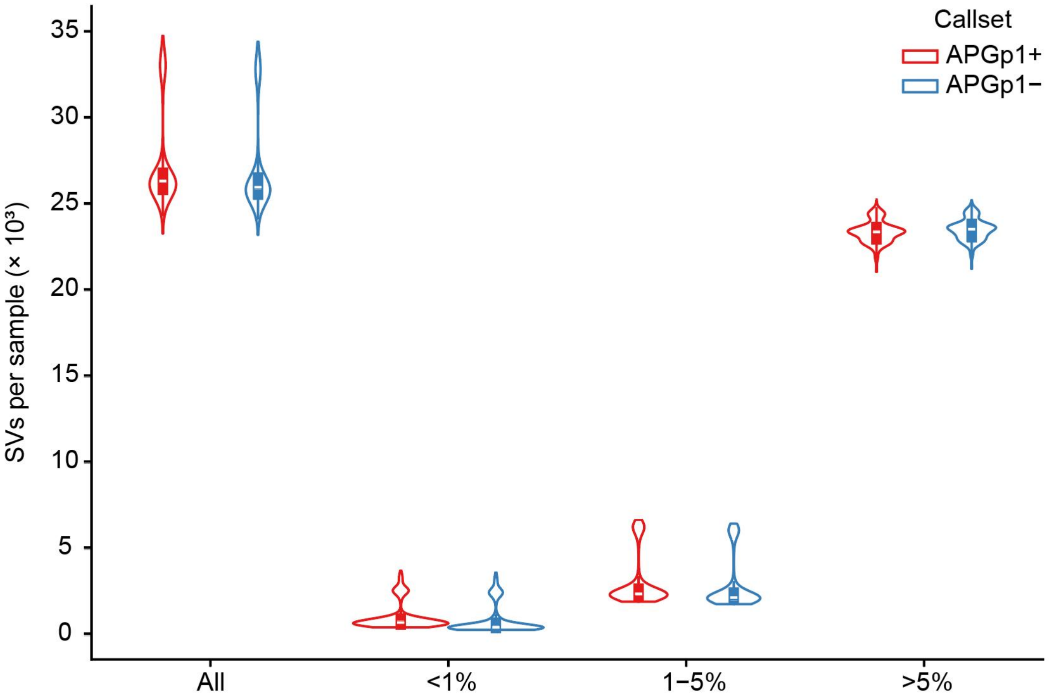


**Supplementary Fig. 55 | Comparison of SV counts genotyped by PanGenie using APGp1+ and APGp1− panels, stratified by allele frequency.** The number of SV alleles per sample is shown for each selected 1kGP + HGDP sample ($n = 1,273$) across callsets. The filtered genotyped set generated in this study (APGp1+, red) is compared with the HPRCy1+HGSVC3 genotyped set (APGp1−, blue). Violin plots display the distribution of SV allele counts; boxes indicate the interquartile range, white dots denote medians, and black lines mark the minima and maxima.

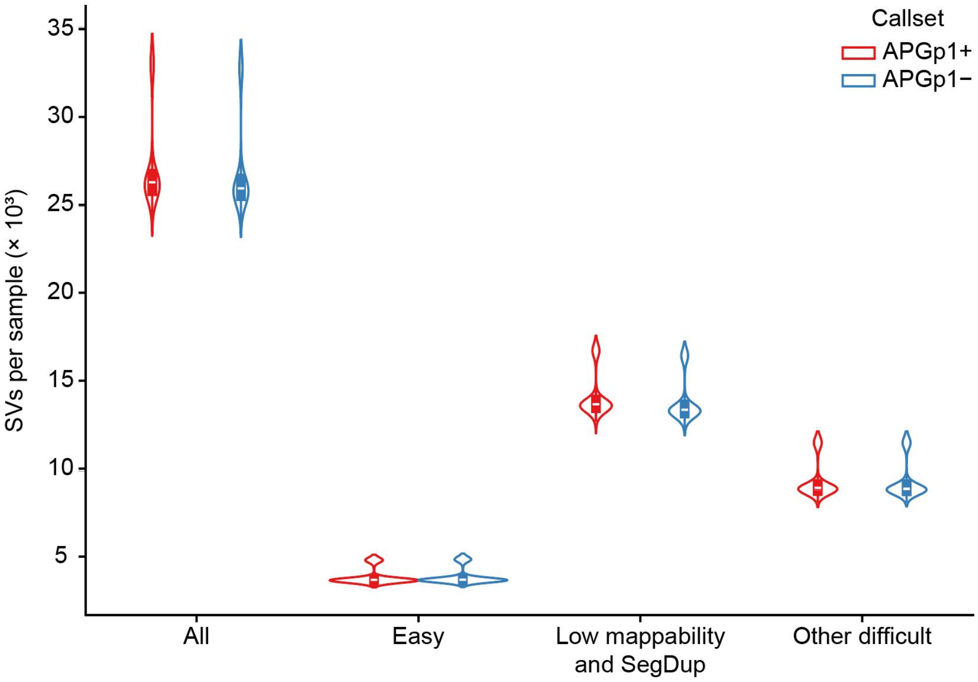


**Supplementary Fig. 56 | Comparison of SV counts genotyped by PanGenie in GIAB-defined regions.** The number of SV alleles per sample is shown for each selected 1kGP + HGDP sample ($n = 1{,}273$) across callsets. The filtered genotyped set generated in this study (APGp1+, red) is compared with the HPRCy1+HGSVC3 genotyped set (APGp1−, blue) within GIAB-defined regions. Violin plots display the distribution of SV allele counts; boxes indicate the interquartile range, white dots denote medians, and black lines mark the minima and maxima.

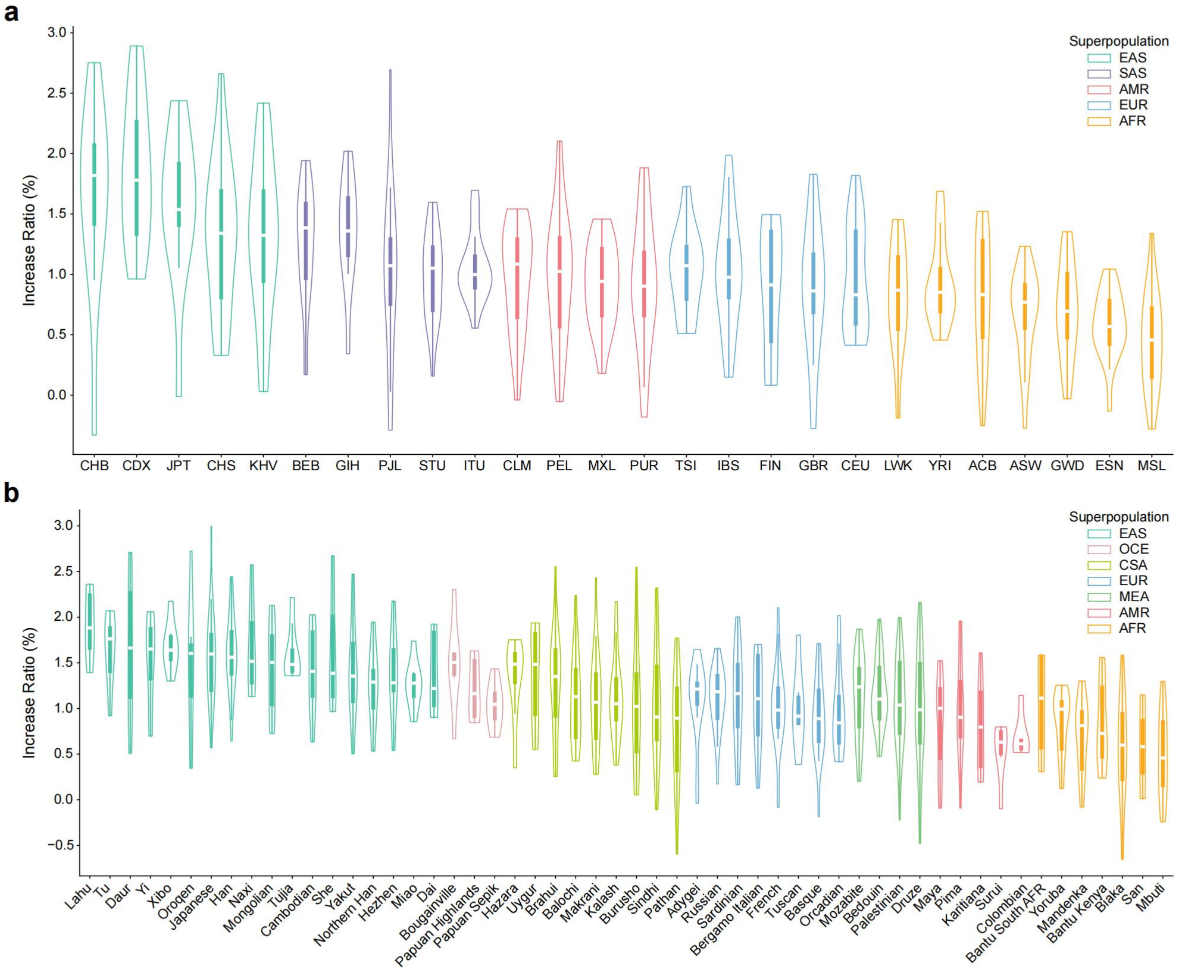


**Supplementary Fig. 57 | Improvement in SV discovery across populations using PanGenie with the APGp1+ panel relative to the APGp1− panel.** The relative increase in the number of SVs per individual is shown for 1kGP ($n = 449$) (**a**) and HGDP ($n = 824$) (**b**) cohorts. Samples are ordered by the median increase ratio within each superpopulation and population. Abbreviations and (super)population labels follow those used in the original publications.

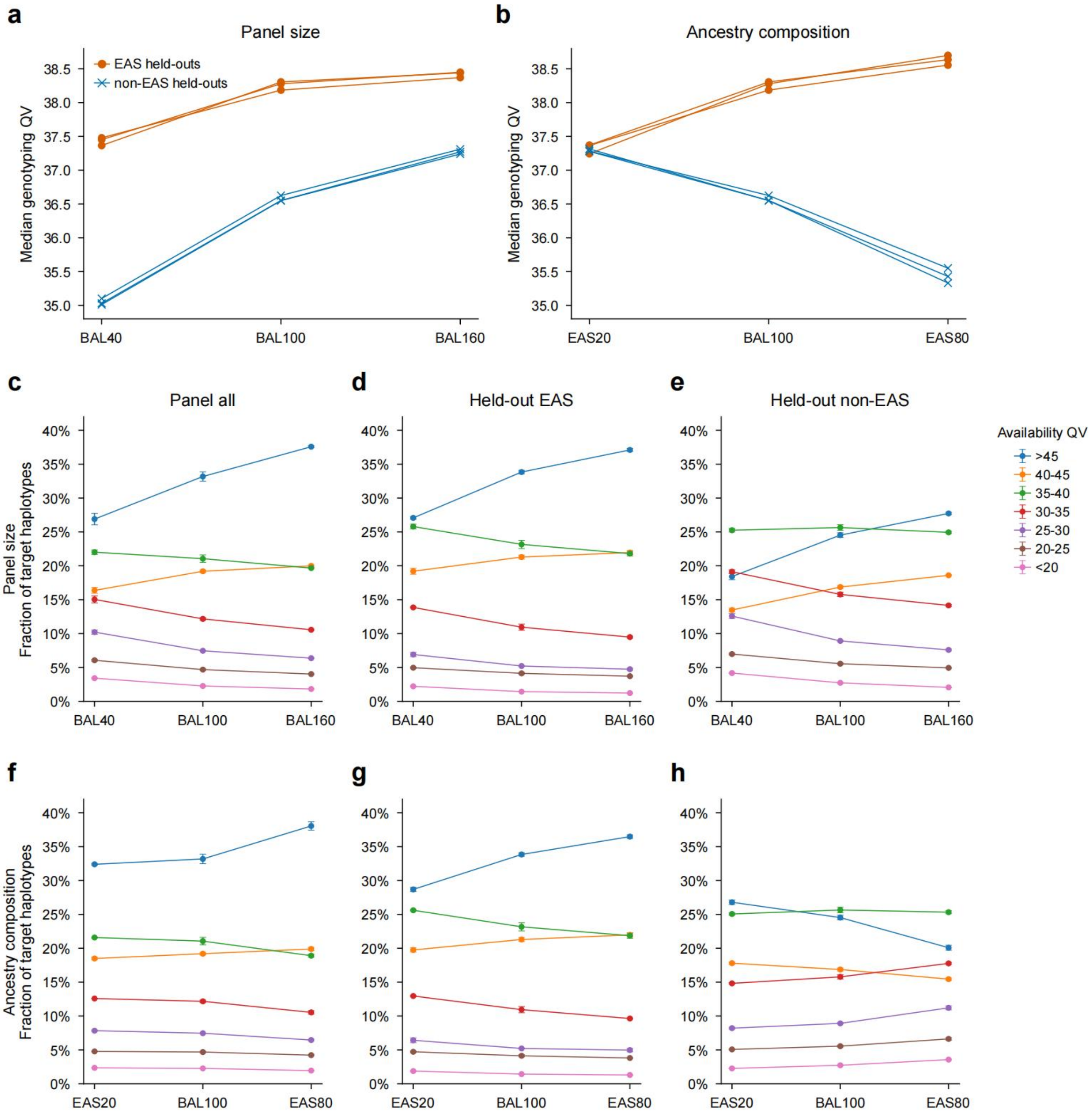


**Supplementary Fig. 58 | Controlled effects of panel size and ancestry composition on Locityper genotyping and haplotype availability. a,b,** Genotyping QV for EAS and non-EAS held-out genomes across the panel-size series (**a**) and ancestry-composition series (**b**). Each line represents one independently subsampled donor-panel replicate. **c–h,** Fractions of target haplotypes within each availability-QV interval across the panel-size series (**c–e**) and ancestry-composition series (**f–h**), shown for all panel haplotypes (**c,f**), held-out EAS haplotypes (**d,g**) and held-out non-EAS haplotypes (**e,h**). Points and bars show mean ± s.d. across three donor-panel replicates. Comparisons involving all panel haplotypes are descriptive because the target haplotype set varies with panel composition; controlled inference is based on the held-out genomes.

**a**

| Chr | Coordinate (CHM13v2.0) | No. Clades | Clade size | Test 1 | Test 2 | Overlapping SCRs |
|---|---|---|---|---|---|---|
| chr1 | 173,735,974-174,290,288 | 1 | 147 | 16.5 | 13.3 | SCR_1177 |
| chr6 | 32,314,829-32,478,867 | 4 | 62-118 | 15.1-34.0 | 12.9-34.0 | SCR_386, 979 |
| chr11 | 48,315,708-49,271,023 | 1 | 161 | 14.7 | 12.6 | SCR_246, 1065, 1082, 1321 |

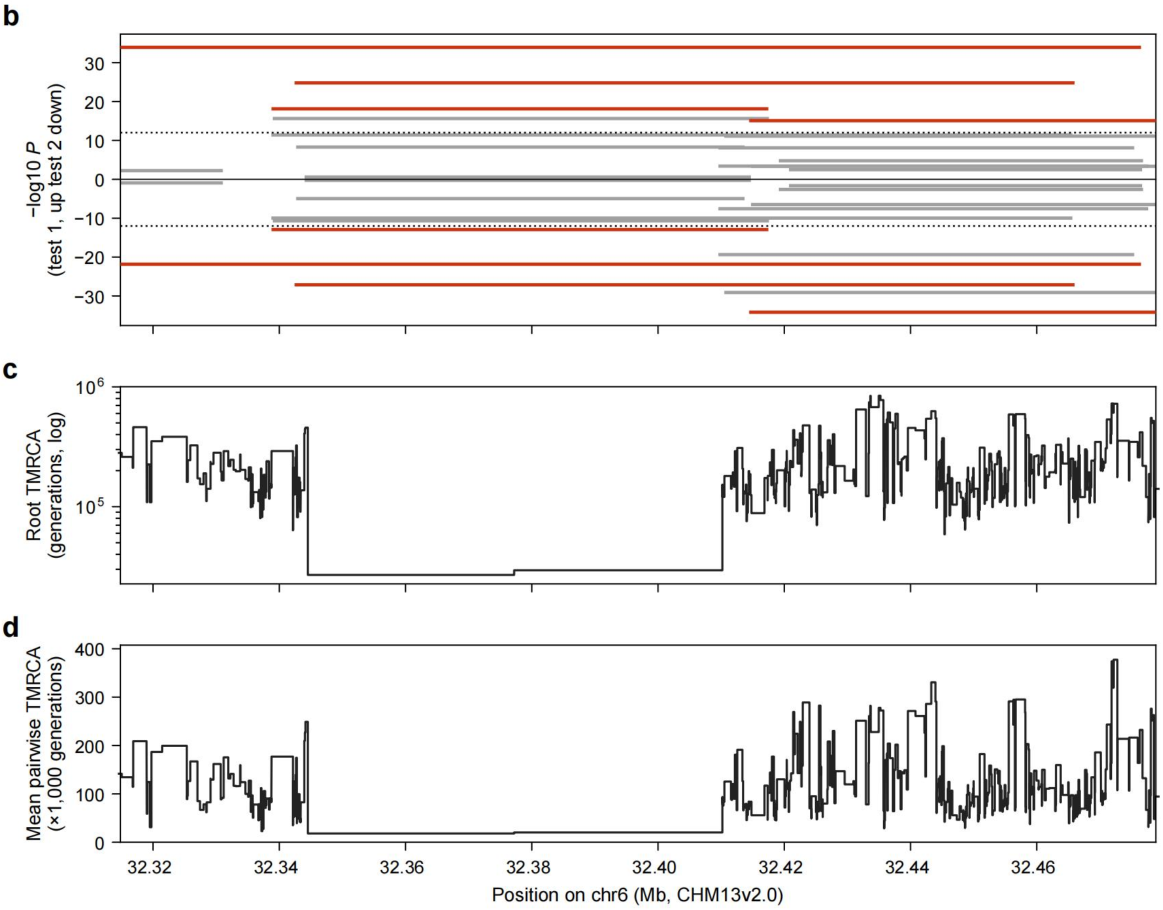


**Supplementary Figure 59 | Significant clades identified by DoLoReS. a,** Summary of genomic regions harboring significant clades identified by DoLoReS. Significance scores for DoLoReS Tests 1 and 2 are reported as $-\log_{10}(P)$. Following the DoLoReS cutoff, significant clades passed the initial filtering criteria and exceeded $-\log_{10}(P) > 12$ in both tests. Region boundaries span the first to last supporting mutations of the significant clades. Clade size is measured in haplotypes. Overlapping SCRs are annotated. **b–d,** DoLoReS signals and local genealogical patterns at the HLA class II locus (chr6: 32.31–32.48 Mb). **b,** Fifteen clades passing the filtering criteria, each spanning the interval between its first and last supporting mutations. Significance scores for Test 1 and Test 2 are plotted above and below zero, respectively. The four clades exceeding the significance threshold in both tests are highlighted in red, with the remaining clades shown in gray. Dotted lines indicate the significance thresholds. **c, d,** Root TMRCA and mean pairwise TMRCA of each local tree, respectively, expressed in generations.

### Supplementary Reference


Adrion JR, Cole CB, Dukler N, Galloway JG, Gladstein AL, Gower G, Kyriazis CC, Ragsdale AP, Tsambos G, Baumdicker F, et al. 2020. A community-maintained standard library of population genetic models eds. G. Coop, P.J. Wittkopp, J. Novembre, A. Sethuraman, and S. Mathieson. *eLife* **9**: e54967.

Alleva B, Brick K, Pratto F, Huang M, Camerini-Otero RD. 2021. Cataloging Human PRDM9 Allelic Variation Using Long-Read Sequencing Reveals PRDM9 Population Specificity and Two Distinct Groupings of Related Alleles. *Front Cell Dev Biol* **9**. https://www.frontiersin.org/journals/cell-and-developmental-biology/articles/10.3389/fcell.2021.675286/full (Accessed June 27, 2025).

Antonacci F, Kidd JM, Marques-Bonet T, Teague B, Ventura M, Girirajan S, Alkan C, Campbell CD, Vives L, Malig M, et al. 2010. A large and complex structural polymorphism at 16p12.1 underlies microdeletion disease risk. *Nat Genet* **42**: 745–750.

Auwera GAV der, Carneiro MO, Hartl C, Poplin R, Angel G del, Levy-Moonshine A, Jordan T, Shakir K, Roazen D, Thibault J, et al. 2013. From FastQ Data to High-Confidence Variant Calls: The Genome Analysis Toolkit Best Practices Pipeline. *Current Protocols in Bioinformatics* **43**: 11.10.1-11.10.33.

Bansal V, Bashir A, Bafna V. 2007. Evidence for large inversion polymorphisms in the human genome from HapMap data. *Genome Res* **17**: 219–230.

Benson G. 1999. Tandem repeats finder: a program to analyze DNA sequences. *Nucleic Acids Res* **27**: 573–580.

Bitarello BD, Brandt DYC, Meyer D, Andrés AM. 2023. Inferring Balancing Selection From Genome-Scale Data. *Genome Biology and Evolution* **15**: evad032.

Carss K, Halldorsson BV, Hou L, Liu J, Wheeler E, Lo Y, Kundu K, Huang Z, Lacey B, Dhindsa RS, et al. 2025. Whole-genome sequencing of 490,640 UK Biobank participants. *Nature* 1–10.

Chen S, Zhou Y, Chen Y, Gu J. 2018. fastp: an ultra-fast all-in-one FASTQ preprocessor. *Bioinformatics* **34**: i884–i890.

Chen X, Schulz-Trieglaff O, Shaw R, Barnes B, Schlesinger F, Källberg M, Cox AJ, Kruglyak S, Saunders CT. 2016. Manta: rapid detection of structural variants and indels for germline and cancer sequencing applications. *Bioinformatics* **32**: 1220–1222.

Collins RL, Glessner JT, Porcu E, Lepamets M, Brandon R, Lauricella C, Han L, Morley T, Niestroj L-M, Ulirsch J, et al. 2022. A cross-disorder dosage sensitivity map of the human genome. *Cell* **185**: 3041-3055.e25.

Danecek P, Bonfield JK, Liddle J, Marshall J, Ohan V, Pollard MO, Whitwham A, Keane T, McCarthy SA, Davies RM, et al. 2021. Twelve years of SAMtools and BCFtools. *GigaScience* **10**: giab008.

DeHaas D, Wei X. 2025. IGD: a simple, efficient genotype data format. *Bioinformatics Advances* **5**: vbaf205.

Deng Y, Nielsen R, Song YS. 2025. Robust and accurate Bayesian inference of genome-wide genealogies for hundreds of genomes. *Nat Genet* **57**: 2124–2135.

Dwarshuis N, Kalra D, McDaniel J, Sanio P, Alvarez Jerez P, Jadhav B, Huang W (Eddy), Mondal R, Busby B, Olson ND, et al. 2024. The GIAB genomic stratifications resource for human reference genomes. *Nat Commun* **15**: 9029.

Ebler J, Ebert P, Clarke WE, Rausch T, Audano PA, Houwaart T, Mao Y, Korbel JO, Eichler EE, Zody MC, et al. 2022. Pangenome-based genome inference allows efficient and accurate genotyping across a wide spectrum of variant classes. *Nat Genet* **54**: 518–525.

Edgar RC. 2022. Muscle5: High-accuracy alignment ensembles enable unbiased assessments of sequence homology and phylogeny. *Nat Commun* **13**: 6968.

English AC, Menon VK, Gibbs RA, Metcalf GA, Sedlazeck FJ. 2022. Truvari: refined structural variant comparison preserves allelic diversity. *Genome Biol* **23**: 271.

Fijarczyk A, Babik W. 2015. Detecting balancing selection in genomes: limits and prospects. *Molecular Ecology* **24**: 3529–3545.

Garrison E, Kronenberg ZN, Dawson ET, Pedersen BS, Prins P. 2022. A spectrum of free software tools for processing the VCF variant call format: vcflib, bio-vcf, cyvcf2, hts-nim and slivar. *PLOS Computational Biology* **18**: e1009123.

Gower G, Pope NS, Rodrigues MF, Tittes S, Tran LN, Alam O, Cavassim MIA, Fields PD, Haller BC, Huang X, et al. 2025. Accessible, Realistic Genome Simulation with Selection Using stdpopsim. *Mol Biol Evol* **42**: msaf236.

Grant CE, Bailey TL, Noble WS. 2011. FIMO: scanning for occurrences of a given motif. *Bioinformatics* **27**: 1017–1018.

Griffiths RC, Tavaré S. 1998. The age of a mutation in a general coalescent tree. *Communications in Statistics Stochastic Models* **14**: 273–295.

Haller BC, Ralph PL, Messer PW. 2026. SLiM 5: Eco-evolutionary Simulations Across Multiple Chromosomes and Full Genomes. *Mol Biol Evol* **43**: msaf313.

Hämälä T, Savolainen O. 2019. Genomic Patterns of Local Adaptation under Gene Flow in Arabidopsis lyrata. *Mol Biol Evol* **36**: 2557–2571.

Hudson RR, Slatkin M, Maddison WP. 1992. Estimation of levels of gene flow from DNA sequence data. *Genetics* **132**: 583–589.

Ignatieva A, Favero M, Koskela J, Sant J, Myers SR. 2025. The Length of Haplotype Blocks and Signals of Structural Variation in Reconstructed Genealogies. *Mol Biol Evol* **42**: msaf190.

Jouganous J, Long W, Ragsdale AP, Gravel S. 2017. Inferring the Joint Demographic History of Multiple Populations: Beyond the Diffusion Approximation. *Genetics* **206**: 1549–1567.

Kelleher J, Wong Y, Wohns AW, Fadil C, Albers PK, McVean G. 2019. Inferring whole-genome histories in large population datasets. *Nat Genet* **51**: 1330–1338.

Lalli JL, Bortvin AN, McCoy RC, Werling DM. 2025. A T2T-CHM13 recombination map and globally diverse haplotype reference panel improves phasing and imputation. http://biorxiv.org/lookup/doi/10.1101/2025.02.24.639687 (Accessed May 8, 2025).

Li H. 2013. Aligning sequence reads, clone sequences and assembly contigs with BWA-MEM. http://arxiv.org/abs/1303.3997 (Accessed December 30, 2024).

Li H. 2025. Finding easy regions for short-read variant calling from pangenome data. *Gigascience* **14**: giaf103.

Li H. 2021. New strategies to improve minimap2 alignment accuracy. *Bioinformatics* **37**: 4572–4574.

Logsdon GA, Ebert P, Audano PA, Loftus M, Porubsky D, Ebler J, Yilmaz F, Hallast P, Prodanov T, Yoo D, et al. 2025. Complex genetic variation in nearly complete human genomes. *Nature* 1–12.

Luo Y, Mangan RJ, Weaver S, Zhao SA, Mosti F, Thomas MC, Karra R, Silver DL, Kellis M, Lowe CB. 2026. Intraspecific sequence variation and complete genomes refine the identification of rapidly evolved regions in humans. *Cell Genomics* **6**. https://www.cell.com/cell-genomics/abstract/S2666-979X(26)00225-9 (Accessed November 10, 2026).

Nakamura T, Yamada KD, Tomii K, Katoh K. 2018. Parallelization of MAFFT for large-scale multiple sequence alignments. *Bioinformatics* **34**: 2490–2492.

Persikov AV, Singh M. 2014. De novo prediction of DNA-binding specificities for Cys2His2 zinc finger proteins. *Nucleic Acids Research* **42**: 97–108.

Pope NS, Tallman S, Jeffery B, Robertson D, Wong Y, Karthikeyan S, Ralph PL, Kelleher J. 2026. Tracing the evolutionary histories of ultra-rare variants using variational dating of large ancestral recombination graphs. 2026.01.07.698223. https://www.biorxiv.org/content/10.64898/2026.01.07.698223v1 (Accessed February 22, 2026).

Poplin R, Chang P-C, Alexander D, Schwartz S, Colthurst T, Ku A, Newburger D, Dijamco J, Nguyen N, Afshar PT, et al. 2018. A universal SNP and small-indel variant caller using deep neural networks. *Nat Biotechnol* **36**: 983–987.

Rice P, Longden I, Bleasby A. 2000. EMBOSS: The European Molecular Biology Open Software Suite. *Trends in Genetics* **16**: 276–277.

Speidel L, Forest M, Shi S, Myers SR. 2019. A method for genome-wide genealogy estimation for thousands of samples. *Nat Genet* **51**: 1321–1329.

Szpiech ZA. 2024. selscan 2.0: scanning for sweeps in unphased data. *Bioinformatics* **40**: btae006.

The 1000 Genomes Project Consortium, Corresponding authors, Auton A, Abecasis GR, Steering committee, Altshuler DM, Durbin RM, Abecasis GR, Bentley DR, Chakravarti A, et al. 2015. A global reference for human genetic variation. *Nature* **526**: 68–74.

Vollger MR. 2026. rustybam: a composable toolkit for alignment analysis and visualization with SafFire. 2026.02.16.706142. https://www.biorxiv.org/content/10.64898/2026.02.16.706142v1 (Accessed November 5, 2026).

Vollger MR, Dishuck PC, Harvey WT, DeWitt WS, Guitart X, Goldberg ME, Rozanski AN, Lucas J, Asri M, Human Pangenome Reference Consortium, et al. 2023. Increased mutation and gene conversion within human segmental duplications. *Nature* **617**: 325–334.

Wang Y, Duan Z, Chen D, Shi D, Ding Y, Wang Z, Li B, Wang Z, Guo M, Yang W, et al. 2026. The 1000 Chinese Pangenome empowers medical and population genetics. *Nature* 1–10.

Wong Y, Ignatieva A, Koskela J, Gorjanc G, Wohns AW, Kelleher J. 2024. A general and efficient representation of ancestral recombination graphs. *Genetics* **228**: iyae100.

Yoo D, Rhie A, Hebbar P, Antonacci F, Logsdon GA, Solar SJ, Antipov D, Pickett BD, Safonova Y, Montinaro F, et al. 2025. Complete sequencing of ape genomes. *Nature* 1–18.

Zhang S, Xu N, Fu L, Yang X, Ma K, Li Y, Yang Z, Li Z, Feng Y, Jiang X, et al. 2025. Integrated analysis of the complete sequence of a macaque genome. *Nature* 1–8.

Zhao H, Sun Z, Wang J, Huang H, Kocher J-P, Wang L. 2014. CrossMap: a versatile tool for coordinate conversion between genome assemblies. *Bioinformatics* **30**: 1006–1007.
